# Agentic reasoning enables mass spectrometry-guided discovery of metabolic dark matter

**DOI:** 10.64898/2026.12.28.777087

**Authors:** Run-Zhou Liu, Zedong Jiao, Hanyang Peng, Savochkin Andrey Vladimirovich, Qiuzhen Wang, Lihan Zhang, Jianyang Zeng

## Abstract

Tandem mass spectrometry (MS/MS) enables high-throughput characterization of metabolites in biological samples, yet the vast majority of acquired spectra remain unannotated, constituting metabolic dark matter. Existing computational tools rarely integrate mechanistic fragmentation analysis with biological context, leaving unknown metabolite elucidation heavily reliant on expert interpretation. Here we present MetroScope, a large language model (LLM)-driven multi-agent framework that orchestrates 25 tools, including eight developed in-house, for MS/MS-based metabolite discovery. Its Annotation Agent combines complementary algorithms to improve molecular formula assignment and structure retrieval. Its MetRO reasoning module iteratively integrates multi-tool predictions, fragmentation analysis, and biochemical context to propose plausible structural hypotheses for unannotated spectra and guide experimental discovery. Applied to genome-guided metabolomics in *Streptomyces*, MetroScope facilitated the characterization of novel and structurally complex metabolites, including rapalipic acids, a new class of polycarboxylated polyketides. MetroScope links spectral interpretation with biological reasoning to support hypothesis-driven metabolite discovery.

## Introduction

Mass spectrometry (MS) detects thousands of metabolites within minutes, enabling rapid profiling of the chemical complexity of biological systems. In particular, tandem mass spectrometry (MS/MS) generates characteristic fragmentation spectra that allow quick identification of known compounds by matching against reference spectral libraries. Yet, for the vast majority of metabolites lacking experimental reference spectra, spectral interpretation lags far behind data acquisition, leaving only a small fraction of acquired signals confidently annotated^1,2^. The remaining unannotated spectra, accounting for over 90% of metabolomics data^3^, are collectively referred to as metabolic dark matter and encompass vast numbers of structurally unresolved molecules. Efficiently interpreting this dark matter remains a central challenge in metabolomics, limiting the chemical insight we can gain from biological samples.

The interpretation of MS/MS spectra, which encode fragment-ion mass-to-charge ratios (*m/z*) and their corresponding intensities, has traditionally relied on manual analysis by experienced chemists because it requires detailed knowledge of biochemistry and fragmentation principles (Figure 1a). Recent computational tools have automated specific tasks such as spectral clustering^4,5^, molecular formula prediction^6,7^, database retrieval^2,8,9^, and de novo structure generation^10,11^. However, most of these tools operate as task-specific input-to-output mappings and lack the ability to reason explicitly about fragmentation mechanisms or systematically integrate orthogonal biological evidence, such as biosynthetic pathways and enzymatic reaction logic, which limits their ability to characterize structurally novel metabolites. Consequently, cross-disciplinary evidence integration and structure elucidation remain highly empirical, constituting a major methodological bottleneck in the discovery of metabolic dark matter.

**Figure 1.**
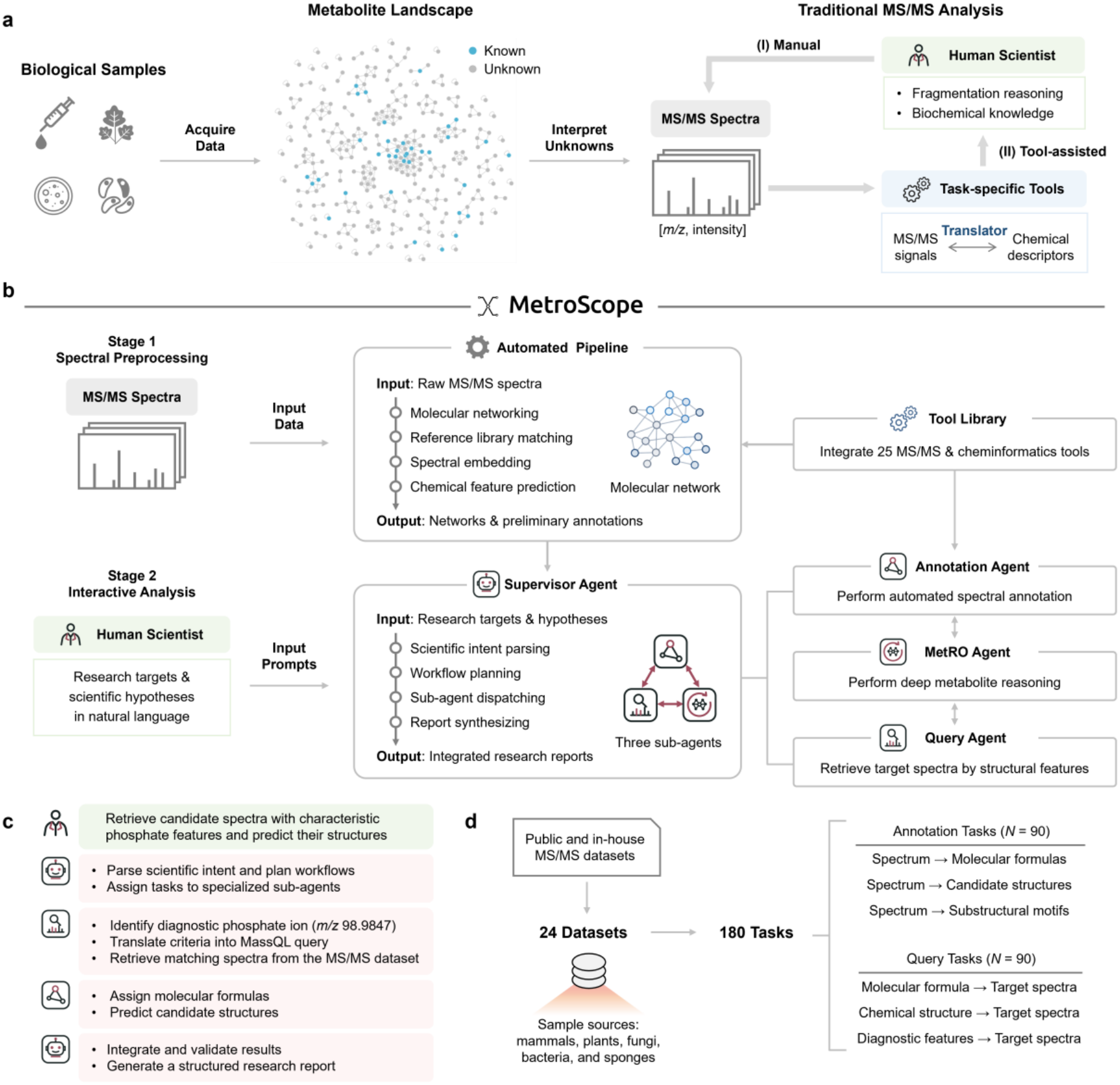
Overview of the MetroScope framework for MS/MS structural elucidation and metabolite discovery. **a,** Traditional approaches for metabolite discovery. Unknown spectra acquired from biological samples are interpreted either manually by experts using fragmentation reasoning and biochemical knowledge or with isolated task-specific tools that map MS/MS signals to chemical descriptors. **b,** Architecture of the two-stage MetroScope framework. In Stage 1, an automated pipeline processes raw MS/MS spectra to construct a structured, preliminarily annotated molecular network. In Stage 2, a Supervisor Agent parses natural-language hypotheses or research targets provided by the scientist and orchestrates three specialized sub-agents, supported by an extensible tool library, to generate research reports. **c,** Example of multi-agent collaboration in response to a metabolomics query to retrieve candidate spectra with characteristic phosphate features and predict their structures. **d,** Summary of the end-to-end benchmark, comprising 180 tasks across 24 datasets.

Recent advances in agentic artificial intelligence (AI) offer a promising framework for addressing this bottleneck. Powered by large language models (LLMs) equipped with broad multidisciplinary knowledge, AI agents can interpret high-level scientific objectives, select and invoke specialized tools, integrate heterogeneous outputs, and adapt analytical strategies based on intermediate results^12–14^. LLM-driven agents have shown promise in chemical synthesis^15,16^, biological discovery^17,18^, and rare-disease diagnostics^19^. Motivated by these advances, we reasoned that an LLM-driven agentic framework could advance unknown metabolite discovery by combining high-throughput predictions from specialized computational tools with mechanistic scientific reasoning informed by domain knowledge.

Here, we develop MetroScope, an LLM-driven multi-agent reasoning framework for MS/MS-based structural elucidation and metabolite discovery (Figure 1b). MetroScope autonomously coordinates 25 open-source and in-house tools, enabling algorithmic synergy that improves molecular formula assignment and structural retrieval over standalone predictors. Building on these specialized tools, MetroScope incorporates a deep reasoning module, MetRO, which emulates key aspects of expert chemical analysis by synthesizing de novo fragmentation-pattern analysis, multi-tool candidate predictions, biological context, and physicochemical verification to annotate known metabolites and propose structures for unknown compounds. This architecture provides a cross-disciplinary framework for metabologenomics^20–22^. To demonstrate its utility, we applied MetroScope to complex natural product discovery, a domain that often requires specialized expertise, and successfully identified novel metabolites, including a new class of polyketides with extensive oxidative modifications on its carbon chain. Altogether, MetroScope connects raw spectral signals with scientific reasoning, advancing untargeted metabolomics from passive annotation toward the discovery of metabolic dark matter.

## Results

### 1. Overview of the MetroScope framework

Traditional MS/MS interpretation of unknown metabolites remains largely human-centered, relying on experts for fragmentation reasoning and manual tool orchestration (Figure 1a). To address this bottleneck, we developed MetroScope, an LLM-driven multi-agent framework for metabolite reasoning and discovery from MS/MS data (Figure 1b). MetroScope integrates 25 mass spectrometry analysis tools, eight of which were newly developed in-house (Supplementary Notes 1 and 2). Each tool is encapsulated as an independent module orchestrated by the LLM, covering essential tasks for metabolite annotation and discovery, including spectral extraction, molecular formula assignment, and structure prediction. This modular design decouples algorithmic execution from higher-level scientific decision-making, allowing researchers to provide hypotheses and biochemical context in natural language while the system autonomously coordinates and executes the corresponding data-mining and structural-elucidation workflows.

Taking raw MS/MS data and user-defined scientific hypotheses as inputs, the MetroScope workflow operates in two stages, comprising Stage 1 for automated preprocessing and Stage 2 for interactive multi-agent collaboration (Figure 1b). In Stage 1, MetroScope executes an automated pipeline to transform MS/MS peak lists into a structured, annotated spectral representation. Specifically, it performs molecular networking and reference-library matching in parallel to anchor known compounds, while using self-supervised DreaMS spectral embeddings^23^ to drive five in-house predictors of chemical features, including adduct types and heteroatom compositions. In Stage 2, the Supervisor Agent acts as the LLM orchestration engine, parsing scientific intent, formulating execution plans, and dynamically dispatching three specialized sub-agents (Figure 1b). The Annotation Agent conducts initial annotation by coordinating predictive algorithms, such as the molecular formula predictor BUDDY^7^ and the structure predictor DeepMet^24^. Building on these preliminary candidates, the MetRO Agent performs deeper structural reasoning by integrating de novo fragmentation analysis with chemical and biological plausibility checks. Meanwhile, the Query Agent conducts targeted spectral mining using tools such as MassQL^25^ for structural-feature queries. By synthesizing outputs from the three sub-agents, the Supervisor Agent generates a structured research report addressing the scientist’s initial hypothesis.

To illustrate how the agents collaborate in practice, we present an example in which a researcher submits the following metabolomics query: “retrieve candidate spectra with characteristic phosphate features and predict their structures” (Figure 1c). Upon receiving this instruction, the Supervisor Agent dispatches the Query Agent to identify the diagnostic phosphate-related ion (*m/z* 98.9847), formulate a MassQL query, and retrieve matching spectra from the dataset. The retrieved spectra are then routed to the Annotation Agent, which assigns molecular formulas and candidate structures before the Supervisor Agent compiles a summary report for the user. When deeper structural elucidation is requested, the Supervisor Agent invokes the MetRO Agent to perform mechanistic fragmentation reasoning, completing the analytical loop without requiring the user to switch tools manually.

To evaluate end-to-end performance, we benchmarked MetroScope across 180 tasks spanning 24 public and in-house MS/MS datasets from mammals, plants, fungi, bacteria, and sponges (Figure 1d). These tasks encompass spectral annotation, which infers molecular formulas and candidate structures from MS/MS spectra, and spectral querying, which retrieves target spectra based on structural or mass-defect features. Across the evaluated tasks, MetroScope interpreted the scientific instructions and coordinated sub-agents to execute the requested analyses across diverse backbone LLMs. To facilitate access for the metabolomics community, we also deployed MetroScope as an interactive web platform (URL to be released upon publication).

### 2. Multi-tool synergistic prediction by the Annotation Agent

Rapid metabolite annotation involves a multistep analytical workflow, including precursor-adduct identification, molecular formula assignment, and structure prediction. Although existing computational tools are often optimized for individual steps, integrating them into a cohesive workflow may improve overall accuracy. Within MetroScope, the Annotation Agent connects these steps by combining open-source and in-house algorithms to improve predictive performance in formula assignment and structural retrieval (Figure 2).

**Figure 2.**
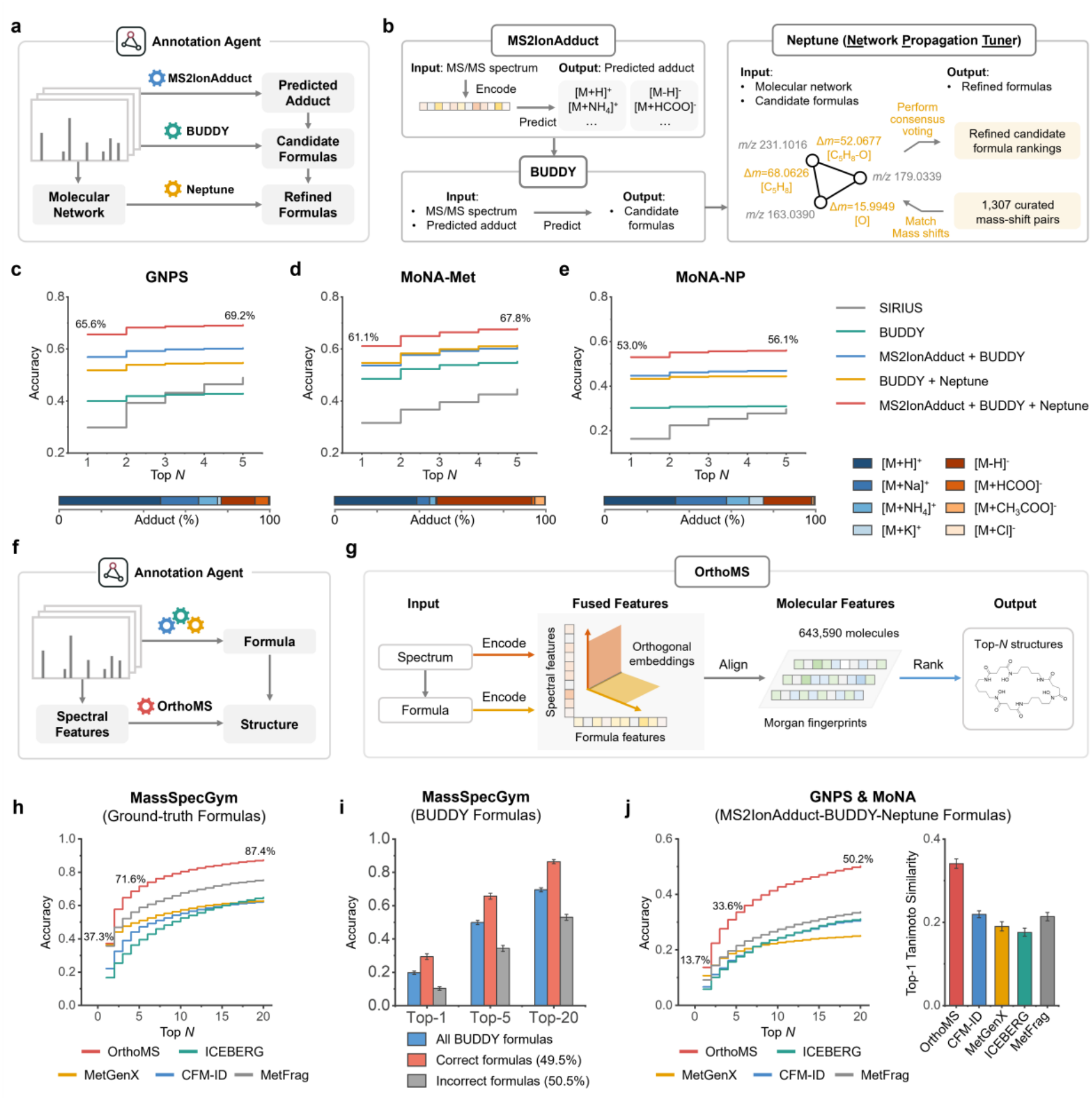
Multi-tool synergy orchestrated by the Annotation Agent. **a,** Workflow of collaborative formula assignment integrating MS2IonAdduct, BUDDY, and Neptune. **b,** Module architectures and data flow, where MS2IonAdduct infers precursor adducts to constrain BUDDY candidate generation, and Neptune refines formula rankings over a molecular network. Within this network, nodes represent individual ions carrying candidate formulas, whereas edges connect spectrally similar ions and are assigned matched formula differences from 1,307 mass-shift pairs, enabling topological consensus voting to prioritize chemically coherent formulas. **c–e,** Top-1 to Top-5 formula-prediction accuracies for standalone and combined tools (top) and the corresponding adduct-ion distributions (bottom) across three MS/MS spectral datasets, namely GNPS for general reference spectra (**c**, *N* = 13,267), MoNA-Met for mammalian metabolites (**d**, *N* = 3,693), and MoNA-NP for natural products (**e**, *N* = 25,759). **f,** Workflow of structure retrieval by integrating formula predictions with MS/MS features through OrthoMS. **g,** OrthoMS architecture, which encodes spectra and formulas into a shared latent space through orthogonal alignment to search 643,590 reference molecules. **h,** Top-1 to Top-20 retrieval accuracies of OrthoMS compared with baseline methods using ground-truth formulas on MassSpecGym (*N* = 15,923). **i,** Evaluation of the fault tolerance of BUDDY-coupled OrthoMS retrieval on MassSpecGym, stratified by formula correctness. **j,** End-to-end retrieval accuracies (left) and mean Top-1 Tanimoto similarities (right) using Top-1 formulas predicted by the combined MS2IonAdduct, BUDDY, and Neptune pipeline on the unseen GNPS and MoNA dataset (*N* = 9,669). Error bars in **i** and **j** represent 99.9% confidence intervals.

We first applied this strategy to molecular formula assignment. Two specialized tools, the precursor-adduct predictor MS2IonAdduct and the network-propagation algorithm Neptune, were developed and integrated with the open-source formula predictor BUDDY^7^ under the Annotation Agent (Figure 2a). Specifically, MS2IonAdduct predicts precursor-adduct types from MS/MS fragmentation patterns, providing adduct constraints for BUDDY during formula generation. Building on these initial candidates, Neptune uses characteristic biochemical mass shifts across molecular networks to refine single-spectrum annotations through topological consensus voting, incorporating multi-spectrum network context to resolve local ambiguities (Figure 2b).

To validate this collaborative workflow, we first evaluated it using 13,267 GNPS spectra covering eight common ion adducts (Figure 2c). Compared with standalone BUDDY, which achieved a Top-1 accuracy of 39.9%, the workflow combining MS2IonAdduct, BUDDY, and Neptune through the Annotation Agent increased Top-1 accuracy to 65.6%. This improvement was also observed in two independent benchmarks: Top-1 accuracy increased from 48.5% to 61.1% on the mammalian metabolite dataset MoNA-Met (3,693 spectra, Figure 2d) and from 30.2% to 53.0% on the natural-product dataset MoNA-NP (25,759 spectra, Figure 2e). These results indicate that our multi-tool framework significantly improves formula prediction across diverse chemical spaces.

We next extended this workflow to downstream structural annotation by using the molecular formula predictions generated by the Annotation Agent as inputs to the structure-retrieval module. To enable structure retrieval by integrating molecular formula predictions with MS/MS spectral features, we developed OrthoMS, a spectral–structural alignment model that retrieves candidate structures from a reference library of 643,590 molecules (Figure 2f). Rather than using predicted molecular formulas as strict filtering criteria, OrthoMS jointly encodes MS/MS spectral features and molecular-formula representations into a unified representation, which is then aligned with molecular structure representations in a shared latent space (Figure 2g). By integrating complementary spectral and formula information, this approach enables robust structure retrieval while reducing dependence on the accuracy of upstream molecular formula predictions.

Using ground-truth molecular formulas on the MassSpecGym dataset^26^, which contains 15,923 spectra of unseen molecules, OrthoMS achieved Top-1 and Top-5 accuracies of 37.3% and 71.6%, respectively, outperforming baseline methods including CFM-ID^27^, ICEBERG^28^, MetFrag^29^, and MetGenX^11^ (Figure 2h). When using BUDDY-predicted formulas, which were correct in 49.5% of cases, OrthoMS achieved an overall Top-5 structure-retrieval accuracy of 49.9%. Notably, OrthoMS retrieved the correct structure among the top five candidates in 34.4% of cases where the predicted molecular formulas were incorrect (Figure 2i). Furthermore, on a combined unseen benchmark comprising 9,669 spectra from the GNPS and MoNA datasets and excluding molecules used to train OrthoMS, supplying Top-1 formulas from the combined MS2IonAdduct, BUDDY, and Neptune pipeline yielded Top-1 and Top-5 accuracies of 13.7% and 33.6%, respectively, surpassing the competing tools evaluated (Figure 2j). Collectively, the integration of precursor-adduct prediction, network-informed formula refinement, and fault-tolerant structure retrieval through the Annotation Agent substantially improves end-to-end metabolite annotation performance.

### 3. Deep MS/MS reasoning by the MetRO Agent

Although the multi-tool integration orchestrated by the Annotation Agent substantially improves routine metabolite annotation, computational tools often still generate conflicting candidate structures and false-positive assignments when analyzing complex metabolic dark matter, particularly when the true compounds are absent from reference libraries. To address these challenges, we developed the MetRO Agent, an LLM-based deep reasoning module designed to integrate and interpret diverse analytical evidence to elucidate unknown metabolite structures (Figure 3a). The MetRO Agent utilizes the structural predictions generated by the Annotation Agent as initial candidates and revises the structural predictions based on context-aware mass fragmentation analyses. To provide more initial candidates for de novo structure elucidation, we also incorporated generative structure prediction tools DeepMet^24^ and MetGenX^11^ in the Annotation Agent. The MetRO Agent then guides an LLM through three specialized expert roles in an iterative, closed-loop process. First, the Mass Spectrometry Expert infers fragmentation pathways and core structural motifs from the MS/MS spectrum. Guided by these fragmentation patterns, the Cheminformatics Expert evaluates and iteratively re-ranks the initial candidates, queries PubChem to expand the candidate pool when necessary, or proposes novel structures through de novo reasoning. The top-ranked candidate is then subjected to chemical-validity checks using RDKit before being submitted to the Biochemist role for evaluation against the supplied biochemical context. If the candidate is consistent with the biological evidence, it is retained as the best-supported structure. Otherwise, the identified contradiction is fed back to the Cheminformatics Expert to guide further candidate refinement and structural re-evaluation.

**Figure 3.**
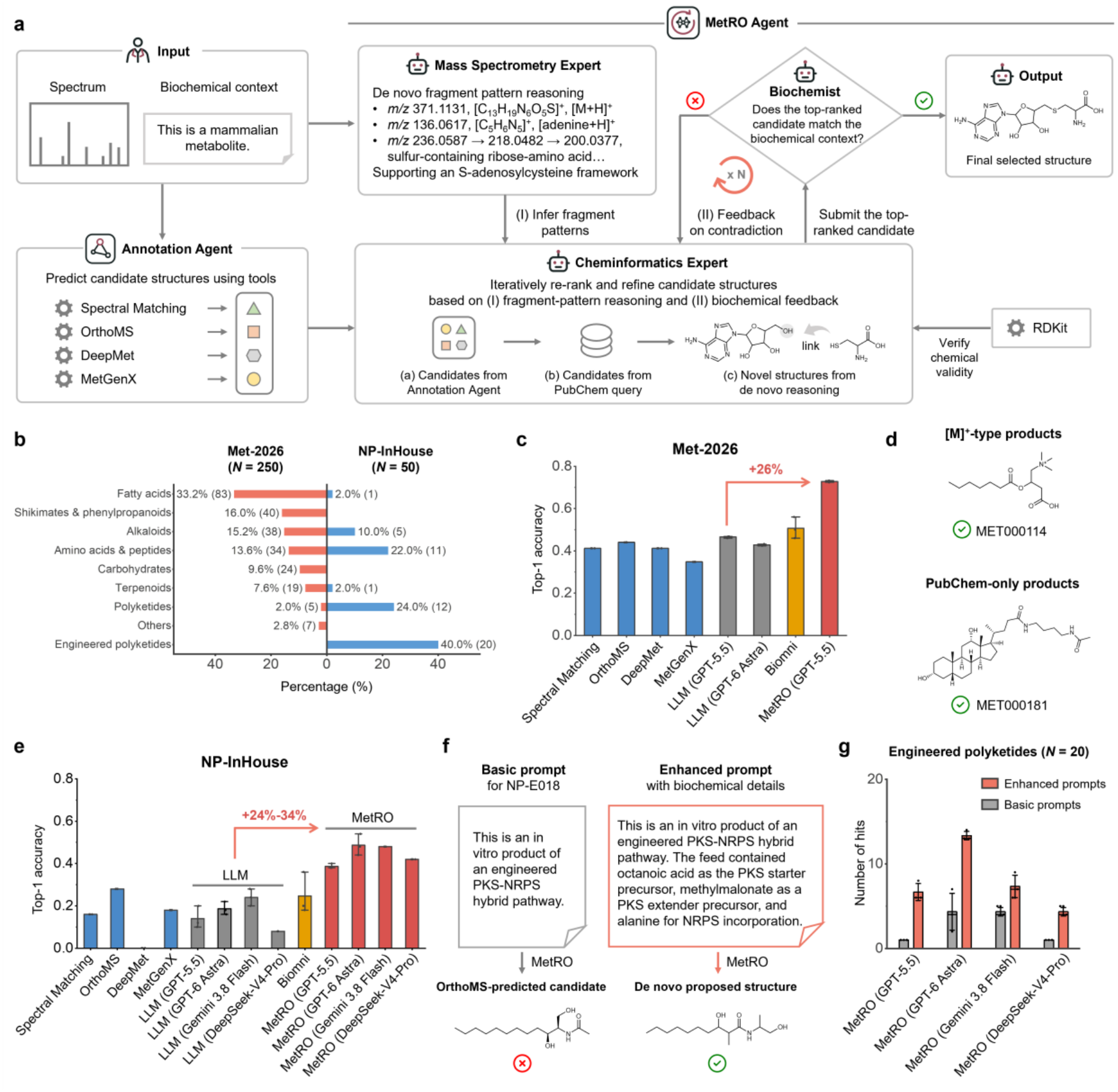
Deep structural reasoning by the MetRO Agent. **a,** Multi-role workflow of the MetRO Agent, integrating a multi-tool candidate pool from the Annotation Agent with collaborative reasoning by the Mass Spectrometry Expert, Cheminformatics Expert, and Biochemist roles to identify the final Top-1 structure. **b,** Chemical-class distributions in the Met-2026 (*N* = 250) and NP-InHouse (*N* = 50) benchmark datasets. **c,** Top-1 accuracy of MetRO (GPT-5.5) compared with standalone tools, direct LLM baselines, and Biomni on Met-2026. **d,** Representative challenging metabolites analyzed by MetRO in Met-2026, including the intrinsically charged [M]^+^ product MET000114 and the PubChem-only metabolite MET000181. **e,** Top-1 accuracy of MetRO using four foundation LLMs compared with standalone tools, direct LLM calls, and Biomni on NP-InHouse. **f,** Case study of engineered product NP-E018, illustrating the effect of detailed biochemical prompts on de novo structure elucidation compared with basic prompts. **g,** Number of correctly elucidated structures among the 20 engineered polyketides in NP-InHouse using basic versus detailed biochemical prompts across four foundation LLMs. Error bars in **c**, **e**, and **g** represent standard deviations across three independent runs.

To minimize the risk of pretraining-data leakage when evaluating structure elucidation, we prepared the Met-2026 benchmark, comprising 250 experimentally acquired spectra of metabolites from diverse chemical classes published in 2026 (Figure 3b). Because the benchmark postdates the 2025 release of GPT-5.5, the primary LLM used in our evaluation, it provides a temporally independent test set for assessing the model’s ability to elucidate previously unencountered spectra. Across three independent runs, MetRO (GPT-5.5) achieved a mean Top-1 accuracy of 72.8%, substantially outperforming the general biomedical agent Biomni^13^, direct prompting with GPT-5.5 or GPT-6 Astra, and each structure annotation/generation tool used by the Annotation Agent (Figure 3c and Table S3.1). Notably, MetRO elucidated challenging metabolites that standalone tools did not correctly identify, including the intrinsically charged [M]^+^ acylcarnitine MET000114 and the PubChem-only bile-acid isomer MET000181 (Figure 3d). In ablation experiments (Table S3.2), removing the Annotation Agent candidate pool and initiating with rough PubChem search reduced Top-1 accuracy from 72.8% to 64.4%. Further removing PubChem candidate retrieval from the Cheminformatics Expert or removing Mass Spectrometry Expert reduced the structure prediction accuracy to 57.2% and 52.8%, respectively, though still surpassing existing prediction tools. Together, these results support the complementary contributions of multi-tool integration, external chemical knowledge, and mechanistic fragmentation reasoning to MetRO’s structural elucidation performance.

We next evaluated MetRO across different LLM backbones using our internal NP-InHouse dataset, comprising 30 bacterial natural products and 20 engineered enzymatic products, including structurally complex polyketides, peptides, and alkaloids (Figure 3b). Across four foundation LLMs, including GPT-6 Astra, Gemini 3.8 Flash, DeepSeek-V4-Pro, and GPT-5.5, MetRO achieved mean Top-1 accuracies ranging from 38.7% to 48.7%, consistently outperforming standalone computational tools, direct LLM prompting, and Biomni (Figure 3e and Table S3.3). MetRO also improved prediction consistency across independent runs, achieving 90.8% exact-structure agreement across three independent runs on Met-2026 and up to 56.0% on NP-InHouse, more than doubling the exact-structure agreement of direct-prompting baselines (Tables S3.4 and S3.5). Together, these results demonstrate that MetRO improves both structural elucidation accuracy and prediction consistency across different LLM backbones.

Within the MetRO architecture, the Biochemist role evaluates candidate structures against the supplied biochemical context, allowing researchers to provide detailed reaction information to guide LLM reasoning. The importance of this biological context is illustrated by the engineered polyketide synthase–nonribosomal peptide synthetase (PKS–NRPS) hybrid product NP-E018. When a general pathway description was replaced with detailed information specifying the starter precursor and extender substrates, MetRO successfully inferred the hybrid structure de novo, whereas none of the other evaluated tools identified it correctly (Figure 3f). We further evaluated the impact of biochemical context across all 20 engineered polyketides^30^ in NP-InHouse. Providing more detailed biochemical prompts increased Top-1 accuracy across all four LLMs, with improvements ranging from 15% to 45% and accuracy reaching 66.7% with GPT-6 Astra (Figure 3g and Table S3.6). Together, these results demonstrate that incorporating detailed biochemical context provides an important complementary constraint for LLM-based structural reasoning, particularly in elucidating complex and previously uncharacterized metabolites.

### 4. Discovery of cryptic metabolites guided by the MetRO Agent

To evaluate the practical utility of the MetRO Agent, we applied it to a natural-product discovery task involving untargeted metabolomics mining and de novo structure elucidation. We deployed the workflow to mine uncharacterized metabolites from *Streptomyces cattleya* NRRL 8057^31–33^, a prolific producer of bioactive natural products. Focusing on two groups of unannotated metabolites, we submitted high-resolution MS/MS spectra, manually verified molecular formulas, and concise biochemical prompts based on initial spectral inspection to the MetRO Agent. We compared its predictions with those from Biomni^13^ and the top consensus candidates selected by the Annotation Agent through majority voting among its four constituent tools (see Supplementary Note 4.1).

In the first case, we analyzed an unknown glycosylated metabolite, compound **1** (*m/z* 511.215, [C_20_H_35_N_2_O_13_]^+^), together with a biological-context prompt (Figure 4a). Through fragmentation analysis, the MetRO Agent identified diagnostic N-acetylglucosamine (GlcNAc) fragments and an ion assigned to a protonated, methylated N-acetylmuramic acid (MurNAc) moiety. Integrating these assignments with knowledge of *Streptomyces* cell-wall biology, the agent proposed a β-D-GlcNAc-(1→4)-MurNAc methylated disaccharide structure de novo (Figure 4b). In contrast, neither the Annotation Agent nor Biomni identified the MurNAc and methyl-related features, instead proposing different saccharide scaffolds (Figure 4c). Targeted isolation and NMR elucidation of compound **1** confirmed the peptidoglycan disaccharide core predicted by MetRO, leaving the position of methyl group the only difference between the predicted and the established structures. This positional difference is intrinsically hard to distinguish by MS/MS, as both regioisomers should undergo the same methanol loss (Figure 4c). This case highlights the ability of MetRO to leverage biochemical context to guide MS/MS-based structural reasoning, enabling the identification of key structural features and the generation of testable hypotheses for previously uncharacterized metabolites.

**Figure 4.**
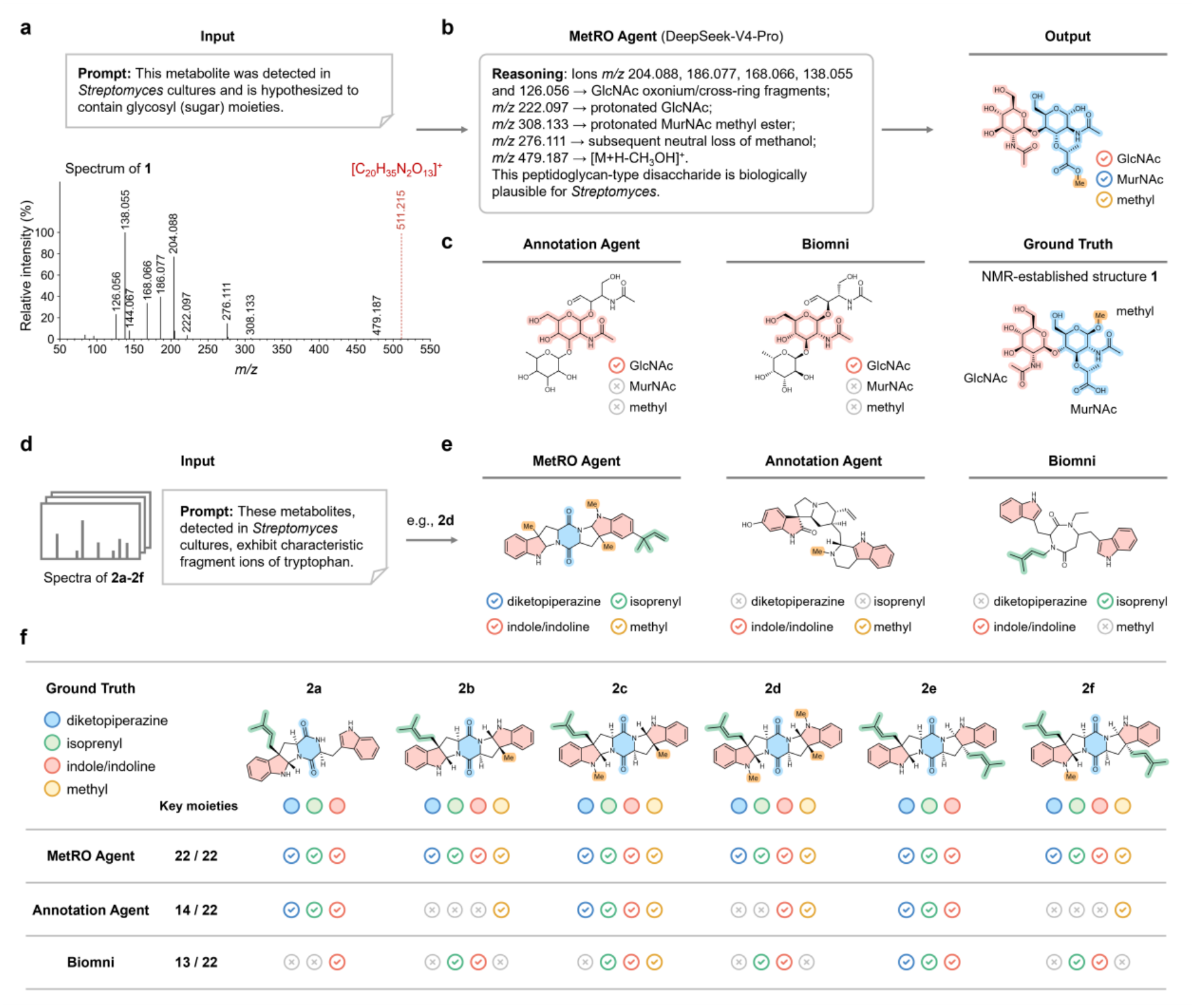
Real-world discovery of novel metabolites from *Streptomyces cattleya* using the MetRO Agent. **a**, Biological-context prompt and MS/MS spectrum of compound **1** ([M+H]^+^, *m/z* 511.215). **b**, Fragmentation analysis and candidate structure proposed for compound **1** by the MetRO Agent (DeepSeek-V4-Pro), highlighting the GlcNAc, MurNAc, and methyl-related moieties. **c**, Candidate structures predicted by the Annotation Agent and Biomni compared with the NMR-established ground-truth structure of compound **1**. **d**, MS/MS spectra and biochemical-context prompt for compounds **2a–2f**. **e**, Representative candidate structures predicted for congener **2d** by the MetRO Agent, Annotation Agent, and Biomni. Color-coded highlights and circles indicate the four key structural moieties (diketopiperazine, isoprenyl, indole/indoline, and methyl) present in each predicted structure, with checkmarks and crosses denoting correctly and incorrectly identified moieties, respectively. **f**, Systematic motif-level evaluation of the four key structural moieties across congeners **2a–2f**. Symbols are defined as in **e**. Stereochemistry and regioisomerism were not considered in this evaluation.

We next examined six nitrogen-containing congeners (**2a–2f**) detected but not characterized in our previous study^34^ (Figure 4d). Despite analyzing each MS/MS spectrum independently, the MetRO Agent consistently inferred a shared cyclo-L-tryptophyl-L-tryptophyl diketopiperazine scaffold across all six congeners, with isoprenyl or methyl modifications, as illustrated by congener **2d** (*m/z* 483.273, [C_30_H_35_N_4_O_2_]^+^, Figure 4e). The structures of these compounds, termed cattleyazines A-F, were experimentally elucidated by NMR for four congeners (**2b**, **2d–2f**), and the remaining two (**2a** and **2c**) were deduced by MS/MS analysis. Genome mining further indicated that candidate biosynthetic genes are dispersed across separate chromosomal loci, suggesting an atypical biosynthetic organization not captured by conventional BGC-centered discovery (Table S4.14). We further assessed the ability of the MetRO Agent, Annotation Agent, and Biomni to identify four key structural features across congeners **2a–2f**: the diketopiperazine core, isoprenyl group, indole or indoline ring, and methyl modification (Figure 4f). The MetRO Agent correctly identified all 22 ground-truth structural features (100%), compared with 14/22 (63.6%) for the Annotation Agent alone and 13/22 (59.1%) for Biomni. Together, these results demonstrate the superior ability of MetRO to identify key structural features across a family of related, previously uncharacterized metabolites.

### 5. Cross-omics metabolite discovery via multi-agent collaboration

The synergy between the Annotation and MetRO Agents enables effective structural reasoning by integrating multi-source MS/MS evidence with biochemical context. By incorporating genomic information, particularly biosynthetic insights derived from biosynthetic gene clusters (BGCs), this framework can further extend metabolite structure elucidation beyond spectral analysis, enabling cross-omics applications such as metabologenomics. To bridge MS/MS spectra with genomic insights, we deployed the full multi-agent collaboration workflow in MetroScope (Figure 5a). In this workflow, human scientists first provide metabolic hypotheses based on the genomic context of the sample. The Query Agent then translates expected structural or mass features into targeted searches using tools such as MassQL^25^. The retrieved candidate spectra are passed to the Annotation Agent for multi-tool prediction and to the MetRO Agent for iterative structural refinement. Throughout this process, the Supervisor Agent orchestrates the sub-agents and integrates their analyses and supporting evidence to prioritize candidate structures for experimental validation.

**Figure 5.**
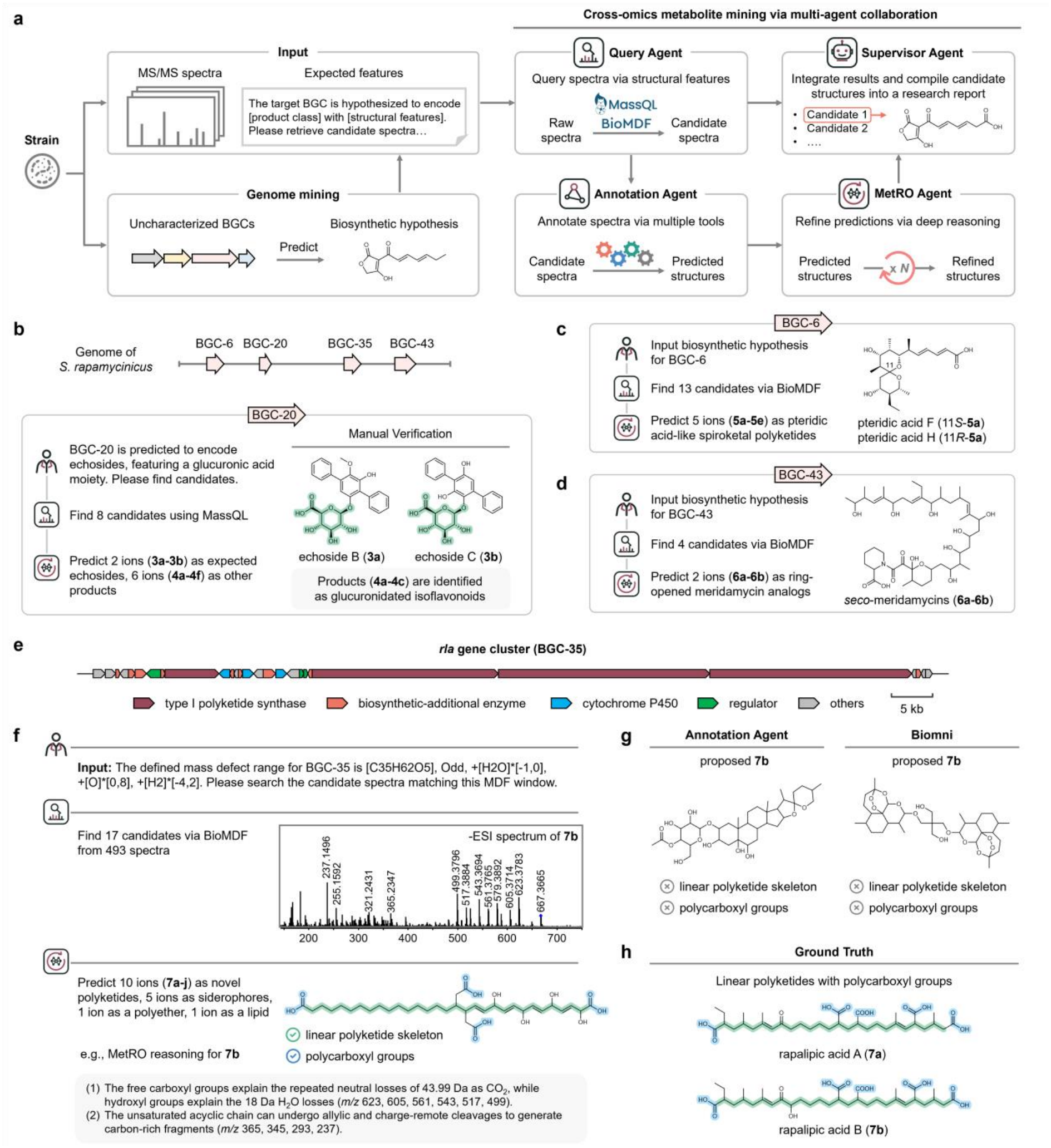
Cross-omics metabolite discovery through multi-agent collaboration. **a,** Schematic of the multi-agent cross-omics workflow, in which human scientists provide biosynthetic hypotheses derived from genome mining to guide the Query Agent in targeted spectral searches using MassQL or BioMDF, followed by multi-tool prediction by the Annotation Agent, iterative structural refinement by the MetRO Agent, and report generation by the Supervisor Agent. **b,** Four selected BGCs investigated in *S. rapamycinicus* NRRL 5491. MassQL-guided mining of BGC-20 yielded eight candidate ions, including two predicted by the MetRO Agent to be echosides (**3a** and **3b**) and six additional glucuronidated metabolite candidates, three of which (**4a–4c**) were characterized as biotransformed isoflavonoids. **c,** BioMDF-guided mining of BGC-6, identifying candidate spiroketal polyketides (**5a–5e**). Subsequent isolation and NMR characterization confirmed **5a** as a mixture of pteridic acids F and H. **d,** BioMDF-guided mining of BGC-43, identifying candidate ring-opened meridamycin analogues, with MS/MS fragmentation analysis supporting the putative structures of *seco*-meridamycins **6a** and **6b**. **e,** Genomic organization of the type I polyketide gene cluster *rla* (BGC-35). **f,** BioMDF-guided mining of BGC-35, yielding 10 candidate polyketides (**7a–7j**) from 493 MS/MS spectra, illustrated by compound **7b**, for which the MetRO Agent proposed a linear polycarboxylated polyketide scaffold based on neutral losses and allylic-cleavage fragments. **g,** Baseline structural predictions for compound **7b** generated by the Annotation Agent and Biomni, showing incomplete identification of the linear polyketide and polycarboxylated structural features as denoted by grey crosses. **h,** Structures of the novel linear polyketides rapalipic acids A (**7a**) and B (**7b**), established by MS-guided isolation and NMR analysis. MassQL enables rule-based spectral-pattern queries across MS/MS spectra, whereas BioMDF filters candidate spectra by matching predefined mass-defect windows.

We applied this cross-omics workflow to investigate four selected BGCs in *S. rapamycinicus* NRRL 5491^35^, a well-known producer of bioactive natural products (Figure 5b). We first focused on BGC-20, a putative gene cluster for the biosynthesis of echoside^36^, which bears a characteristic glucuronic acid moiety. Using this information as prompt inputs, the Query Agent retrieved eight candidate ions containing glucuronic acid-related fragments from 493 MS/MS spectra (Figure 5b), and the MetRO Agent correctly assigned two of them to echosides B and C (**3a** and **3b**). For the remaining six candidate ions (**4a–4f**), the MetRO Agent inferred distinct core-scaffold fragmentation patterns, suggesting that they represented metabolites with different underlying scaffolds from the known echosides. Three representative candidates (**4a–4c**) were identified as 7-O-glucuronidated isoflavones, with **4a** and **4b** established by targeted isolation and NMR characterization and **4c** assigned by MS/MS comparison. Together, these results demonstrate the ability of MetroScope to use BGC-guided spectral mining and structural reasoning to identify previously uncharacterized metabolites beyond the predicted products of known biosynthetic pathways.

We next extended the workflow to polyketide natural-product discovery. Because complex polyketides lack universal diagnostic fragment ions, we developed BioMDF tool, an enhanced version of our previously developed NegMDF workflow^31^ that extends mass-defect filtering to dual-polarity MS/MS data (see Methods), and integrated it into the Query Agent. Specifically, BioMDF translates predicted elemental compositions and plausible post-PKS tailoring modifications of polyketide cores into dedicated mass-defect windows. We first applied this approach to BGC-6 of *S. rapamycinicus*, which has recently been characterized as a bifunctional BGC in other hosts^37^, with elaiophilin reported as its dimeric product. Given that only the dimeric product had been reported^38^, we included the elaiophilin monomer as a search hypothesis in the prompt to explore potential monomeric products. Guided by this hypothesis, the multi-agent workflow retrieved five candidate spiroketal polyketides (**5a–5e**). Subsequent isolation and NMR characterization confirmed **5a** as a mixture of the isomeric pteridic acids F and H (Figure 5c), which are bioactive polyketides known to promote plant root growth^37^. For BGC-43, which contains genes homologous to those involved in the biosynthesis of the immunosuppressant meridamycin^39^, the MetRO Agent identified two isomeric precursor ions at *m/z* 838.532 as novel seco-meridamycin analogues (**6a** and **6b**), corresponding to ester-hydrolyzed, ring-opened derivatives of meridamycin (Figure 5d). Together, these examples, with the resulting structural hypotheses supported by manual MS/MS analysis or NMR characterization, demonstrate how MetroScope combines computational reasoning with biochemical knowledge to guide the targeted discovery of previously uncharacterized metabolites.

We finally applied this multi-agent workflow to BGC-35, an uncharacterized polyketide BGC for which no homologous clusters were identified (Figure 5e). Based on the established biosynthetic logic for polyketides, BioMDF defined a plausible molecular-formula range around C_35_H_62_O_5_ and identified 17 candidate ions as potential products of BGC-35 (Figure 5f). Among these candidates, the MetRO Agent further evaluated their structural features, excluding five siderophores, one polyether and one lipid as potential interferences and narrowing the selection to 10 candidate polyketide congeners (**7a–7j**). For a representative unknown ion, **7b** (*m/z* 667.370), the MetRO Agent recognized multiple consecutive neutral losses of CO_2_, together with allylic-cleavage fragments (*m/z* 365, 345, 293, and 237) characteristic of unsaturated aliphatic chains. Based on these fragmentation features, the agent proposed a de novo structural hypothesis of a linear, highly oxidized polyketide containing multiple carboxyl groups (Figure 5f). In contrast, baseline approaches, including the Annotation Agent and Biomni, did not yield reliable structural predictions (Figure 5g). Guided by this structural hypothesis, we performed scale-up fermentation followed by MS-guided purification, isolating two major metabolites, named rapalipic acids A and B (**7a** and **7b**). Their structures were established by NMR and revealed five carboxyl groups, consistent with the polycarboxylated structural feature proposed by the MetRO Agent (Figure 5h). Together, these results demonstrate how MetroScope combines MS/MS-based structural reasoning with biosynthetic context to generate testable structural hypotheses and guide the discovery and experimental characterization of previously uncharacterized metabolites.

## Discussion

Mass spectrometry-based metabolomics is a highly sensitive and scalable analytical platform that has accelerated the molecular characterization of complex biological samples. However, the characterization of unknown molecules, or metabolic dark matter, remains a major bottleneck because reliable computational methods for translating MS/MS spectra into molecular structures are still limited. To address this challenge, we developed MetroScope, a multi-agent reasoning framework that uses LLMs as a central hub for multi-tool orchestration, integration of external biochemical knowledge, and iterative structural elucidation. Within this architecture, the Annotation Agent automates rapid spectral annotation and structure assignment by coordinating complementary algorithms. By integrating the newly developed Neptune and OrthoMS modules with complementary algorithms, the Annotation Agent substantially improves molecular formula prediction and structural retrieval. While the Annotation Agent addresses routine annotation tasks, the MetRO Agent extends MetroScope’s capabilities to the structure elucidation of unknown metabolites by combining candidate predictions with mechanistic fragmentation analysis and biochemical reasoning. Importantly, these improvements in accuracy and prediction consistency were observed across different LLM backbones, suggesting that the performance gains arise from multi-role coordination and iterative verification rather than reliance on a specific foundation model.

An important aspect of MetroScope is its ability to incorporate biological context into MS/MS-based structural reasoning. The MetRO Agent uses sample-specific biochemical context and biosynthetic hypotheses to guide structural inference from MS/MS spectra, as illustrated by our cross-omics discovery of previously uncharacterized metabolites. Although MetroScope achieves more than 20% higher accuracy in de novo structural elucidation than existing tools, accurate structural prediction remains challenging when relying on MS/MS spectra alone. Through coordinated interactions among the Query, Annotation, and MetRO Agents, MetroScope enables researchers to incorporate biochemical context and biosynthetic hypotheses into the analytical workflow, facilitating hypothesis-driven exploration and discovery of cryptic metabolites. Although several mass spectrometry annotation agents^40,41^ have emerged during the preparation of this manuscript, these frameworks primarily focus on within-domain tool orchestration and spectral reasoning, with limited integration of interdisciplinary de novo structural elucidation and experimental validation. In contrast, our experimental discoveries of cattleyazines (**2**) and rapalipic acids (**7**) demonstrate how MetroScope uses biosynthetic context to guide MS/MS-based structural reasoning, generate actionable structural hypotheses, and facilitate the targeted discovery and experimental characterization of previously uncharacterized metabolites.

Beyond its metabologenomics applications, MetroScope can also provide structural insights to support research in other scientific domains. Structural hypotheses generated by the MetRO Agent could serve as informative inputs for other spectroscopic elucidation methods, such as automated NMR analysis^42^, or be integrated with dedicated NMR agents^43^. Such multimodal collaboration could combine complementary spectroscopic evidence to resolve stereochemical and regioisomeric ambiguities that cannot be resolved by conventional MS/MS analysis alone, potentially advancing the automated structural determination of complex molecules. More broadly, the mechanistic reasoning applied to MS/MS interpretation could benefit a range of applications involving mass spectrometry, including drug metabolism, biotransformation studies, and clinical biomarker discovery. Collectively, MetroScope advances mass spectrometry-based metabolite discovery beyond conventional expert-driven interpretation toward LLM-orchestrated, hypothesis-driven structural reasoning, providing a framework for discovering and characterizing previously uncharacterized metabolites across the chemical and life sciences.

## Methods

### Architecture of the MetroScope framework

The MetroScope workflow operates in two stages, comprising Stage 1 for automated preprocessing and Stage 2 for interactive multi-agent collaboration (Supplementary Note 1). Upon receiving user-uploaded MS/MS data in Mascot Generic Format (MGF), the Stage 1 preprocessing module initiates two parallel pipelines to transform discrete two-dimensional arrays of mass-to-charge ratios (*m/z*) and relative intensities into a structured spectral semantic context. The first pipeline constructs a molecular network topology based on modified cosine similarity and queries individual ion nodes against a consolidated reference spectral library integrating GNPS, MoNA, and Spectraverse^44^ to obtain high-confidence matches for known compounds. The second pipeline invokes the self-supervised deep learning model DreaMS^23^ to encode each raw MS/MS spectrum into a 1,024-dimensional dense feature vector, which drives five in-house multilayer perceptron predictors (Supplementary Note 2.4), namely MS2IonAdduct for identifying nine common ESI adducts, MS2Heteroatoms for predicting the probabilities of five common heteroatoms (S, P, F, Cl, and Br), MS2NPlikeness for evaluating natural product likeness scores, MS2NPclass for inferring hierarchical natural product classifications^45^, and MS2Glycoside for detecting glycosidic features. Outputs from both pipelines are fused into a molecular network graph enriched with topological connections and multidimensional physicochemical prior labels, serving as the foundational context for downstream agentic reasoning.

During Stage 2 interactive analysis, a Supervisor Agent acting as the large language model (LLM) orchestration engine parses natural-language scientific intent, decomposes analytical tasks, and dynamically dispatches three specialized sub-agents, namely the Annotation Agent, the MetRO Agent, and the Query Agent. All 25 integrated analytical tools, cheminformatics utilities, and compound repositories are encapsulated as functional modules with standardized input and output interfaces (Supplementary Note 1). Specifically, the Annotation Agent manages spectral prediction tools spanning spectrum-to-formula assignment, spectrum-to-structure elucidation, and spectrum-to-feature prediction, flexibly coordinating individual tools or multi-tool combinations according to user instructions and specific task requirements. The MetRO Agent executes deep structural inference by coupling de novo fragmentation-mechanism analysis with multi-source biochemical verification, whereas the Query Agent translates structural features or biosynthetic hypotheses into executable spectral queries and simulations. To facilitate access for interdisciplinary researchers, the MetroScope framework is deployed as an interactive web platform supporting data uploading, conversational analysis in natural language, interactive molecular network visualization, and standardized result export.

### System-level benchmark of MetroScope

To systematically evaluate task planning and tool coordination capabilities across realistic research scenarios, we compiled 24 metabolomics datasets spanning mammals, plants, fungi, bacteria, and marine sponges (Supplementary Note 1.5). For public projects with available GNPS task identifiers, processed MGF files were downloaded directly from the GNPS platform^46^. For raw MS data deposited on MassIVE and in-house bacterial samples acquired in this study, raw files were converted to mzML format using MSConvert (ProteoWizard)^47^, followed by peak picking and MGF export using MZmine 3^48^. All MGF files underwent standardized cleaning and quality control. Within each MS/MS spectrum, background noise fragment ions with an absolute intensity below 300 or a relative intensity below 0.05% of the base peak were removed. Low-quality spectra were subsequently filtered out by retaining only high-quality spectra with a precursor ion mass greater than 200 Da, a base peak absolute intensity exceeding 500, and at least four valid fragment ions for downstream analysis. Based on the research objectives of the original publications, we designed 180 natural-language analytical tasks covering annotation tasks that infer molecular formulas, candidate structures, and substructural features from spectra, alongside spectra query tasks that retrieve target spectra based on molecular formulas, chemical structures, diagnostic fragments, and mass defect windows. During evaluation, the system received natural-language instructions as the sole task input to assess the accuracy of the Supervisor Agent across different backbone LLMs (DeepSeek, GPT, and Gemini) in dispatching target sub-agents and selecting and combining appropriate analytical tools.

### Development and evaluation of the synergistic formula prediction algorithm

To overcome the limitations of single-spectrum formula predictors in handling diverse ion adducts and spectral noise, we developed Neptune, a molecular formula optimization algorithm based on molecular network topological propagation, and integrated it with our in-house adduct predictor MS2IonAdduct and the open-source tool BUDDY into a synergistic workflow within the Annotation Agent. Trained as a multilayer perceptron on 1,024-dimensional DreaMS spectral embeddings, MS2IonAdduct classifies five common positive-mode adducts ([M+H]^+^, [M+NH_4_]^+^, [M+Na]^+^, [M+K]^+^, and [M]^+^) and four common negative-mode adducts ([M-H]^-^, [M+Cl]^-^, [M+HCOO]^-^, and [M+CH_3_COO]^-^) to provide precursor ion constraints for BUDDY. Neptune incorporates a curated library of 1,307 common biochemical mass shifts and their corresponding elemental transitions compiled from empirical spectral mass differences in the suspect-GNPS library^49^ and structural similarity networks of natural products in the COCONUT database^50^. Within each molecular network cluster, Neptune converts precursor *m/z* values into neutral monoisotopic masses using the predicted adduct types, matches pairwise neutral mass differences between connected nodes against this library within 10 ppm, and performs network-wide topological consensus re-ranking to harmonize formula assignments across connected nodes.

To evaluate this synergistic pipeline, we constructed three benchmark datasets from public repositories comprising GNPS (13,267 spectra), the mammalian metabolite set MoNA-Met (3,693 spectra aggregated from five libraries including Fiehn HILIC and EMBL-MCF), and the natural product set MoNA-NP (25,759 spectra aggregated from nine libraries including BMDMS-NP, Vaniya/Fiehn Natural Products Library, and MetaboBASE). All spectral data were downloaded from the official MassBank of North America (MoNA) website as of March 2026. To emulate realistic untargeted data-dependent acquisition (DDA) workflows, all datasets were standardized using a unified protocol. First, uncommon adducts, together with [M]^+^ owing to its limited representation, were excluded to retain the remaining eight high-frequency adduct species supported by MS2IonAdduct, and positive- and negative-mode spectra were partitioned into separate subsets. Second, for compounds with redundant spectra under the same adduct, only a single representative spectrum with the median peak count was retained. Finally, filtered spectra were organized into molecular networks via a two-stage clustering strategy, initially grouping spectra at a modified cosine similarity threshold of 0.7 and subsequently re-clustering the remaining isolated nodes at a relaxed threshold of 0.4. Top-1 to Top-5 formula prediction accuracies were then evaluated across SIRIUS^6^, BUDDY, and their synergistic combinations with MS2IonAdduct and Neptune (Supplementary Note 2.1).

### Development and evaluation of OrthoMS

To mitigate cascading errors in downstream structure retrieval caused by upstream molecular formula prediction inaccuracies, we developed OrthoMS, a fault-tolerant database retrieval model trained on the scaffold-split Spectraverse dataset^44^ (downloaded on March 15, 2026). OrthoMS employs a dual-track spectral encoder with orthogonal regularization that jointly encodes MS/MS fragmentation patterns via a Transformer and candidate molecular formulas into a unified spectral embedding. Through multi-task contrastive training, this joint spectral embedding is aligned in a shared latent space with structural embeddings derived from molecular Morgan fingerprints. To build the reference search library, we merged and deduplicated structures across COCONUT, GNPS, MoNA, and HMDB (frozen on March 15, 2026), yielding 643,590 unique reference molecules cached as pre-computed structural embeddings. During retrieval, rather than applying the predicted formula as a rigid filter, OrthoMS executes a multi-stage screening and rescoring pipeline that integrates precursor mass filtering, latent-space similarity matching, and mass-deviation calibration, enabling accurate structural recall even when upstream formula predictions are erroneous (see Supplementary Note 2.2 for details).

We benchmarked the structure retrieval performance of OrthoMS using Top-1 to Top-20 retrieval accuracies and mean Top-1 Tanimoto structural similarity across two independent evaluation settings. On the MassSpecGym benchmark^26^, we rigorously excluded all molecular scaffolds present in the training set and evaluated generalization across the remaining 15,923 spectra of unseen molecules. We first compared OrthoMS against CFM-ID^27^, ICEBERG^28^, MetFrag^29^, and MetGenX^11^ (operating in database-restricted mode) using ground-truth molecular formulas as inputs. To assess end-to-end fault tolerance across workflow stages, we also invoked BUDDY via the Annotation Agent to predict molecular formulas on the MassSpecGym test set and fed all predicted formulas directly into OrthoMS without ground-truth filtering. To further evaluate full-pipeline synergy under realistic analytical conditions, we constructed a combined unseen benchmark by merging the GNPS, MoNA-Met, and MoNA-NP datasets used in the Neptune evaluation and removing all molecules present in the OrthoMS training set, resulting in 9,669 spectra. Top-1 molecular formulas predicted by the combined MS2IonAdduct, BUDDY, and Neptune workflow were supplied directly as inputs to OrthoMS and the four baseline methods (CFM-ID, ICEBERG, MetFrag, and MetGenX).

### Development of BioMDF

To enable biosynthetically constrained mass-defect filtering across diverse natural product classes from tandem mass spectrometry data, we upgraded our previously reported NegMDF algorithm^31^ into BioMDF. During interactive analysis, users can define a mass-defect window for target metabolites based on genome-mining predictions by specifying a core molecular formula and permissible enzymatic tailoring modifications. The Query Agent automatically parses these parameters and translates them into standardized BioMDF query commands. BioMDF then enumerates allowed elemental compositions, calculates the corresponding two-dimensional mass-defect boundaries (exact mass versus mass defect) across applicable adducts, and directly screens precursor *m/z* values from MS/MS spectral files. Supporting both positive and negative ESI modes, BioMDF is applicable in principle to any natural product class with a predictable core molecular formula, such as polyketides or terpenes. The retrieved candidate spectra are subsequently routed to downstream agents for structural annotation. Detailed prompt syntax and filtering rules are provided in Supplementary Note 2.3.

### Development and evaluation of the MetRO Agent

To enable structural elucidation of metabolites beyond standalone computational predictors, we developed the MetRO Agent, an LLM-driven deep reasoning workflow that emulates collaborative domain experts across mass spectrometry, cheminformatics, and biochemistry. Processing each MS/MS spectrum as an independent task, the Annotation Agent assembles a multi-tool candidate pool comprising reference library matches alongside top-ranked candidate structures from OrthoMS, DeepMet, and MetGenX. Subsequently, the LLM coordinates three specialized expert roles to evaluate these candidates. Acting as the Mass Spectrometry Expert, the agent interprets fragment ions, neutral losses, and plausible fragmentation pathways to derive core scaffold hypotheses directly from the MS/MS spectrum. Next, acting as the Cheminformatics Expert, the agent evaluates spectral consistency to rank candidates within the multi-tool pool, invoking a formula-constrained PubChem query to supplement candidates when necessary. All evaluated and proposed structures undergo chemical validity and spectral mass-constraint verification via RDKit before incorporating biological context to refine candidate rankings. In the final reasoning stage, the Biochemist role evaluates the top-ranked candidates against the supplied biochemical context and biosynthetic logic, providing structured feedback to guide re-ranking or iterative de novo structural refinement when existing candidates conflict with biological evidence. Integrating fragmentation analysis, chemical verification, and biological plausibility, the MetRO Agent outputs the best-supported candidate as the final Top-1 annotation while omitting stereochemical assignments when MS/MS evidence is insufficient to resolve isomers.

To rigorously benchmark the MetRO Agent without pre-training data leakage, we curated two unseen spectral datasets conditioned on ground-truth molecular formulas and biological context descriptions with all structural identifiers removed (Supplementary Note 3.1). Both datasets were compiled using objective inclusion criteria based on spectral quality and rigorous structural verification, ensuring broad coverage across diverse chemical classes, including lipids, amino acids and peptides, carbohydrates, organic acids, alkaloids, terpenoids, and polyketides (Figure 3b). The Met-2026 dataset comprises 250 experimental MS/MS spectra (119 positive-mode and 131 negative-mode spectra, labeled MET000001 to MET000250) manually standardized from 11 metabolomics studies published in 2026. The NP-InHouse dataset comprises 50 in-house MS/MS spectra (44 positive-mode and 6 negative-mode spectra), encompassing 30 bacterial natural products (NP-B001 to NP-B030) and 20 engineered polyketides (NP-E001 to NP-E020) that have never been deposited in public repositories. Evaluations on Met-2026 primarily utilized GPT-5.5, whose pre-training cutoff predates December 2025, whereas evaluations on NP-InHouse were conducted across four foundation LLMs, namely GPT-5.5, GPT-6 Astra, Gemini 3.8 Flash, and DeepSeek-V4-Pro. Open web search and literature retrieval were strictly disabled throughout all tests, restricting external queries solely to molecular-formula-based candidate structure lookup in PubChem. Across both benchmarks, performance was evaluated across three independent runs against standalone computational tools, direct LLM prompting, and the general biomedical agent Biomni^13^. The prompt design and execution workflow for Biomni are detailed in Supplementary Note 3.4.

### Experimental instruments and materials

High-performance liquid chromatography coupled with high-resolution mass spectrometry (HPLC-HRMS) analyses were performed on an Agilent 1290 Infinity II HPLC system coupled to a 6546 Q-TOF mass spectrometer. HPLC-diode array detector-mass spectrometry (HPLC-DAD-MS) analyses were conducted using an Agilent 1260 HPLC system equipped with a DAD and a 6125B single quadrupole mass selective detector. Semipreparative HPLC was carried out on an Agilent 1260 or a Shimadzu LC-20AD system. For all HPLC analyses, unless otherwise specified, the mobile phase consisted of water containing 0.1% (v/v) formic acid as mobile phase A and acetonitrile containing 0.1% (v/v) formic acid as mobile phase B. Nuclear magnetic resonance (NMR) spectra were acquired on Bruker AVANCE NEO 500 or 600 MHz spectrometers using tetramethylsilane (TMS) as an internal standard. Optical rotations were measured in methanol on a Rudolph Autopol IV-T automatic polarimeter, and ultraviolet (UV) spectra were recorded on a Shimadzu UV-3600 Plus UV-VIS-NIR spectrophotometer. Column chromatography was performed using silica gel (100 to 200 and 200 to 300 mesh, Qingdao Marine Chemical Co., Ltd., Qingdao, China) and Sephadex LH-20 (Merck, Darmstadt, Germany).

The strains *Streptomyces coelicolor* A3(2), *S. avermitilis* MA-4680, *S. cattleya* NRRL 8057, and *S. rapamycinicus* NRRL 5491 were obtained from the China General Microbiological Culture Collection Center (CGMCC). Three culture media were utilized in this study. ISP2 medium contained 0.4 g yeast extract, 1.0 g malt extract, and 0.4 g glucose in distilled water up to 100 mL (pH 7.2). A3M medium contained 2.0 g soluble starch, 2.0 g glycerol, 0.5 g glucose, 0.3 g yeast extract, 1.5 g cottonseed powder, and 1.0 g Diaion HP-20 in distilled water up to 100 mL (pH 7.0). MSF medium contained 2.0 g mannitol and 2.0 g soy flour in distilled water up to 100 mL. For solid plate cultures, 2% (w/v) agar was added to each medium.

### Strain fermentation and metabolomics analysis

Seed cultures of the target strains were prepared by incubating spores or mycelia in liquid ISP2 medium for 2 to 3 days and were subsequently inoculated into fermentation media at a 1% (v/v) inoculum size for secondary metabolite production. For liquid cultures, 0.5 mL of fermentation broth was collected after 7 days of cultivation and lyophilized. The resulting powder was resuspended in 0.5 mL of methanol, subjected to ultrasonication for 15 min, and centrifuged at 13,000 rpm for 10 min. For solid plate cultures, an agar plug (0.5 × 0.5 cm) was excised after 10 days of cultivation, extracted with 0.5 mL of methanol via ultrasonication for 15 min, and centrifuged at 13,000 rpm for 10 min. Supernatants from both culture types were collected for HPLC-HRMS analysis.

Chromatographic separations were achieved on an Agilent Poroshell 120 EC-C18 column (2.1 × 100 mm, 2.7 μm) maintained at 40 °C at a flow rate of 0.4 mL/min. The gradient elution program was set as 5% to 100% B from 0 to 10 min, 100% B from 10 to 14 min, 100% to 5% B from 14 to 14.1 min, and 5% B from 14.1 to 16 min. Full-scan MS and data-dependent acquisition MS/MS spectra were acquired on an Agilent 6546 Q-TOF mass spectrometer equipped with a Dual Agilent Jet Stream electrospray ionization source, and the resulting raw data were preprocessed as described in the section on system-level benchmarking of MetroScope and uploaded to the MetroScope platform for downstream analysis.

### Isolation of products from *S. cattleya*

Solid-state fermentation cultures of *S. cattleya* grown on MSF agar (125 plates, 80 mL/plate) were harvested and extracted twice with a mixture of CH_2_Cl_2_ and MeOH (1:1, v/v, 10 L each time). After solvent removal in vacuo, the crude extract was redissolved in methanol and fractionated by size-exclusion chromatography on a Sephadex LH-20 column eluted with pure methanol. Guided by HPLC-DAD-MS profiling, fractions containing compound **1** were pooled and separated by semipreparative HPLC on an Agilent C18 column (250 × 9.4 mm, 5 μm) at a flow rate of 3.0 mL/min using a linear gradient of 5% to 100% B from 0 to 10 min followed by 100% B from 10 to 14 min. Final purification was achieved on a YMC-Triart C18 column (250 × 10 mm, 5 μm) using isocratic elution with 5% B at a flow rate of 3.0 mL/min to yield compound **1** as a white solid, which was identified as methyl β-D-GlcNAc-(1→4)-MurNAc. NMR and MS/MS data for compound **1** are provided in Supplementary Notes 4.2 and 6.1.

Similarly, guided by HPLC-DAD-MS profiling, Sephadex LH-20 fractions containing cattleyazines were pooled and subjected to semipreparative HPLC on a Shimadzu Shim-pack GIST C18 column (250 × 14 mm, 5 μm) at a flow rate of 5.0 mL/min using a gradient of 5% to 100% B from 0 to 15 min followed by 100% B from 15 to 20 min. A second round of purification was performed on a YMC-Triart Phenyl column (250 × 10 mm, 5 μm) at a flow rate of 4.0 mL/min to afford compounds **2b**, **2d**, **2e**, and **2f** as white solids, designated cattleyazines B, D, E, and F, respectively. The trace congeners **2a** and **2c** were not isolated, and their structures were deduced by MS/MS comparison. NMR and MS/MS data for compounds **2a–2f** are provided in Supplementary Notes 4.3 and 6.2.

### Genome mining and bioinformatic analysis

The genome assemblies of *S. rapamycinicus* NRRL 5491 (NCBI RefSeq: GCF_024298965.1_ASM2429896v1) were obtained from the National Center for Biotechnology Information (NCBI). BGC prediction was performed using antiSMASH 8.0^51^. Structural predictions for polyketide synthase BGCs were conducted by analyzing starter unit loading, chain elongation, offloading, and post-PKS tailoring steps based on domain architectures annotated by antiSMASH, NCBI Conserved Domain Search (CD-Search), and BLAST. Phylogenetic analyses were performed using the FastTree 2.1 plugin in Geneious Prime 2026.0.1 based on amino acid sequence alignments generated with the MAFFT G-INS-i algorithm.

### Isolation of products from *S. rapamycinicus*

The liquid fermentation culture of *S. rapamycinicus* in MSF medium (4 L, cultivated for 7 days) was centrifuged to harvest the supernatant and mycelium separately. The supernatant was extracted three times with ethyl acetate, while the mycelium was extracted three times with methanol under ultrasonication. After removing the solvents in vacuo, the combined crude extracts were suspended in water and sequentially partitioned three times each with petroleum ether and ethyl acetate. The aqueous phase was fractionated on a silica gel column eluted with a step gradient of CH_2_Cl_2_ and MeOH (90:1, 30:1, 10:1, 3:1, and 1:1, v/v) to yield eight fractions (Fr. W1 to Fr. W8). Fractions W4, W5, and W6 were combined and further separated by Sephadex LH-20 column chromatography in methanol to afford seven subfractions (Fr. W4A to Fr. W4G). Subfraction W4F was purified by semipreparative HPLC on a YMC C18 column at 4.0 mL/min using a gradient of 5% to 100% B from 0 to 12 min, 100% B from 12 to 16 min, and 5% B from 16 to 20 min, followed by a second purification using isocratic elution with 50% B at 3.0 mL/min to yield compound **7a**. The previously uncharacterized compound **7a**, designated rapalipic acid A, was obtained as a colorless oil (3.6 mg, 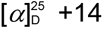 (c = 0.1, MeOH)). NMR and MS/MS data for compound **7a** are provided in Supplementary Notes 5.5 and 6.5.

Compounds **4a** and **4b** were isolated from subfraction W4G on a YMC C18 column at 3.0 mL/min using a gradient of 5% to 50% B from 0 to 12 min, 100% B from 12 to 14 min, and 5% B from 14 to 16 min, and were identified as 7-O-glucuronidated daidzein and 7-O-glucuronidated genistein, respectively. The structure of compound **4c** was assigned by MS/MS comparison as the known compound 7-*O*-glucuronidated 4′-methylgenistein. NMR and MS/MS data for compounds **4a** and **4b**, together with MS/MS data for compound **4c**, are provided in Supplementary Notes 5.2 and 6.3.

Following the same extraction and partitioning procedure, the crude extract from the A3M liquid fermentation culture (6 L, cultivated for 7 days) was separated into petroleum ether, ethyl acetate, and aqueous phases. The ethyl acetate phase was chromatographed on a silica gel column eluted with a step gradient of petroleum ether and ethyl acetate (1:0, 60:1, 40:1, 20:1, 8:1, 1:2, 1:4, 1:8, and 0:1, v/v) followed by CH_2_Cl_2_ and MeOH (9:1, 1:1, and 0:1, v/v) to yield 21 fractions (Fr. E1 to Fr. E21). Fractions E8 to E10 were combined and separated on a Sephadex LH-20 column in methanol to obtain eight subfractions (Fr. E8A to Fr. E8H). Subfraction E8C was purified by semipreparative HPLC on a YMC Phenyl column at 3.0 mL/min using a gradient of 10% to 100% B from 0 to 12 min, 100% B from 12 to 15 min, and 10% B from 15 to 18 min, followed by isocratic elution with 45% B at 3.0 mL/min to yield compound **7b**. The previously uncharacterized compound **7b**, designated rapalipic acid B, was obtained as a colorless oil (1.9 mg, 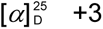 (c = 0.3, MeOH)). NMR and MS/MS data for compound **7b** are provided in Supplementary Notes 5.5 and 6.5.

In addition, fraction E6 was separated on a YMC Phenyl column at 4.0 mL/min using a gradient of 30% to 100% B from 0 to 10 min, 100% B from 10 to 14 min, and 30% B from 14 to 16 min, and further purified on a YMC C18 column at 3.0 mL/min using isocratic elution with 50% and 30% B to afford compounds 11*S*-**5a** and 11*R*-**5a**, which were identified as pteridic acids F and H, respectively. NMR and MS/MS data for compounds 11*S*-**5a** and 11*R*-**5a** are provided in Supplementary Notes 5.3 and 6.4.

## Data availability

Public spectral, structural, and genomic datasets analyzed in this study are available from GNPS (https://gnps.ucsd.edu), MassBank of North America (https://mona.fiehnlab.ucdavis.edu), MassSpecGym (https://huggingface.co/datasets/roman-bushuiev/MassSpecGym), Spectraverse (https://zenodo.org/records/17252773), COCONUT (https://coconut.naturalproducts.net), HMDB (https://hmdb.ca), MassIVE (https://massive.ucsd.edu), and the NCBI RefSeq database under accession GCF_024298965.1.

## Code availability

The complete source code for Neptune, OrthoMS, BioMDF and the five DreaMS-based spectral feature predictors will be made publicly available on GitHub at https://github.com/ELoVer1029/MetroScope-beta upon publication. The MetroScope web platform will be made publicly available upon publication.

