## Supplementary Notes for "Agentic reasoning enables mass spectrometry-guided discovery of metabolic dark matter"

* Corresponding authors: qzwang@xtu.edu.cn, zhanglihan@westlake.edu.cn, zengjy@westlake.edu.cn

### Contents

**Supplementary Notes** ... **1**

**1. System architecture, tool integration, and operational workflows** ... **1**

- 1.1. Tool integration within MetroScope ... 1
- 1.2. Automated preprocessing pipeline (Stage 1) ... 2
- 1.3. Interactive multi-agent analysis (Stage 2) ... 3
- 1.4. MetroScope web service ... 5
- 1.5. Benchmark datasets for MetroScope ... 6

**2. Development of independent algorithms in MetroScope** ... **9**

- 2.1. Development of Neptune ... 9
  - 2.1.1. Architecture of Neptune ... 9
  - 2.1.2. Benchmark of Neptune ... 10
- 2.2. Development of OrthoMS ... 13
  - 2.2.1. Architecture of OrthoMS ... 13
  - 2.2.2. Benchmark of OrthoMS ... 14
- 2.3. Development of BioMDF ... 17
- 2.4. Development of other MS/MS feature prediction models ... 18

**3. Deep MS/MS reasoning by the MetRO Agent** ... **20**

- 3.1. Preparation of the testing datasets ... 20
- 3.2. Workflow of MetRO Agent: metabolite reasoning using LLM ... 20
- 3.3. Performance and ablation results for MetRO Agent ... 22
  - 3.3.1. Performance on the Met-2026 dataset ... 22
  - 3.3.2. Ablation study on key functional modules ... 22
  - 3.3.3. Performance on the NP-InHouse dataset ... 23
  - 3.3.4. Reasoning stability and reproducibility ... 24
  - 3.3.5. Prompt-enhanced reasoning via biochemical context ... 25
- 3.4. Comparison with the Biomedical Agent Biomni ... 26
  - 3.4.1. Initial plan and performance of Biomni (Round 1) ... 26
  - 3.4.2. Revised plan and performance of Biomni (Round 2) ... 28

**4. Discovery of cryptic metabolites from *Streptomyces cattleya* NRRL 8057** ... **30**

- 4.1. Input data ... 30
- 4.2. Structural elucidation of compound 1 ... 31
- 4.3. Structural elucidation and biosynthetic context of compounds 2 ... 33
  - 4.3.1. MetRO Agent input and structural reasoning ... 33
  - 4.3.2. Structural characterization of cattleyazines ... 36
  - 4.3.3. Biosynthetic analysis of cattleyazines ... 41
  - 4.3.4. Systematic benchmarking across conserved biosynthetic motifs ... 42

**5. Metabologenomic study of *Streptomyces rapamycinicus* NRRL 5491** ... **43**

- 5.1. Introduction of *S. rapamycinicus* NRRL 5491 ... 43
- 5.2. Discovery of products from the echoside biosynthetic gene cluster (BGC-20) ... 45
- 5.3. Discovery of products from the elaiophylin biosynthetic gene cluster (BGC-6) ... 50
- 5.4. Discovery of products from the meridamycin biosynthetic gene cluster (BGC-43) ... 55
- 5.5. Discovery of products from the rapalipic acid biosynthetic gene cluster (BGC-35) ... 59

**6. Supplementary NMR data** ... **67**

- 6.1. NMR spectra of product 1 ... 67

  6.2. NMR spectra of products 2b,2d-2f ... 70
  6.3. NMR spectra of products 4a and 4b ... 82
  6.4. NMR spectra of products 5a ... 84
  6.5. NMR spectra of products 7a and 7b ... 86
**7. Supplementary References ... 92**

### Supplementary Notes

These Supplementary Notes provide a technical report on MetroScope, detailing its agentic system architecture, tool integration mechanisms, independent algorithmic architectures, and benchmark evaluations.

#### 1. System architecture, tool integration, and operational workflows

MetroScope integrates 25 specialized mass spectrometry analysis tools and cheminformatics utilities, eight of which were newly developed in-house (Table S1.1). Operationally, the framework follows a two-stage workflow: in Stage 1, core preprocessing modules execute by default to construct a structured analytical context; in Stage 2, users can invoke specific tools or execute complex multi-step discovery pipelines via natural-language prompts.

##### 1.1. Tool integration within MetroScope

All analytical tools and knowledge bases within MetroScope are encapsulated via standardized function-calling protocols and integrated into specialized sub-agents. Acting as the LLM orchestration engine, the Supervisor Agent automatically parses natural-language scientific objectives, configures tool parameters, dispatches computational tasks, and validates outputs within a unified environment.

**Table S1.1.** Summary of integrated tools and databases within MetroScope.

| Tool & Resource | Core Algorithm & Scientific Purpose |
| --- | --- |
| **Mass Spectrometry Analysis Tools** | |
| Molecular Networking[1] | Clustering of spectrally related MS/MS spectra based on fragmentation similarity. |
| Spectral Matching | Direct dereplication of known compounds against experimental spectral libraries. |
| DreaMS[2] | Self-supervised deep learning model for dense spectral embedding generation. |
| MS2IonAdduct[a] | Neural network for predicting precursor adduct forms across ESI modes. |
| MS2NPlikeness[a] | Predictor for estimating natural product likelihood of spectra. |
| MS2Heteroatoms[a] | Predictor for identifying presence of halogen, phosphorus, and sulfur atoms. |
| MS2NPclass[a] | Hierarchical classifier for assigning biological pathways and chemical taxonomy. |
| MS2Glycoside[a] | Binary classifier for detecting glycosidic moieties in mass spectra. |
| SIRIUS Suite[3] | Multi-stage pipeline for formula prediction, fingerprinting, and classification. |
| BUDDY[4] | FDR-controlled molecular formula discovery from high-resolution MS/MS. |
| Neptune[a] | Network propagation algorithm for global molecular formula optimization. |
| OrthoMS[a] | Fault-tolerant latent space alignment model for structural database retrieval. |
| DeepMet[5] | Generative language model for mammalian metabolite candidate proposal. |
| MetGenX[6] | Structure-informed deep generative model for *de novo* metabolite annotation. |
| CFM-ID[7] | Probabilistic graphical model for in silico MS/MS spectrum prediction from structures. |
| Casanovo[8] | Transformer-based deep learning tool for *de novo* peptide sequencing. |
| MS2LDA[9] | Unsupervised topic modeling for extracting shared fragment/loss motifs (Mass2Motifs). |
| Spec2Mol[10] | End-to-end deep learning model translating MS/MS directly into SMILES. |
| MassQL[11] | Domain-specific query language for pattern matching in MS datasets. |
| BioMDF[a] | Biosynthesis-guided Mass Defect Filtering for targeted natural product discovery. |
| MassFormer[12] | Graph transformer for *in silico* MS/MS spectrum prediction from structures. |
| **Cheminformatics Tools & Databases** | |
| RDKit | Cheminformatics library for structure parsing and descriptor calculation. |
| NPClassifier[13] | Taxonomy classification tool for natural product structural organization. |
| PubChem API | Public chemical database API for real-time compound and metadata retrieval. |
| Metabolite Database | Curated compound libraries (COCONUT, HMDB, GNPS, MoNA, Spectraverse). |

[a] Newly developed in-house tools integrated into MetroScope.

#### 1.2. Automated preprocessing pipeline (Stage 1)

Upon uploading raw centroided MS/MS data (.mgf), MetroScope automatically executes a Stage 1 preprocessing pipeline to transform discrete spectral signals into a structured, semantically enriched representation (Figure S1.1). This workflow comprises two complementary analytical modules. First, MetroScope constructs a molecular network via modified cosine similarity and matches individual spectra against reference libraries (GNPS, MoNA, and Spectraverse) to anchor known compounds. Second, MetroScope encodes each spectrum into a 1,024-dimensional embedding via DreaMS to drive five in-house predictors (MS2IonAdduct, MS2NPlikeness, MS2Heteroatoms, MS2NPclass, and MS2Glycoside). Outputs from both modules are then fused into a unified molecular network graph, where each node integrates spectral metadata, reference library hits, predicted adduct types, heteroatom flags, and taxonomic annotations to support downstream multi-agent reasoning.

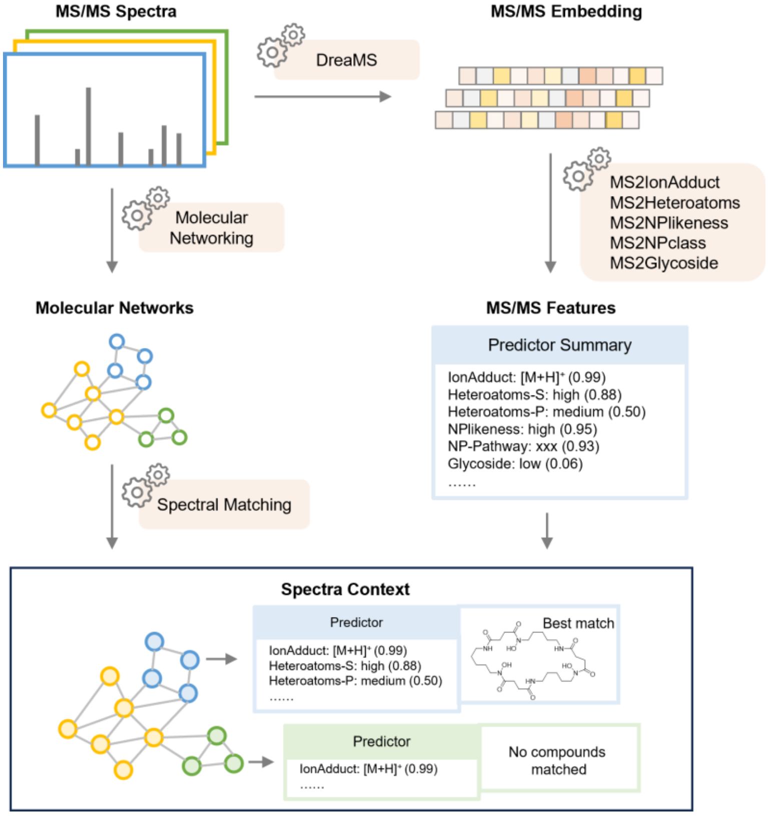

**Figure S1.1**. Overview of the Stage 1 automated preprocessing pipeline.

**Molecular Networking.** To group structurally and biosynthetically related metabolites, MetroScope re-engineers the GNPS molecular networking workflow[1,14] into an automated background pipeline that clusters MS/MS spectra based on pairwise fragmentation similarity (modified cosine score). The module takes a centroided MS/MS dataset (.mgf) as input and outputs a molecular network graph (.graphml) capturing spectral topology across the sample.

**Spectral Matching.** For rapid dereplication of known metabolites, MetroScope queries experimental spectra against a standardized, deduplicated reference library comprising over 977,775 experimental MS/MS spectra integrated from GNPS[15], MoNA, and Spectraverse[16]. Taking individual query MS/MS spectra as input, the module outputs the Top-1 reference match, the corresponding cosine similarity score, and the annotated compound identity.

**DreaMS and In-House Feature Prediction Suite.** To extract database-independent physicochemical and structural semantics directly from fragmentation patterns, MetroScope uses DreaMS[2] to project each raw MS/MS spectrum into a 1,024-dimensional dense embedding, which serves as the shared input for five in-house multilayer perceptron (MLP) classifiers. Specifically, MS2IonAdduct classifies nine common ESI adduct forms ($[M+H]^+$, $[M+NH_4]^+$, $[M+Na]^+$, $[M]^+$, $[M+K]^+$ in positive mode; $[M-H]^-$, $[M+HCOO]^-$, $[M+Cl]^-$, $[M+CH_3COO]^-$ in negative mode); MS2NPlikeness identifies natural product scaffolds (score >= 0); MS2Heteroatoms detects the presence of Cl, Br, F, P, and S; MS2NPclass assigns hierarchical chemical taxonomy (Pathway, Superclass, and Class); and MS2Glycoside detects glycosidic moieties and sugar-like neutral losses. Given raw MS/MS spectra as input, this suite outputs the 1,024-dimensional spectral embeddings alongside multi-dimensional chemical feature annotations for each node. Architectural and training details for these in-house models are provided in Supplementary Note 2.

#### 1.3. Interactive multi-agent analysis (Stage 2)

In Stage 2, MetroScope transitions to an interactive multi-agent reasoning workflow driven by natural-language scientific objectives. Acting as the central orchestration engine, the Supervisor Agent interprets user intent, formulates analytical plans, and dynamically dispatches tasks across three specialized sub-agents, namely the Annotation Agent, the MetRO Agent, and the Query Agent, before synthesizing their outputs into a structured research report. The analytical modules, cheminformatics utilities, and knowledge resources orchestrated during this stage are detailed below.

**BUDDY.** Deployed as the default single-spectrum molecular formula engine, BUDDY[4] performs rapid, false discovery rate (FDR)-controlled formula discovery from high-resolution MS/MS spectra via bottom-up fragmentation interrogation, and is coupled with MS2IonAdduct within MetroScope to accommodate diverse precursor adduct types. Taking a high-resolution MS/MS spectrum and precursor m/z as input, it outputs candidate molecular formulas ranked with FDR confidence estimates.

**Neptune (Network Propagation Tuner).** To resolve single-spectrum formula ambiguities and topological contradictions across connected nodes, Neptune is an in-house network-wide optimization algorithm that propagates chemical formulas across molecular networks using a curated library of 1,307 biochemically rational mass shifts and network-wide topological consensus voting (Supplementary Note 2). Given a molecular network topology and initial BUDDY formula predictions as input, it outputs globally harmonized, re-ranked molecular formulas.

**OrthoMS.** Designed to prevent cascading structural annotation errors caused by inaccurate upstream formula assignments, OrthoMS is an in-house multimodal deep learning model that jointly projects MS/MS spectra and predicted formulas into latent vectors aligned with Morgan fingerprint embeddings of 643,590 reference molecules in a shared latent space (Supplementary Note 2). Taking an MS/MS spectrum and its predicted molecular formula as input, it outputs the Top-5 candidate structures.

**CFM-ID.** CFM-ID[7] is a probabilistic generative model that predicts *in silico* MS/MS fragmentation spectra from chemical structures and ranks candidate compounds against experimental spectra. Within MetroScope, CFM-ID 4.0 is integrated to score candidate structures via simulated spectral matching and to pre-compute theoretical tandem mass spectra for generative candidate pools such as DeepMet. Taking candidate molecular structures (SMILES) and an experimental MS/MS spectrum as input, it outputs predicted MS/MS spectra and similarity-ranked structural candidates.

**DeepMet.** To expand structural coverage for uncharacterized mammalian metabolites, DeepMet[5] leverages a chemical language model to propose plausible molecular candidates. Within MetroScope, generative candidates produced at a sampling frequency greater than 5 are pre-indexed with in silico MS/MS spectra predicted by CFM-ID 4.0 for rapid spectral comparison. Given an MS/MS spectrum and target molecular formula as input, it outputs proposed candidate structures ranked by cosine similarity.

**MetGenX.** MetGenX[6] is a structure-informed deep generative neural network for *de novo* metabolite annotation in untargeted metabolomics, deployed within MetroScope in database-restricted mode to support template-guided structure generation. Taking an MS/MS spectrum and molecular formula constraint as input, it outputs de novo generated candidate SMILES strings.

**Casanovo.** To enable sequence-level elucidation of peptidic natural products and ribosomally synthesized and post-translationally modified peptides, MetroScope integrates Casanovo[8] as a local execution module for transformer-based de novo peptide sequencing directly from tandem mass spectra. Taking a high-resolution MS/MS spectrum as input, it outputs the predicted amino acid sequence.

**MS2LDA.** MS2LDA[9] applies unsupervised topic modeling to extract co-occurring fragment ions and neutral losses (Mass2Motifs) that signify conserved chemical substructures across metabolomics datasets. Taking an MS/MS dataset (.mgf) as input, it outputs extracted Mass2Motifs along with their corresponding substructure annotations.

**Spec2Mol.** Spec2Mol[10] is an end-to-end deep learning model that translates raw MS/MS spectra directly into chemical structures without relying on reference databases, and is invoked within MetroScope as a supplementary generative engine for novel metabolic dark matter when database candidates are rejected. Taking an MS/MS spectrum as input, it outputs de novo generated candidate SMILES strings.

**SIRIUS Tool Suite.** Orchestrated via command-line and API wrappers for comprehensive annotation when explicitly requested or triggered by fallback logic, the SIRIUS suite integrates molecular formula assignment, structural fingerprinting (CSI:FingerID), compound class prediction (CANOPUS), confidence scoring (COSMIC), and de novo structure generation (MSNovelist)[3,17-19]. Given an MS/MS spectrum and precursor *m/z* as input, it outputs predicted formulas, molecular fingerprints, and ranked structural candidates.

**MassQL.** MassQL[11] provides a domain-specific query language for pattern-based mining of diagnostic fragment ions, neutral losses, and intensity ratios across large MS datasets; within MetroScope, the Query Agent translates natural-language hypotheses into formal MassQL queries to execute dataset-wide searches. Taking natural-language search intent or a MassQL query string as input, it outputs matching spectrum IDs and associated annotations.

**BioMDF.** Upgraded from our previously developed NegMDF algorithm[20], BioMDF is an in-house biosynthesis-guided mass defect filtering algorithm compatible with both positive and negative ESI modes as well as MS/MS precursor filtering, and is dynamically parameterized by the Query Agent using predicted core formulas and enzymatic modification ranges (Supplementary Note 2). Given a core skeleton formula and modification tolerance bounds as input, it outputs a list of candidate precursor m/z values and filtered MS/MS spectra.

**MassFormer.** MassFormer[12] is a graph transformer neural network that predicts high-resolution tandem mass spectra directly from chemical structures, enabling MetroScope to simulate theoretical fragmentation spectra for candidate molecules lacking experimental library entries. Taking a target molecular structure (SMILES) as input, it outputs a predicted MS/MS spectrum.

**RDKit.** Integrated as the core cheminformatics utility for chemical structure validation and processing, RDKit performs SMILES canonicalization, exact molecular weight and formula recalculation, stereochemistry checking, substructure matching, and Tanimoto similarity computation. Taking molecular structures (SMILES or Mol objects) as input, it outputs standardized structures, physicochemical properties, and structural validity or similarity metrics.

**NPClassifier.** NPClassifier[13] is a deep learning-based structural taxonomy tool used within MetroScope to categorize candidate natural products according to their biosynthetic origins. Taking a candidate molecular structure (SMILES) as input, it outputs hierarchical classifications across biosynthetic pathway, superclass, and class levels.

**PubChem API.** Accessed via a programmatic REST interface, the PubChem API enables real-time retrieval of chemical metadata, synonyms, bioactivity records, and literature cross-references to enrich structural candidates during MetRO Agent reasoning. Taking chemical identifiers (such as molecular formulas, InChIKeys, or SMILES) as input, it outputs matching compound records and associated biochemical annotations.

**Metabolite Database.** MetroScope integrates consolidated reference structure repositories, including COCONUT, HMDB, GNPS, MoNA, and Spectraverse, to support formula-constrained structure retrieval and dereplication across diverse biological domains. Taking target molecular formulas or structural queries as input, these databases return matching candidate structures and compound metadata.

#### 1.4. MetroScope web service

To lower local software deployment barriers and provide accessible computational metabolomics to the scientific community, MetroScope has been implemented as an interactive web platform with a bilingual (English/Chinese) interface and will be made publicly available upon publication. The platform is organized into a three-pane collaborative workspace that integrates task management, transparent multi-agent reasoning, and interactive spectral visualization.

1. **Task and Workspace Navigation (Left Panel)**. Users can initialize new analytical sessions (+ New task), search historical tasks, and manage isolated project workspaces that track uploaded raw files and executed background jobs independently.
2. **Conversational Multi-Agent Workspace (Center Panel)**. Researchers upload MS/MS datasets, select optional reference datasets, and submit natural-language scientific queries through an interactive prompt console. For each turn, the interface exposes the Supervisor Agent's real-time intent parsing and sub-agent routing trace alongside tool execution summaries and structured analytical reports, ensuring end-to-end interpretability.
3. **Interactive Results and Molecular Network Viewer (Right Panel).** All intermediate and final files, including raw spectra, enriched molecular networks, and tabular annotation summaries, can be filtered by file type, searched, and downloaded directly. Upon completion of Stage 1 preprocessing, the viewer renders an interactive force-directed molecular network displaying node, edge, and cluster statistics, color-coded cluster legends, dynamic graph re-layout controls, and a clickable Node Info inspector panel for examining individual spectral metadata, Stage 1 chemical feature predictions, and structural annotations.

#### 1.5. Benchmark datasets for MetroScope

To evaluate task planning, tool selection, and multi-agent reasoning capabilities, we constructed a research-oriented benchmark dataset derived from 24 published and in-house mass spectrometry studies spanning mammalian, plant, fungal, bacterial, and marine organism samples. Detailed descriptions of projects P01 through P24 are provided below.

**P01_MSV000080673 (Human fecal samples).** This project involves metabolomic profiling of *Homo sapiens* fecal samples containing sildenafil and its biotransformation products[21], which are characterized by a diagnostic fragment ion at *m/z* 311.1508 (also documented in MassQL SI Note 4.6). Data were obtained from MassIVE (accession MSV000080673).

**P02_MSV000082971 (Human urine samples).** This project focuses on mining acylcarnitine metabolites from *Homo sapiens* urine samples[22], characterized by a diagnostic product ion at *m/z* 85.0284 and a neutral loss of 59.0735 Da (MassQL SI Note 4.21). Data were obtained from GNPS (task ID: 29d3b6766c48449e8587f146ed146bb3).

**P03_MSV000085944 (Human blood and skin samples).** This project investigates diphenhydramine and related metabolites in *Homo sapiens* blood and skin, using the characteristic diphenyl cation at *m/z* 167.0857 as a structural probe (MassQL SI Notes 4.23 and 4.24)[11]. Data were obtained from MassIVE (accession MSV000085944).

**P04_MetGenX (Mammalian biological samples).** This project compiles negative-mode MS/MS spectra across five mammalian sample types comprising BV2 microglial cells, mouse brain tissue, mouse liver tissue, NIST human plasma, and NIST human urine, obtained from the supplementary dataset of the MetGenX study[6].

**P05_MSV000087711 (Plant herbarium samples).** This project analyzes metabolomic extracts from *Solanum* herbarium specimens that produce steroidal glycoalkaloids containing a nitrogen atom in the aglycone moiety[23]. Diagnostic steroid-like fragment ions at *m/z* 396.32, 273.22, 255.21, and 253.19 serve as targeted spectral probes (MassQL SI Note 4.17). Data were obtained from GNPS (task ID: a5c3f79864e843fb833abc5371e067c5).

**P06_MSV000087872 (Plant extracts).** This project examines diverse plant metabolic extracts containing ribosomally synthesized and post-translationally modified peptides (RiPPs)[24], including the side-chain-macrocyclic peptide moroidin, using characteristic amino acid iminium ions as detection probes (MassQL SI Note 3.2.2). Data were obtained from GNPS (task ID: 5044e88d892c46ca97245524ff54f25a).

**P07_MSV000088562 (Plant extracts).** This project explores the metabolome of *Stryphnodendron pulcherrimum*[25], a tannin-rich plant species, leveraging diagnostic gallic acid derivative fragment ions at *m/z* 169.01 and 125.02 for targeted discovery (MassQL SI Note 4.9). Data were obtained from MassIVE (accession MSV000088562).

**P08_MSV000084030 (Fungal culture extracts).** This project comprises untargeted metabolomics of fungal culture extracts supplemented with iron to evaluate iron-responsive metabolite mining (MassQL SI Notes 3.3.1 to 3.3.3)[26]. Data were obtained from GNPS (task ID: 15db20b6e9194773a4a359bea3a87258).

**P09_MSV000088153 (Fungal culture extracts).** This project profiles the metabolome of the fungus *Penicillium atramentosum* RS17, focusing on the identification of a putative meleagrin analogue at *m/z* 403.16 (MassQL SI Note 3.4.2)[11]. Data were obtained from GNPS (task ID: d0fe853234dc454d8d9d9f0169d8f40c).

**P10_MassQL42 (Bacterial culture extracts).** This project focuses on mining fusaricidin depsipeptides from *Paenibacillus sp.*, utilizing a diagnostic product ion at *m/z* 256.2389 and a neutral loss of 255.23 Da as query constraints (MassQL SI Note 4.2)[11]. Data were obtained from

GNPS (task ID: 9ef11868efa94bde892d27101bb579a4).

**P11_MassQL324 (Environmental samples).** This project screens repository-scale environmental MS/MS datasets for organophosphate compounds using the diagnostic phosphate fragment ion at *m/z* 98.9847 (MassQL SI Note 3.2.4)[11]. Data were obtained from GNPS (task ID: cf943d6808ed4d7da441184f531a62c3).

**P12_MSV000078667 (Marine sponge extracts).** This project analyzes whole-tissue extracts of the marine sponge *Theonella swinhoei*, which harbors over 40 bioactive polyketides and modified peptides across seven structural classes, including polytheonamides[27] and onnamide A[28]. Data were obtained from MassIVE (accession MSV000078667).

**P13_MSV000081318 (Marine sponge extracts).** This project profiles extracts of the marine sponge *Theonella swinhoei*, whose symbiotic bacterium Candidatus *Entotheonella serta* biosynthesizes diverse specialized metabolites including theonellamides[29]. Data were obtained from MassIVE (accession MSV000081318).

**P14_MSV000085141 (Marine sponge extracts).** This project investigates the metabolome of the marine sponge *Mycale hentscheli*, a known producer of the bioactive polyketides mycalamide A, pateamine A, and peloruside A[30]. Data were obtained from MassIVE (accession MSV000085141).

**P15_MSV000078568 (Marine cyanobacterial extracts).** This project examines marine cyanobacterial extracts enriched in chlorinated and brominated natural products such as malyngamide C, applying an isotope-pattern-guided screening strategy for Cl/Br signatures (MassQL SI Note 4.25)[11]. Data were obtained from GNPS (task ID: 2825a9cac84f4e72b21774fca3efbd25).

**P16_MSV000078839 (Bacterial culture extracts).** This project encompasses metabolomic profiling across 146 *Streptomyces* strains producing numerous known natural products, including salinamides, desferrioxamines, rosamicins, actinomycins, and enterocins[31]. Data were obtained from GNPS (task ID: 840eadb054f74d74ae42152a08ed9628).

**P17_MSV000080427 (Bacterial culture extracts).** This project investigates *Xanthomonas albilineans*, which produces albicidins, a family of non-ribosomal peptide and polyketide hybrid antibiotics, enabling analog discovery via characteristic fragment ions and neutral losses (MassQL SI Note 3.2.1)[32]. Data were obtained from GNPS (task ID: 21e62cc66dec4add91e6bfb03cfaf298).

**P18_MSV000083835 (Bacterial culture extracts).** This project profiles the metabolome of *Streptomyces clavuligerus*, a prolific producer of clavulanic acid, cephamycin C, naringenin, and tunicamycins[33]. Data were obtained from MassIVE (accession MSV000083835).

**P19_MSV000084945 (Bacterial culture extracts).** This project explores the metabolome of the *Burkholderia cepacia* complex, targeting trimethoprim-containing natural products via their diagnostic fragment ion at *m/z* 123.0665 (MassQL SI Note 4.4)[11]. Data were obtained from GNPS (task ID: 717832a6d96a47b2be9f166ce7f41c5d).

**P20_MSV000085018 (Bacterial culture extracts).** This project analyzes multiple *Pseudomonas* strains that produce aminoglycoside natural products such as brasilicardin, using characteristic aminoglycoside fragment ions at *m/z* 204, 186, and 168 (MassQL SI Note 4.8)[34]. Data were obtained from GNPS (task ID: 2c5aeb3641a440a2b07d8a8c06f41f97).

**P21_InHouse_Sco (Bacterial culture extracts).** This in-house project evaluates metabolomic profiling and targeted spectral querying on *Streptomyces coelicolor* A3(2) cultured across ISP2, A3M, and MSF media in both positive and negative ESI modes. Details of MS/MS data acquisition are provided in the Methods section.

**P22_InHouse_Sav (Bacterial culture extracts).** This in-house project comprises untargeted MS/MS analysis of *Streptomyces avermitilis* MA-4680 grown in liquid and solid fermentation media across positive and negative ionization modes. Details of MS/MS data acquisition are provided in the Methods section.

**P23_InHouse_Sca (Bacterial culture extracts).** This in-house project evaluates product discovery in *Streptomyces cattleya* NRRL 8057[20]. Details of MS/MS data acquisition are provided in the Methods section.

**P24_InHouse_Sra (Bacterial culture extracts).** This in-house project benchmarks biosynthesis-guided metabologenomics across four biosynthetic gene clusters in *Streptomyces rapamycinicus* NRRL 5491[35]. Details of MS/MS data acquisition are provided in the Methods section.

### 2. Development of independent algorithms in MetroScope

Under the MetroScope framework, we have developed eight independent metabolomics algorithms to support multi-tool synergy, deep structural reasoning, and cross-omics discovery.

#### 2.1. Development of Neptune

Molecular formula prediction is a critical step in metabolomics annotation and serves as the foundation for downstream database retrieval and de novo structure generation. Existing formula annotation tools, such as SIRIUS[3] and BUDDY[4], have achieved strong single-spectrum performance. However, these conventional approaches treat each MS/MS spectrum as an isolated computational unit, overlooking the inherent biochemical relationships among metabolites in biological samples. Structurally related metabolites frequently originate from shared biosynthetic pathways, retaining a common core scaffold decorated with specific enzymatic modifications such as methylation or glycosylation. Consequently, these analogues group together in molecular networks, where mass differences between connected nodes reflect defined biochemical transformations. Because single-spectrum methods ignore this network topology, they often assign chemically inconsistent formulas to adjacent nodes within the same cluster. To overcome this limitation, we developed Neptune (Network Propagation Tuner), a network propagation algorithm that globally refines and harmonizes molecular formula assignments across molecular networks through topological consensus voting.

##### 2.1.1. Architecture of Neptune

The workflow of the Neptune algorithm consists of three main stages: (1) Mass shift database construction; (2) Spectral reading and networking; and (3) Network-wide consistency optimization.

**(1) Mass shift database construction.**

The foundation of Neptune is a curated library of biochemically rational mass shifts constructed by integrating spectra-derived and structure-derived candidates. Specifically, we combined frequent empirical mass differences extracted from the suspect-GNPS library[36] with high-frequency structural transformations derived from natural product similarity networks in the COCONUT database[37]. Both candidate sets were merged, deduplicated, and curated with their exact elemental formula transitions, such as +14.0157 Da ($+CH_2$, methylation) and +15.9949 Da (+O, oxidation), yielding a library of 1,307 curated mass shifts. This curated reference ensures that network propagation steps correspond to biochemically valid formula transformations.

**(2) Spectral reading and networking.**

Within the MetroScope framework, raw metabolomics data are first partitioned into independent clusters by molecular networking, based on the premise that spectra within the same cluster share close biochemical relationships. For each cluster, Neptune constructs a biochemically constrained topological network through three sequential operations:

- **Mass neutralization and alignment.** For each spectrum node, its precursor *m/z* is converted to a neutral monoisotopic mass by accounting for the mass offset of its predicted adduct type (e.g., $[M+H]^+$, $[M–H]^-$).
- **Topological edge construction.** Neptune evaluates pairwise neutral mass differences among nodes within each cluster. Whenever a mass difference matches a theoretical

transformation in the 1,307-entry library within a predefined mass error tolerance (default 10 ppm), a directed chemical transition edge is established between the connected nodes.

- **Isolated node recovery.** To prevent excessive network sparsification caused by minor spectral noise, a relaxed mass-matching step is applied to reconnect isolated nodes to plausible mass-ordered neighbors when valid library transitions exist, allowing them to participate in downstream propagation.

Following network reconstruction, Neptune retrieves initial single-spectrum molecular formula predictions and associated confidence estimates (false discovery rates, FDR) from BUDDY, which serves as the primary prior annotation engine due to its open-source availability and local deployability.

**(3) Network-wide consistency optimization.**

For each reconstructed cluster, Neptune performs network-wide consensus optimization to reconcile local formula ambiguities and topological contradictions by integrating prior single-spectrum predictions with the mass-shift network.

- **Anchor-guided formula propagation.** Neptune first identifies high-confidence prior annotations within each cluster to serve as anchor nodes (seeds). Starting from these reliable anchors, candidate molecular formulas are iteratively propagated outward along the directed mass-shift edges to deduce plausible formulas for neighboring nodes.
- **Physicochemical filtering and path pruning.** To ensure that only chemically meaningful formulas are propagated, every generated candidate is validated against standard physicochemical rules, including allowed elemental compositions (C, H, N, O, P, S, and halogens), elemental ratio bounds, non-negative double bond equivalents (DBE), and valence parity. Propagation paths that violate mass accuracy constraints or exceed the maximum search depth are pruned to prevent cumulative drift.
- **Topology-aware consensus voting and adaptive fusion.** Because multi-path propagation can generate competing formula candidates for a given node, Neptune aggregates propagation support through a consensus voting scheme that jointly accounts for anchor reliability, mass accuracy, and local node connectivity to prevent high-degree hub nodes from dominating the network. For ambiguous or lower-confidence nodes, prior single-spectrum scores and normalized network consensus votes are combined via an adaptive fusion strategy.
- **Conservative replacement criterion.** Finally, to avoid over-correcting predictions that are already reliable, a propagated formula replaces the original Top-1 assignment only when its fused consensus score exceeds the prior candidate by a confidence-dependent safety margin, while directly prioritizing high-consensus, low-mass-error candidates for nodes with weak initial priors. Through this optimization process, Neptune resolves the blind spots and topological contradictions inherent in single-spectrum formula prediction.

##### 2.1.2. Benchmark of Neptune

Neptune is an algorithm that leverages spectral correlation networks to collaboratively optimize molecular formula annotations. Given its core mechanism, Neptune is particularly well-suited for mass spectrometry datasets exhibiting inherent structural associations, such as spectral clusters generated by molecular networking. To closely mirror this practical application scenario, we performed rigorous sampling and topological clustering across multiple public datasets during benchmark evaluations (detailed procedures are provided in the Methods section).

##### (1) Algorithm Configuration and Ablation Study

The current Neptune framework primarily relies on BUDDY to generate initial molecular formula candidates and their FDR scores. However, because native BUDDY lacks the capability to predict precursor ion adducts, its default calculations are restricted to standard protonated ([M+H]+) and deprotonated ([M-H]-) ion species. This restrictive assumption limits both annotation coverage and accuracy in complex biological samples. To overcome this limitation, we integrated an in-house adduct prediction model, MS2IonAdduct (abbreviated as A), into the MetroScope framework to enable deep coupling with BUDDY (abbreviated as B) and Neptune (abbreviated as N). To systematically evaluate the independent contribution of each module, we established the following ablation configurations and baseline controls:

- B: Applies BUDDY alone for formula prediction, defaulting to [M+H]+ and [M-H]- ion modes for positive and negative spectra, respectively.
- A+B (Front-end integration): Employs MS2IonAdduct to predict precursor adduct types prior to formula inference by BUDDY.
- B+N (Back-end network optimization): Applies Neptune to perform network-level collaborative reconciliation and correction on initial formula predictions generated by BUDDY using default adducts.
- A+B+N (The complete pipeline): Deeply integrates predicted adduct types into both the initial formula inference stage and the subsequent network propagation phase in Neptune.
- S (External baseline): Evaluates SIRIUS, widely recognized as a state-of-the-art benchmark tool in the field, for comprehensive performance comparison.

##### (2) Benchmark on GNPS dataset

We first conducted a preliminary evaluation of the aforementioned algorithmic architectures on the GNPS dataset, a complex natural product spectral library unseen by BUDDY during training. Incorporating either the adduct prediction module (A+B) or the Neptune network propagation module (B+N) independently yielded substantial performance gains over standalone BUDDY, elevating Top-1 accuracy to 56.90% and 51.81%, respectively. More importantly, combining both modules into the complete pipeline (A+B+N) further elevated Top-1 accuracy to 65.58%, representing an absolute improvement of 25.64 percentage points over the baseline (Table S2.1). This gain underscores Neptune's ability to rectify ambiguous or erroneous single-spectrum predictions via consensus propagation across the global molecular network.

**Table S2.1**. Benchmark of Neptune on the GNPS dataset.

| Dataset | Methods* | Top-1 | Top-2 | Top-3 | Top-4 | Top-5 |
| --- | --- | --- | --- | --- | --- | --- |
| GNPS ($N$=13,267) | S | 29.84% | 39.23% | 43.19% | 46.48% | 48.95% |
| | B | 39.94% | 41.86% | 42.42% | 42.70% | 42.84% |
| | A+B | 56.90% | 59.21% | 59.86% | 60.14% | 60.31% |
| | B+N | 51.81% | 53.95% | 54.38% | 54.58% | 54.75% |
| | A+B+N | 65.58% | 68.20% | 68.71% | 68.93% | 69.22% |

Note: S, SIRIUS; B, BUDDY; A, MS2IonAdduct; N, Neptune.

##### (3) Large-scale Multi-dataset Extension Validation

To further evaluate the robustness and broad applicability of Neptune, we extended our benchmark to 14 additional metabolite and natural product spectral libraries curated from the

MoNA platform, spanning diverse mass spectrometry instruments and sample types. Specifically, the MoNA-Met benchmark comprises spectra from Fiehn HILIC, EMBL-MCF, EMBL-MCF-2.0, MetaSci, and RIKEN IMS Oxidized Phospholipids, whereas the MoNA-NP benchmark encompasses BMDMS-NP, Vaniya/Fiehn NP Library, PFP NP Library, UVPD Library, HCD Natural Product Library, MetaboBASE, Polyphenol, TOF_alkaloids, and ReSpect. Across nearly all evaluated sub-libraries, the Neptune-optimized pipeline (A+B+N) consistently outperformed every standalone baseline (Table S2.2). This consistent cross-platform superiority highlights the generalizability of mass-shift-constrained network propagation across diverse chemical spaces and instrument types.

**Table S2.2**. Benchmark of Neptune on the MoNA dataset.

| Dataset | Methods* | Top-1 | Top-2 | Top-3 | Top-4 | Top-5 |
| --- | --- | --- | --- | --- | --- | --- |
| MoNA-Met ($N$=3,693) | S | 31.60% | 36.72% | 39.59% | 42.51% | 44.54% |
| | B | 48.52% | 52.26% | 53.80% | 54.64% | 55.13% |
| | A+B | 53.64% | 57.68% | 59.22% | 60.09% | 60.52% |
| | B+N | 54.67% | 58.33% | 59.90% | 60.98% | 61.28% |
| | A+B+N | 61.09% | 64.93% | 66.40% | 67.48% | 67.75% |
| MoNA-NP ($N$=25,759) | S | 16.36% | 22.45% | 25.38% | 27.80% | 29.68% |
| | B | 30.22% | 30.75% | 30.89% | 30.95% | 30.99% |
| | A+B | 44.68% | 46.19% | 46.62% | 46.81% | 46.95% |
| | B+N | 43.29% | 44.16% | 44.31% | 44.39% | 44.45% |
| | A+B+N | 53.02% | 55.15% | 55.67% | 55.89% | 56.11% |

Note: S, SIRIUS; B, BUDDY; A, MS2IonAdduct; N, Neptune.

#### 2.2. Development of OrthoMS

In untargeted metabolomics annotation, database retrieval is critical for identifying and dereplicating known metabolites. Conventional retrieval tools typically rely on exact molecular formulas as a rigid filter to restrict the structural search space. Although integrating BUDDY and Neptune within the MetroScope framework substantially improves formula assignment, complex mass spectrometry data inevitably introduce upstream prediction errors that propagate into downstream structural elucidation.

To overcome this error propagation, we developed OrthoMS, a fault-tolerant structural database retrieval algorithm. Rather than applying molecular formulas as a hard filter, OrthoMS takes both the MS/MS spectrum and the predicted molecular formula as joint inputs, fusing them via a deep neural network into a unified joint embedding. This multimodal representation is aligned with the Morgan fingerprints of candidate compounds in a shared latent space. By balancing fragmentation patterns with formula priors, OrthoMS can anchor the correct structural neighborhood using spectral features even when upstream formula predictions are inaccurate. The implementation details are described below.

##### 2.2.1. Architecture of OrthoMS

###### (1) Training dataset and data preprocessing.

To train and rigorously evaluate the OrthoMS model, we utilized Spectraverse[16], a large-scale mass spectrometry dataset purpose-built for machine learning (downloaded on March 15, 2026). To prevent spectra from the same molecule or homologous chemical scaffolds from overlapping across the training, validation, and test sets, we adopted a strict structure-disjoint partitioning strategy. Specifically, we used the first 14 characters of each molecule's InChIKey (InChIKey14), which encode its 2D topological connectivity skeleton, as the grouping key to partition the dataset into training, validation, and test sets at an 8:1:1 ratio. This ensures that all spectra derived from the same core scaffold, regardless of collision energy or precursor adduct mode, are strictly confined to a single subset.

During preprocessing, raw MS/MS spectra are standardized into normalized peak representations (m/z and relative intensity pairs) with padding and masking to handle variable peak counts, and minor mass perturbations are applied during training to improve robustness against instrumental mass drift. In parallel, the input molecular formula is encoded as an elemental composition representation, while the ground-truth molecular structure is converted into a Morgan fingerprint via RDKit to serve as the structural supervision target.

###### (2) Model architecture and representation learning.

The core mechanism of OrthoMS is to project both mass spectral inputs and candidate molecular structures into a shared, normalized latent space so that cross-modal compatibility can be evaluated via cosine similarity. The model comprises two main components: a Spectral Encoder and a Structural Encoder.

- Spectral Encoder. The Spectral Encoder employs a dual-track design comprising a Spectral Topology Track and an Elemental Composition Track. The Spectral Topology Track encodes continuous m/z and intensity features and processes the peak sequence through a Transformer encoder to capture global inter-peak relationships and fragmentation patterns. Concurrently, the Elemental Composition Track encodes stoichiometric and mass constraints from the candidate molecular formula via a non-linear neural network. Outputs from both tracks are fused and normalized to form a unified joint spectral embedding.

- Structural Encoder. Candidate molecular structures are converted into Morgan fingerprints and mapped through a residual multilayer perceptron (MLP) network into normalized structural embeddings of matching dimensionality in the shared latent space.
- Multi-task contrastive training. OrthoMS is trained using a multi-task contrastive learning objective that jointly optimizes three aspects: (i) cross-modal alignment to maximize similarity between paired spectra and ground-truth structures; (ii) chemical-manifold preservation to encourage structurally similar molecules (based on fingerprint similarity) to remain proximal in the latent space; and (iii) orthogonal regularization between the topological and elemental tracks to discourage redundant encoding and promote functional decoupling. Models were trained with standard gradient-based optimization, and checkpoints were selected based on validation retrieval performance on the scaffold-disjoint split.

###### (3) Multi-stage retrieval and reference library construction.

For large-scale database searching, OrthoMS executes a multi-stage retrieval and rescoring pipeline rather than applying the predicted molecular formula as a hard filter. Given a query spectrum, the pipeline first applies a dynamic precursor mass window to eliminate physically implausible candidates, then performs rapid coarse screening in the shared latent space using cosine similarity between the query spectral embedding and pre-computed structural embeddings. Retained candidates are subsequently recalibrated based on precursor mass accuracy and re-ranked by integrating latent-space similarity with mass-deviation consistency to produce the final Top-K predictions.

To support this retrieval pipeline, we compiled and harmonized major public metabolite repositories, including COCONUT, GNPS, MoNA, and HMDB (data frozen on March 15, 2026). All SMILES strings were validated and standardized using RDKit, with missing metadata (InChIKeys, exact masses, and molecular formulas) recalculated directly from standardized structures. Redundant entries sharing the same InChIKey14 were collapsed into a single consensus record while preserving cross-database source metadata. All 643,590 curated reference molecules were batch-encoded into normalized structural embeddings and indexed for fast retrieval.

##### 2.2.2. Benchmark of OrthoMS

###### (1) Ablation Study on Modality Contributions

We evaluated OrthoMS on a scaffold-split test set of 46,108 spectra from the Spectraverse dataset using Top-1 to Top-20 retrieval accuracies and top-1 Tanimoto structural similarity. Three model configurations were compared: the complete OrthoMS model (retaining full MS/MS spectra, elemental compositions, and orthogonal constraints), "w/o formula" (zeroing out element count vectors to remove chemical priors), and "w/o spectra" (masking peak sequences to omit spectral inputs). Across all metrics, the complete OrthoMS model consistently outperformed both ablated variants (Table S2.3). Specifically, removing molecular formula priors caused Top-1 accuracy to drop sharply from 31.16% to 7.01%, while omitting spectral inputs reduced Top-1 accuracy to 21.29%. These results demonstrate that both modalities are indispensable, as molecular formulas provide essential mass and elemental constraints to narrow the candidate space, whereas fragmentation spectra supply critical topological discrimination.

**Table S2.3**. Benchmark of OrthoMS on the Spectraverse dataset.

| Methods | Top-1 (%) | Top-5 (%) | Top-20 (%) | Tanimoto Similarity@1 |
| --- | --- | --- | --- | --- |
| OrthoMS | 31.16 (30.47-31.87) | 58.07 (57.32-58.81) | 76.13 (75.49-76.78) | 0.6123 (0.6065-0.6179) |
| OrthoMS w/o formula | 7.01 (6.63-7.41) | 25.30 (24.61-25.96) | 53.57 (52.83-54.32) | 0.2981 (0.2935-0.3028) |
| OrthoMS w/o spectra | 21.29 (20.65-21.94) | 44.99 (44.17-45.74) | 66.88 (66.16-67.57) | 0.4992 (0.4938-0.5045) |

Note: Values in parentheses indicate 99.9% confidence intervals calculated via non-parametric bootstrap with 20,000 resamples.

##### (2) Performance Comparison with Baseline Tools

To benchmark OrthoMS against existing structure elucidation tools, we evaluated the algorithm on the MassSpecGym dataset[38] after rigorously filtering out all metabolites present in the training set. Using ground-truth molecular formulas as input across the remaining 15,923 spectra of completely unseen molecules, OrthoMS achieved Top-1 and Top-5 retrieval accuracies of 37.27% and 71.63%, respectively, surpassing all competing baselines including analogous retrieval tools (CFM-ID[7], ICEBERG[39], and MetFrag[40]) as well as the generative model MetGenX[6] operating in database-restricted mode (Table S2.4). Notably, although the closest competitor MetGenX achieved a comparable Top-1 accuracy of 36.44%, it trailed substantially in Top-5 (51.06%) and Top-20 (62.88%) accuracies compared with OrthoMS (71.63% and 87.42%).

**Table S2.4**. Benchmark of OrthoMS on the MassSpecGym dataset (N=15,923).

| Methods | Top-1 (%) | Top-5 (%) | Top-20 (%) | Tanimoto Similarity@1 |
| --- | --- | --- | --- | --- |
| OrthoMS | 37.27 (36.01-38.53) | 71.63 (70.49-72.81) | 87.42 (86.56-88.25) | 0.5916 (0.5819-0.6011) |
| CFM-ID | 22.19 (21.14-23.28) | 47.23 (45.90-48.56) | 62.46 (61.19-63.75) | 0.3723 (0.3623-0.3817) |
| MetGenX | 36.44 (35.16-37.73) | 51.06 (49.74-52.35) | 62.88 (61.60-64.13) | 0.4806 (0.4692-0.4918) |
| ICEBERG* | 16.66 (15.08-18.21) | 39.55 (37.49-41.64) | 64.98 (62.92-67.07) | 0.4770 (0.4639-0.4898) |
| MetFrag | 35.73 (34.47-36.97) | 58.87 (57.61-60.15) | 75.42 (74.27-76.49) | 0.5245 (0.5145-0.5350) |

Note: Values in parentheses indicate 99.9% confidence intervals calculated via non-parametric bootstrap with 20,000 resamples. For ICEBERG, metrics were evaluated using its actual number of predicted spectra (N=5,836) as the denominator.

##### (3) Robustness Against Incorrect Formula Predictions

To examine fault tolerance when upstream formula assignments contain errors, we evaluated OrthoMS on the MassSpecGym dataset using initial formula predictions generated by BUDDY. Although BUDDY achieved a formula prediction accuracy of 49.46% on this dataset, the coupled BUDDY and OrthoMS pipeline maintained overall Top-1 and Top-5 structural retrieval accuracies of 19.71% and 49.86%, respectively (Table S2.5). Stratifying the dataset by formula correctness further revealed that OrthoMS achieved an 86.41% Top-20 accuracy on the 7,876 spectra with correct formula predictions, while still retaining Top-1 and Top-5 accuracies of 10.28% and 34.35% on the 8,047 spectra with incorrect formula predictions. Unlike traditional tools that rely on rigid formula filtering, OrthoMS leverages MS/MS spectral features to preserve substantial retrieval accuracy under upstream formula uncertainty.

**Table S2.5**. Fault-tolerance evaluation using BUDDY-predicted formulas (MassSpecGym)

| Methods | Top-1 (%) | Top-5 (%) | Top-20 (%) | Tanimoto Similarity@1 |
| --- | --- | --- | --- | --- |
| BUDDY+OrthoMS ($N$=15,923) | 19.71 (18.70-20.70) | 49.86 (48.55-51.16) | 69.52 (68.30-70.75) | 0.3757 (0.3664-0.3855) |
| BUDDY right formula + OrthoMS ($N$=7,876) | 29.36 (27.74-31.11) | 65.71 (63.90-67.41) | 86.41 (85.16-87.71) | 0.5354 (0.5219-0.5485) |
| BUDDY wrong formula + OrthoMS ($N$=8,047) | 10.28 (9.22-11.36) | 34.35 (32.62-36.06) | 52.98 (51.21-54.72) | 0.2195 (0.2087-0.2305) |

Note: Values in parentheses indicate 99.9% confidence intervals calculated via non-parametric bootstrap with 20,000 resamples.

##### (4) End-to-End Multi-Tool Evaluation on the Combined Dataset

To evaluate full-pipeline synergy under realistic analytical conditions, we constructed a combined unseen benchmark by merging the three datasets used in the Neptune evaluation and removing all molecules present in the OrthoMS training set, resulting in 9,669 spectra. Top-1 molecular formulas predicted by the combined MS2IonAdduct, BUDDY, and Neptune workflow were directly supplied as inputs to downstream structural retrieval tools (Table S2.6). Across this end-to-end benchmark, OrthoMS achieved Top-1, Top-5, and Top-20 retrieval accuracies of 13.73%, 33.61%, and 50.24%, respectively, along with a mean Top-1 Tanimoto similarity of 0.3409, outperforming MetGenX, MetFrag, CFM-ID, and ICEBERG.

**Table S2.6**. Benchmark on the joint unseen GNPS and MoNA dataset (N = 9,669).

| Methods | Top-1 (%) | Top-5 (%) | Top-20 (%) | Tanimoto Similarity@1 |
| --- | --- | --- | --- | --- |
| OrthoMS | 13.73 (12.62-14.87) | 33.61 (32.05-35.16) | 50.24 (48.63-51.83) | 0.3409 (0.3296-0.3524) |
| CFM-ID | 6.67 (5.86-7.53) | 17.92 (16.63-19.15) | 30.72 (29.14-32.25) | 0.2192 (0.2112-0.2275) |
| MetGenX | 10.77 (9.75-11.74) | 19.65 (18.36-21.01) | 25.15 (23.71-26.58) | 0.1902 (0.1792-0.2015) |
| ICEBERG* | 5.85 (4.96-6.76) | 17.59 (16.18-19.05) | 31.19 (29.53-32.94) | 0.1759 (0.1665-0.1857) |
| MetFrag | 9.17 (8.24-10.18) | 21.58 (20.25-22.93) | 33.77 (32.19-35.39) | 0.2137 (0.2035-0.2238) |

Note: Top-1 molecular formulas predicted by the MS2IonAdduct, BUDDY, and Neptune pipeline were used as inputs. Values in parentheses indicate 99.9% confidence intervals calculated via non-parametric bootstrap with 20,000 resamples. For ICEBERG, metrics were evaluated on positive-mode spectra only (N = 7,423) due to lack of negative-mode model support.

#### 2.3. Development of BioMDF

Linking biosynthetic gene clusters to metabolomics data, known as metabologenomics, remains a challenging task in natural product discovery. Previously, we developed NegMDF[20], an algorithm tailored for modular polyketide synthases that predicts core polyketide scaffolds and enzymatic modifications from a target BGC to define two-dimensional mass defect filtering (MDF) windows (exact mass versus mass defect) for prioritizing candidate metabolites. Within the MetroScope framework, we substantially upgraded NegMDF into BioMDF with three key enhancements (Figure S2.1).

**(1) Expanded chemical applicability.** BioMDF extends beyond modular polyketide synthase products to support any natural product class with definable biosynthetic rules and MDF boundaries, including terpenes and aromatic polyketides.

**(2) Dual ionization mode compatibility.** Whereas NegMDF was restricted to negative-ion ESI due to the facile in-source fragmentation of modular type I polyketides in positive mode, BioMDF flexibly processes data acquired in both positive and negative ionization modes.

**(3) Transition from MS1 to MS2 targeted screening.** Rather than extracting features from full-scan MS1 data, BioMDF directly screens precursor *m/z* values from MS/MS spectral files (.mgf format), seamlessly integrating into downstream spectral annotation workflows.

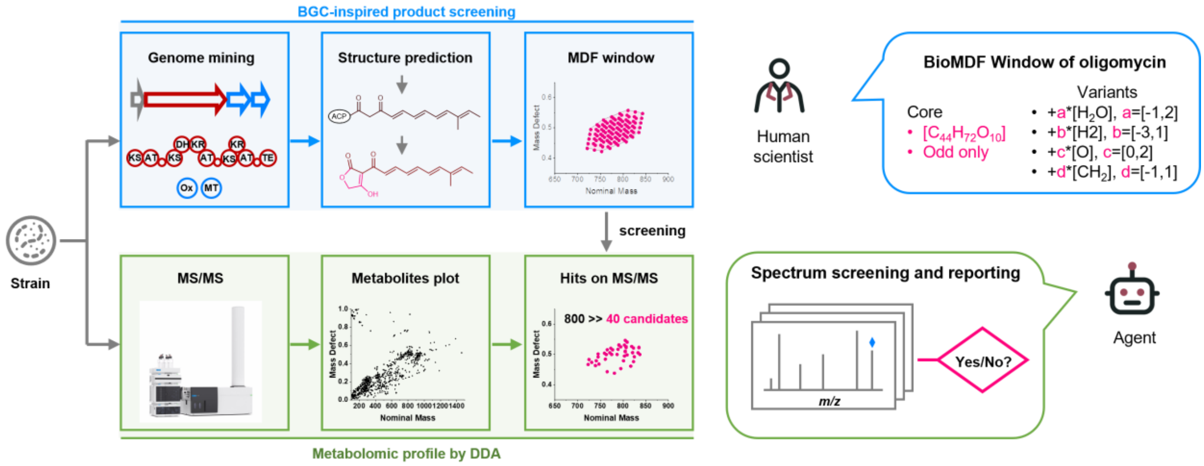

**Figure S2.1**. Workflow for BioMDF.

Within MetroScope, BioMDF supports interactive screening based on BGC-predicted structural variations through structured natural-language prompts, such as the following example.

*MDF screening of oligomycin: [C44H72O10], Odd, +[O]*[0,2], +[CH2]*[-1,1], +[H2O]*[-1,2], +[H2]*[-3,1]*

In this command, **[C44H72O10]** defines the core scaffold formula, and **Odd** specifies the precursor nominal mass parity (Odd, Even, or Any for nitrogen-rule filtering), and the trailing terms indicate permissible additions or losses of specific elements or functional groups relative to the core scaffold. The Query Agent automatically parses these parameters, computes exact MDF windows across applicable adducts, and runs BioMDF to filter MS/MS datasets for biosynthetically consistent candidates.

#### 2.4. Development of other MS/MS feature prediction models

To support downstream molecular formula inference and structural elucidation, we developed five MS/MS feature prediction models under a unified deep-learning framework, namely MS2IonAdduct, MS2NPlikeness, MS2Heteroatoms, MS2NPclass, and MS2Glycoside.

##### (1) Dataset and Spectral Representation

All five models were trained on the Spectraverse dataset[16] (frozen on March 15, 2026), which encompasses 488,797 MS/MS spectra derived from 44,297 distinct structures (44,237 unique 2D scaffolds defined by InChIKey14). Raw MS/MS spectra were encoded into 1,024-dimensional dense embeddings using the pre-trained DreaMS model[2]. Supervisory labels were generated independently for each task using the np-likeness-scorer tool[41] (natural product likeness), NPClassifier[13] (Pathway, Superclass, Class, and Glycoside annotations), and ground-truth molecular formulas (heteroatom presence).

To prevent data leakage, MS2IonAdduct, MS2Heteroatoms, MS2NPclass, and MS2Glycoside were partitioned using a scaffold-level grouped split (80:10:10 over unique InChIKey14 scaffolds), with minor stratification adjustments for MS2NPclass and MS2Glycoside to ensure rare-class representation in the training split. MS2NPlikeness was partitioned using a grouped split based on complete InChI strings (80:10:10). While MS2NPlikeness, MS2NPclass, and MS2Glycoside operate directly on the 1,024-dimensional DreaMS embeddings, MS2IonAdduct and MS2Heteroatoms additionally incorporate precursor m/z as a concatenated input feature.

##### (2) MS2IonAdduct: Adduct Ion Prediction Model

MS2IonAdduct comprises two independent multi-class multilayer perceptron (MLP) classifiers trained separately for positive-ion mode ($[M+H]^+$, $[M+NH_4]^+$, $[M+Na]^+$, $[M]^+$, and $[M+K]^+$) and negative-ion mode ($[M-H]^-$, $[M+HCOO]^-$, $[M+Cl]^-$, and $[M+CH_3COO]^-$) using class-weighted cross-entropy loss. On the independent test set, at a confidence threshold of 0.95, the positive-ion model achieved 88.30% accuracy (67.52% coverage) and the negative-ion model achieved 90.76% accuracy (87.35% coverage). At a relaxed threshold of 0.20 (100% coverage), accuracies were 76.88% and 86.08%, respectively. During deployment within MetroScope, the classifier assigns the highest-probability adduct via argmax without thresholding.

##### (3) MS2NPlikeness: Natural Product Likeness Scoring Model

Continuous scores from np-likeness-scorer (ranging from –5 to 5) were binarized at a threshold of 0 to distinguish natural product-like scaffolds from synthetic or non-natural product compounds. The model employs a regularized MLP trained with class-weighted binary cross-entropy loss, with the decision threshold tuned on the validation set to maximize F1-score. On the independent test set, MS2NPlikeness achieved an F1-score of 0.8916, with accuracy, precision, and recall of 0.8543, 0.8693, and 0.9150, respectively.

##### (4) MS2Heteroatoms: Heteroatom Presence Prediction Model

MS2Heteroatoms consists of five independent binary MLP classifiers trained to detect Cl, Br, F, P, and S from DreaMS embeddings concatenated with precursor m/z. To handle severe class imbalance and improve generalization, models were trained with smoothed class-weighted binary cross-entropy loss, regularization, and input noise injection, with per-element decision thresholds selected by maximizing validation F1-score. On the independent test set, the models achieved F1-scores of 0.5157 (Cl), 0.4897 (Br), 0.4768 (F), 0.8840 (P), and 0.5847 (S), with corresponding accuracies of 0.9383, 0.9840, 0.9334, 0.9799, and 0.8975.

##### (5) MS2NPclass: Natural Product Ontology Classification Model

MS2NPclass jointly predicts hierarchical biosynthetic taxonomy across Pathway, Superclass, and Class levels using a three-head cascaded residual MLP architecture, in which predictions from higher taxonomic levels are fed forward to inform finer-grained classification heads. The model was optimized with a joint class-weighted cross-entropy objective incorporating regularization to mitigate overfitting. On the independent test set, MS2NPclass achieved accuracies of 74.87% (Pathway), 55.18% (Superclass), and 39.47% (Class).

##### (6) MS2Glycoside: Glycoside Identification Model

MS2Glycoside is a binary MLP classifier operating on DreaMS embeddings to detect glycosidic moieties, trained with standard binary cross-entropy loss, regularization, and input noise injection, with its decision threshold tuned on the validation set to maximize F1-score. On the independent test set, MS2Glycoside achieved an F1-score of 0.7204, with accuracy, precision, and recall of 0.9003, 0.7076, and 0.7336, respectively.

### 3. Deep MS/MS reasoning by the MetRO Agent

Under the MetroScope framework, we explored the direct application of large language models (LLMs) to MS/MS spectral interpretation. Here, we curated two LLM-unseen benchmark datasets, Met-2026 and NP-InHouse, to rigorously evaluate the performance of our LLM-driven spectral reasoning workflow.

#### 3.1. Preparation of the testing datasets

**Met-2026 dataset**. To ensure an unbiased evaluation of LLM-assisted spectral interpretation and eliminate data leakage from pre-training exposure to published literature, we curated the Met-2026 benchmark dataset. Encompassing 11 metabolomics studies published in 2026, this dataset was assembled by screening for rigorous structural identification evidence and spectral availability. In total, 250 high-quality spectra (119 in positive ion mode and 131 in negative ion mode), sourced from public repositories or manually extracted from supplementary materials, were standardized into MGF format, assigned traceable identifiers (MET000001 to MET000250), and paired with ground-truth structures confirmed in the source publications.

**NP-InHouse dataset.** To assess the capabilities of frontier LLMs on complex natural products, we curated an internal benchmark dataset, NP-InHouse, comprising 50 MS/MS spectra (44 in positive ion mode and 6 in negative ion mode) acquired in our laboratory. These compounds originate from recently published or currently unpublished studies, representing 30 bacterial natural metabolites (NP-B001 to NP-B030) and 20 enzymatic engineering polyketides (NP-E001 to NP-E020). None of these raw spectra have ever been deposited into public spectral repositories.

**Dataset input.** During evaluation, structural identity labels (including compound names and SMILES strings) were stripped from the input files. For each spectrum, the exact molecular formula was provided alongside biological context descriptions (such as sample type and organism source) to evaluate structural elucidation conditioned on a known molecular formula. Testing on the Met-2026 dataset primarily utilized GPT-5.5, whose official knowledge cutoff predates December 2025, ensuring no exposure to 2026 literature. Evaluation on the NP-InHouse dataset was model-version agnostic because these spectra have never been publicly released. Open web search and literature retrieval were strictly disabled during benchmarking, restricting external queries solely to formula-based candidate structure lookup in PubChem.

#### 3.2. Workflow of MetRO Agent: metabolite reasoning using LLM

We constructed MetRO Agent, a deep MS/MS reasoning workflow centered on LLMs (Figure S3.1). This workflow investigates whether coupling LLM-driven reasoning with a multi-source candidate pool can surpass the annotation coverage limits and false-positive constraints of standalone computational tools. Initializing from a candidate pool provided by the Annotation Agent, MetRO Agent simulates multiple specialized domain roles to execute fragmentation assignment, spectral matching, and multi-dimensional verification against chemical databases and biological context prompts. When logical discrepancies arise, a limited-turn feedback-driven correction loop is triggered. Throughout the workflow, each MS/MS spectrum is processed as an independent computational task.

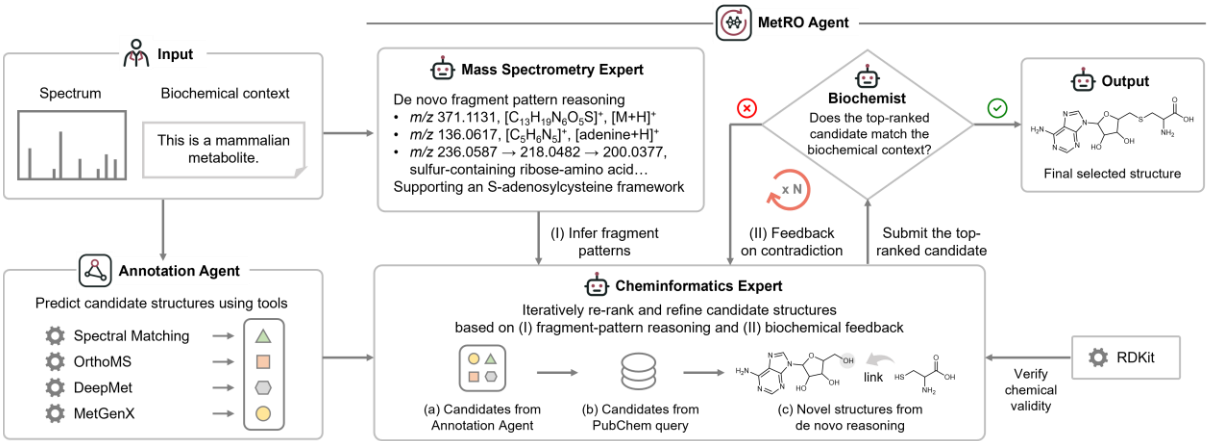

**Figure S3.1**. Schematic overview of the MetRO workflow.

**(1) Spectral Input.** The dataset is partitioned into independent single-spectrum tasks processed sequentially. Inputs for each spectrum include the MS/MS peak list (*m/z* and intensity pairs), precursor *m/z*, molecular formula, adduct type, ionization mode (ESI+/ESI–), and optional biological context (e.g., host or strain source and biosynthetic background). Prior to reasoning, basic consistency checks are performed to verify the physical coherence of the spectral inputs.

**(2) Multi-Tool Candidate Pool Construction**. Initial candidate structures for each spectrum are aggregated from four sources orchestrated by the Annotation Agent: reference library matching hits and top-ranked candidates from OrthoMS, DeepMet, and MetGenX. These predictions, together with their associated scores and cross-tool consensus information, form the initial candidate pool for downstream evaluation.

**(3) Mass Spectrometry Expert: Fragmentation Pattern Analysis**. Acting as the Mass Spectrometry Expert, the LLM interprets the MS/MS spectrum based on the precursor information, ionization mode, and fragment peak list. This step identifies diagnostic fragment ions, neutral losses, and plausible fragmentation pathways to generate mechanistic core-scaffold hypotheses.

**(4) Cheminformatics Expert: Structural Reasoning and Evaluation**. Synthesizing the fragmentation analysis, the Cheminformatics Expert evaluates and ranks candidate structures according to their spectral consistency. When the initial pool lacks a satisfactory match, a formula-constrained PubChem query is invoked to expand the candidate set. All evaluated and proposed structures are validated using RDKit to ensure chemical validity and compliance with spectral mass and formula constraints before integrating biological context for further refinement.

**(5) Biochemist Role: Bio-Anchored Re-derivation**. The Biochemist role evaluates the top-ranked candidates against the supplied biochemical context and biosynthetic logic. If inconsistencies arise, structured feedback is returned to the Cheminformatics Expert to guide candidate re-ranking or, when existing candidates cannot reconcile the biochemical evidence, iterative *de novo* structural refinement. All revised structures remain subject to downstream chemical and spectral validity checks.

**(6) Structural Output**. Integrating fragmentation analysis, chemical verification, and biological plausibility, the workflow outputs the best-supported candidate as the final Top-1 structure. When MS/MS evidence is insufficient to resolve positional or stereoisomers, stereochemical assignments are omitted. Throughout the workflow, each spectrum is processed independently without cross-spectrum referencing, and all tool predictions serve strictly as candidate inputs rather than ground truth.

#### 3.3. Performance and ablation results for MetRO Agent

##### 3.3.1. Performance on the Met-2026 dataset

To evaluate the structural elucidation capability of MetRO Agent, we benchmarked it on the Met-2026 dataset (N = 250) against four standalone computational tools, two direct-prompting LLM baselines, and the domain-general agent framework Biomni across three independent runs. Top-1 accuracy disregarded stereochemistry and accepted protonation-equivalent and tautomer-equivalent structures, while missing or invalid predictions were counted as incorrect.

MetRO (GPT-5.5) achieved a mean Top-1 accuracy of 72.80% ± 0.40% and a mean Tanimoto similarity of 86.60% ± 0.17%, substantially outperforming all competing approaches (Table S3.1). Specifically, MetRO exceeded the strongest standalone computational tool (OrthoMS) by 28.80 percentage points in Top-1 accuracy and 22.16 percentage points in Tanimoto similarity. Compared with direct prompting using the identical GPT-5.5 backbone, MetRO improved Top-1 accuracy by 26.27 percentage points, underscoring the value of structured multi-role reasoning. Furthermore, MetRO outperformed the general-purpose agent Biomni in accuracy while maintaining much lower run-to-run variance.

**Table S3.1.** Performance comparison of MetRO on the Met-2026 dataset (N = 250).

| Methods | Run-1 (%) | Run-2 (%) | Run-3 (%) | Top-1 Accuracy (Mean ± SD, %) | Tanimoto Similarity (Mean ± SD, %) |
| --- | --- | --- | --- | --- | --- |
| MetRO (GPT-5.5) | 73.20 | 72.40 | 72.80 | 72.80 ± 0.40 | 86.60 ± 0.17 |
| LLM (GPT-5.5) | 46.80 | 46.80 | 46.00 | 46.53 ± 0.46 | 54.61 ± 1.03 |
| LLM (GPT-6 Astra) | 42.40 | 42.80 | 43.20 | 42.80 ± 0.40 | 46.28 ± 0.89 |
| Biomni | 56.00 | 50.00 | 46.00 | 50.67 ± 5.03 | 71.48 ± 5.36 |
| Spectral Matching | 41.20 | 41.20 | 41.20 | 41.20 ± 0.00 | 48.03 ± 0.00 |
| OrthoMS | 44.00 | 44.00 | 44.00 | 44.00 ± 0.00 | 64.44 ± 0.00 |
| DeepMet | 41.20 | 41.20 | 41.20 | 41.20 ± 0.00 | 57.13 ± 0.00 |
| MetGenX | 34.80 | 34.80 | 34.80 | 34.80 ± 0.00 | 61.94 ± 0.00 |

Notes: Run-1 to Run-3 report Top-1 accuracy (%). SD is the sample standard deviation across three runs (ddof = 1). Tanimoto similarity is expressed as a percentage. Missing or invalid predictions contribute zero to both metrics.

##### 3.3.2. Ablation study on key functional modules

The full workflow integrates the Annotation Agent, which supplies a multi-tool candidate pool, with the MetRO Agent, which performs deep MS/MS reasoning and database verification. To decouple the contribution of cross-agent collaboration from that of MetRO's internal reasoning components, we conducted a progressive ablation study on the Met-2026 dataset (N = 250) using the GPT-5.5 backbone (Table S3.2).

**Table S3.2**. Ablation study results for MetRO workflow on the Met-2026 dataset (N= 250).

| Methods | Experimental Condition | Top-1 Accuracy (%) |
| --- | --- | --- |
| Full workflow (Annotation + MetRO) | Integrated Annotation Agent candidate pool, MS fragmentation reasoning, and PubChem validation | 72.80 |
| MetRO w/o Annotation Agent | Removed Annotation Agent candidate pool; relies on MetRO internal reasoning and PubChem | 64.40 |
| MetRO w/o Annotation Agent & PubChem | Removed Annotation Agent and PubChem; relies solely on LLM intrinsic knowledge and MS fragmentation parsing | 57.20 |
| MetRO w/o Annotation Agent & MS/MS reasoning | Removed Annotation Agent and MS/MS fragmentation parsing; basic structural screening and PubChem only | 52.80 |
| LLM Baseline (GPT-5.5 direct prompting) | Unconstrained direct response without the agent framework | 46.53 |

Notes: All ablation variants were evaluated using the GPT-5.5 backbone on the Met-2026 dataset (N = 250).

First, ablating the Annotation Agent to remove the multi-source candidate pool (Spectral Matching, OrthoMS, DeepMet, and MetGenX) reduced Top-1 accuracy from 72.80% to 64.40% (a drop of 8.40 percentage points), quantifying the benefit of front-end tool integration in narrowing the structural search space. Next, starting from this standalone MetRO configuration, we ablated two internal pillars of MetRO. Removing supplementary PubChem database retrieval and verification caused accuracy to decline to 57.20% (a further 7.20 percentage point reduction), demonstrating that external database checks effectively curtail structural hallucinations from parametric LLM memory. Further ablating mechanistic MS/MS fragmentation parsing by the Mass Spectrometry Expert role reduced accuracy to 52.80%, compared with 46.53% for unconstrained direct prompting of GPT-5.5. Collectively, these results confirm that cross-agent candidate generation, external chemical verification, and mechanistic fragmentation reasoning contribute additively to overall annotation accuracy.

##### 3.3.3. Performance on the NP-InHouse dataset

To evaluate blind structural elucidation within the challenging chemical space of natural products, we benchmarked MetRO on the internal NP-InHouse dataset (N = 50, comprising 30 bacterial natural metabolites in NP-B and 20 enzymatic engineering products in NP-E) and assessed its compatibility across four foundation LLMs, including GPT-6 Astra, GPT-5.5, DeepSeek-V4-Pro, and Gemini 3.8 Flash.

Consistent with the Met-2026 results, MetRO outperformed all standalone computational tools, direct-prompting LLM baselines, and the general-purpose agent Biomni across every evaluated backbone (Table S3.3). Specifically, MetRO (GPT-6 Astra) achieved the highest mean Top-1 accuracy of 48.67%, closely followed by MetRO (Gemini 3.8 Flash) at 48.00%, exceeding the strongest standalone tool (OrthoMS) by over 20% and Biomni (24.67%) by 24%. Moreover, integrating any proprietary (GPT-6 Astra, GPT-5.5, Gemini 3.8 Flash) or open-source (DeepSeek-V4-Pro) foundation model into MetRO boosted Top-1 accuracy by 24% to 34% over its corresponding direct-prompting baseline, confirming that the performance gains arise primarily from MetRO's multi-role reasoning and candidate-verification architecture rather than reliance on a single foundation model.

**Table S3.3.** Performance comparison of MetRO on the NP-InHouse dataset (N = 50)

| Methods | Run-1 (%) | Run-2 (%) | Run-3 (%) | Top-1 Accuracy (Mean ± SD, %) | Tanimoto Similarity (Mean ± SD, %) |
|---|---|---|---|---|---|
| MetRO (GPT-6 Astra) | 44.00 | 54.00 | 48.00 | 48.67 ± 5.03 | 57.75 ± 1.63 |
| MetRO (GPT-5.5) | 40.00 | 38.00 | 38.00 | 38.67 ± 1.15 | 51.74 ± 2.05 |
| MetRO (Deepseek-V4-Pro) | 42.00 | 42.00 | 42.00 | 42.00 ± 0.00 | 52.89 ± 0.79 |
| MetRO (Gemini 3.8 Flash) | 48.00 | 48.00 | 48.00 | 48.00 ± 0.00 | 57.03 ± 2.07 |
| LLM (GPT-6 Astra) | 22.00 | 18.00 | 16.00 | 18.67 ± 3.06 | 16.84 ± 1.94 |
| LLM (GPT-5.5) | 12.00 | 20.00 | 10.00 | 14.00 ± 5.29 | 19.42 ± 5.52 |
| LLM (Deepseek-V4-Pro) | 8.00 | 8.00 | 8.00 | 8.00 ± 0.00 | 22.66 ± 3.72 |
| LLM (Gemini 3.8 Flash) | 28.00 | 24.00 | 20.00 | 24.00 ± 4.00 | 39.79 ± 1.68 |
| Biomni | 36.00 | 18.00 | 20.00 | 24.67 ± 9.87 | 40.89 ± 7.07 |
| Spectral Matching | 16.00 | 16.00 | 16.00 | 16.00 ± 0.00 | 16.37 ± 0.00 |
| OrthoMS | 28.00 | 28.00 | 28.00 | 28.00 ± 0.00 | 41.53 ± 0.00 |
| DeepMet | 0.00 | 0.00 | 0.00 | 0.00 ± 0.00 | 15.40 ± 0.00 |
| MetGenX | 18.00 | 18.00 | 18.00 | 18.00 ± 0.00 | 26.67 ± 0.00 |

Notes: Run-1 to Run-3 report Top-1 accuracy (%). SD is the sample standard deviation across three runs (ddof = 1). Tanimoto similarity is expressed as a percentage. Missing or invalid predictions contribute zero to both metrics.

##### 3.3.4. Reasoning stability and reproducibility

Because LLMs exhibit inherent stochasticity during token generation, output stability and reproducibility are essential prerequisites for scientific deployment. To evaluate consistency across independent executions, we quantified valid prediction counts, three-run structural consensus, pairwise agreement, and Cohen's kappa coefficients across three runs on both the Met-2026 and NP-InHouse datasets. On the Met-2026 dataset, MetRO (GPT-5.5) generated chemically valid structures for all 250 spectra in every run (250/250) and achieved identical 2D planar structures across all three runs for 227 spectra (90.80%), with pairwise agreement reaching 93.60% to 94.00% and Cohen's kappa coefficients ranging from 0.936 to 0.940 (Table S3.4). By contrast, direct-prompting LLM baselines suffered from frequent invalid or missing predictions, resulting in low three-run consensus rates (36.40% to 37.60%), whereas Biomni yielded a consensus rate of 45.20% and substantially lower Cohen's kappa values (0.519 to 0.579). Deterministic standalone tools exhibited identical predictions across runs (kappa = 1.000), though with reduced valid coverage for Spectral Matching and DeepMet.

**Table S3.4**. Prediction stability and reproducibility on the Met-2026 dataset (N = 250).

| Methods | Valid predictions in all three runs (n) | Three-run structural consensus, n/250 (%) | Pairwise structural agreement (%)[1] | Structural Cohen’s κ[1] |
| --- | --- | --- | --- | --- |
| MetRO (GPT-5.5) | 250 | 227/250 (90.80) | 94.00 / 94.00 / 93.60 | 0.940 / 0.940 / 0.936 |
| LLM (GPT-5.5) | 128 | 94/250 (37.60) | 46.40 / 41.60 / 46.40 | 0.846 / 0.775 / 0.827 |
| LLM (GPT-6 Astra) | 93 | 91/250 (36.40) | 40.00 / 40.40 / 40.80 | 0.971 / 0.980 / 1.000 |
| Biomni | 250 | 113/250 (45.20) | 55.20 / 52.00 / 58.00 | 0.551 / 0.519 / 0.579 |
| Spectral Matching | 135 | 135/250 (54.00) | 54.00 / 54.00 / 54.00 | 1.000 / 1.000 / 1.000 |
| OrthoMS | 246 | 246/250 (98.40) | 98.40 / 98.40 / 98.40 | 1.000 / 1.000 / 1.000 |
| DeepMet | 206 | 206/250 (82.40) | 82.40 / 82.40 / 82.40 | 1.000 / 1.000 / 1.000 |
| MetGenX | 226 | 226/250 (90.40) | 90.40 / 90.40 / 90.40 | 1.000 / 1.000 / 1.000 |

[1] Pairwise values are ordered Run-1 vs Run-2 / Run-1 vs Run-3 / Run-2 vs Run-3. Structural Cohen’s κ compares predicted molecular identities and is calculated only for spectra with valid predictions in both runs. High conditional κ should therefore be interpreted alongside overall consensus and agreement rates.

A similar stability advantage was observed on the more challenging NP-InHouse dataset across all evaluated foundation models (Table S3.5). Across the four LLM backbones, MetRO maintained high valid prediction coverage (45/50 to 48/50 spectra) and achieved three-run structural consensus rates of 48.00% to 56.00%. Conversely, direct-prompting baselines experienced severe output instability on complex natural products, with three-run consensus dropping to 4.00% to 28.00%, while Biomni achieved 36.00% consensus. Collectively, these results confirm that incorporating RDKit validation, physicochemical constraints, and closed-loop multi-role feedback effectively stabilizes generative LLM reasoning for reproducible structural annotation.

**Table S3.5**. Prediction stability and reproducibility on the NP-InHouse dataset (N = 50).

| Methods | Valid predictions in all three runs (n) | Three-run structural consensus, n/50 (%) | Pairwise structural agreement (%)[1] | Structural Cohen’s κ[1] |
| --- | --- | --- | --- | --- |
| MetRO (GPT-6 Astra) | 46 | 27/50 (54.00) | 56.00 / 54.00 / 74.00 | 0.603 / 0.569 / 0.801 |
| MetRO (GPT-5.5) | 48 | 24/50 (48.00) | 58.00 / 60.00 / 60.00 | 0.599 / 0.607 / 0.620 |
| MetRO (Deepseek-V4-Pro) | 48 | 28/50 (56.00) | 62.00 / 58.00 / 76.00 | 0.641 / 0.599 / 0.788 |
| MetRO (Gemini 3.8 Flash) | 45 | 24/50 (48.00) | 52.00 / 52.00 / 66.00 | 0.560 / 0.536 / 0.729 |
| LLM (GPT-6 Astra) | 8 | 8/50 (16.00) | 18.00 / 16.00 / 16.00 | 1.000 / 1.000 / 1.000 |
| LLM (GPT-5.5) | 7 | 2/50 (4.00) | 16.00 / 6.00 / 8.00 | 0.708 / 0.308 / 0.314 |
| LLM (Deepseek-V4-Pro) | 16 | 2/50 (4.00) | 10.00 / 10.00 / 8.00 | 0.219 / 0.279 / 0.166 |
| LLM (Gemini 3.8 Flash) | 27 | 14/50 (28.00) | 34.00 / 34.00 / 36.00 | 0.597 / 0.557 / 0.611 |
| Biomni | 50 | 18/50 (36.00) | 54.00 / 40.00 / 58.00 | 0.535 / 0.395 / 0.575 |
| Spectral Matching | 13 | 13/50 (26.00) | 26.00 / 26.00 / 26.00 | 1.000 / 1.000 / 1.000 |
| OrthoMS | 49 | 49/50 (98.00) | 98.00 / 98.00 / 98.00 | 1.000 / 1.000 / 1.000 |
| DeepMet | 38 | 38/50 (76.00) | 76.00 / 76.00 / 76.00 | 1.000 / 1.000 / 1.000 |
| MetGenX | 31 | 31/50 (62.00) | 62.00 / 62.00 / 62.00 | 1.000 / 1.000 / 1.000 |

[1] Pairwise values are ordered Run-1 vs Run-2 / Run-1 vs Run-3 / Run-2 vs Run-3. Structural Cohen’s κ is calculated only for spectra with valid predictions in both runs. High conditional κ should be interpreted alongside overall consensus and agreement rates.

##### 3.3.5. Prompt-enhanced reasoning via biochemical context

In the MetRO workflow, the Biochemist role translates user-provided biochemical context into concrete structural constraints and evaluates their consistency against candidate structures. While generic descriptions (such as broad taxonomic origins) offer limited discriminatory power among structural isomers with comparable spectral support, specific biochemical priors, including enzymatic systems, starter or extender precursors, and reaction conditions, substantially narrow the structural hypothesis space.

The NP-InHouse E-subset comprises 20 enzymatic engineering products derived from reprogrammed polyketide synthase (PKS) and non-ribosomal peptide synthetase (NRPS) pathways. To evaluate context sensitivity, we paired each spectrum with a Basic Prompt specifying only the general engineered PKS or PKS-NRPS origin (without specific precursor or feed details) and an Enhanced Prompt providing spectrum-specific in vitro pathway descriptions, starter and extender precursors (including substrate SMILES where available), CoA-forming enzymes, amino-acid substrates, and cofactors. All four foundation LLM backbones were then evaluated under both conditions across three independent runs (Table S3.6).

**Basic Prompt:**

*"This is an in vitro product of an engineered PKS-NRPS hybrid pathway."*

**Enhanced Prompt:**

*"This is an in vitro product of an engineered PKS-NRPS hybrid pathway. The feed contained octanoic acid as the PKS starter precursor, methylmalonate as a PKS extender precursor, and alanine for NRPS incorporation."*

**Table S3.6**. Effects of enhanced prompts on the NP-InHouse E-subset (N = 20)

| **Methods** | **Basic Prompt** | | **Enhanced Prompt** | | |
| --- | --- | --- | --- | --- | --- |
| | Hits of Runs (n/20) | Accuracy (Mean±SD, %) | Hits of Runs (n/20) | Accuracy (Mean±SD, %) | Accuracy Gain (Mean, %) |
| MetRO (GPT-6 Astra) | 2/20,7/20,4/20 | 21.67 ± 12.58 | 14/20,13/20,13/20 | 66.67 ± 2.89 | +45.00 |
| MetRO (GPT-5.5) | 1/20,1/20,1/20 | 5.00 ± 0.00 | 6/20,6/20,8/20 | 33.33 ± 5.77 | +28.33 |
| MetRO (DeepSeek-V4-Pro) | 1/20,1/20,1/20 | 5.00 ± 0.00 | 4/20,5/20,4/20 | 21.67 ± 2.89 | +16.67 |
| MetRO (Gemini 3.8 Flash) | 4/20,5/20,4/20 | 21.67 ± 2.89 | 7/20,9/20,6/20 | 36.67 ± 7.64 | +15.00 |

Notes: Hits report Top-1 correct predictions per run across three independent runs. SD denotes the sample standard deviation (ddof = 1).

Incorporating enhanced biochemical prompts markedly improved Top-1 accuracy across all four evaluated LLMs on the NP-InHouse E-subset, yielding mean gains of +15.00% to +45.00% and peaking at 66.67% ± 2.89% with MetRO (GPT-6 Astra) (Table S3.6). These consistent improvements across diverse proprietary and open-source backbones demonstrate that the MetRO framework effectively translates granular biochemical context into structural constraints to resolve complex engineered metabolites, regardless of the underlying foundation model.

#### 3.4. Comparison with the Biomedical Agent Biomni

Biomni is an advanced, general-purpose biomedical AI agent capable of end-to-end task planning, autonomous tool utilization, and multi-step reasoning, including metabolite annotation. To systematically assess its capability in small-molecule structure elucidation from tandem mass spectra, we evaluated Biomni via its web platform (https://biomni.stanford.edu/) in September 2026.

##### 3.4.1. Initial plan and performance of Biomni (Round 1)

We provided Biomni with experimental MS/MS spectra from the Met-2026 dataset (N = 250), together with exact molecular formulas, ion adduct states, and biological context prompts. Biomni was allowed to access external computational tools and databases, including PubChem and spectral repositories, while literature searches and preprint retrieval were prohibited to reduce the risk of target data leakage. Under these constraints, Biomni autonomously formulated a three-tier execution plan.

**Biomni Plan v1**: MS/MS-to-Structure Prediction for Met-2026 Dataset (250 spectra)

**Summary**

Predict a SMILES for each of 250 MS/MS spectra (119 positive, 131 negative mode) using a three-tier pipeline: (1) spectral library matching against public databases, (2) formula-based candidate retrieval + in-silico fragmentation ranking, (3) expert spectral reasoning for the remainder. Every spectrum receives a best-guess SMILES labeled High/Medium/Low confidence with its evidence source. No literature consultation — structure/spectral databases and tools only.

**Inputs (verified)**

- MET2026_dataset_prompt.csv: 250 rows — SPECTRUMID, Original_SPECTRUMID, Ion_Mode, Precursor_MZ, Formula, Adduct, Charge, Biological_Prompt (mammalian samples; later rows are human feces/plasma/urine xenobiotics).
- MET_positive.mgf (119 spectra), MET_negative.mgf (131 spectra): centroided peak lists with PEPMASS, FORMULA, ADDUCT, IONMODE, RT metadata. Counts match CSV.

**Pipeline (three tiers, all 250 spectra pass through)**

**Tier 1 — Spectral library matching (highest confidence)**

- Query MoNA (FiehnLab REST), MassBank, and GNPS public spectral libraries by precursor m/z + formula + ion mode.
- Score candidates with cosine/greedy peak matching (m/z tolerance 0.02 Da or 20 ppm, whichever is tighter).

- Cosine ≥ 0.7 with ≥ 4 matched peaks → High confidence; accept SMILES directly.

**Tier 2 — Formula-based candidate ranking**

- For unmatched spectra: retrieve candidate structures for the exact molecular formula from PubChem (and HMDB where relevant for endogenous metabolites).
- Rank candidates by MS/MS consistency: local in-silico fragmentation (SIRIUS binary if installable; fallback: RDKit-based substructure/neutral-loss checks) comparing predicted fragments to observed peaks.
- Top candidate with clear margin → Medium/High confidence; ambiguous → Low.

**Tier 3 — Expert reasoning fallback**

- For spectra still unresolved: manual interpretation of fragment ions, neutral losses, and the biological context prompt (e.g., sulfates, glucuronides, amino-acid conjugates) to nominate the most plausible structure.
- Always labeled Low confidence unless fragment evidence is strong.

**Outputs (in /mnt/results/)**

- MET2026_structure_predictions.csv: SPECTRUMID, SMILES, Confidence (High/Medium/Low), Method (library-match / in-silico / expert), Evidence (score, matched peaks, database hit ID).
- report_MET2026_predictions.md: methods, per-tier hit counts, confidence distribution, caveats.

**Compute & execution**

- Sandbox (worker-0) sufficient: API queries are lightweight; SIRIUS local runs ~seconds–minutes per spectrum on 8 CPU.
- Estimated total runtime 1–3 h including API rate limits; run in chunks with intermediate checkpoints (results saved per batch of ~25 spectra) so failures lose at most one chunk.
- Dependencies: requests, pandas, RDKit (pip), SIRIUS binary (GitHub release, optional).

**Test cases / acceptance criteria**

- Parser round-trips all 250 spectra; peak counts and precursor m/z match CSV metadata.
- Spot-check 5 known metabolites (e.g., caffeine-like, sulfate conjugates) for correct high-confidence assignment.
- Final CSV has exactly 250 rows, all with valid parseable SMILES (RDKit-validated) and a confidence label.

**Assumptions**

- Single best-guess SMILES per spectrum with confidence label (user-confirmed).
- Databases/tools allowed; literature excluded (user constraint).
- Isomeric SMILES preferred; stereochemistry reported only when evidence supports it.

The resulting pipeline assigned 80 spectra through spectral library matching, 154 through MetFrag-based candidate ranking, and 16 through expert spectral reasoning (Table S3.7). Under the unified structural evaluation criterion, Biomni correctly annotated 78/250 spectra (31.20%) (Table S3.8). Tier 2 was the principal bottleneck, yielding only 9/154 correct predictions (5.84%), compared with 60/80 (75.00%) for Tier 1 and 9/16 (56.25%) for Tier 3.

**Table S3.7.** Execution summary of Biomni Round 1 pipeline.

| Tier | Method | Spectra | Confidence profile |
| --- | --- | --- | --- |
| 1 | Spectral library matching (MassBank 2026.03 + GNPS, offline cosine matching) | 80 | High/Medium |
| 2 | MetFrag in-silico ranking of all exact-formula PubChem candidates (41,811 structures) | 154 | Medium/Low |
| 3 | Expert reasoning on acylcarnitine homologous-series gaps | 16 | High/Low |

**Table S3.8.** Annotation accuracy of Biomni on the Met-2026 dataset (Round 1)

| Level | Correct Spectra | Accuracy | Details |
| --- | --- | --- | --- |
| Tier 1 | 60/80 | 75.00% | High: 58/75 (77.33%);<br>Medium: 2/5 (40.00%) |
| Tier 2 | 9/154 | 5.84% | Medium: 1/58 (1.72%);<br>Low: 8/96 (8.33%) |
| Tier 3 | 9/16 | 56.25% | High: 9/9 (100.00%);<br>Low: 0/7 (0.00%) |
| **Total** | **78/250** | **31.20%** | High: 67/84 (79.76%);<br>Medium: 3/63 (4.76%);<br>Low: 8/103 (7.77%) |

##### 3.4.2. Revised plan and performance of Biomni (Round 2)

To address the low accuracy of Tier 2, we instructed Biomni to replace MetFrag-based ranking with expert spectral interpretation for the 154 spectra originally assigned to this tier. The cached exact-formula PubChem candidate pool remained available as reference material. All 80 Tier 1 records and 16 original Tier 3 records were retained unchanged. Biomni then formulated the revised protocol, Plan v2.

**Biomni Plan v2**: Replace Tier 2 (MetFrag) Assignments with Expert Reasoning

**Summary**

Re-do the 154 spectra currently assigned by Tier 2 (MetFrag in-silico ranking) using expert spectral interpretation. Tier 1 library matches (80) and the existing 16 acylcarnitine expert calls remain untouched. Output a new versioned CSV (MET2026_structure_predictions_v2.csv) plus an updated report, so v1 remains available for comparison.

**Method (per spectrum, expert + candidate pool)**

For each of the 154 Tier 2 spectra:

1. Interpret the spectrum directly: precursor m/z, exact formula (degree of unsaturation), adduct, top fragment ions, neutral losses, and the biological-context prompt (endogenous mammalian metabolite vs. human feces/plasma/urine xenobiotic).
2. Consult the already-downloaded PubChem candidate pool for that exact formula (41,811 candidates cached) to check which isomers are chemically plausible and known; MetFrag candidate lists may be read as reference but the final call is made by manual fragment interpretation, not by the MetFrag score.
3. Assign one best-guess SMILES with a confidence label:
   - High: fragment evidence pins the structure (class + substitution pattern) and a unique plausible candidate.
   - Medium: compound class and core structure certain from fragments; isomer-level ambiguity remains (e.g., chain length position, conjugate position).
   - Low: only class-level or formula-level assignment supportable.

**Execution design**

- Batch spectra by structural class (sulfate conjugates, glucuronides, fatty acids/amide lipids, amino-acid derivatives, xenobiotics, etc.) for consistent reasoning within a class.
- Process in chunks of ~15–20 spectra; after each chunk, checkpoint assignments to /workspace/expert_v2/ (JSON) so interruptions lose at most one chunk.
- Validate every final SMILES with RDKit; verify neutral formula matches the spectrum formula (ion-formula spectra handled as in v1).
- Assemble MET2026_structure_predictions_v2.csv (same columns as v1, Method = "expert"), update the report with a v2 section and a v1-vs-v2 comparison count.

**Compute & resources**

- No heavy compute: LLM interpretation + RDKit validation on worker-0 (sandbox). Cached PubChem pool and MetFrag results reused; no new API calls except occasional PubChem lookups for candidate verification.
- Estimated effort: 154 spectra in ~8–10 chunks; each chunk is one reasoning pass. Runtime dominated by reasoning, not CPU.

**Test cases / acceptance criteria**

- Exactly 154 spectra change Method to expert; 96 rows (80 Tier 1 + 16 prior expert) byte-identical to v1.
- Final CSV: 250 rows, 0 empty SMILES, all RDKit-parseable, all formulas consistent with the neutral structure.
- Confidence labels present for all rows; evidence text cites specific fragments/neutral losses for every expert call.

**Assumptions**

- "Expert reasoning" may use the PubChem candidate pool as reference material (user-confirmed).
- Tier 1 and existing Tier 3 (acylcarnitine) rows stay unchanged (user-confirmed).
- New v2 file, v1 preserved (user-confirmed).

The revision increased the correct count in the re-annotated subset from 9/154 (5.84%) to 71/154 (46.10%). It corrected 64 previously incorrect predictions but introduced two errors, producing a net gain of 62 correct annotations. Overall accuracy therefore increased from 78/250 (31.20%) to 140/250 (56.00%), an improvement of 24.80 percentage points (Table S3.9). These results compare the original v1 output with the first revised v2 output.

**Table S3.9**. Annotation accuracy of Biomni on the Met-2026 dataset (Round 2, run1)

| Level | Correct Spectra | Accuracy | Details |
| --- | --- | --- | --- |
| Tier 1 | 60/80 | 75.00% | Preserved from Round 1: High, 58/75; Medium, 2/5 |
| Tier 3 | 80/170 | 47.06% | Original 16 cases: 9/16; re-annotated 154 cases: 71/154 |
| **Total** | **140/250** | **56.00%** | High: 70/88 (79.55%); Medium: 54/96 (56.25%); Low: 16/66 (24.24%) |

### 4. Discovery of cryptic metabolites from *Streptomyces cattleya* NRRL 8057

To evaluate the real-world utility of the MetRO Agent in untargeted metabolomics and metabolic dark matter discovery, we deployed the workflow for microbial metabolite mining in *Streptomyces cattleya* NRRL 8057, a classical strain and prolific producer of bioactive natural products such as thienamycin and fluoroacetate. Although extensive chemical investigations have characterized secondary metabolites spanning over 20 distinct structural classes from this organism, a substantial fraction of detected mass features remains structurally unassigned.

#### 4.1. Input data

We collected high-resolution MS/MS data for two groups of previously uncharacterized metabolites. The first group is represented by an unknown glycosylated metabolite, compound **1** (*m/z* 511.215, $[M+H]^+$, $C_{20}H_{34}N_2O_{13}$), whose manual formula annotation and fragmentation pattern indicated sugar-derived MS/MS features with unresolved glycan composition and glycosidic linkage positions. The second group comprises six nitrogen-containing congeners (**2a** to **2f**) recently uncovered via $^{15}N$ stable isotope labeling as unknown unknowns that display characteristic tryptophan fragment ions while lacking a canonical biosynthetic gene cluster in the genome.

These hypothesis-driven prompts derived from initial spectral inspection by MetroScope, alongside human-verified molecular formulas and MS/MS spectra, were submitted to the MetRO Agent for structural elucidation using DeepSeek-V4-Pro as the underlying foundation model. To maintain strict independence and prevent information leakage across predictions, each spectrum was processed as an isolated query without referencing outputs from other spectra or external literature.

For direct benchmarking, candidate predictions from the Annotation Agent and Biomni were evaluated alongside the MetRO Agent under identical input conditions. The Annotation Agent baseline was determined via a deterministic majority-voting and consensus decision hierarchy across its four constituent tools, comprising spectral matching, OrthoMS, DeepMet, and MetGenX. Specifically, if a candidate structure was co-proposed by multiple independent tools, the candidate with the highest combined rank was selected; if no overlapping candidate existed across tools, the top-ranked hit from reference spectral matching was prioritized; and in the absence of a reference spectral match, the Top-1 prediction from OrthoMS was adopted. Biomni predictions were generated following the evaluation protocol detailed in Supplementary Note 3.4.

#### 4.2. Structural elucidation of compound 1

For compound **1**, the input biochemical prompt stated, “These metabolites are detected from *Streptomyces* cultures and are hypothesized to contain glycosyl (sugar) moieties.” During candidate aggregation, reference-spectrum matching yielded no hits, whereas OrthoMS, DeepMet, and MetGenX each supplied their Top-5 structural candidates (Table S4.1).

**Table S4.1.** Structural reasoning and candidate structure comparison for compound **1**.

| | | |
|---|---|---|
| Tool-1 (Reference-spectrum matching): N/A | | |
| Tool-2 (OrthoMS): Top-5 candidates were included. | | |
| Tool-3 (DeepMet): Top-5 candidates were included. | | |
| Tool-4 (MetGenX): Top-5 candidates were included. | | |
| Deepseek-V4-Pro Reasoning:<br>**Model_MSMS_Justification**: proposed structure is GlcNAc-beta-(1->4)-MurNAc methyl ester, C20H34N2O13, whose [M+H]+ exact mass is 511.2134, matching the observed 511.2150 within 3.2 ppm. The dominant m/z 204.088, 186.077, 168.066, 138.055 and 126.056 ions are classic GlcNAc oxonium/cross-ring fragments, while m/z 222.097 is protonated GlcNAc. Cleavage of the glycosidic bond with charge retention on the reducing end explains m/z 308.133 as protonated MurNAc methyl ester, and subsequent methanol loss gives m/z 276.111, consistent with the methyl ester. The low-abundance m/z 479.187 corresponds to [M+H-CH3OH]+, further supporting the methyl ester. This peptidoglycan-type disaccharide is biologically plausible for Streptomyces and accounts for all structurally informative peaks without invoking the chemically mismatched synthetic or large oligosaccharide candidates.<br>**Diagnostic_Losses:** 203.079 Da loss: C8H13NO5, a terminal N-acetylglucosamine (GlcNAc) residue, yielding protonated N-acetylmuramic acid methyl ester at m/z 308.133.; 235.104 Da loss: combined GlcNAc residue (203.079 Da) plus methanol (32.026 Da), yielding m/z 276.111.; 32.026 Da loss: methanol loss from the MurNAc methyl ester aglycone, m/z 308.133 -> 276.111.; 18.011 Da sequential losses: dehydration of the GlcNAc oxonium series, m/z 222 -> 204 -> 186 -> 168.<br>**Scaffold_Hypothesis:** A peptidoglycan-type disaccharide core consisting of terminal beta-D-GlcNAc linked (1->4) to N-acetylmuramic acid methyl ester. | | |
| MetRO Agent output:<br>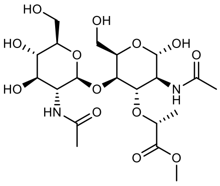 | Annotation Agent output:<br>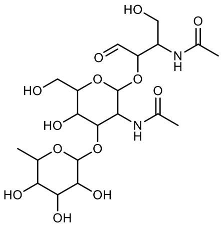 | Biomni output:<br>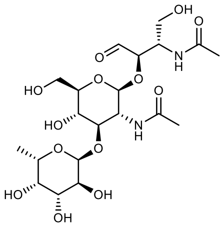 |

Targeted isolation and purification of compound **1** enabled unambiguous structural elucidation through 1D and 2D NMR analysis (Table S4.2). Consistent with the MetRO Agent hypothesis, compound **1** represents a novel peptidoglycan-derived disaccharide identified as the anomeric methyl glycoside of N-acetyl-beta-D-glucosaminyl-(1->4)-N-acetylmuramic acid, likely originating from bacterial cell-wall recycling pathways. Guided by this NMR-validated structure, we delineated the characteristic MS/MS fragmentation pathway for compound **1**, confirming the diagnostic GlcNAc oxonium markers at m/z 204.0866 and m/z 138.0550 alongside the methanol elimination pathway (Figure S4.1). In contrast, both the Annotation Agent and Biomni failed to capture the MurNAc and methyl moieties, yielding chemically inconsistent saccharide predictions.

**Table S4.2**. The $^{1}H$ and $^{13}C$ NMR data for product **1** in DMSO-$d_6$.

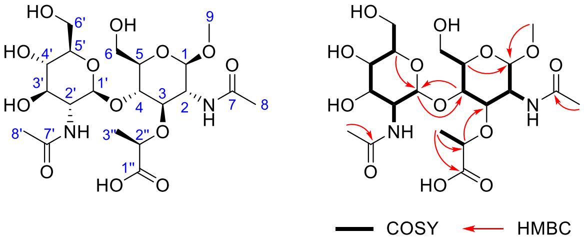

| No. | $\delta_H$ (*J* in Hz) | $\delta_C$ | COSY | HMBC |
| --- | --- | --- | --- | --- |
| 1 | 4.25 (1H, d, 7.6) | 101.8 | 2 | 5, 9 |
| 2 | 3.43 (1H, overlapped) | 53.9 | 1, 3 | 1, 3, 7 |
| 3 | 3.40 (1H, overlapped) | 78.5 | 2, 4 | 2, 5, 2’’ |
| 4 | 3.70 (1H, overlapped) | 75.3 | 3, 5 | 3, 5, 6, 1’ |
| 5 | 3.12 (1H, m) | 75.7 | 4, 6 | |
| 6 | 3.58 (1H, dd, 4.0, 12.1) | 59.7 | 5 | |
| | 3.66 (1H, dd, 2.6, 12.2) | | | |
| 7 | | 169.3 | | |
| 8 | 1.80 (3H, s) | 23.0 | | 7 |
| 9 | 3.30 (3H, s) | 55.6 | | 1 |
| 1’ | 4.38 (1H, d, 8.3) | 100.1 | 2’ | 4, 2’, 5’ |
| 2’ | 3.41 (1H, overlapped) | 55.9 | 1’, 3’ | 1’, 3’, 7’ |
| 3’ | 3.30 (1H, overlapped) | 74.0 | 2’, 4’ | 2’, 4’ |
| 4’ | 3.06 (1H, overlapped) | 71.0 | 3’, 5’ | 3’, 6’ |
| 5’ | 3.06 (1H, overlapped) | 76.9 | 4’, 6’ | 4’, 6’ |
| 6’ | 3.47 (1H, overlapped) | 61.3 | 5’ | 4’, 5’ |
| | 3.72 (1H, overlapped) | | | |
| 7’ | | 169.1 | | |
| 8’ | 1.80 (3H, s) | 23.2 | | 7’ |
| 1’’ | | 175.6 | | |
| 2’’ | 4.43 (1H, q, 6.9) | 74.8 | 3’’ | 3, 1’’, 3’’ |
| 3’’ | 1.27 (3H, d, 6.9) | 18.6 | 2’’ | 1’’, 2’’ |

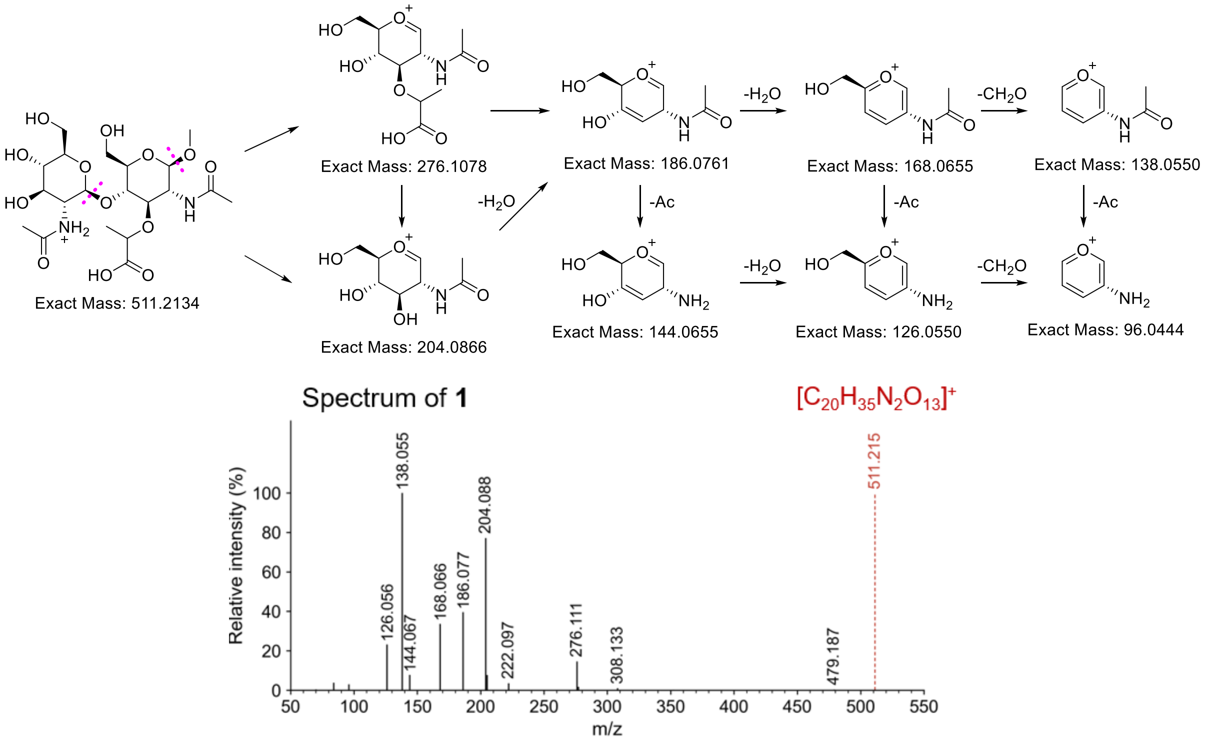

**Figure S4.1**. Proposed MS/MS fragmentation pathways and diagnostic fragment ions of **1**.

#### 4.3. Structural elucidation and biosynthetic context of compounds 2

##### 4.3.1. MetRO Agent input and structural reasoning

For the six nitrogen-containing congeners (**2a** to **2f**), the input biochemical prompt stated, "These metabolites are detected from Streptomyces cultures and exhibit characteristic tryptophan fragment ions, suggesting their biosynthetic pathway is closely related to tryptophan."

**Table S4.3.** Precursor ion and spectral metadata for congeners **2a** to **2f**.

| No. | *m/z* | Adduct | Formula |
| --- | --- | --- | --- |
| **2a** | 441.2264 | $[M+H]^+$ | $C_{27}H_{28}N_4O_2$ |
| **2b** | 455.2436 | $[M+H]^+$ | $C_{28}H_{30}N_4O_2$ |
| **2c** | 469.2583 | $[M+H]^+$ | $C_{29}H_{32}N_4O_2$ |
| **2d** | 483.2732 | $[M+H]^+$ | $C_{30}H_{34}N_4O_2$ |
| **2e** | 509.2897 | $[M+H]^+$ | $C_{32}H_{36}N_4O_2$ |
| **2f** | 523.3048 | $[M+H]^+$ | $C_{33}H_{38}N_4O_2$ |

Across all six independent queries, DeepSeek-V4-Pro consistently parsed diagnostic tryptophan-derived indole and quinolinium fragments (such as *m/z* 130.065, 144.080, 198.128, and 212.143) alongside characteristic neutral losses of isoprene ($C_5H_8$, 68.063 Da) and isobutylene ($C_4H_8$, 56.063 Da) from prenyl or reverse-prenyl substituents (Tables S4.4 to S4.9). Integrating these spectral signatures with *Streptomyces* biosynthetic logic, the MetRO Agent deduced a unified cyclo-L-tryptophyl-L-tryptophyl (cWW) diketopiperazine scaffold decorated with differential isoprenyl and methyl modifications for every congener, whereas the Annotation Agent and Biomni frequently failed to assemble an intact diketopiperazine alkaloid core.

**Table S4.4.** Structural reasoning and candidate structure comparison for compound **2a.**

<table>
<tr><td colspan="3">Tool-1 (Reference-spectrum matching): Top-1 match included (cosine 0.734).<br>C=CC(C)(C)c1[nH]c2ccccc2c1CC1NC(=O)C(Cc2c[nH]c3ccccc23)NC1=O</td></tr>
<tr><td colspan="3">Tool-2 (OrthoMS): Top-5 candidates were included.</td></tr>
<tr><td colspan="3">Tool-3 (DeepMet): Top-1 candidate was included.</td></tr>
<tr><td colspan="3">Tool-4 (MetGenX): Top-5 candidates were included.</td></tr>
<tr><td colspan="3">Deepseek-V4-Pro Reasoning:<br>
**Model_MSMS_Justification**: The protonated diketopiperazine undergoes benzylic cleavage between the piperazinedione ring and the 2-prenylindol-3-ylmethyl group, giving the intense C14H16N+ ion at m/z 198.1275. This substituted indolylmethylene ion then loses isoprene (C5H8) to produce the unsubstituted 3-methyleneindolium ion at m/z 130.0655, accounting for the two diagnostic tryptophan-derived fragments. The precursor also shows neutral losses of 68.0635 (isoprene) and 56.0630 (C4H8) from the 2-(2-methylbut-3-en-2-yl) substituent, yielding m/z 373 and 385, respectively. The associated m/z 374 and 386 signals are consistent with 13C isotopic peaks. This fragmentation pattern strongly matches a tryptophan-derived piperazine-2,5-dione with one unmodified indole and one 2-(2-methylbut-3-en-2-yl)indole, consistent with the Streptomyces biosynthetic context.<br>
**Diagnostic_Losses**: Δm 243.0989: Benzylic cleavage of the 2-(2-methylbut-3-en-2-yl)-1H-indol-3-ylmethyl cation from the diketopiperazine; the neutral loss corresponds to the DKP bearing the unsubstituted indolylmethyl portion (C13H13N3O2).; Δm 68.0635: Loss of isoprene (C5H8) from the 2-(2-methylbut-3-en-2-yl) side chain, yielding m/z 373.1629.; Δm 56.0630: Loss of C4H8 (butene/isobutylene) from the same dimethylallyl-type side chain, yielding m/z 385.1634.; Δm 67.0633 and Δm 55.0565: These are pseudo-neutral losses caused by the 13C isotope peaks of m/z 373 and 385, rather than independent backbone-specific neutral losses.<br>
**Scaffold_Hypothesis**: Tryptophan-derived piperazine-2,5-dione diketopiperazine bearing one unmodified indol-3-ylmethyl side chain and one 2-(2-methylbut-3-en-2-yl)-1H-indol-3-ylmethyl side chain.</td></tr>
<tr><td>MetRO Agent output:<br>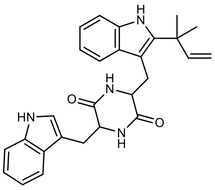</td><td>Annotation Agent output:<br>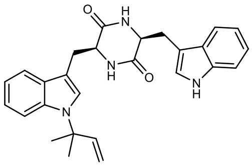</td><td>Biomni output:<br>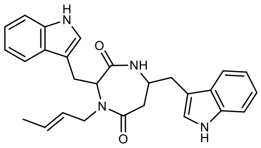</td></tr>
</table>

**Table S4.5.** Structural reasoning and candidate structure comparison for compound **2b.**

| |
| --- |
| Tool-1 (Reference-spectrum matching): N/A |

| | | |
|---|---|---|
| Tool-2 (OrthoMS): Top-5 candidates were included. | | |
| Tool-3 (DeepMet): Top-2 candidates were included. | | |
| Tool-4 (MetGenX): Top-5 candidates were included. | | |
| Deepseek-V4-Pro Reasoning:<br>**Model_MSMS_Justification**: The proposed de novo structure is a tryptophan-derived diketopiperazine with one N-methylated amide nitrogen and one N-prenylated indole. Its neutral formula C28H30N4O2 matches the required exact mass and [M+H]+ value. The N-prenyl group rationalizes both high-confidence neutral losses: C4H8 isobutylene loss giving m/z 399.1799 and C5H8 isoprene loss giving m/z 387.1810. The two indole side chains explain the diagnostic tryptophan fragments at m/z 144.0809 and 130.0652, while the prenylated indole side chain accounts for the dominant m/z 198.1277 and related m/z 212.1418 ions. This scaffold is biosynthetically plausible for a Streptomyces tryptophan metabolite and provides a more complete mechanistic explanation of the spectrum than any of the supplied candidates.<br>**Diagnostic_Losses**: Delta 56.0637 Da = C4H8, consistent with isobutylene elimination from a prenyl/dimethylallyl side chain.; Delta 68.0626 Da = C5H8, consistent with isoprene elimination from a prenyl side chain.; Both losses strongly support a prenylated indole/tryptophan-containing scaffold.<br>**Scaffold_Hypothesis**: A tryptophan-derived diketopiperazine alkaloid containing two indole side chains, one N-prenylated indole, and one N-methylated diketopiperazine nitrogen. | | |
| MetRO Agent output:<br>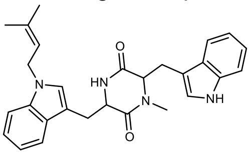 | Annotation Agent output:<br>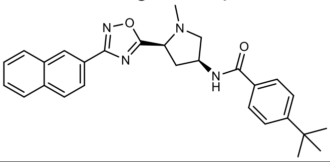 | Biomni output:<br>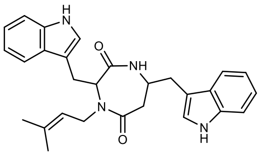 |

**Table S4.6.** Structural reasoning and candidate structure comparison for compound **2c.**

| | | |
|---|---|---|
| Tool-1 (Reference-spectrum matching): N/A | | |
| Tool-2 (OrthoMS): Top-5 candidates were included. | | |
| Tool-3 (DeepMet): No candidates were included. | | |
| Tool-4 (MetGenX): Top-5 candidates were included. | | |
| Deepseek-V4-Pro Reasoning:<br>**Model_MSMS_Justification**: The adopted structure is a prenylated indole-diketopiperazine-type alkaloid whose protonated molecule undergoes side-chain cleavage to give ions at m/z 413 and 401 by losses of butene and isoprene. Cleavage of the diketopiperazine/pyrroloindoline region generates the dominant m/z 212.1430 rearranged protonated prenyl/vinylindole ion, which then loses isoprene to yield the vinylindole-like m/z 144.0806 ion. The presence of m/z 69.0691 supports a prenyl cation, and the series m/z 212, 198, 158, 144 reflects highly unsaturated indole-containing fragments. This assignment matches the experimental formula C29H32N4O2 and the Streptomyces tryptophan biosynthetic context.<br>**Diagnostic_Losses**: Δm 68.0625 Da = C5H8, diagnostic for loss of isoprene from a dimethylallyl/prenyl side chain; Δm 56.0623 Da = C4H8, consistent with elimination of butene/isobutylene from the prenyl side chain<br>**Scaffold_Hypothesis**: Prenylated tryptophan-derived indole-diketopiperazine/pyrroloindoline alkaloid bearing a dimethylallyl side chain | | |
| MetRO Agent output:<br>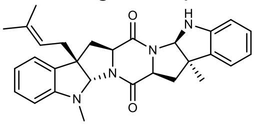 | Annotation Agent output:<br>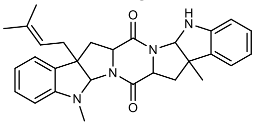 | Biomni output:<br>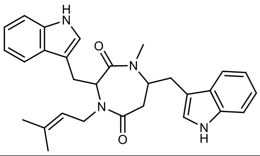 |

**Table S4.7.** Structural reasoning and candidate structure comparison for compound **2d.**

| |
|---|
| Tool-1 (Reference-spectrum matching): N/A |
| Tool-2 (OrthoMS): Top-5 candidates were included. |
| Tool-3 (DeepMet): Top-2 candidates were included. |
| Tool-4 (MetGenX): Top-5 candidates were included. |
| Deepseek-V4-Pro Reasoning:<br>**Model_MSMS_Justification**: The protonated molecule fragments by losing isoprene (C5H8) and isobutene (C4H8) from the 2-methylbut-3-en-2-yl side chain, yielding m/z 415.2120 and m/z 427.2099, while the free C5H9+ cation at m/z 69.070 confirms the reverse-prenyl group. Cleavage of the congested heptacyclic lactam/indole core produces the intense m/z 212.1437 ion as C15H18N+, representing an N-methyl-tetrahydroindole/prenyl-containing mononitrogen fragment. Further indole-derived ions at m/z 158.0965 and m/z 144.0804 are consistent with tryptophan-based alkaloid fragmentation. This okaramine-type reverse-prenylated tetraza-dione skeleton fits the Streptomyces tryptophan biosynthetic context and uniquely explains the diagnostic neutral losses and fragment ions.<br>**Diagnostic_Losses**: Δm 68.0612 Da: loss of isoprene (C5H8) from a 2-methylbut-3-en-2-yl/reverse-prenyl substituent, giving m/z 415.2120; Δm 56.0633 Da: loss of isobutene (C4H8) from the same tert-prenyl-type side chain, giving m/z 427.2099<br>**Scaffold_Hypothesis**: A reverse-prenylated, okaramine-type heptacyclic tetraza-dione indole alkaloid with an N- |

| | | |
|---|---|---|
| methylindoline/indole moiety and a characteristic 2-methylbut-3-en-2-yl substituent. | | |
| MetRO Agent output:<br>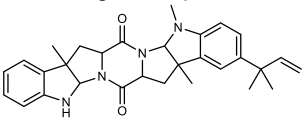 | Annotation Agent output:<br>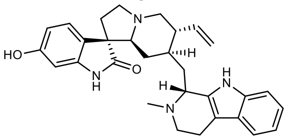 | Biomni output:<br>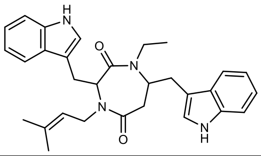 |

**Table S4.8.** Structural reasoning and candidate structure comparison for compound **2e.**

| | | |
|---|---|---|
| Tool-1 (Reference-spectrum matching): Top-1 match included (cosine 0.846).<br>C=CC(C)(C)C12CC3C(=O)N4C(CC5(C(C)(C)C=C)c6ccccc6NC45)C(=O)N3C1Nc1ccccc12 | | |
| Tool-2 (OrthoMS): Top-5 candidates were included. | | |
| Tool-3 (DeepMet): No candidates were included. | | |
| Tool-4 (MetGenX): Top-5 candidates were included. | | |
| Deepseek-V4-Pro Reasoning:<br>**Model_MSMS_Justification**: The base peak at m/z 198.1277 is assigned as C14H16N+, a 2-(2-methylbut-3-en-2-yl)-3-methyleneindolium fragment, while m/z 130 and 144 are lower indole-derived indolium ions, strongly supporting a tryptophan-based prenylated alkaloid. The high-mass product ions show clean C4H8 and C5H8 losses from the two reverse-prenyl side chains, with m/z 453, 441, 397, 385 and 373 retaining the N4O2 core. This fragmentation pattern is mechanistically diagnostic for the cyclized heptacyclic bis(dimethylallyl) pyrroloindoline diketopiperazine rather than an open DKP or an oxirane-containing rearranged structure. The adopted structure is the exact library match with cosine 0.845, has the required formula C32H36N4O2, and is biosynthetically consistent with Streptomyces tryptophan metabolism.<br>**Diagnostic_Losses**: Δ56.0627 Da = C4H8 (isobutene) loss from a 2-methylbut-3-en-2-yl substituent, yielding m/z 453.2270 (C28H29N4O2+).; Δ68.0629 Da = C5H8 (isoprene) loss from a dimethylallyl substituent, yielding m/z 441.2268 (C27H29N4O2+).; Δ124.1254 Da = C9H16, a combined hydrocarbon loss consistent with isoprene + isobutene from the two dimethylallyl groups, yielding m/z 385.1643 (C23H21N4O2+).; Δ136.1267 Da = C10H16, loss of two isoprene units from the two dimethylallyl side chains, yielding m/z 373.1630 (C22H21N4O2+).; Δ112.1235 Da = C8H16, loss of two isobutene units or equivalent from the reverse-prenyl groups, yielding m/z 397.1662 (C24H21N4O2+).<br>**Scaffold_Hypothesis**: A tryptophan-derived heptacyclic diketopiperazine/pyrroloindoline alkaloid bearing two 2-methylbut-3-en-2-yl substituents on the cyclized indole-derived halves. | | |
| MetRO Agent output:<br>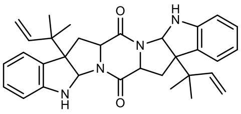 | Annotation Agent output:<br>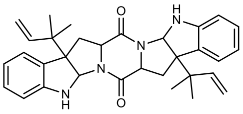 | Biomni output:<br>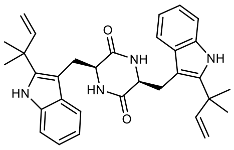 |

**Table S4.9.** Structural reasoning and candidate structure comparison for compound **2f.**

| | | |
|---|---|---|
| Tool-1 (Reference-spectrum matching): N/A | | |
| Tool-2 (OrthoMS): Top-5 candidates were included. | | |
| Tool-3 (DeepMet): No candidates were included. | | |
| Tool-4 (MetGenX): Top-5 candidates were included. | | |
| Deepseek-V4-Pro Reasoning:<br>**Model_MSMS_Justification**: Streptoazine B contains two normal 3-methylbut-2-enyl groups, whose sequential elimination explains the neutral losses of C5H8 giving m/z 455 and 387, while competitive loss of C4H8 gives m/z 467 and subsequent m/z 399. The base fragment m/z 212.1432 is assigned as an N-methyl-prenylquinolinium ion (C15H18N+), which loses isoprene to yield the characteristic N-methylquinolinium ion at m/z 144.0804 and loses CH2 to give m/z 198.1278. These quinolinium-type ions are diagnostic of an N-methyl tryptophan-derived chromophore, matching the reported Streptomyces tryptophan biosynthetic origin. The other candidates fail to account for the combination of prenyl neutral losses and tryptophan-derived fragment ions.<br>**Diagnostic_Losses**: 68.0612 Da: loss of isoprene (C5H8) from a prenyl/dimethylallyl side chain; 56.0615 Da: loss of butene/isobutylene (C4H8) from a prenyl side chain; 124.1236 Da: combined loss of C5H8 + C4H8 from the precursor; 136.1248 Da: loss of two isoprene units (2 x C5H8)<br>**Scaffold_Hypothesis**: Prenylated N-methyl tryptophan-derived diketopiperazine/cyclotryptophan alkaloid with two labile prenyl side chains and an N-methyl aromatic/indoline chromophore that rearranges to N-methylquinolinium-type fragment ions. | | |
| MetRO Agent output:<br>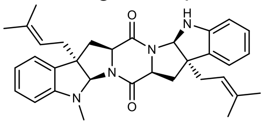 | Annotation Agent output:<br>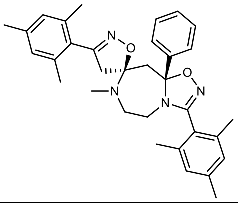 | Biomni output:<br>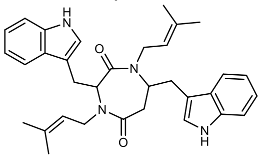 |

##### 4.3.2. Structural characterization of cattleyazines

Among these six metabolites, compounds **2b** and **2d** to **2f** were isolated via MS-guided fractionation, and their planar and relative stereochemical structures were unambiguously established through 1D and 2D NMR analyses (Tables S4.10 to S4.13). Combining the NMR-validated scaffolds of the four isolated congeners with comparative MS/MS fragmentation analysis and biosynthetic logic, we deduced the structures of the remaining two minor congeners, **2a** and **2c** (Figure S4.2). Together, this family of prenylated dimeric indole alkaloids was designated as cattleyazines A to F (**2a** to **2f**), featuring varying degrees of C- or N-methylation and isoprenylation on the dimeric indole framework.

**Table S4.10**. The $^{1}H$ and $^{13}C$ NMR data of product **2b** in DMSO-$d_6$.

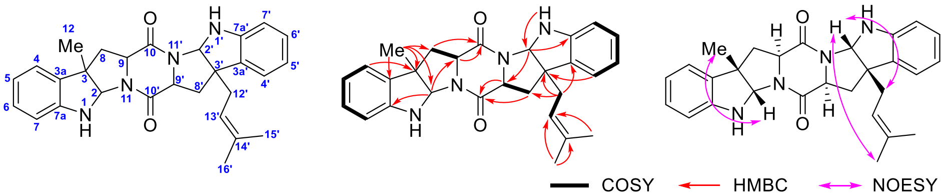

| No. | $\delta_H$ (*J* in Hz) | $\delta_C$ | COSY | NOESY | HMBC |
| --- | --- | --- | --- | --- | --- |
| 1 | 6.41 (1H, s) | | | 2 | 3, 3a, 7a |
| 2 | 5.15 (1H, s) | 80.1 | | 1, 12 | 3a, 7a, 9, 12 |
| 3 | | 51.0 | | | |
| 3a | | 132.6 | | | |
| 4 | 7.14 (1H, d, 7.4) | 122.4 | 5 | | 3, 6, 7a |
| 5 | 6.60 (1H, td, 7.4, 1.2) | 117.7 | 4, 6 | | 3a, 7 |
| 6 | 6.93 (1H, td, 7.6, 1.2) | 127.8 | 5, 7 | | 4, 7a |
| 7 | 6.49 (1H, d, 7.6) | 108.4 | 6 | | 3a, 5 |
| 7a | | 149.2 | | | |
| 8 | 2.54 (1H, m) | 40.3 | 9 | | 2, 3, 3a, 9, 10, 12 |
| | 2.15 (1H, m) | | | | |
| 9 | 4.01 (1H, m) | 59.5 | 8 | | 8, 10 |
| 10 | | 165.5 | | | |
| 11 | | | | | |
| 12 | 1.33 (3H, s) | 24.7 | | | 2, 3, 8, 3a |
| 1’ | 6.38 (1H, s) | | | 2’ | 3’, 3a’, 7a’ |
| 2’ | 5.18 (1H, s) | 78.2 | | 1’, 12’, 16’ | 3a’, 7a’, 9’, 12’ |
| 3’ | | 54.9 | | | |
| 3a’ | | 131.2 | | | |
| 4’ | 7.12 (1H, d, 7.4) | 122.9 | 5’ | | 3’, 6’, 7a’ |
| 5’ | 6.59 (1H, td, 7.4, 1.2) | 117.5 | 4’, 6’ | | 3a’, 7’ |
| 6’ | 6.93 (1H, td, 7.6, 1.2) | 127.9 | 5’, 7’ | | 4’, 7a’ |
| 7’ | 6.49 (1H, d, 7.6) | 108.4 | 6’ | | 3a’, 5’ |
| 7a’ | | 149.7 | | | |
| 8’ | 2.45 (1H, dd, 12.7, 6.4) | 38.4 | 9’ | | 2’, 3’, 3a’, 9’, 10’, 12’ |
| | 2.18 (1H, m) | | | | |
| 9’ | 4.01 (1H, m) | 59.2 | 8’ | | 10’ |
| 10’ | | 165.5 | | | |
| 11’ | | | | | |
| 12’ | 2.34 (2H, d, 7.5) | 35.8 | 13’ | 2’ | 2’, 3’, 3a’, 8’, 13’, 14’ |
| 13’ | 5.09 (1H, m) | 119.2 | 12’ | | 15’, 16’ |
| 14’ | | 133.8 | | | |
| 15’ | 1.65 (3H, s) | 25.7 | | | 13’, 14’, 16’ |
| 16’ | 1.50 (3H, s) | 17.7 | | 2’ | 13’, 14’, 15’ |

**Table S4.11**. The $^{1}H$ and $^{13}C$ NMR data of product **2d** in DMSO-$d_6$.

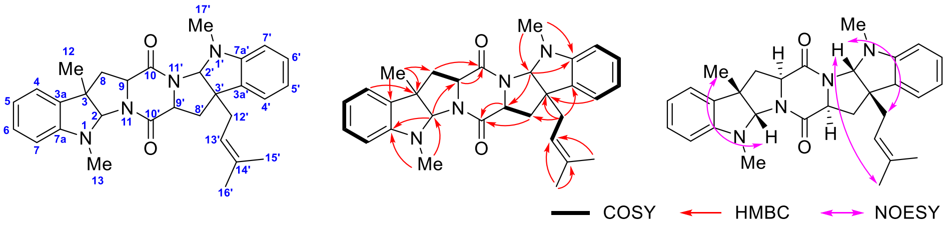

| **No.** | **$\delta_H$ ($J$ in Hz)** | **$\delta_C$** | **COSY** | **NOESY** | **HMBC** |
| --- | --- | --- | --- | --- | --- |
| 1 | | | | | |
| 2 | 5.34 (1H, s) | 85.7 | | 12 | 7a, 9, 12 |
| 3 | | 49.5 | | | |
| 3a | | 133.5 | | | |
| 4 | 7.15 (1H, d, 7.4) | 122.2 | 5 | | 3, 6, 7a |
| 5 | 6.64 (1H, td, 7.4, 1.3) | 117.5 | 4, 6 | | 3a, 7 |
| 6 | 7.04 (1H, td, 7.7, 1.3) | 128.2 | 5, 7 | | 4, 7a |
| 7 | 6.40 (1H, d, 7.7) | 105.7 | 6 | | 3a, 5 |
| 7a | | 150.0 | | | |
| 8 | 2.47 (1H, m) | 41.9 | 9 | | 2, 3, 3a, 9, 10, 12 |
| | 2.15 (1H, 12.6, 10.7) | | | | |
| 9 | 4.09 (1H, m) | 59.5 | 8 | | 10 |
| 10 | | 165.0 | | | |
| 11 | | | | | |
| 12 | 1.37 (3H, s) | 24.9 | | 2 | 2, 3, 8, 3a |
| 13 | 2.86 (3H, s) | 32.4 | | | 2, 7a |
| 1’ | | | | | |
| 2’ | 5.33 (1H, s) | 84.0 | | 12’, 13’, 16’ | 7a’, 9’, 12’ |
| 3’ | | 53.5 | | | |
| 3a’ | | 132.1 | | | |
| 4’ | 7.13 (1H, d, 7.4) | 122.6 | 5’ | | 3’, 6’, 7a’ |
| 5’ | 6.64 (1H, td, 7.4, 1.3) | 117.2 | 4’, 6’ | | 3a’, 7’ |
| 6’ | 7.04 (1H, td, 7.7, 1.3) | 128.2 | 5’, 7’ | | 4’, 7a’ |
| 7’ | 6.40 (1H, d, 7.7) | 105.8 | 6’ | | 3a’, 5’ |
| 7a’ | | 150.6 | | | |
| 8’ | 2.41 (1H, m) | 39.8 | 9’ | | 2’, 3’, 3a’, 9’, 10’, 12’ |
| | 2.23 (1H, 12.6, 10.5) | | | | |
| 9’ | 4.11 (1H, m) | 59.2 | 8’ | | 10’ |
| 10’ | | 165.2 | | | |
| 11’ | | | | | |
| 12’ | 2.40 (2H, m) | 35.9 | 13’ | 2’ | 2’, 3’, 3a’, 8’, 13’, 14’ |
| 13’ | 4.99 (1H, m) | 119.2 | 12’ | 2’ | 15’, 16’ |
| 14’ | | 133.9 | | | |
| 15’ | 1.63 (3H, s) | 25.7 | | | 14’, 16’ |
| 16’ | 1.51 (3H, s) | 17.8 | | 2’ | 14’, 15’ |
| 17’ | 2.84 (3H, s) | 32.6 | | | 2’, 7a’ |

**Table S4.12**. The $^{1}H$ and $^{13}C$ NMR data of product **2e** in DMSO-$d_6$.

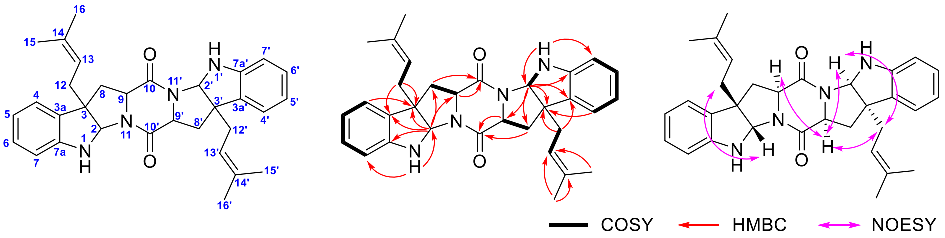

| **No.** | **$\delta_H$ ($J$ in Hz)** | **$\delta_C$** | **COSY** | **NOESY** | **HMBC** |
| --- | --- | --- | --- | --- | --- |
| 1 | 6.47 (1H, s) | | | 2 | 2, 3, 7, 7a |
| 2 | 5.13 (1H, s) | 77.9 | | 1, 12 | 3, 3a, 7a, 9, 12, 10’ |
| 3 | | 55.2 | | | |
| 3a | | 131.2 | | | |
| 4 | 7.16 (1H, d, 7.4) | 122.9 | 5 | | 3, 6, 7a |
| 5 | 6.63 (1H, td, 7.4, 1.2) | 117.6 | 4, 6 | | 3a, 7 |
| 6 | 6.98 (1H, td, 7.6, 1.2) | 128.0 | 5, 7 | | 4, 7a |
| 7 | 6.55 (1H, d, 7.6) | 108.7 | 6 | | 3a, 5 |
| 7a | | 149.6 | | | |
| 8 | 2.53 (1H, m)<br>2.15 (1H, dd, 12.8, 11.0) | 37.4 | 9 | | 2, 3, 3a, 9, 10, 12 |
| 9 | 4.10 (1H, m) | 59.8 | 8 | 9’ | 8, 10 |
| 10 | | 167.1 | | | |
| 11 | | | | | |
| 12 | 2.33 (2H, d, 7.3) | 35.2 | 13 | | 2, 3, 3a, 8, 13, 14 |
| 13 | 5.08 (1H, m) | 119.2 | 12 | | 12, 15, 16 |
| 14 | | 133.9 | | | |
| 15 | 1.63 (3H, s) | 25.7 | | | 13, 14, 16 |
| 16 | 1.48 (3H, s) | 17.6 | | | 13, 14, 15 |
| 1’ | 6.63 (1H, d, 3.5) | | 2’ | | 2’, 3’, 7’ |
| 2’ | 5.23 (1H, d, 3.5) | 79.3 | 1’ | 9’, 12’ | 3’, 7a’, 8’, 9’, 12’, |
| 3’ | | 55.2 | | | |
| 3a’ | | 132.4 | | | |
| 4’ | 7.08 (1H, d, 7.4) | 122.1 | 5’ | | 3’, 6’, 7a’ |
| 5’ | 6.60 (1H, td, 7.4, 1.2) | 117.4 | 4’, 6’ | | 3a’, 7’ |
| 6’ | 6.96 (1H, td, 7.6, 1.2) | 127.7 | 5’, 7’ | | 4’, 7a’ |
| 7’ | 6.48 (1H, d, 7.6) | 108.6 | 6’ | | 3a’, 5’ |
| 7a’ | | 148.5 | | | |
| 8’ | 2.33 (1H, m)<br>1.92 (1H, dd, 13.0, 10.9) | 39.4 | 9’ | | 2’, 3’, 3a’, 9’, 10’, 12’ |
| 9’ | 4.59 (1H, m) | 58.4 | 8’ | 9, 2’, 12’ | 8’, 10’ |
| 10’ | | 166.0 | | | |
| 11’ | | | | | |
| 12’ | 2.45 (2H, d, 7.3) | 33.9 | 13’ | 2’, 9’ | 2’, 3’, 3a’, 8’, 13’, 14’ |
| 13’ | 4.97 (1H, m) | 119.6 | 12’ | | 12’, 15’, 16’ |
| 14’ | | 133.9 | | | |
| 15’ | 1.61 (3H, s) | 25.6 | | | 13’, 14’, 16’ |
| 16’ | 1.55 (3H, s) | 17.8 | | | 13’, 14’, 15’ |

**Table S4.13**. The $^{1}H$ and $^{13}C$ NMR data of product **2f** in DMSO-$d_6$.

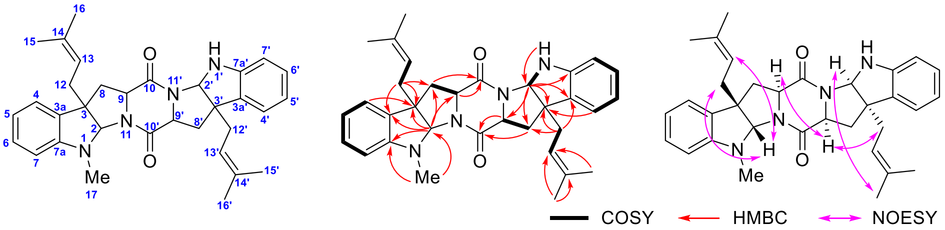

| No. | $\delta_H$ (*J* in Hz) | $\delta_C$ | COSY | NOESY | HMBC |
|---|---|---|---|---|---|
| 1 | | | | | |
| 2 | 5.22 (1H, s) | 84.2 | | 12, 13, 16 | 3, 3a, 8, 9, 7a, 12, 17, 10’ |
| 3 | | 54.0 | | | |
| 3a | | 132.4 | | | |
| 4 | 7.15 (1H, d, 7.2) | 122.6 | 5 | | 3, 6, 7a |
| 5 | 6.66 (1H, td, 7.2, 1.2) | 117.6 | 4, 6 | | 3a, 7 |
| 6 | 7.07 (1H, td, 7.8, 1.2) | 128.3 | 5, 7 | | 4, 7a |
| 7 | 6.45 (1H, d, 7.8) | 106.2 | 6 | | 3a, 5 |
| 7a | | 150.3 | | | |
| 8 | 2.46 (1H, overlapped)<br>2.20 (1H, dd, 12.9, 9.9) | 39.1 | 9 | | 3, 3a, 9, 10,12 |
| 9 | 4.17 (1H, dd, 10.4, 6.3) | 60.0 | 8 | 9’ | 8, 10 |
| 10 | | 167.0 | | | |
| 11 | | | | | |
| 12 | 2.35 (2H, overlapped) | 35.3 | 13 | | 2, 3, 13, 14 |
| 13 | 4.93 (1H, t, 7.1) | 119.2 | 12 | | 15, 16 |
| 14 | | 134.0 | | | |
| 15 | 1.57 (3H, s) | 25.6 | | | 13, 14, 16 |
| 16 | 1.56 (3H, s) | 17.7 | | | 13, 14, 15 |
| 17 | 2.90 (3H, s) | 33.4 | | | 2, 7a |
| 1’ | 6.64 (1H, d, 3.4) | | 2’ | | 3’ |
| 2’ | 5.24 (1H, d, 3.4) | 79.5 | 1’ | 16’ | 12’ |
| 3’ | | 55.1 | | | |
| 3a’ | | 132.2 | | | |
| 4’ | 7.08 (1H, d, 7.2) | 122.2 | 5’ | | 3’, 6’, 7a’ |
| 5’ | 6.60 (1H, td, 7.2, 1.2) | 117.4 | 4’, 6’ | | 3a’, 7’ |
| 6’ | 6.96 (1H, td, 7.8, 1.2) | 127.7 | 5’, 7’ | | 4’, 7a’ |
| 7’ | 6.48 (1H, d, 7.8) | 108.6 | 6’ | | 3a’, 5’ |
| 7a’ | | 148.5 | | | |
| 8’ | 2.37 (1H, overlapped)<br>1.95 (1H, dd, 12.9, 10.8) | 39.5 | 9’ | | 2’, 3’,3a’, 9’, 10’, 12’ |
| 9’ | 4.65 (1H, dd, 10.3, 7.9) | 58.1 | 8’ | 9, 12’ | 10’, 8’ |
| 10’ | | 166.4 | | | |
| 11’ | | | | | |
| 12’ | 2.47 (2H, overlapped) | 34.0 | 13’ | | 2’, 3’, 13’, 14’ |
| 13’ | 4.98 (1H, t, 7.1) | 119.5 | 12’ | | 15’, 16’ |
| 14’ | | 134.0 | | | |
| 15’ | 1.62 (3H, s) | 25.6 | | | 13’, 14’, 16’ |
| 16’ | 1.45 (3H, s) | 17.9 | | | 13’, 14’, 15’ |

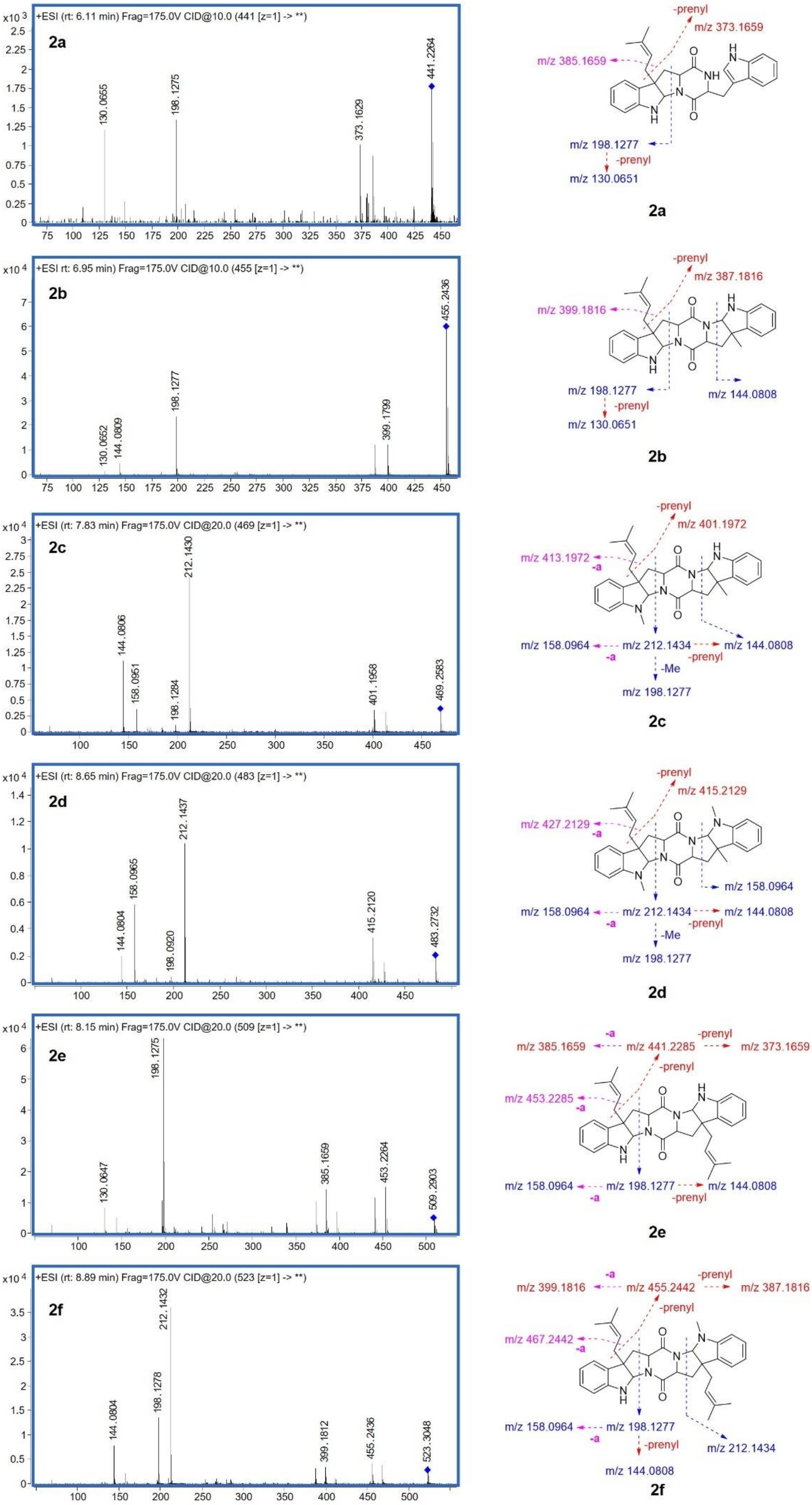

**Figure S4.2**. MS/MS fragmentation analysis of cattleyazines (**2a-f**).

##### 4.3.3. Biosynthetic analysis of cattleyazines

Genome mining of *S. cattleya* NRRL 8057 provided genetic plausibility for the biosynthesis of the cattleyazine family (Table S4.14). Although the genome harbors cyclodipeptide synthases (CDPSs) responsible for assembling the central cWW diketopiperazine backbone, canonical contiguous biosynthetic gene clusters (BGCs) housing the requisite tailoring enzymes were absent. Instead, genome-wide homology searches revealed candidate tailoring enzymes encoded at geographically dispersed genomic loci. Specifically, genes encoding a candidate prenyltransferase and multiple methyltransferases exhibiting high homology to characterized enzymes in related cWW alkaloid pathways were identified across non-contiguous chromosomal segments. These findings indicate that cattleyazine biosynthesis operates via a distributed, non-canonical enzymatic architecture rather than an isolated, contiguous BGC.

**Table S4.14.** Proposed biosynthetic genes and pathway for cattleyazines from *S. cattleya* NRRL 8057.

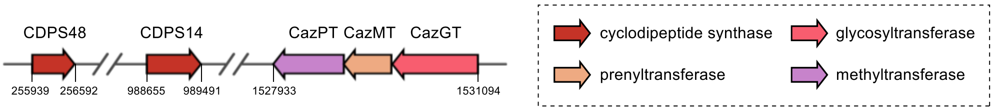

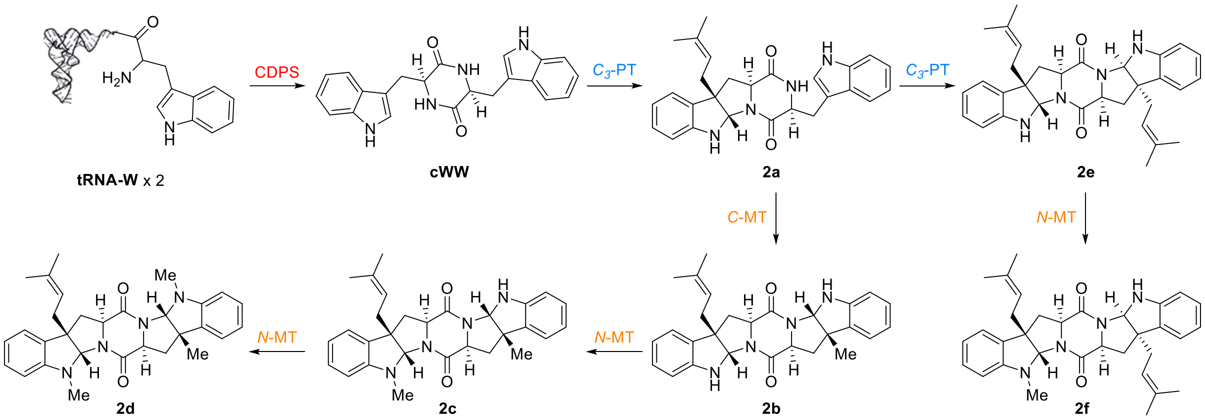

| Name | Accession ID | Size (aa) | Proposed Function | Homologs (identity/positive) | Source Strain |
| --- | --- | --- | --- | --- | --- |
| CDPS48 | WP_014627258.1 | 217 | tRNA-dependent cyclodipeptide synthase | WP_345591213.1 (61%/72%) | *Streptomyces marokkonensis* |
| CDPS14 | WP_014141671.1 | 278 | tRNA-dependent cyclodipeptide synthase | WP_326794319.1 (62%/74%) | *Streptomyces sp.* NBC_01808 |
| CazPT | WP_014142165.1 | 363 | prenyltransferase | WP_276092214.1 (87%/91%) | *Streptomyces silvisoli* |
| CazMT | WP_014142166.1 | 245 | class I SAM-dependent methyltransferase | WP_201877895.1 (96%/98%) | *Streptomyces coffeae* |
| CazGT | WP_231905201.1 | 440 | glycosyltransferase family 4 protein | WP_255932587.1 (86%/91%) | *Streptantibioticus rubrisoli* |

##### 4.3.4. Systematic benchmarking across conserved biosynthetic motifs

We systematically benchmarked the MetRO Agent against the Annotation Agent and Biomni across **2a** to **2f** (Figure S4.3). Because conventional MS/MS cannot reliably distinguish stereoisomers or subtle regioisomeric substitution positions on the indole rings, penalizing models for positional deviations would confound analytical MS/MS limitations with reasoning performance. We therefore performed a substructure-level evaluation across four conserved biosynthetic motifs, comprising the indole or indoline ring, the 2,5-diketopiperazine core, isoprenyl modification, and methylation, while disregarding stereoisomerism and regioisomerism. Across all 22 ground-truth motifs in **2a** to **2f**, the MetRO Agent achieved a 100% identification rate (22/22), substantially outperforming the Annotation Agent (14/22, 63.6%) and Biomni (13/22, 59.1%).

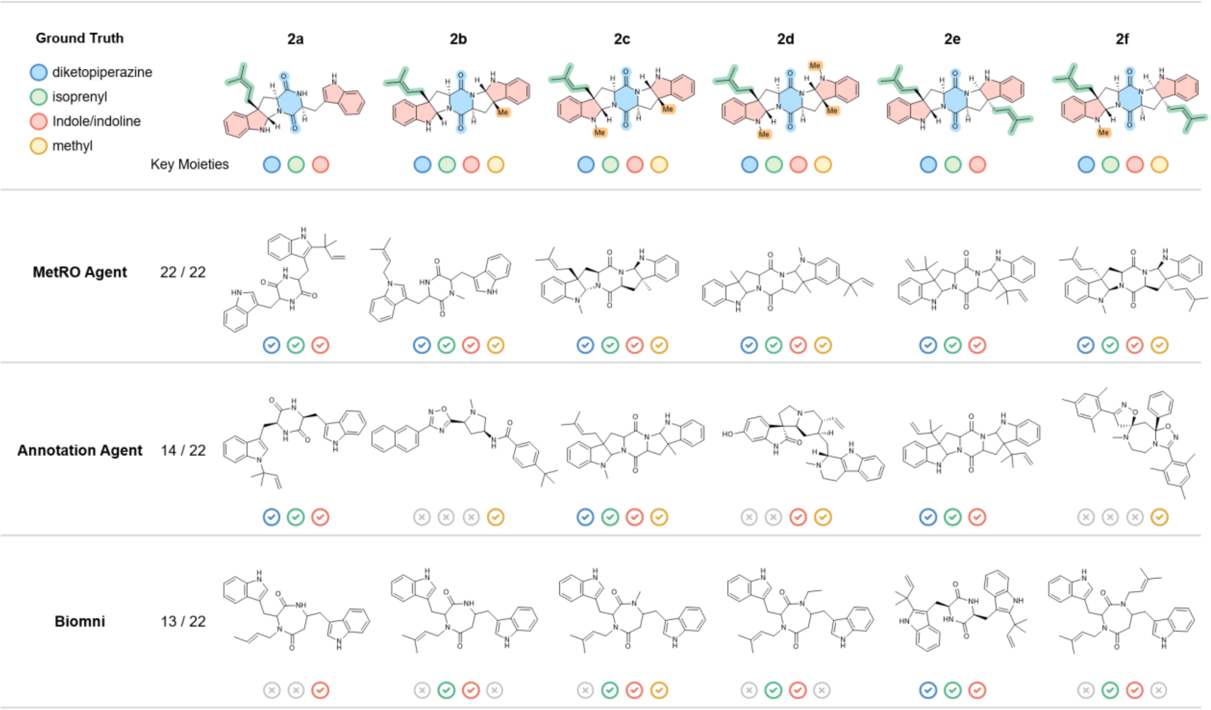

**Figure S4.3**. Substructure motif benchmarking across compounds **2a** to **2f** for the MetRO Agent, Annotation Agent, and Biomni.

### 5. Metabologenomic study of *Streptomyces rapamycinicus* NRRL 5491

This section details the metabologenomic investigation of *Streptomyces rapamycinicus* NRRL 5491. To activate cryptic biosynthetic pathways and generate a comprehensive spectral dataset, *S. rapamycinicus* was cultivated across three media (ISP2, A3M, and MSF) and analyzed by untargeted HPLC-QTOF-MS/MS in data dependent acquisition mode. Building on this foundational dataset, we present four representative mining cases to illustrate the interactive human and AI workflow, showing how MetroScope translates biosynthetic hypotheses and genomically predicted features into executable spectral query scripts and algorithmic parameters to drive targeted discovery of novel natural products.

#### 5.1. Introduction of *S. rapamycinicus* NRRL 5491

As the original producer of the macrolide drug rapamycin, *S. rapamycinicus* NRRL 5491 has been studied for nearly half a century, yet its rich secondary metabolite repertoire remains only partially decoded. Bioinformatic analysis predicts approximately 55 putative BGCs in the genome, whereas literature curation indicates that only 13 distinct chemical scaffolds have been linked to this strain to date (Figure S5.1 and Table S5.1), highlighting substantial untapped biosynthetic potential.

**Figure S5.1**. Genomic BGC landscape and characterized secondary metabolites of *Streptomyces rapamycinicus* NRRL 5491.

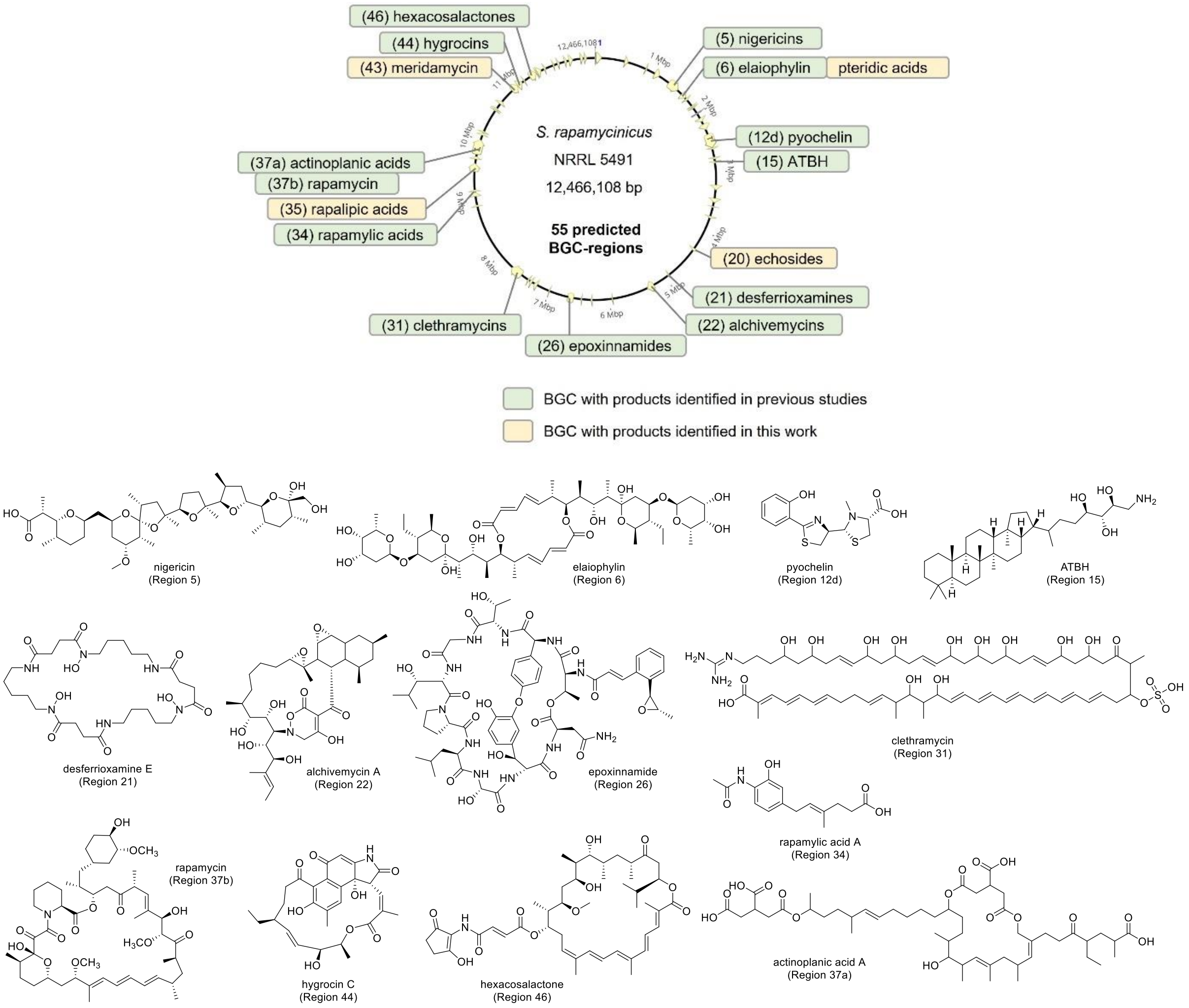

**Table S5.1**. The BGC prediction of *S. rapamycinicus* NRRL 5491 by antiSMASH 8.0.

| Region | From | To | Type | Most similar known cluster | Similarity | Reported Products |
|---|---|---|---|---|---|---|
| 1 | 1 | 106,999 | T3PKS, NRPS, T1PKS | lobophorin A | 36% | |
| 2 | 490,714 | 549,079 | NRPS | coelichelin | 100% | |
| 3 | 857,889 | 868,878 | butyrolactone | cyphomycin | 9% | |
| 4 | 1,023,907 | 1,113,974 | T1PKS | azalomycin F3a | 100% | |
| 5 | 1,297,535 | 1,484,577 | T1PKS | nigericin | 66% | nigericin |
| 6 | 1,583,999 | 1,663,822 | T1PKS | efomycins | 95% | elaiophylin |
| 7 | 1,690,280 | 1,712,398 | redox-cofactor | lankacidin C | 13% | |
| 8 | 1,836,607 | 1,857,362 | hserlactone | heronamides | 8% | |
| 9 | 1,867,930 | 1,878,862 | butyrolactone | | | |
| 10 | 2,083,765 | 2,136,742 | T1PKS, NRPS | meilingmycin | 4% | |
| 11 | 2,193,911 | 2,285,826 | NRPS, T3PKS | feglymycin | 84% | |
| 12 | 2,375,928 | 2,597,259 | T1PKS, NRPS | thiazostatin | 86% | pyochelin |
| 13 | 2,599,171 | 2,623,572 | lanthipeptide-class-i | steffimycin D | 16% | |
| 14 | 2,763,243 | 2,785,685 | lassopeptide | | | |
| 15 | 2,823,691 | 2,850,355 | terpene | hopene | 76% | ATBH |
| 16 | 3,223,797 | 3,296,312 | T2PKS | spore pigment | 83% | |
| 17 | 3,439,167 | 3,501,650 | T1PKS | notonesomycin A | 10% | |
| 18 | 3,565,652 | 3,576,992 | RiPP-like | | | |
| 19 | 3,735,560 | 3,765,536 | NI-siderophore | | | |
| 20 | 4,330,256 | 4,373,102 | NRPS-like | echosides | 100% | |
| 21 | 4,922,133 | 4,951,920 | NI-siderophore | desferrioxamines | 83% | desferrioxamines |
| 22 | 5,234,588 | 5,353,762 | T1PKS, NRPS | alchivemycins | 88% | alchivemycins |
| 23 | 5,941,121 | 5,954,272 | hydrogen-cyanide | | | |
| 24 | 6,279,638 | 6,302,040 | terpene | TVA-YJ-2 | 9% | |
| 25 | 6,446,981 | 6,467,955 | terpene-precursor | | | |
| 26 | 6,595,547 | 6,698,033 | NRPS,arylpolyene | atratumycin | 57% | epoxinnamides |
| 27 | 6,995,321 | 7,016,463 | indole | 5-isoprenylindole-3-carboxylate β-D-glycosyl ester | 61% | |
| 28 | 7,231,420 | 7,275,430 | NRPS | ochronotic pigment | 75% | |
| 29 | 7,326,306 | 7,367,451 | arylpolyene | cinnapeptin | 50% | |
| 30 | 7,383,794 | 7,396,202 | RiPP-like | granaticin | 10% | |
| 31 | 7,536,110 | 7,731,369 | T1PKS | clethramycin | 69% | clethramycins |
| 32 | 8,900,244 | 8,910,648 | ectoine | ectoine | 100% | |
| 33 | 9,072,916 | 9,139,747 | NI-siderophore, T1PKS | peucechelin | 20% | |
| 34 | 9,142,238 | 9,171,290 | terpene | aurachins | 20% | rapamylic acids |
| 35 | 9,476,383 | 9,606,811 | T1PKS | akaeolide | 20% | |
| 36 | 9,679,422 | 9,721,254 | NRPS-like | BD-12 | 71% | |
| 37a | 9,758,772 | 10,005,258 | T1PKS | | | actinoplanic acids |
| 37b | 9,758,772 | 10,005,258 | T1PKS,NRPS | rapamycin | 100% | rapamycin |
| 38 | 10,085,595 | 10,126,623 | PKS-like | rustmicin | 20% | |
| 39 | 10,129,058 | 10,150,332 | terpene | 2-methylisoborneol | 100% | |
| 40 | 10,535,551 | 10,557,550 | terpene | pristinol | 100% | |
| 41 | 10,565,430 | 10,586,530 | terpene | | | |
| 42 | 10,678,667 | 10,730,137 | T1PKS, arylpolyene | cinnapeptin | 46% | |
| 43 | 10,975,651 | 11,092,511 | NRPS, T1PKS | meridamycin | 76% | |
| 44 | 11,098,305 | 11,181,938 | T1PKS, NRPS-like | hygrocin | 93% | hygrocins |
| 45 | 11,211,895 | 11,232,977 | terpene-precursor | | | |
| 46 | 11,335,627 | 11,459,842 | T1PKS, hglE-KS | hexacosalactone A | 79% | hexacosalactones |
| 47 | 11,461,501 | 11,471,719 | RiPP-like | | | |
| 48 | 11,475,479 | 11,554,252 | NRPS | cyclofaulknamycin | 8% | |
| 49 | 11,604,043 | 11,628,099 | terpene | brasilicardin A | 38% | |
| 50 | 11,765,022 | 11,785,930 | terpene | clipibycyclene | 4% | |
| 51 | 11,835,618 | 11,878,356 | NRPS-like | echosides | 11% | |
| 52 | 11,957,176 | 11,998,132 | betalactone | Sch-47554 | 7% | |
| 53 | 12,035,409 | 12,100,677 | T1PKS | hitachimycin | 22% | |
| 54 | 12,222,724 | 12,274,150 | NRPS | clethramycin | 4% | |
| 55 | 12,289,607 | 12,332,240 | T1PKS | geldanamycin | 39% | |

#### 5.2. Discovery of products from the echoside biosynthetic gene cluster (BGC-20)

Region 20 of *S. rapamycinicus* NRRL 5491 harbors an echoside biosynthetic gene cluster (BGC-20). Although related gene clusters have been examined in other strains[42], corresponding echoside products have not yet been reported in *S. rapamycinicus*. The interactive human and AI mining workflow for BGC-20 is detailed below.

##### (1) Human scientist prompt

The researcher supplies a combined prompt linking top-down diagnostic feature retrieval with bottom-up structural reasoning by the MetRO Agent.

“*The sample is an extract from Streptomyces rapamycinicus NRRL 5491 in negative ESI mode. This strain possesses a biosynthetic gene cluster capable of producing echosides such as echoside B. These metabolites feature a glucuronic acid moiety, typically producing characteristic fragment ions at m/z 175.0248 (±0.005 Da) and m/z 113.0244 (±0.005 Da), with precursor m/z values in the range of 250 to 600 Da. Please search the dataset for all candidate spectra matching these fragment ions and precursor mass constraints, deduce the chemical structures for the retrieved spectra, and evaluate whether natural products of the echoside class are present.*”

##### (2) MetroScope automated workflow and outputs

Upon receiving the prompt, MetroScope executes the end to end analytical workflow autonomously.

- Top-Down Spectral Mining: The Query Agent parses the prompt into executable MassQL script to screen the raw dataset for diagnostic glucuronic acid fragment ions at *m/z* 175.0248 and *m/z* 113.0244.
- Deep Structural Reasoning: The Annotation Agent and MetRO Agent perform fragmentation analysis, multi candidate evaluation, and biologically informed ranking to generate structural candidates (Table S5.2).

##### (3) Experimental Verification and Scientific Evaluation

Among the eight candidate ions recalled by MetroScope, two ions (**3a** and **3b**) were predicted as echoside derivatives. The top ranked candidate from the MetRO Agent matched the expected echoside scaffolds and was verified by manual inspection (Figure S5.2).

For the remaining candidate ions (**4a** to **4f**) that showed characteristic glucuronic acid neutral losses, the MetRO Agent inferred distinct non-echoside scaffolds. Ions **4a**, **4b** and **4c** were predicted as flavonoid glycosides. Scale up fermentation in MSF medium followed by isolation and NMR analysis confirmed compounds **4a** and **4b** as 7-O-glucuronidated isoflavones (Table S5.3), whereas compound **4c** was assigned by MS/MS analysis (Figure S5.3).

These isoflavone glucuronides appeared exclusively in soybean containing MSF medium, showing that the isoflavone aglycone derives from medium components while the glucuronic acid moiety is attached through host biotransformation. This observation indicates a promiscuous glycosyltransferase in *Streptomyces rapamycinicus* capable of glucuronidating diverse scaffolds. Proposed pathway for echosides appears in Figure S5.4.

**Table S5.2**. Summary of candidate ions annotated by MetroScope for the echoside BGC.

| No | m/z | Formula | MetroScope deduction | Proposed Structure |
|---|---|---|---|---|
| 1 | 407.135 (**4d**) | $C_{20}H_{24}O_9$ | **[De novo (MetRO Agent)]** Predicted as a coumarin O-glucuronide bearing a saturated 4-hydroxy-3-methylbutyl side chain; showing diagnostic neutral loss of 220.021 Da (glucuronic acid + CO2) to m/z 187.114. | 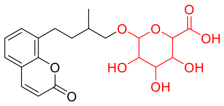 |
| 2 | 428.076 (**4e**) | $C_{24}H_{15}NO_7$ | **[De novo (MetRO Agent)]** Deduced as an O-glucuronide conjugate with a highly unsaturated, nitrogen-containing aryl polyyne aglycone (C18H7NO), characterized by dominant glucuronic acid fragment ions (m/z 175, 113, 85). | 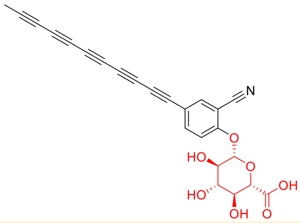 |
| 3 | 429.082 (**4a**) | $C_{21}H_{18}O_{10}$ | **[OrthoMS, Rank 1]** Identified as chrysin 7-O-β-D-glucuronide (or isoflavone glucuronide), displaying a dominant loss of 176.027 Da to release the deprotonated chrysin aglycone (m/z 253.055). | 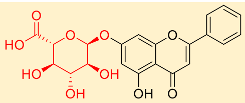 |
| 4 | 445.077 (**4b**) | $C_{21}H_{18}O_{11}$ | **[MetGenX, Rank 1]** Assigned as apigenin-7-O-glucuronide (or isoflavone glucuronide), releasing the deprotonated apigenin aglycone as base peak at m/z 269.050 via glucuronide loss (176.027 Da). | 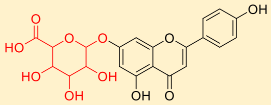 |
| 5 | 453.119 (**3b**) | $C_{24}H_{22}O_9$ | **[MetGenX, Rank 1]** Confirmed as echoside C, an O-glucuronide conjugate of a 2,5-diphenyl-trihydroxybenzene aglycone yielding the base peak at m/z 277.091 (loss of 176.028 Da). | 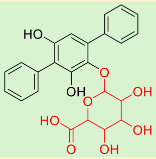 |
| 6 | 459.093 (**4c**) | $C_{22}H_{20}O_{11}$ | **[MetGenX, Rank 1]** Assigned as oroxylin A 7-O-glucuronide (or isoflavone glucuronide), exhibiting a 176.029 Da loss to the oroxylin A aglycone (m/z 283.064) followed by methyl radical loss to m/z 268.040. | 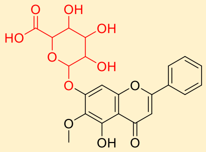 |
| 7 | 467.134 (**3a**) | $C_{25}H_{24}O_9$ | **[OrthoMS, Rank 1]** Confirmed as echoside B, an O-glucuronide of 3-hydroxy-4-methoxy-2,5-diphenylphenol, producing a characteristic demethylated quinone methide anion at m/z 276.083. | 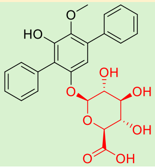 |
| 8 | 494.167 (**4f**) | $C_{23}H_{29}NO_{11}$ | **[De novo (MetRO Agent)]** Deduced as an acyl glucuronide of a carboxy-N-allylbenzamide bearing a 4-acetoxybutyl side chain, showing characteristic losses of glucuronic acid (176.030 Da) and CO2. | 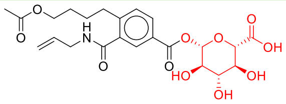 |

**Figure S5.2**. MS/MS spectra and structural elucidation of echosides B (**3a**) and C (**3b**).

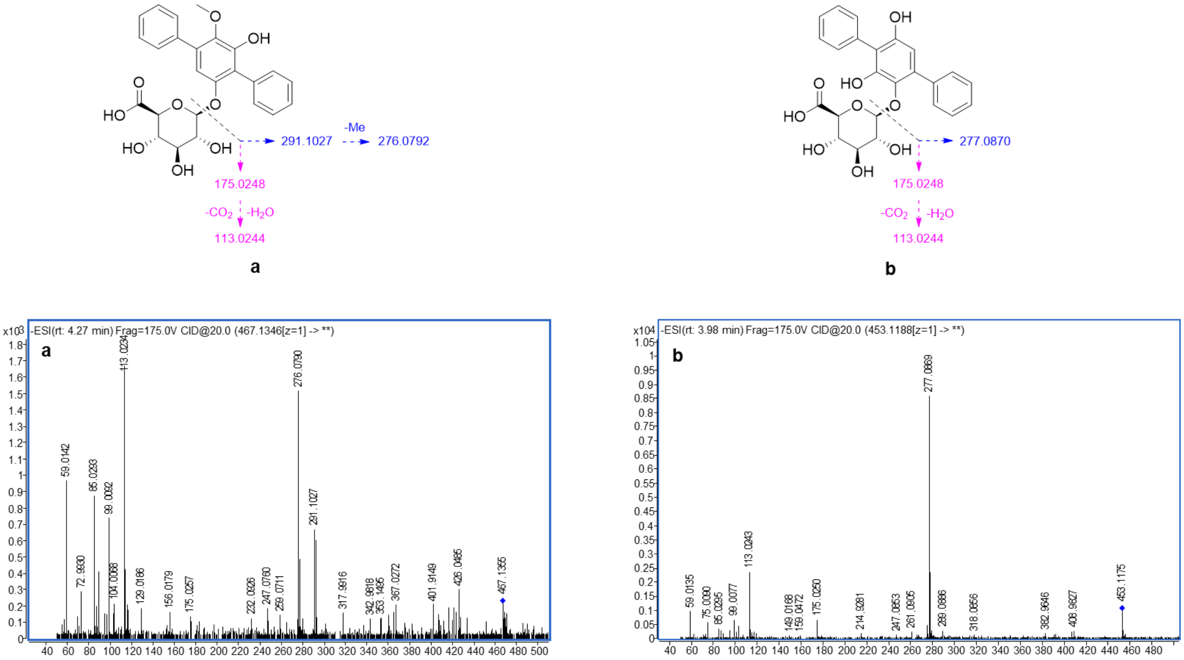

**Table S5.3.** The $^{1}$H and $^{13}$C NMR data of isoflavones **4a** and **4b** in MeOH-$d_4$.

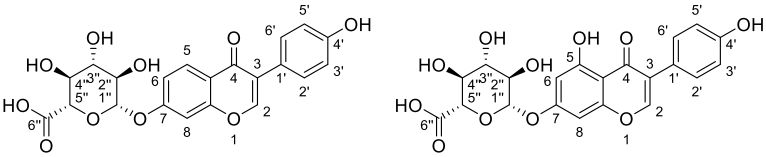

| **4a** | | | **4b** | | |
|---|---|---|---|---|---|
| **No.** | **$\delta_H$ ($J$ in Hz)** | **$\delta_C$** | **No.** | **$\delta_H$ ($J$ in Hz)** | **$\delta_C$** |
| 2 | 8.16 (s) | 155.1 | 2 | 8.11 (s) | 155.3 |
| 3 | | 124.1 | 3 | | 123.1 |
| 4 | | 178.0 | 4 | | 182.5 |
| 4a | | 120.4 | 4a | | 101.4 |
| 5 | 8.12 (d, 8.8) | 128.4 | 5 | | 163.5 |
| 6 | 7.18 (dd, 8.8, 2.3) | 116.9 | 6 | 6.48 (d, 2.1) | 101.0 |
| 7 | | 163.1 | 7 | | 164.4 |
| 8 | 7.21 (d, 2.2) | 101.6 | 8 | 6.66 (d, 2.2) | 95.8 |
| 8a | | 159.1 | 8a | | 159.2 |
| 1’ | | 126.2 | 1’ | | 125.0 |
| 2’ | 7.37 (d, 8.6) | 131.4 | 2’ | 7.38 (d, 8.3) | 131.4 |
| 3’ | 6.84 (d, 8.6) | 116.2 | 3’ | 6.84 (d, 8.2) | 116.3 |
| 4’ | | 158.8 | 4’ | | 158.9 |
| 5’ | 6.84 (d, 8.6) | 116.2 | 5’ | 6.84 (d, 8.2) | 116.3 |
| 6’ | 7.37 (d, 8.6) | 131.4 | 6’ | 7.38 (d, 8.3) | 131.4 |
| 1’’ | 5.20 (d, 6.9) | 104.9 | 1’’ | 5.13 (d, 5.4) | 108.1 |
| 2’’ | 3.65 (m) | 74.4 | 2’’ | 3.63 (m) | 74.4 |
| 3’’ | 3.57 (m) | 76.6 | 3’’ | 3.54 (m) | 76.5 |
| 4’’ | 3.57 (m) | 72.9 | 4’’ | 3.54 (m) | 72.9 |
| 5’’ | 4.10 (d, 9.7) | 77.2 | 5’’ | 4.07 (d, 9.7) | 77.2 |
| 6’’ | | 172.4 | 6’’ | | 172.3 |

**Figure S5.3**. MS/MS spectral analysis and structural assignment of biotransformed isoflavone 7-O-glucuronides (**4a–c**).

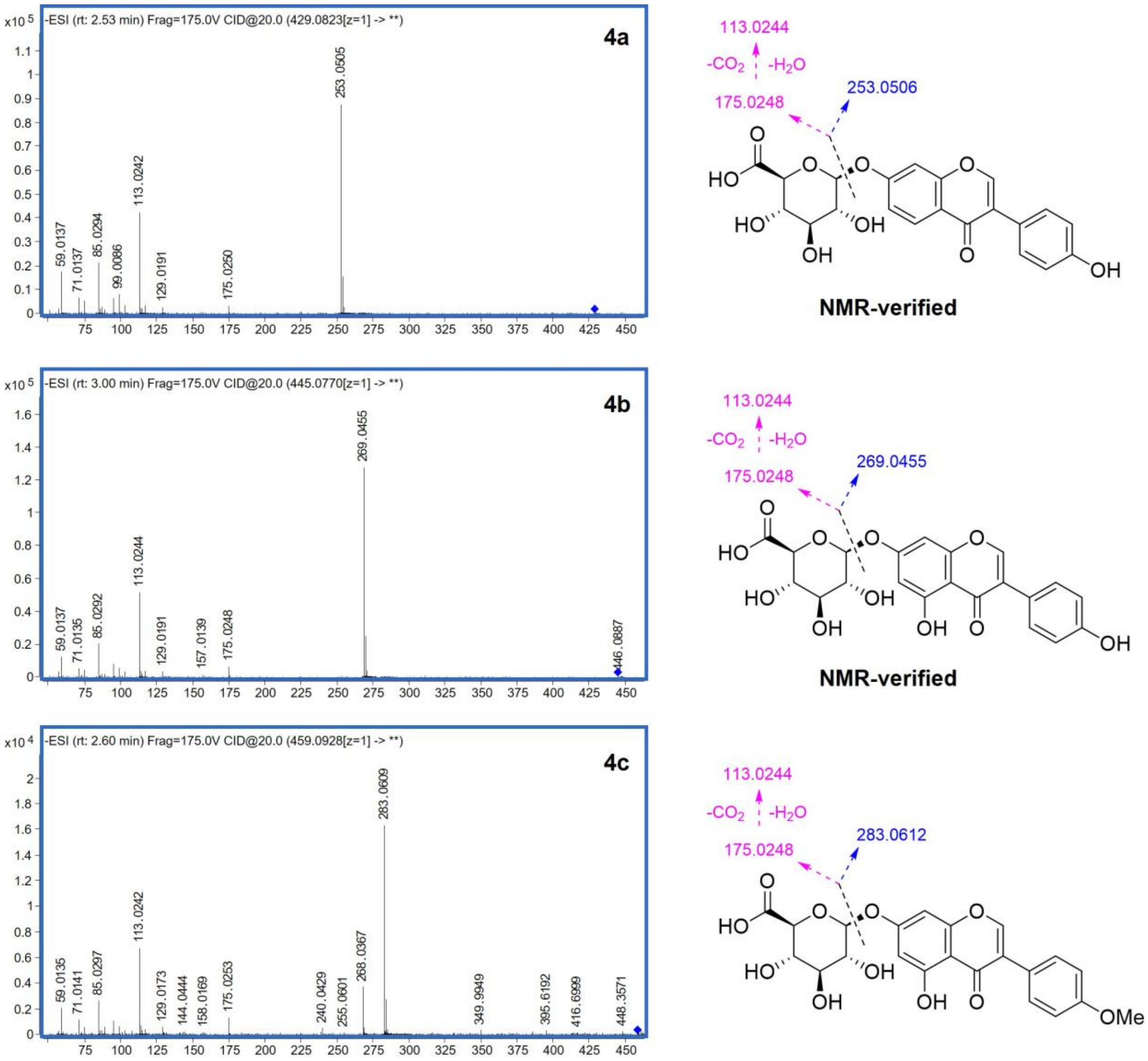

**Figure S5.4**. Genomic organization of the echoside BGC (region 20) and proposed biosynthetic pathways for echosides.

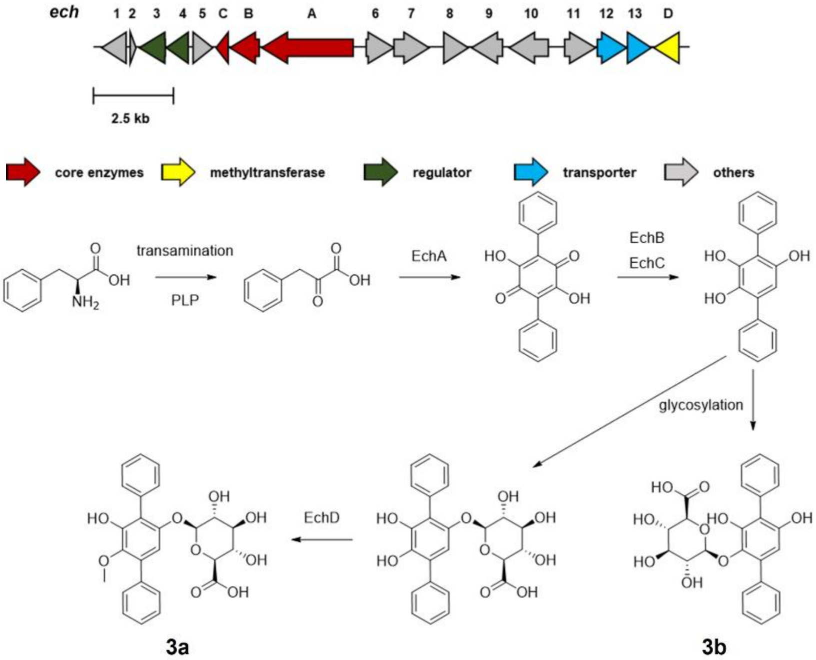

| No. | Accession ID | Size (aa) | Proposed Function | Homologs (identity/positive) | Source Strain |
| --- | --- | --- | --- | --- | --- |
| Ech1 | WP_121824821.1 | 256 | SDR family NAD(P)-dependent oxidoreductase | WP_432253165.1 (91%/94%) | *Streptomyces* sp. HNM1019 |
| Ech2 | WP_020868478.1 | 60 | DUF6104 family protein | WP_347242139.1 (92%/96%) | *Streptomyces* sp. IB2014 016-6 |
| Ech3 | WP_020868479.1 | 271 | AfsR/SARP family transcriptional regulator | WP_167503318.1 (97%/97%) | *Streptomyces malaysiensis* |
| Ech4 | WP_020868480.1 | 227 | TetR/AcrR family transcriptional regulator | WP_014054855.1 (89%/91%) | *Streptomyces violaceusniger* |
| Ech5 | WP_020868481.1 | 206 | malonic semialdehyde reductase | WP_386953975.1 (92%/93%) | *Streptomyces* sp. NPDC127074 |
| EchC | WP_020868482.1 | 132 | nuclear transport factor 2 | WP_044570060.1 (98%/99%) | *Streptomyces iranensis* |
| EchB | WP_020868483.1 | 307 | NAD-dependent epimerase/dehydratase | MBP8533567.1 (98%/99%) | *Streptomyces* sp. MK37H |
| EchA | WP_254807106.1 | 948 | NRPS | WP_240529369.1 (91%/93%) | *Streptomyces antioxidans* |
| Ech6 | WP_020868485.1 | 285 | DUF4097 family beta strand repeat-containing protein | WP_164428192.1 (94%/96%) | *Streptomyces rhizosphaericus* |
| Ech7 | WP_020868486.1 | 372 | PadR family transcriptional regulator | WP_044570067.1 (94%/94%) | *Streptomyces iranensis* |
| Ech8 | WP_020868487.1 | 247 | antibiotic biosynthesis monooxygenase | WP_382959665.1 (86%/91%) | *Streptomyces* sp. NPDC056669 |
| Ech9 | WP_020868488.1 | 320 | zinc-binding dehydrogenase | WP_393652618.1 (92%/95%) | *Streptomyces* sp. NPDC048639 |
| Ech10 | WP_121824819.1 | 410 | NAD(P)-dependent malic enzyme | WP_201871301.1 (93%/96%) | *Streptomyces coffeae* |
| Ech11 | WP_020868490.1 | 317 | ABC transporter substrate-binding protein | WP_211123691.1 (94%/98%) | *Streptomyces yatensis* |
| Ech12 | WP_020868491.1 | 312 | amino acid ABC transporter permease | WP_398294725.1 (90%/95%) | *Streptomyces* sp. NPDC021212 |
| Ech13 | WP_121825398.1 | 250 | amino acid ABC transporter ATP-binding protein | WP_277348211.1 (91%/96%) | *Streptomyces zingiberis* |
| EchD | WP_020868493.1 | 258 | methyltransferase | WP_086880710.1 (95%/96%) | *Streptomyces rhizosphaericus* |

#### 5.3. Discovery of products from the elaiophylin biosynthetic gene cluster (BGC-6)

Region 6 of *S. rapamycinicus* NRRL 5491 harbors a modular PKS gene cluster (BGC-6) responsible for biosynthesizing the macrolide dimer elaiophylin[43]. We hypothesized that this BGC also generates monomeric products[44] that remain uncharacterized in *S. rapamycinicus*. To capture these potential monomeric polyketides systematically, we executed an interactive human and AI cross-omics workflow.

##### (1) Human scientist prompt

The researcher submits a combined prompt defining the biosynthetic mass defect filtering (MDF) window for monomeric polyketide cores together with structural reasoning instructions.

*"The sample is an extract from Streptomyces rapamycinicus NRRL 5491 in negative ESI mode. The strain harbors a Type I PKS gene cluster capable of producing elaiophylin derivatives. Through bioinformatic analysis, the mass defect filtering (MDF) window for monomeric products is defined as: [C21H36O6]-, Odd, +[H2O]*[-1,0], +[O]*[0,1], +[H2]*[0,1], +[C6H10O3]*[0,1]. Please use MDF screening to search the dataset for all candidate spectra matching this MDF window, deduce the chemical structures for all candidate spectra, and evaluate whether monomeric polyketide derivatives are present."*

##### (2) MetroScope automated workflow and outputs

Upon receiving the prompt, MetroScope executes the end to end analytical pipeline autonomously.

- Biosynthesis-Guided Mass Defect Filtering: The Query Agent parses the MDF parameter bounds *[C21H36O6]-, Odd, +[H2O]*[-1,0], +[O]*[0,1], +[H2]*[0,1], +[C6H10O3]*[0,1]*, then invokes BioMDF to screen the negative mode dataset, retrieving 13 candidate precursor ions matching the targeted polyketide mass defect window.
- Deep Structural Reasoning: The Annotation Agent and MetRO Agent coordinate multi-tool candidate pools and perform de novo fragmentation reasoning to generate structural assignments (Table S5.4).

##### (3) Experimental verification and scientific evaluation

Among the 13 candidate ions retrieved by BioMDF for BGC 6, ions 7, 9, and 10 were annotated as lysophosphatidylglycerol species, reflecting common phospholipid background ions in negative ESI mode. Additional non pteridic acid assignments included ion 1 as a 3 hydroxytridecanoic acid derivative bearing a 3,6 dideoxyhexopyranosyl unit, ion 4 as an acyclic monounsaturated polyhydroxy fatty acid or polyketide monomer, two distinct spectra at *m/z* 509.312 corresponding to a spiroacetal esterified monomer (ion 11) and an acyclic C28 polyketide triacid (ion 12), and ion 13 as an acetylated macrolactone monomer with a tetrahydropyran core.

Within the targeted monomeric polyketide group, candidate ions 2 (**5a**), 3 (**5b**), 5 (**5c**), 6 (**5d**), and 8 (**5e**) were assigned as pteridic acid related monomers. Scale up fermentation and targeted isolation yielded compound **5a** as a stereoisomeric mixture, and 1D and 2D NMR analyses confirmed the monomeric spiroketal polyketides pteridic acids F and H (Table S5.5). Guided by the NMR verified pteridic acid scaffold and characteristic MS/MS fragmentation patterns, the related congeners were assigned as pteridic acid A (**5b**), a propanoate bearing linear polyketide congener (**5c**), a hemiacetal containing spiroketal congener (**5d**), and a triacetate spiroketal derivative (**5e**).

These findings indicate that BGC 6 in *S. rapamycinicus* NRRL 5491 is associated with monomeric spiroketal polyketides such as pteridic acids alongside dimeric macrolides. Notably, no glycosylated forms of these monomeric pteridic acids were observed in the dataset, suggesting that glycosylation in this pathway is coupled with macrocyclic dimerization. Proposed pathways for pteridic acid monomers and elaiophylin derivatives appear in Figure S5.6.

**Table S5.4**. Summary of candidate ions annotated by MetroScope for the elaiophylin BGC.

| No | m/z | Formula | Agent deduction | Proposed Structure |
|---|---|---|---|---|
| 1 | 375.238 | $C_{19}H_{36}O_7$ | **[OrthoMS, Rank 1]** Deduced as a 3-hydroxytridecanoic acid derivative bearing a 3,6-dideoxyhexopyranosyl unit, exhibiting characteristic glycosidic cleavage and carboxylate charge-assisted fragmentation patterns. | 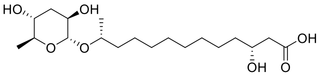 |
| 2 | 381.228 (**5a**) | $C_{21}H_{34}O_6$ | **[De novo (MetRO Agent)]** Predicted as a pteridic acid-type monomer containing a 5,6-dihydro-2H-pyran-2-one terminus and oxygenated side chain, yielding a diagnostic dihydropyranone fragment at m/z 193.089 followed by CO2/CO loss. | 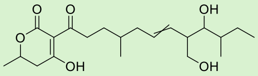 |
| 3 | 397.223 (**5b**) | $C_{21}H_{34}O_7$ | **[OrthoMS, Rank 1]** Confirmed as pteridic acid A, featuring two THF rings and an ester bridge; displays acetone enolate (m/z 57.034) and THF backbone fragment (m/z 265.146). | 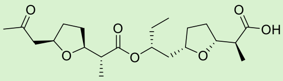 |
| 4 | 419.265 | $C_{21}H_{40}O_8$ | **[De novo (MetRO Agent)]** Inferred as an acyclic monounsaturated polyhydroxy fatty acid/polyketide monomer, producing charge-remote carboxylate fragments at m/z 141, 99, and 59 characteristic of a polyol chain. | 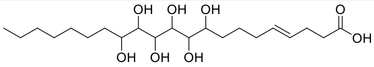 |
| 5 | 423.239 (**5c**) | $C_{23}H_{36}O_7$ | **[De novo (MetRO Agent)]** Assigned as a linear polyketide monomer (pteridic acid congener) with a propanoate ester and conjugated alkene system, producing propanoate (m/z 73.030) and C13 carboxylate (m/z 237.115) fragments. | 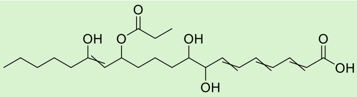 |
| 6 | 465.250 (**5d**) | $C_{25}H_{38}O_8$ | **[OrthoMS, Rank 4]** Predicted as a pteridic acid-like spiroketal polyketide monomer containing a hemiacetal core and unsaturated side chain, showing neutral loss of C10H18O3 (m/z 279.125) and key enolate ions (m/z 139, 95). | 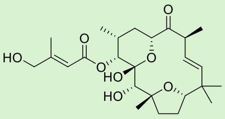 |
| 7 | 469.257 | $C_{21}H_{43}O_9P$ | **[MetGenX, Rank 1]** Identified as lysophosphatidylglycerol (LPG 15:0 / Bacilysocin, matrix lipid), characterized by the 12-methyltetradecanoate anion (m/z 241.222) and phosphoglycerol head group ions (m/z 153, 97, 79). | 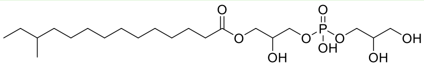 |
| 8 | 479.265 (**5e**) | $C_{26}H_{40}O_8$ | **[OrthoMS, Rank 2]** Assigned as a triacetate derivative of a spiroketal polyketide monomer, showing a base peak at m/z 153.057 and characteristic neutral losses corresponding to the isopropyl-bearing spiroketal core. | 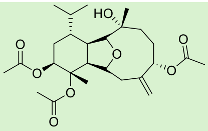 |
| 9 | 483.272 | $C_{22}H_{45}O_9P$ | **[MetGenX Rank 1 / DeepMet Rank 4]** Identified as lysophosphatidylglycerol (LPG 16:0, matrix lipid), displaying a prominent palmitate anion (m/z 255.236) via ester cleavage loss of 228.036 Da, alongside phosphate diagnostic ions (m/z 153, 79). | 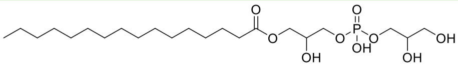 |

| | | | | |
|---|---|---|---|---|
| 10 | 495.273 | $C_{23}H_{45}O_9P$ | **[MetGenX Rank 1 / DeepMet Rank 2]** Identified as lysophosphatidylglycerol (LPG 17:1, matrix lipid), yielding the heptadec-9-enoate carboxylate (m/z 267.238) via loss of the phosphoglycerol head group (228.035 Da) alongside phosphate ions (m/z 171, 153, 79). | 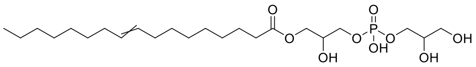 |
| 11 | 509.312 | $C_{28}H_{46}O_8$ | **[De novo (MetRO Agent)]** Predicted as an esterified polyketide monomer composed of a C18 spiroacetal alcohol and a C10 hydroxy-dienoic acid, yielding paired diagnostic fragments at m/z 183.108 and m/z 325.204 upon ester cleavage. | 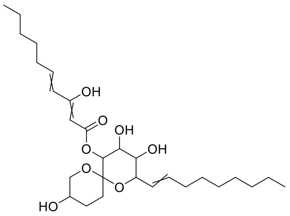 |
| 12 | 509.312 | $C_{28}H_{46}O_8$ | **[De novo (MetRO Agent)]** Deduced as an acyclic C28 polyketide triacid, showing sequential losses of three CO2 molecules (m/z 465, 421, 359) and base peak m/z 403.323 (loss of 2CO2 + H2O) in negative ESI mode. | 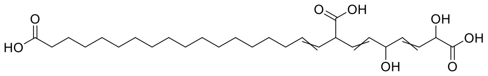 |
| 13 | 527.322 | $C_{28}H_{48}O_9$ | **[OrthoMS, Rank 2]** Inferred as an acetylated macrolactone monomer with a tetrahydropyran core, releasing acetate anion (m/z 59.014) and exhibiting double water loss (m/z 491.302) and core cleavage (m/z 325.203). | 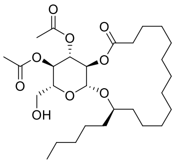 |

**Table S5.5**. The $^1H$ and $^{13}C$ NMR data of pteridic acids F and H (**5a**) in MeOH-$d_4$.

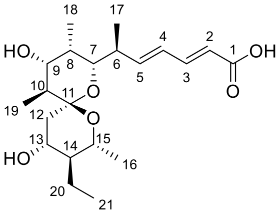

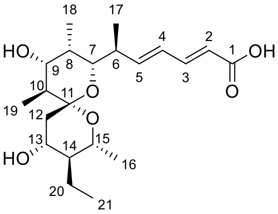

| pteridic acid F (11*S*-**5a**) | | | pteridic acid H (11*R*-**5a**) | | |
|---|---|---|---|---|---|
| **No.** | **$\delta_H$ ($J$ in Hz)** | **$\delta_C$** | **No.** | **$\delta_H$ ($J$ in Hz)** | **$\delta_C$** |
| 1 | | 170.7 | 1 | | 170.6 |
| 2 | 5.79 (d, 15.3) | 120.9 | 2 | 5.77 (d, 15.3) | 121.4 |
| 3 | 7.25 (dd, 15.3, 10.9) | 147.1 | 3 | 7.21 (dd, 15.3, 10.9) | 146.6 |
| 4 | 6.27 (dd, 15.2, 10.9) | 129.4 | 4 | 6.21 (dd, 15.3, 10.9) | 129.6 |
| 5 | 6.13 (dd, 15.2, 8.4) | 149.4 | 5 | 6.05 (dd, 15.2, 9.0) | 150.5 |
| 6 | 2.50 (m) | 40.5 | 6 | 2.42 (m) | 40.4 |
| 7 | 3.32 (m) | 77.9 | 7 | 3.79 (dd, 10.1, 2.1) | 75.5 |
| 8 | 2.01 (m) | 37.7 | 8 | 1.97 (m) | 37.4 |
| 9 | 3.54 (dd, 11.6, 4.7) | 74.4 | 9 | 3.65 (dd, 11.1, 4.7) | 72.8 |
| 10 | 1.67 (m) | 42.0 | 10 | 1.48 (m) | 42.2 |
| 11 | | 103.2 | 11 | | 103.2 |
| 12 | 2.17 (dd, 13.1, 4.4) | 33.8 | 12 | 2.24 (dd, 14.8, 6.1) | 38.4 |
| | 1.31 (dd, 13.2, 11.2) | | | 1.58 (dd, 14.8, 2.1) | |
| 13 | 3.65 (td, 10.8, 4.3) | 66.2 | 13 | 3.54 (m) | 70.4 |
| 14 | 1.02 (m) | 52.1 | 14 | 1.44 (m) | 51.3 |
| 15 | 3.87 (m) | 69.7 | 15 | 3.36 (m) | 72.9 |
| 16 | 1.13 (d, 6.2) | 20.4 | 16 | 1.15 (d, 6.1) | 20.9 |
| 17 | 1.00 (d, 6.8) | 15.8 | 17 | 0.95 (d, 6.8) | 16.1 |
| 18 | 0.93 (d, 6.9) | 5.3 | 18 | 0.86 (d, 6.9) | 5.0 |
| 19 | 0.97 (d, 6.8) | 12.7 | 19 | 0.91 (d, 6.6) | 12.0 |
| 20 | 1.62 (m) | 19.7 | 20 | 1.56 (m) | 24.8 |
| | 1.43 (m) | | | 1.14 (m) | |
| 21 | 0.81 (t, 7.6) | 10.3 | 21 | 0.88 (t, 7.4) | 11.0 |

**Figure S5.5**. MS/MS fragmentation analysis of pteridic acids F and H (**5a**).

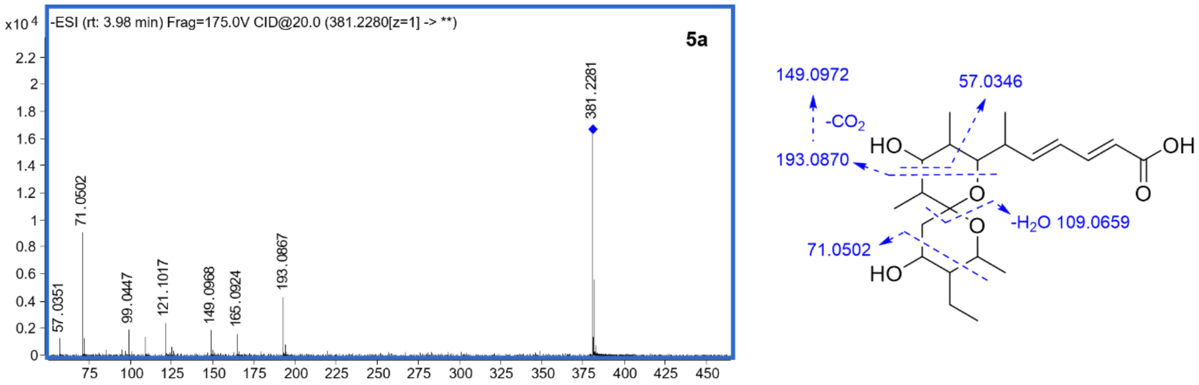

**Figure S5.6**. Genomic organization of the elaiophylin BGC (region 6) and proposed biosynthetic pathways for dimeric elaiophylins and monomeric pteridic acids.

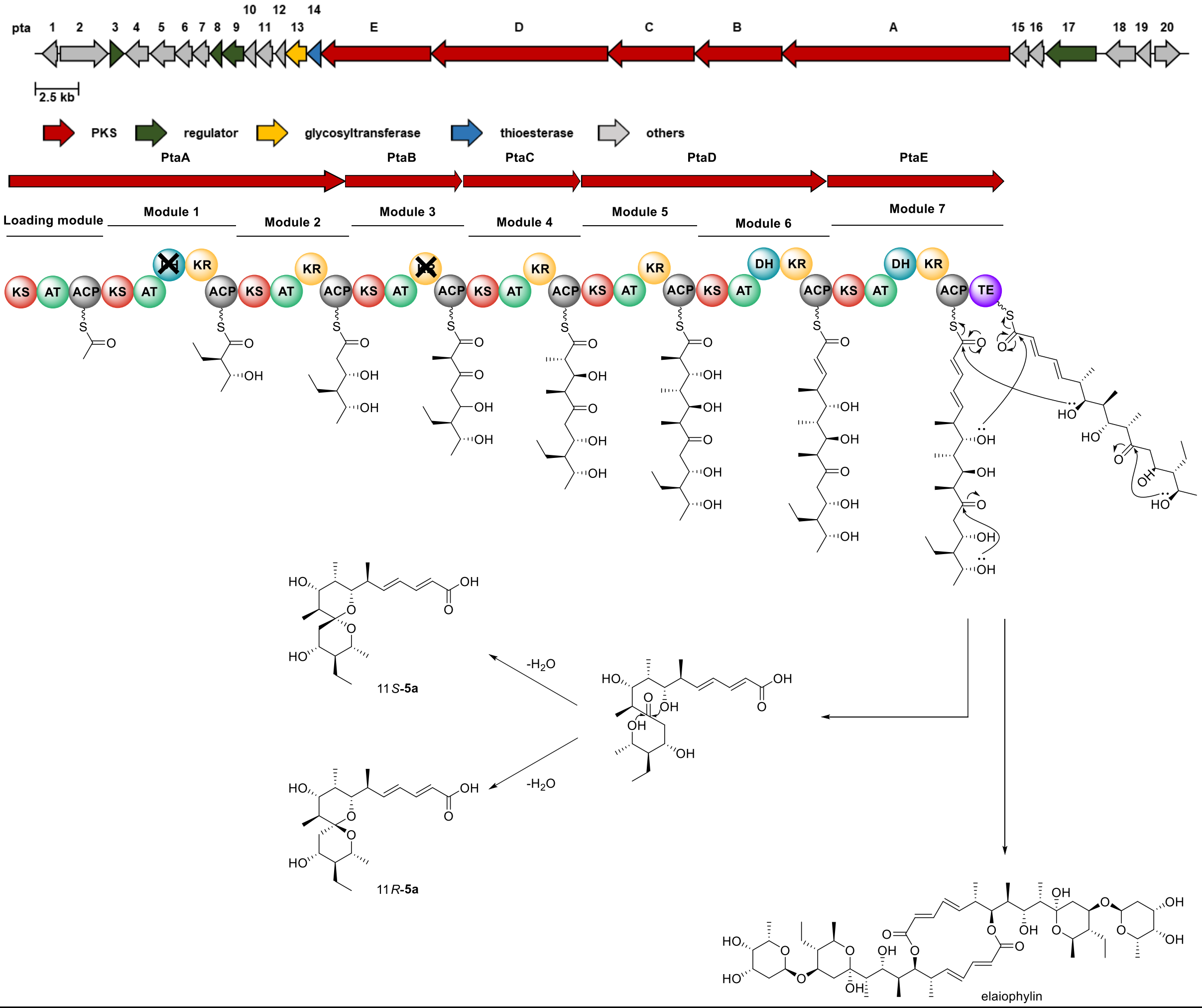

| No. | Accession ID | Size (aa) | Proposed Function | Homologs (identity/positive) | Source Strain |
| --- | --- | --- | --- | --- | --- |
| Pta1 | WP_121826205.1 | 288 | Fpg/Nei family DNA glycosylase | WP_063731166.1 (90%/94%) | *Streptomyces* sp. RTd22 |
| Pta2 | WP_020866309.1 | 931 | peroxidase family protein | WP_413802879.1 (91%/92%) | *Streptomyces iranensis* |
| Pta3 | None | 260 | LacI family DNA-binding transcriptional regulator | WP_201848035.1 (81%/82%) | *Streptomyces endocoffeicus* |
| Pta4 | WP_020866310.1 | 446 | crotonyl-CoA carboxylase/reductase | WP_237514980.1 (97%/99%) | *Streptomyces* sp. PSAA01 |

| | | | | | |
|---|---|---|---|---|---|
| Pta5 | WP_121826204.1 | 469 | NDP-hexose 2,3-dehydratase | WP_211122027.1 (93%/95%) | *Streptomyces yatensis* |
| Pta6 | WP_121826203.1 | 328 | aldo/keto reductase | WP_167505291.1 (98%/98%) | *Streptomyces malaysiensis* |
| Pta7 | WP_020866313.1 | 321 | NAD-dependent epimerase/dehydratase | WP_401641065.1 (96%/96%) | *Streptomyces rhizosphaericus* |
| Pta8 | WP_020866314.1 | 220 | response regulator | WP_413805513.1 (97%/98%) | *Streptomyces lacaronensis* |
| Pta9 | WP_020866315.1 | 420 | sensor histidine kinase | WP_206282303.1 (96%/97%) | *Streptomyces rhizosphaericus* |
| Pta10 | WP_020866316.1 | 245 | ABC transporter permease | WP_256649711.1 (99%/99%) | *Streptomyces rugosispiralis* |
| Pta11 | WP_020866317.1 | 304 | ABC transporter ATP-binding protein | WP_413802870.1 (99%/99%) | *Streptomyces iranensis* |
| Pta12 | WP_020866318.1 | 198 | dTDP-4-dehydrorhamnose 3,5-epimerase | WP_211122030.1 (93%/95%) | *Streptomyces yatensis* |
| Pta13 | WP_202979653.1 | 410 | glycosyltransferase | WP_262702425.1 (97%/97%) | *Streptomyces lycopersici* |
| Pta14 | WP_121825756.1 | 261 | thioesterase | WP_014056960.1 (92%/95%) | *Streptomyces violaceusniger* |
| PtaE | WP_020866321.1 | 2116 | type I PKS | WP_198277221.1 (94%/95%) | *Streptomyces javensis* |
| PtaD | WP_020866322.1 | 3391 | type I PKS | WP_210946417.1 (95%/96%) | *Streptomyces* sp. MK37H |
| PtaC | WP_020866323.1 | 1662 | type I PKS | WP_119992878.1 (92%/93%) | *Streptomyces* sp. 11-1-2 |
| PtaB | WP_020866324.1 | 1668 | type I PKS | WP_209468681.1 (89%/91%) | *Streptomyces iranensis* |
| PtaA | WP_121825755.1 | 4391 | type I PKS | WP_167505281.1 (90%/92%) | *Streptomyces malaysiensis* |
| Pta15 | WP_121825754.1 | 324 | dTDP-glucose 4,6-dehydratase | WP_362446199.1 (88%/93%) | *Streptomyces* sp. NPDC048636 |
| Pta16 | WP_121825753.1 | 290 | glucose-1-phosphate thymidylyltransferase RfbA | WP_044567920.1 (99%/99%) | *Streptomyces iranensis* |
| Pta17 | WP_020866329.1 | 958 | helix-turn-helix transcriptional regulator | WP_382948146.1 (94%/96%) | *Streptomyces* sp. NPDC056669 |
| Pta18 | WP_020866330.1 | 572 | 3-hydroxyacyl-CoA dehydrogenase | WP_176179125.1 (81%/85%) | *Streptomyces* sp. NA02950 |
| Pta19 | WP_020866331.1 | 256 | 3-oxoacyl-ACP synthase III | WP_385151564.1 (89%/92%) | *Streptomyces* sp. NPDC059426 |
| Pta20 | WP_020866332.1 | 481 | lipase maturation factor | WP_432253884.1 (95%/97%) | *Streptomyces* sp. HNM1019 |

#### 5.4. Discovery of products from the meridamycin biosynthetic gene cluster (BGC-43)

Region 43 of *S. rapamycinicus* NRRL 5491 harbors a hybrid PKS-NRPS gene cluster (BGC-43) responsible for biosynthesizing meridamycin[45]. However, neither meridamycin nor its biosynthetic shunt products have been previously characterized in this wild type strain. To capture potential macrolide analogs and ring opened or hydrated shunt derivatives systematically, we executed an interactive human and AI workflow as shown.

##### (1) Human scientist prompt

The researcher submits a combined prompt linking mass defect filtering (MDF) window constraints with structural reasoning instructions for the MetRO Agent.

*“The sample is an extract from Streptomyces rapamycinicus NRRL 5491 in negative ESI mode. The strain harbors a hybrid PKS-NRPS gene cluster producing meridamycin and its macrolide analogs. Through bioinformatic analysis, the mass defect filtering (MDF) window is defined as: [C45H75NO12]-, Even, +[O][0,2], +[CH2][-1,2], +[H2O][-1,1], +[H2][-1,1]. Please use BioMDF to search the dataset for all candidate spectra matching this MDF criteria, deduce the chemical structures for all candidate spectra, and evaluate whether natural products of the polyketide/macrolide class are present.”*

##### (2) MetroScope automated workflow and outputs

Upon receiving the prompt, MetroScope executes the end-to-end analytical workflow autonomously.

- BioMDF Spectral Screening: The Query Agent parses the specified MDF parameter bounds [C45H75NO12]-, Even, +[O][0,2], +[CH2][-1,2], +[H2O][-1,1], +[H2][-1,1] and invokes BioMDF to screen the negative-mode dataset, retrieving 4 candidate ions.
- Deep Structural Reasoning: The Annotation Agent and MetRO Agent perform de novo fragmentation analysis and biochemical re ranking to generate structural candidates (Table S5.6).

##### (3) Manual verification and scientific evaluation

Among the four candidate ions recalled by MetroScope, ion 1 (*m/z* 792.478) was assigned as a lipopeptide benzyl ester representing an unrelated background matrix component. Ion 4 (*m/z* 882.537) was predicted as a rapamycin-type macrolide (32-desmethoxyrapamycin), originating from the separate rapamycin PKS cluster (BGC-37) rather than BGC-43. Ions 2 and 3 (*m/z* 838.532) form a pair of isomeric congeners (**6a** and **6b**). Inspection of their MS/MS revealed diagnostic fragmentation features characteristic of a seco-meridamycin backbone. Their molecular formula ($C_{45}H_{77}NO_{13}$) incorporates an additional H2O unit relative to canonical meridamycin ($C_{45}H_{75}NO_{12}$), which may reflect macrocyclic lactone hydrolysis during fermentation.

Planar structures of **6a** and **6b** were tentatively assigned by MS/MS fragmentation analysis (Figure S5.7), although low abundance prevented isolation of sufficient material for NMR characterization from scale up fermentation extracts. Notably, targeted inspection of the fermentation data detected trace amounts of a metabolite at m/z 820.522 ($[M-H]^{-}$, **6c**) whose MS/MS features matched intact meridamycin. These findings confirm functional expression of the cryptic meridamycin BGC in *S. rapamycinicus* NRRL 5491, showing co-production of trace macrocyclic meridamycin alongside ring opened congeners. Proposed pathways appear in Figure S5.8.

**Table S5.6**. Summary of candidate ions annotated by MetroScope for the meridamycin BGC.

| No | m/z | Formula | Agent deduction | Proposed Structure |
|---|---|---|---|---|
| 1 | 792.4780 | $C_{40}H_{67}N_5O_{11}$ | **[De novo (MetRO Agent)]**<br>Predicted as a lipopeptide benzyl ester (N-hexadecanoyl pentapeptide), displaying a diagnostic 3,5-dihydroxybenzyl ester anion at m/z 139.041 and double dehydration at m/z 756.507. | N/A |
| 2 | 838.532 (**6a**) | $C_{45}H_{77}NO_{13}$ | **[De novo (MetRO Agent)]**<br>Inferred as a ring-opened seco-meridamycin analog, showing a diagnostic pipecolate anion (m/z 128.072), loss of pipecolate ester (129.079 Da), and decarboxylation ladder (m/z 794, 776). | N/A |
| 3 | 838.532 (**6b**) | $C_{45}H_{77}NO_{13}$ | **[De novo (MetRO Agent)]**<br>Inferred as a ring-opened seco-meridamycin polyketide-peptide hybrid bearing an N-acylpipecolate terminus, exhibiting nitrogen-containing losses (155.058 Da and 185.069 Da) and polyol fragmentations. | N/A |
| 4 | 882.537 | $C_{50}H_{77}NO_{12}$ | **[OrthoMS, Rank 1]**<br>Confirmed as 32-desmethoxyrapamycin macrolide, showing macrocyclic ester rupture into complementary southern fragment (m/z 321.209) and northern fragment (m/z 560.323). | 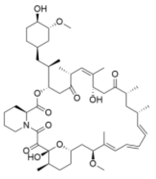 |

**Figure S5.7.** MS/MS structural analysis of meridamycins (**6a-6c**).

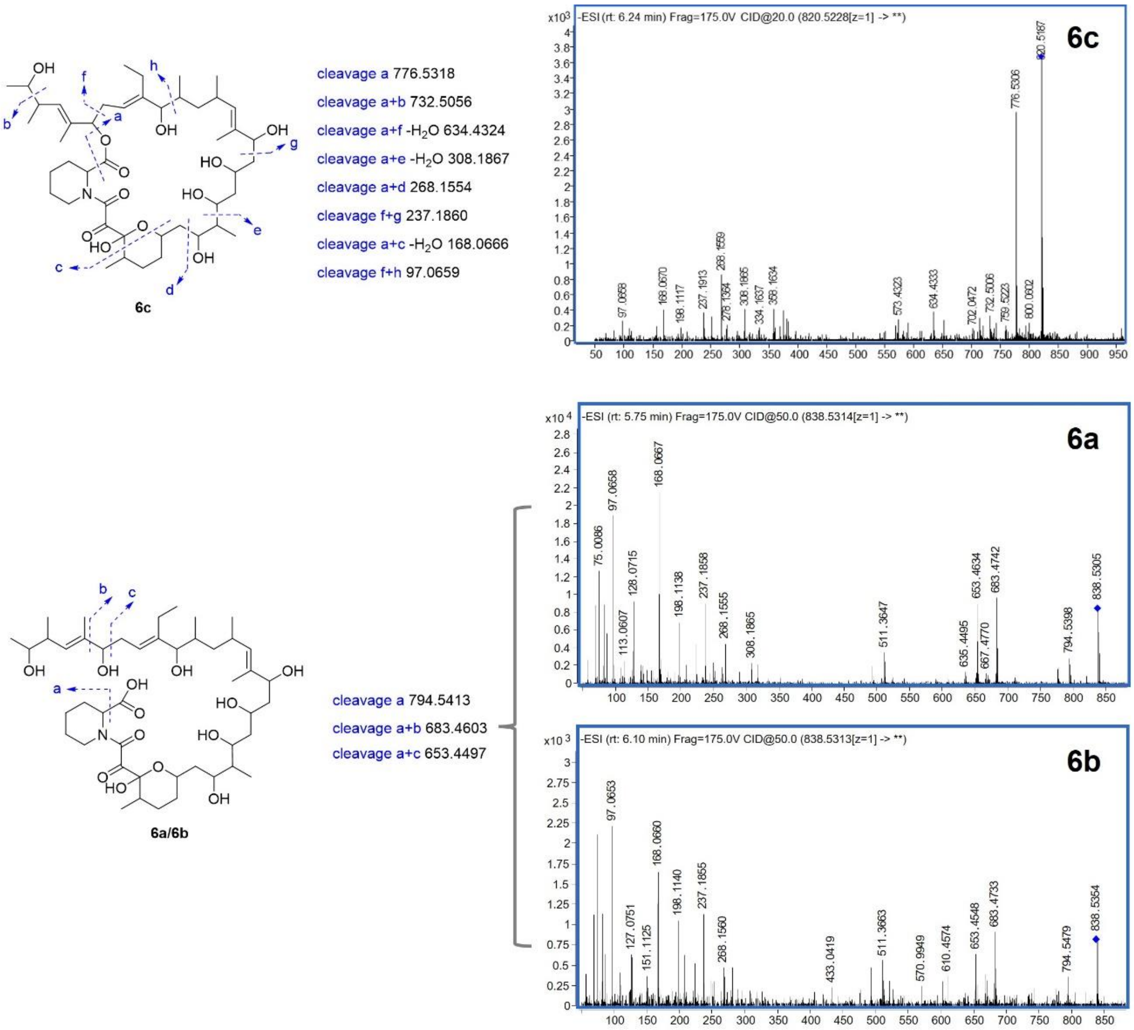

**Figure S5.8**. Genomic organization of the meridamycin BGC (region 43) and proposed biosynthetic pathways for meridamycin derivatives.

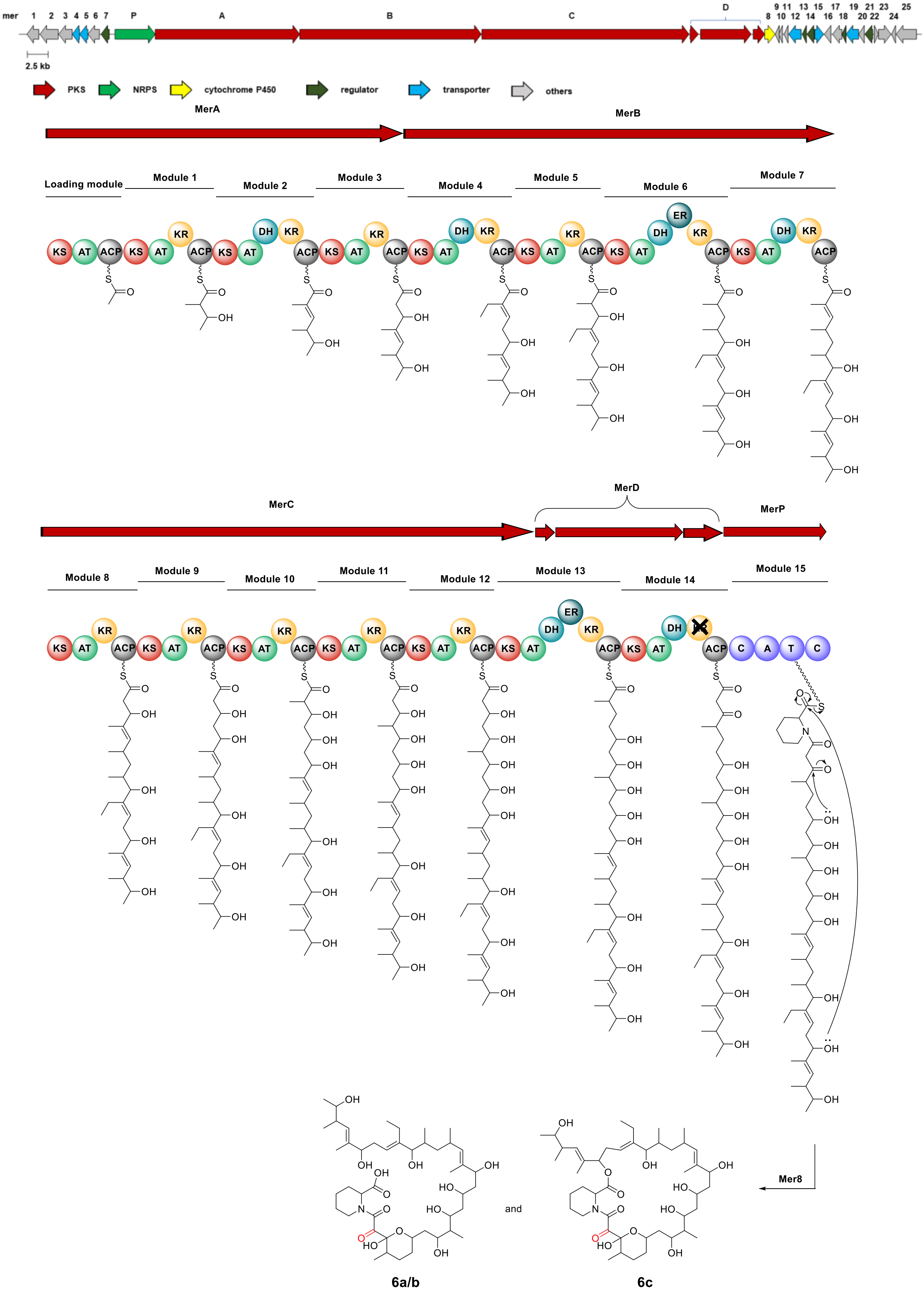

| No. | Accession ID | Size (aa) | Proposed Function | Homologs (identity/positive) | Source Strain |
| --- | --- | --- | --- | --- | --- |
| Mer1 | WP_020873882.1 | 482 | argininosuccinate | WP_185085008.1 | *Nonomuraea* |

| | | | | | |
|---|---|---|---|---|---|
| | | | synthase | (92%/96%) | *muscovyensis* |
| Mer2 | None | 697 | discoidin domain-containing protein | WP_347214792.1 (92%/97%) | *Streptomyces malaysiensis* |
| Mer3 | WP_020873883.1 | 532 | glycoside hydrolase family 13 protein | WP_137976539.1 (92%/97%) | *Streptomyces violaceusniger* |
| Mer4 | WP_020873884.1 | 291 | carbohydrate ABC transporter permease | WP_359213820.1 (92%/96%) | *Streptomyces* sp. NPDC005827 |
| Mer5 | WP_020873885.1 | 318 | carbohydrate ABC transporter permease | WP_079307675.1 (91%/96%) | *Streptomyces* sp. NPDC057280 |
| Mer6 | WP_020873886.1 | 447 | extracellular solute-binding protein | WP_275558769.1 (95%/97%) | *Streptomyces* sp. 5-6(2022) |
| Mer7 | WP_338060251.1 | 332 | LacI family transcriptional regulator | WP_381657942.1 (94%/96%) | *Streptomyces diastatochromogenes* |
| MerP | WP_121826595.1 | 1569 | NRPS | WP_256653136.1 (93%/94%) | *Streptomyces rugosispiralis* |
| MerA | WP_121826594.1 | 5694 | type I PKS | WP_438452743.1 (92%/93%) | *Streptomyces rhizosphaericus* |
| MerB | WP_243146538.1 | 7101 | type I PKS | WP_308404036.1 (94%/95%) | *Streptomyces rhizosphaericus* |
| MerC | None | 8200 | type I PKS | WP_246643289.1 (91%/93%) | *Streptomyces rhizosphaericus* |
| MerD | None | 287 | type I PKS | WP_455567988.1 (87%/89%) | *Streptomyces rhizosphaericus* |
| MerD | None | 1985 | type I PKS | WP_246643289.1 (96%/96%) | *Streptomyces rhizosphaericus* |
| MerD | None | 451 | type I PKS | WP_246643289.1 (90%/92%) | *Streptomyces rhizosphaericus* |
| Mer8 | WP_020873898.1 | 397 | cytochrome P450 | WP_256655496.1 (99%/99%) | *Streptomyces rugosispiralis* |
| Mer9 | WP_020873899.1 | 129 | hypothetical protein | WP_211836277.1 (96%/97%) | *Streptomyces rhizosphaericus* |
| Mer10 | WP_020873900.1 | 100 | hypothetical protein | WP_413811787.1 (68%/68%) | *Streptomyces lacaronensis* |
| Mer11 | WP_020873901.1 | 169 | pyridoxamine 5'-phosphate oxidase | WP_413811788.1 (94%/97%) | *Streptomyces lacaronensis* |
| Mer12 | WP_020873902.1 | 494 | MFS transporter | WP_413811789.1 (96%/97%) | *Streptomyces lacaronensis* |
| Mer13 | WP_020873903.1 | 162 | MarR family winged helix-turn-helix transcriptional regulator | WP_262700181.1 (97%/98%) | *Streptomyces lycopersici* |
| Mer14 | WP_020873904.1 | 284 | LysR family transcriptional regulator | WP_413811791.1 (99%/99%) | *Streptomyces lacaronensis* |
| Mer15 | WP_020873905.1 | 343 | EamA family transporter | WP_262700179.1 (90%/92%) | *Streptomyces lycopersici* |
| Mer16 | WP_020873906.1 | 257 | nucleotidyltransferase domain-containing protein | WP_209468589.1 (96%/96%) | *Streptomyces iranensis* |
| Mer17 | WP_020873907.1 | 368 | SDR family oxidoreductase | WP_244202754.1 (90%/92%) | *Streptomyces rhizosphaericus* |
| Mer18 | WP_121826590.1 | 152 | MerR family transcriptional regulator | WP_385217959.1 (89%/93%) | *Streptomyces* sp. NPDC059455 |
| Mer19 | WP_243146537.1 | 497 | MFS transporter | WP_330816074.1 (95%/96%) | *Streptomyces rhizosphaericus* |
| Mer20 | WP_243146536.1 | 213 | TetR/AcrR family transcriptional regulator | WP_262700176.1 (95%/97%) | *Streptomyces lycopersici* |
| Mer21 | WP_158635003.1 | 297 | LysR family transcriptional regulator | WP_201854900.1 (97%/98%) | *Streptomyces endocoffeicus* |
| Mer22 | WP_020873911.1 | 166 | hypothetical protein | WP_262700174.1 (94%/96%) | *Streptomyces lycopersici* |
| Mer23 | WP_020873912.1 | 504 | FAD-dependent monooxygenase | WP_086881567.1 (93%/95%) | *Streptomyces rhizosphaericus* |
| Mer24 | WP_243146576.1 | 151 | DUF6010 family protein | WP_256655532.1 (94%/95%) | *Streptomyces rugosispiralis* |
| Mer25 | WP_020873914.1 | 799 | beta-L-arabinofuranosidase domain-containing protein | WP_405537073.1 (92%/94%) | *Streptomyces antimycoticus* |

#### 5.5. Discovery of products from the rapalipic acid biosynthetic gene cluster (BGC-35)

Region 35 of *S. rapamycinicus* NRRL 5491 harbors an uncharacterized Type I PKS gene cluster (BGC-35) enriched with cytochrome P450 monooxygenases, whose metabolic products remained unknown. To capture potential polyketide metabolites produced by this cluster, we executed an interactive human and AI mining workflow as shown.

##### (1) Human scientist prompt

The researcher submits a combined prompt linking mass defect filtering (MDF) window bounds for carboxylated polyketides with structural reasoning instructions for the MetRO Agent.

*“The sample is an extract from Streptomyces rapamycinicus NRRL 5491 in negative ESI mode. The strain harbors an uncharacterized Type I PKS cluster with P450 enzymes producing carboxylated polyketides. Through bioinformatic analysis, the mass defect filtering (MDF) window is defined as: [C35H62O5], Odd, +[H2O]*[-1,0], +[O]*[0,8], +[H2]*[-4,2]. Please filter the dataset for candidate spectra matching these MDF features, deduce the chemical structures for all candidate spectra, and evaluate whether natural products of the polyketide class are present.”*

##### (2) MetroScope automated workflow and outputs

Upon receiving the prompt, MetroScope executes the end to end analytical pipeline autonomously.

- BioMDF spectral screening: The Query Agent parses the MDF parameter bounds [C35H62O5], Odd, +[H2O]*[-1,0], +[O]*[0,8], and +[H2]*[-4,2], then invokes BioMDF to screen the negative mode dataset, retrieving 17 candidate ions matching the targeted window.
- Deep structural reasoning: The Annotation Agent and MetRO Agent coordinate multi tool candidate pools and perform de novo fragmentation reasoning to generate structural candidates (Table S5.7).

##### (3) Experimental verification and scientific evaluation

Among the 17 candidate ions recalled by MetroScope, ions 1, 3 to 5, and 7 were predicted as peptides or hydroxamate siderophores such as desferrioxamine derivatives, representing nitrogenous non-polyketide background metabolites. In addition, ion 2 was identified as a polyether metabolite whose $CO_2$ losses likely originate from ester linkages along the backbone. Ion 10 was identified as a phosphatidic acid. The remaining 10 candidate ions (**7a** to **7j**) were all inferred to belong to a linear polyketide family, as their molecular formulas exhibit consistent congeneric characteristics. These polyketide candidates were predicted to carry varying numbers of carboxyl groups, with compound **7b** predicted to contain up to four carboxyl groups (Table S5.7).

To establish their chemical structures unambiguously, we performed MS-guided scale up purification and obtained pure compounds **7a** (*m/z* 651.375) and **7b** (m/z 667.370). 1D and 2D NMR analyses confirmed their planar structures as an unprecedented class of linear polyketides, which we named rapalipic acids A and B (Tables S5.8 and S5.9).

These rapalipic acid scaffolds contain up to five carboxylic acid groups, representing extensively carboxylated polyketides. Bioinformatic analysis of region 35 revealed abundant enoylreductase (ER) domains within the PKS modules, matching the high degree of carbon chain saturation observed in rapalipic acids (Figure S5.10). Moreover, sequence alignments indicate that the P450 monooxygenases encoded in this cluster, such as Rla10, Rla14, and Rla17, show functional versatility in catalyzing sequential oxidation of up to four methyl groups into carboxylic acids. Proposed biosynthetic pathways for rapalipic acids appear in Figure S5.10.

**Table S5.7**. Summary of candidate ions annotated by MetroScope for the rapalipic acid BGC.

| No | m/z | Formula | Agent deduction | Proposed Structure |
|---|---|---|---|---|
| 1 | 583.346 | $C_{27}H_{48}N_6O_8$ | **[OrthoMS Rank 1/MetGenX Rank 1]** Identified as dehydroxynocardamine (macrocyclic bis-hydroxamate siderophore), yielding a base peak fragment at m/z 98.026. | 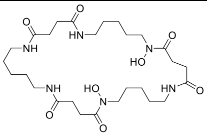 |
| 2 | 583.349 | $C_{31}H_{52}O_{10}$ | **[OrthoMS, Rank 1]** Deduced as a linear tri-THF polyether polyketide with propanoate ester linkers, showing sequential CO2 losses characteristic of the polyether carboxylate backbone. | 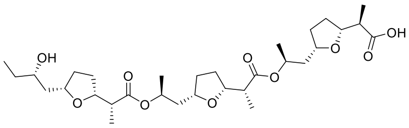 |
| 3 | 599.341 | $C_{27}H_{48}N_6O_9$ | **[MetGenX, Rank 1]** Identified as desferrioxamine E (macrocyclic trihydroxamate siderophore), producing the diagnostic C9H16N2O3- fragment at m/z 199.109. | 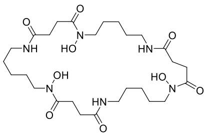 |
| 4 | 599.341 | $C_{27}H_{48}N_6O_9$ | **[MetGenX, Rank 1]** Identified as desferrioxamine E (macrocyclic trihydroxamate siderophore isomer/scan), exhibiting characteristic cleavage of the succinyl-N-hydroxycadaverine units. | 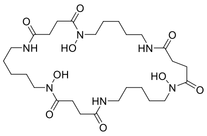 |
| 5 | 615.336 | $C_{27}H_{48}N_6O_{10}$ | **[OrthoMS, Rank 1]** Identified as tetrahydroxy nocardamine/desferrioxamine E derivative (macrocyclic trihydroxamate siderophore), displaying succinyl-N-hydroxycadaverine fragmentations. | 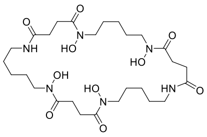 |
| 6 | 615.390 (**7g**) | $C_{36}H_{56}O_8$ | **[De novo (MetRO Agent)]** Predicted as a carboxylated Type I polyketide with an unsaturated hydroxy-acid chain and 3,5-dihydroxybenzyl alcohol ether head, yielding an intense m/z 139.043 fragment. | 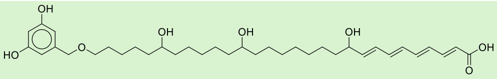 |
| 7 | 617.351 | $C_{27}H_{50}N_6O_{10}$ | **[OrthoMS, Rank 1]** Deduced as a linear trihydroxamate siderophore derivative, producing characteristic N-hydroxycadaverine/succinyl fragments. | 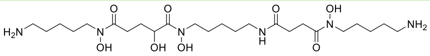 |
| 8 | 619.442 (**7f**) | $C_{33}H_{64}O_{10}$ | **[MetGenX, Rank 1]** Saturated acyclic beta-acetoxy polyhydroxy fatty acid with one terminal carboxyl and six additional free hydroxyl groups; the two DBE arise from the terminal carboxyl carbonyl and the acetyl ester carbonyl. | 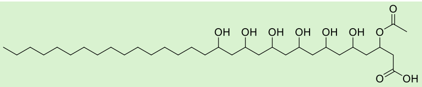 |
| 9 | 637.396 (**7e**) | $C_{35}H_{58}O_{10}$ | **[De novo (MetRO Agent)]** Inferred as a linear polycarboxylated polyketide acid, showing prominent decarboxylation (m/z 593.393) and consecutive water losses. | 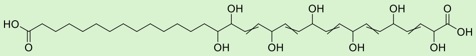 |
| 10 | 645.450 | $C_{35}H_{67}O_8P$ | **[De novo (MetRO Agent)]** Predicted as 1,2-diacyl-sn-glycero-3-phosphate (phosphatidic acid, PA) with one C16:0 and one C16:1 fatty acyl chain. The observed carboxylates and neutral losses specifically indicate the exact composition PA 16:0/16:1. | 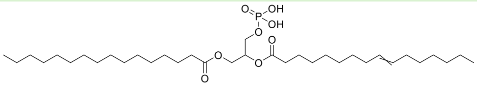 |
| 11 | 651.375 (**7a**) | $C_{35}H_{56}O_{11}$ | **[De novo (MetRO Agent)]** Assigned as a highly oxidized polycarboxylated polyketide acid, exhibiting a characteristic 4CO2 loss cascade (m/z 607, 563, 519, 475) confirming multiple carboxyl groups. | 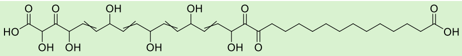 |
| 12 | 653.354 (**7d**) | $C_{34}H_{54}O_{12}$ | **[De novo (MetRO Agent)]** Predicted as a linear polyhydroxylated polyunsaturated polyketide acid | 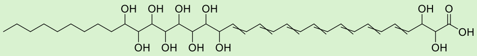 |

| | | | | |
|---|---|---|---|---|
| | | | (rapalipic acid congener), displaying terminal CO2 loss and a P450-hydroxylation water-loss ladder. | |
| 13 | 667.369 (**7c**) | $C_{35}H_{56}O_{12}$ | **[De novo (MetRO Agent)]** Deduced as an acyclic polycarboxylated polyketide with three carboxyl groups and five conjugated double bonds, showing sequential 3CO2 and H2O losses. | 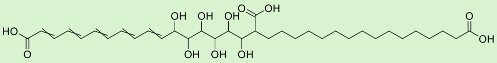 |
| 14 | 667.370 (**7b**) | $C_{35}H_{56}O_{12}$ | **[De novo (MetRO Agent)]** Assigned as an acyclic polycarboxylated polyol polyketide isomer, characterized by a 4CO2/H2O loss ladder confirming four carboxylic acid groups. | 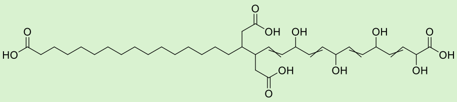 |
| 15 | 673.357 (**7h**) | $C_{37}H_{54}O_{11}$ | **[De novo (MetRO Agent)]** Predicted as a carboxylated polyketide/phenolic glycoside with a palmitoyl ester, showing α,β-unsaturated CO2 loss (m/z 629.368) and a palmitate fragment at m/z 255.234. | 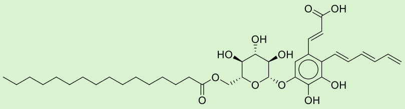 |
| 16 | 681.422 (**7i**) | $C_{37}H_{62}O_{11}$ | **[De novo (MetRO Agent)]** Inferred as an acyclic polyketide with a terminal carboxylic acid and six ketone carbonyls, showing HCOOH loss (m/z 635.418) and polyketide C-C cleavage fragments (m/z 535, 465). | 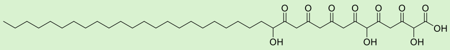 |
| 17 | 685.395 (**7j**) | $C_{39}H_{58}O_{10}$ | **[De novo (MetRO Agent)]** Deduced as a fumarate monoester of a C35 polyol-polyene, releasing the diagnostic fumarate anion (m/z 115.006) and showing neutral loss of fumaric acid (116.011 Da). | 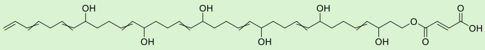 |

**Table S5.8.** The $^1H$ and $^{13}C$ NMR data of rapalipic acid A (**7a**) in MeOH-$d_4$.

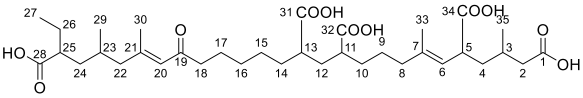

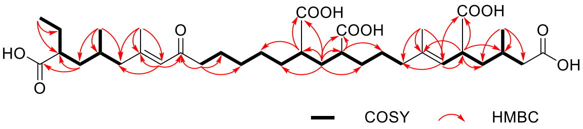

| No | $\delta_H$ ($J$ in Hz) | $\delta_C$ | $^1H$-$^1H$ COSY | HMBC |
| --- | --- | --- | --- | --- |
| 1 | | 176.6, C | | |
| 2 | 2.07 (m) | 42.4, $CH_2$ | 3 | |
| | 2.31 (dd, 14.8, 5.1) | | | |
| 3 | 1.94 (m) | 29.5, CH | 2, 4, 35 | |
| 4 | 1.37 (m) | 41.0, $CH_2$ | 3, 5 | |
| | 1.78 (m) | | | |
| 5 | 3.34 (m) | 44.0, CH | 4, 6 | 3, 4, 7, 34 |
| 6 | 5.13 (d, 9.4) | 124.7, CH | 5 | 5, 8, 34 |
| 7 | | 139.0, C | | |
| 8 | 2.05 (m) | 40.3, $CH_2$ | 9 | |
| 9 | 1.44 (m) | 26.3, $CH_2$ | 8, 10 | |
| 10 | 1.53 (overlap) | 32.5, $CH_2$ | 9, 11 | |
| 11 | 2.37 (overlap) | 44.5, CH | 10, 12 | 9, 13, 32 |
| 12 | 1.57 (m) | 35.8, $CH_2$ | 11, 13 | 10, 11, 13, 14, 31, 32 |
| | 1.92 (m) | | | |
| 13 | 2.37 (overlap) | 44.6, CH | 12, 14 | 15, 31 |
| 14 | 1.53 (overlap) | 33.0, $CH_2$ | 13, 15 | |
| 15 | 1.33 (m) | 28.2, $CH_2$ | 14, 16 | |
| 16 | 1.32 (m) | 30.2, $CH_2$ | 15, 17 | |
| 17 | 1.58 (m) | 25.4, $CH_2$ | 16, 18 | |
| 18 | 2.45 (t, 7.3) | 45.1, $CH_2$ | 17 | 16, 17, 19 |
| 19 | | 203.8, C=O | | |
| 20 | 6.15 (s) | 125.7, CH | | 19, 21, 22, 30 |
| 21 | | 158.9, C | | |
| 22 | 2.04 (m) | 50.5, $CH_2$ | | |
| | 2.10 (m) | | | |
| 23 | 1.76 (m) | 30.4, CH | 22, 24, 29 | |
| 24 | 1.16 (ddd, 13.9, 9.8, 4.2) | 40.4, $CH_2$ | 23, 25 | 25, 28, 29 |
| | 1.66 (m) | | | |
| 25 | 2.37 (overlap) | 46.6, CH | 24, 26 | |
| 26 | 1.49 (m) | 27.6, $CH_2$ | 25, 27 | |
| | 1.60 (m) | | | |
| 27 | 0.94 (t, 7.4) | 12.2, $CH_3$ | 26 | 25, 26 |
| 28 | | 180.0, COOH | | |
| 29 | 0.92 (d, 6.1) | 19.6, $CH_3$ | | 22, 23, 24 |
| 30 | 2.07 (s) | 19.3, $CH_3$ | | 20, 21, 22 |
| 31 | | 179.5, COOH | | |
| 32 | | 179.5, COOH | | |
| 33 | 1.69 (s) | 16.4, $CH_3$ | | 6, 7, 8 |
| 34 | | 178.4, COOH | | |
| 35 | 1.01 (d, 6.6) | 20.1, $CH_3$ | | 2, 3, 4 |

**Table S5.9.** The $^{1}H$ and $^{13}C$ NMR data of rapalipic acid B (**7b**) in MeOH-$d_4$.

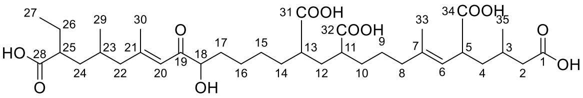

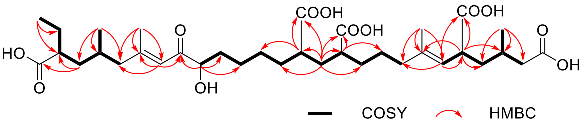

| No | $\delta_H$ ($J$ in Hz) | $\delta_C$ | $^{1}H$-$^{1}H$ COSY | HMBC |
|---|---|---|---|---|
| 1 | | 176.6, C | | |
| 2 | 2.06 (m) | 42.4, $CH_2$ | 3 | |
| | 2.31 (dd, 14.7, 5.1) | | | |
| 3 | 1.93 (m) | 29.5, CH | 2, 4, 35 | |
| 4 | 1.36 (m) | 41.0, $CH_2$ | 3, 5 | |
| | 1.77 (m) | | | |
| 5 | 3.33 (m) | 44.0, CH | 4, 6 | 3, 4, 7, 34 |
| 6 | 5.13 (d, 9.5) | 124.7, CH | 5 | 5, 8, 34 |
| 7 | | 139.0, C | | |
| 8 | 2.04 (m) | 40.4, $CH_2$ | 9 | |
| 9 | 1.43 (m) | 26.3, $CH_2$ | 8, 10 | |
| 10 | 1.51 (overlap) | 32.5, $CH_2$ | 9, 11 | |
| 11 | 2.37 (overlap) | 44.5, CH | 10, 12 | 9, 13, 32 |
| 12 | 1.56 (m) | 35.8, $CH_2$ | 11, 13 | 10, 11, 13, 14, 31, 32 |
| | 1.90 (m) | | | |
| 13 | 2.37 (overlap) | 44.6, CH | 12, 14 | 15, 31 |
| 14 | 1.55 (overlap) | 33.0, $CH_2$ | 13, 15 | |
| 15 | 1.33 (m) | 28.2, $CH_2$ | 14, 16 | |
| 16 | 1.32 (m) | 26.0, $CH_2$ | 15, 17 | |
| 17 | 1.53 (m) | 34.7, $CH_2$ | 16, 18 | |
| | 1.72 (m) | | | |
| 18 | 4.11 (dd, 7.7, 4.1) | 78.0, CH | 17 | 16, 17, 19 |
| 19 | | 203.5, C=O | | |
| 20 | 6.28 (s) | 121.8, CH | | 19, 21, 22, 30 |
| 21 | | 161.6, C | | |
| 22 | 2.08 (m) | 50.7, $CH_2$ | | |
| | 2.14 (m) | | | |
| 23 | 1.77 (m) | 30.4, CH | 22, 24, 29 | |
| 24 | 1.16 (m) | 40.3, $CH_2$ | 23, 25 | 25, 28, 29 |
| | 1.65 (m) | | | |
| 25 | 2.37 (overlap) | 46.6, CH | 24, 26 | |
| 26 | 1.49 (m) | 27.6, $CH_2$ | 25, 27 | |
| | 1.59 (m) | | | |
| 27 | 0.93 (t, 7.4) | 12.2, $CH_3$ | 26 | 25, 26 |
| 28 | | 180.0, COOH | | |
| 29 | 0.93 (d, 6.1) | 19.7, $CH_3$ | | 22, 23, 24 |
| 30 | 2.11 (s) | 19.7, $CH_3$ | | 20, 21, 22 |
| 31 | | 179.5, COOH | | |
| 32 | | 179.5, COOH | | |
| 33 | 1.68 (s) | 16.4, $CH_3$ | | 6, 7, 8 |
| 34 | | 178.5, COOH | | |
| 35 | 1.01 (d, 6.6) | 20.2, $CH_3$ | | 2, 3, 4 |

**Figure S5.9**. MS/MS fragmentation analysis and structural deduction of the polycarboxylated linear polyketides (**7a** and **7b**).

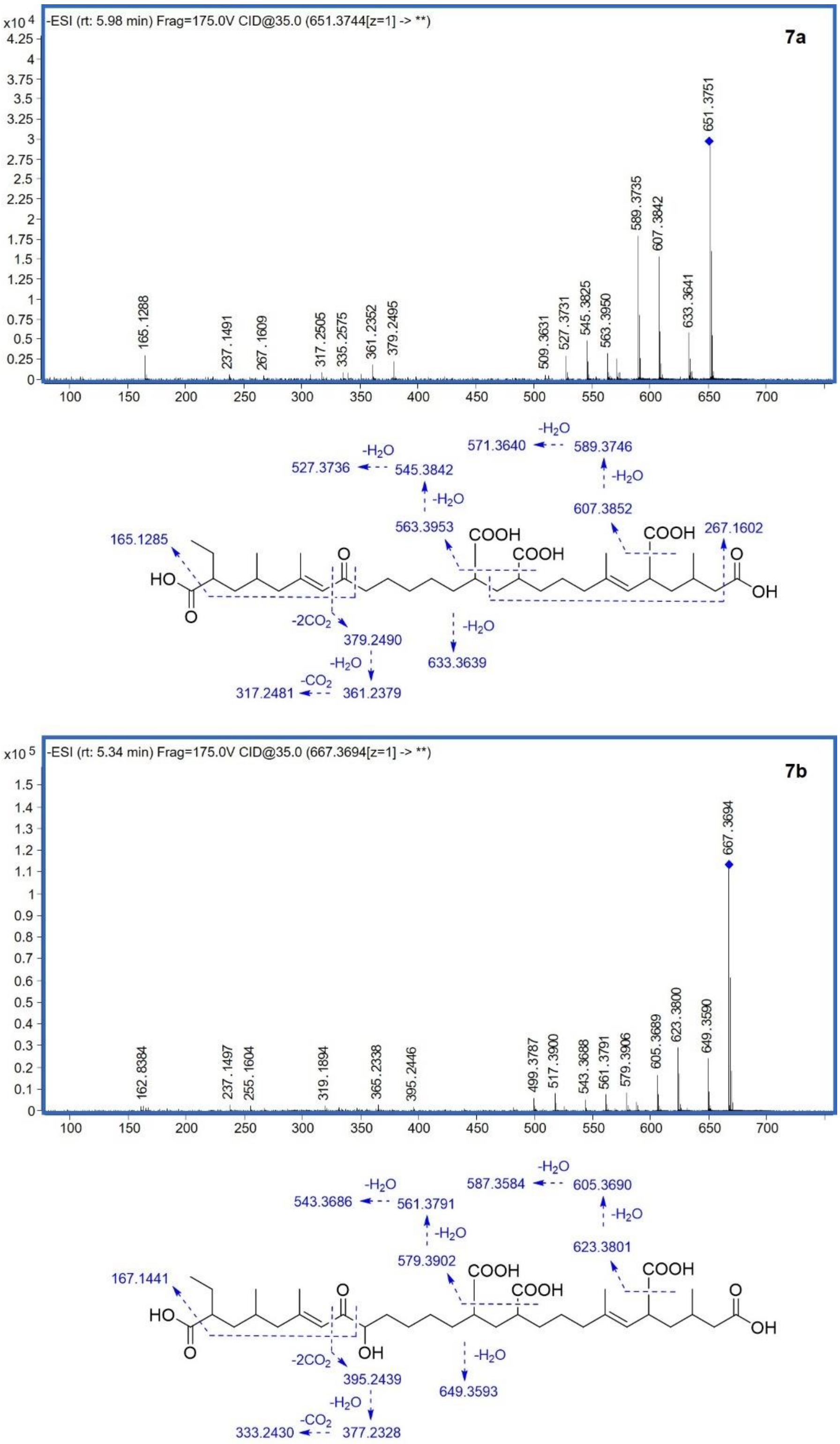

**Figure S5.10.** Genomic organization and proposed biosynthesis of the rapalipic acid BGC (region 35).

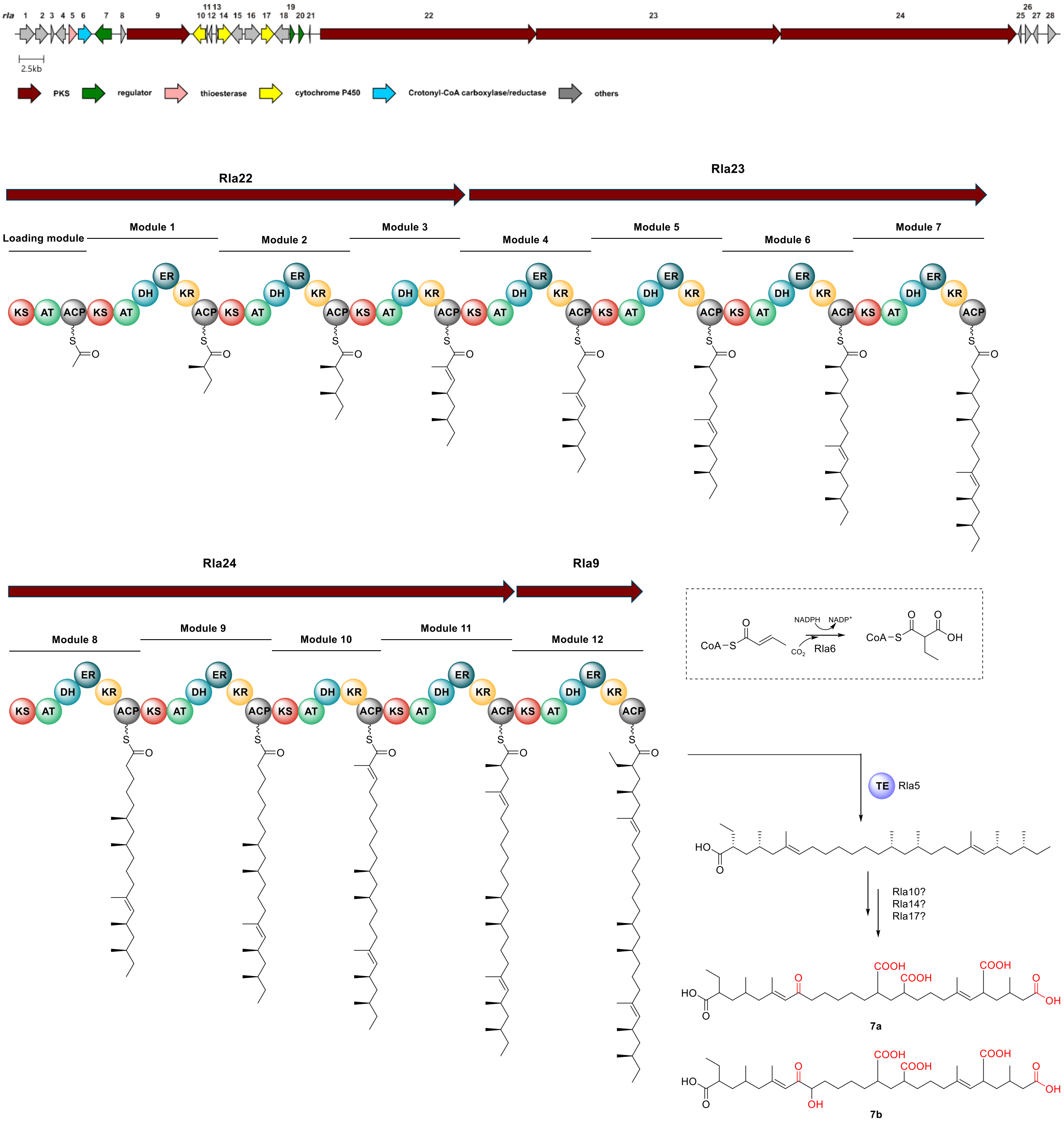

| No. | Accession ID | Size (aa) | Proposed Function | Homologs (identity/positive) | Source Strain |
| --- | --- | --- | --- | --- | --- |
| Rla1 | WP_020872752.1 | 473 | endo-1,4-beta-xylanase | WP_413100015.1 (99%/99%) | *Streptomyces* sp. Inha503 |
| Rla2 | WP_274596665.1 | 411 | NAD(P)-binding protein | WP_414084272.1 (93%/94%) | *Streptomyces asiaticus* |
| Rla3 | WP_158634853.1 | 98 | NADP-dependent oxidoreductase | WP_361471761.1 (89%/92%) | *Streptomyces* sp. NPDC019937 |
| Rla4 | WP_020872755.1 | 328 | integrase core domain-containing protein | WP_413802025.1 (81%/83%) | *Streptomyces iranensis* |
| Rla5 | WP_020872756.1 | 261 | thioesterase | WP_385223203.1 (99%/99%) | *Streptomyces* sp. NPDC059455 |
| Rla6 | WP_243146244.1 | 450 | crotonyl-CoA carboxylase/reductase | WP_037954940.1 (99%/100%) | *Streptomyces* sp. PRh5 |
| Rla7 | WP_158634852.1 | 557 | BTAD domain-containing putative transcriptional regulator | WP_385221366.1 (99%/99%) | *Streptomyces* sp. NPDC059455 |
| Rla8 | WP_148717753.1 | 148 | KR domain-containing | WP_385221369.1 | *Streptomyces* sp. |

| | | | | | |
|---|---|---|---|---|---|
| | | | protein | (95%/96%) | NPDC059455 |
| Rla9 | WP_020872759.1 | 2120 | type I PKS | WP_037954878.1 (98%/98%) | *Streptomyces* sp. PRh5 |
| Rla10 | WP_020872760.1 | 423 | cytochrome P450 | WP_413100006.1 (99%/99%) | *Streptomyces* sp. Inha503 |
| Rla11 | WP_020872761.1 | 66 | ferredoxin | WP_037954879.1 (98%/98%) | *Streptomyces* sp. PRh5 |
| Rla12 | WP_020872762.1 | 102 | hypothetical protein | WP_037954880.1 (96%/97%) | *Streptomyces* sp. PRh5 |
| Rla13 | WP_020872761.1 | 66 | ferredoxin | WP_037954879.1 (98%/98%) | *Streptomyces* sp. PRh5 |
| Rla14 | WP_020872763.1 | 435 | cytochrome P450 | WP_078559313.1 (99%/99%) | *Streptomyces* sp. PRh5 |
| Rla15 | WP_020872764.1 | 371 | uroporphyrinogen decarboxylase | WP_385223321.1 (99%/99%) | *Streptomyces* sp. NPDC059455 |
| Rla16 | WP_121824999.1 | 499 | aldehyde dehydrogenase | WP_037954946.1 (99%/99%) | *Streptomyces* sp. PRh5 |
| Rla17 | WP_020872766.1 | 430 | cytochrome P450 | WP_385222928.1 (99%/99%) | *Streptomyces* sp. NPDC059455 |
| Rla18 | WP_020872767.1 | 492 | FUSC family protein | WP_385222934.1 (99%/98%) | *Streptomyces* sp. NPDC059455 |
| Rla19 | WP_020872768.1 | 151 | MarR family winged helix-turn-helix transcriptional regulator | WP_037954886.1 (99%/98%) | *Streptomyces* sp. PRh5 |
| Rla20 | None | 170 | AfsR/SARP family transcriptional regulator | WP_198548974.1 (99%/99%) | Streptomyces sp. PRh5 |
| Rla21 | None | 35 | thioesterase | WP_066998070.1 (97%/97%) | *Streptomyces cellostaticus* |
| Rla22 | WP_121823945.1 | 7322 | type I PKS | WP_145910645.1 (87%/90%) | *Kitasatospora viridis* |
| Rla23 | WP_254807145.1 | 8291 | type I PKS | WP_413099998.1 (94%/96%) | *Streptomyces sp.* Inha503 |
| Rla24 | WP_420834391.1 | 7972 | type I PKS | WP_246214145.1 (86%/90%) | *Kitasatospora viridis* |
| Rla25 | None | 76 | transposase | WP_358740991.1 (76%/84%) | *Streptomyces mirabilis* |
| Rla26 | WP_121824997.1 | 201 | lytic polysaccharide monooxygenase | WP_382012381.1 (99%/99%) | *Streptomyces antimycoticus* |
| Rla27 | None | 149 | integrase | WP_137963770.1 (90%/93%) | *Streptomyces antimycoticus* |
| Rla28 | WP_167525821.1 | 266 | IS5 family transposase | WP_286092922.1 (97%/98%) | *Streptomyces antimycoticus* |

### 6. Supplementary NMR data

#### 6.1. NMR spectra of product 1

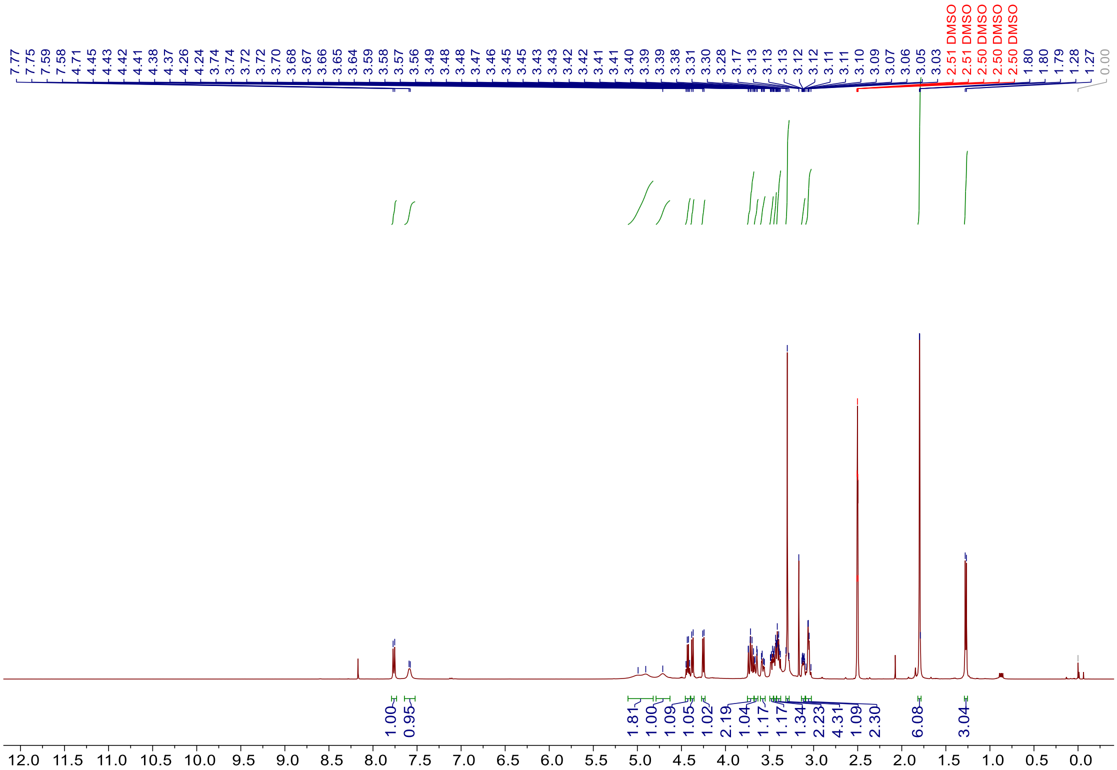

**Figure S6.1.** $^{1}H$ NMR spectrum (500 MHz, DMSO-$d_6$) of product **1**.

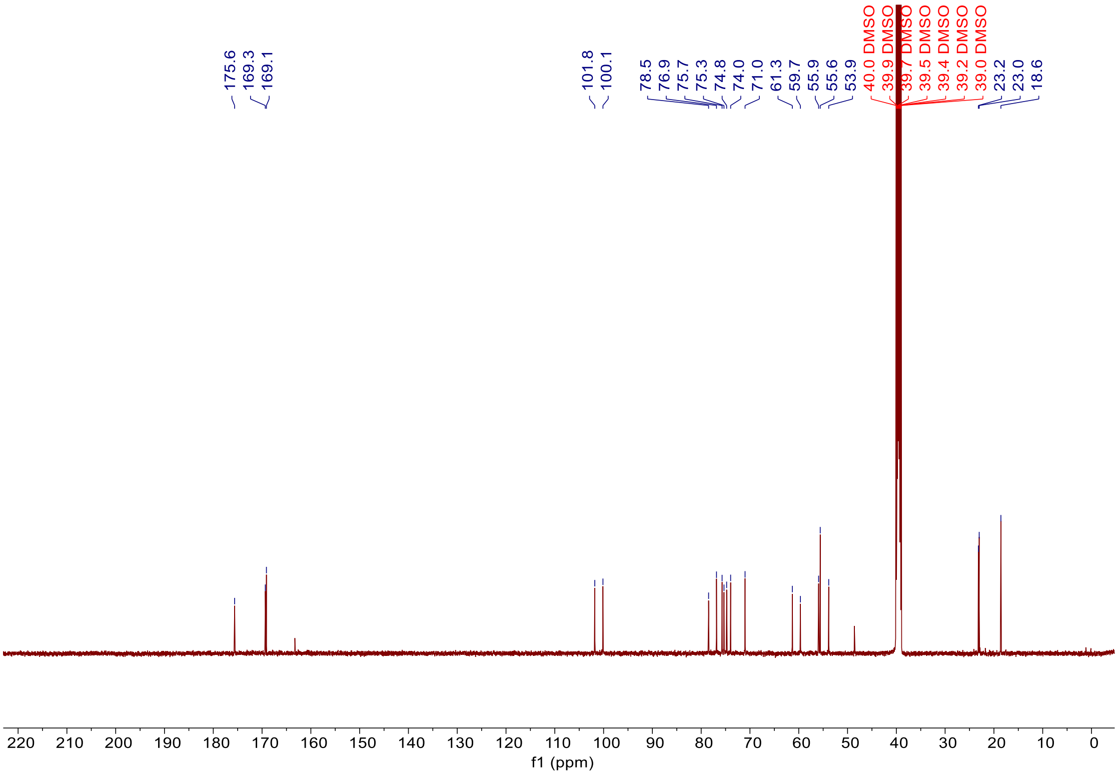

**Figure S6.2.** $^{13}C$ NMR spectrum (126 MHz, DMSO-$d_6$) of product **1**.

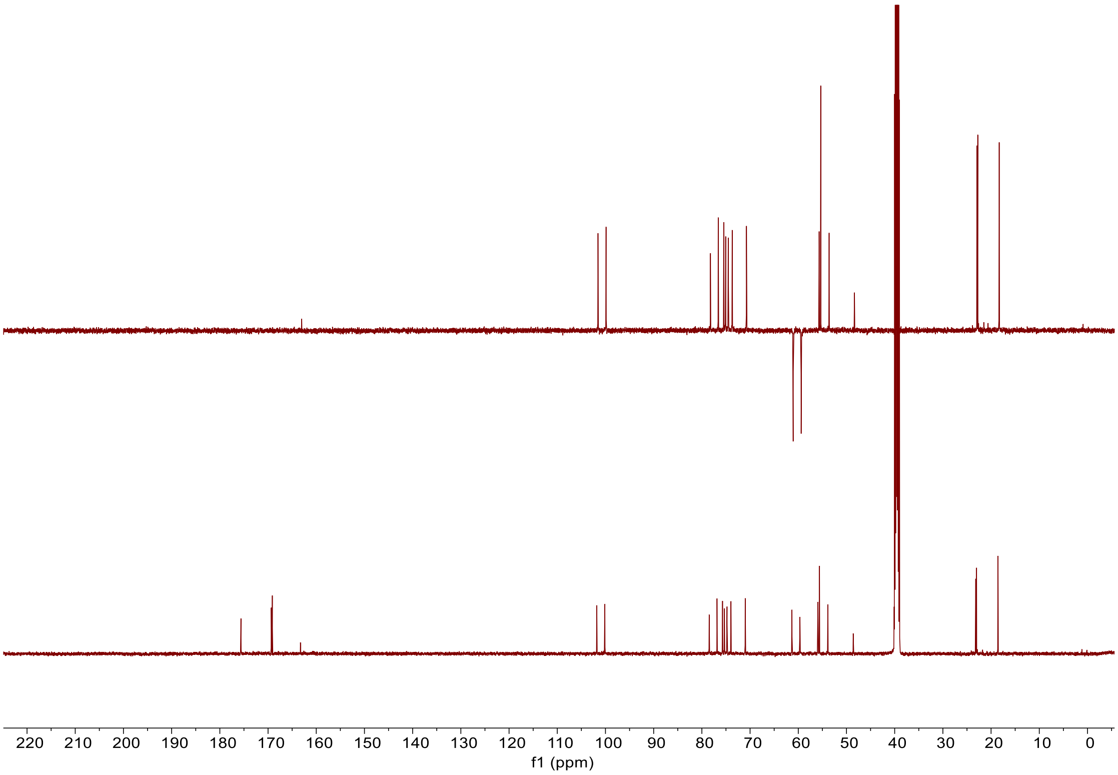

**Figure S6.3.** DEPT135 spectrum (126 MHz, DMSO-$d_6$) of product **1**.

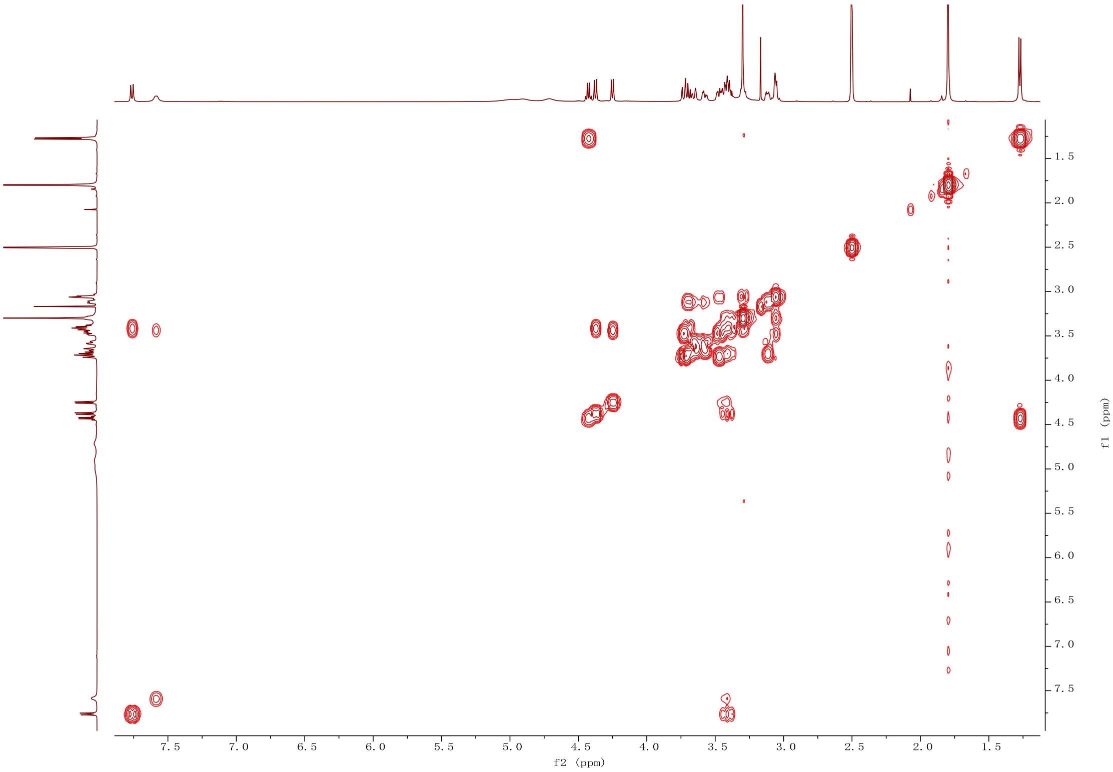

**Figure S6.4.** $^1H$,$^1H$-COSY spectrum (500 MHz, DMSO-$d_6$) of product **1**.

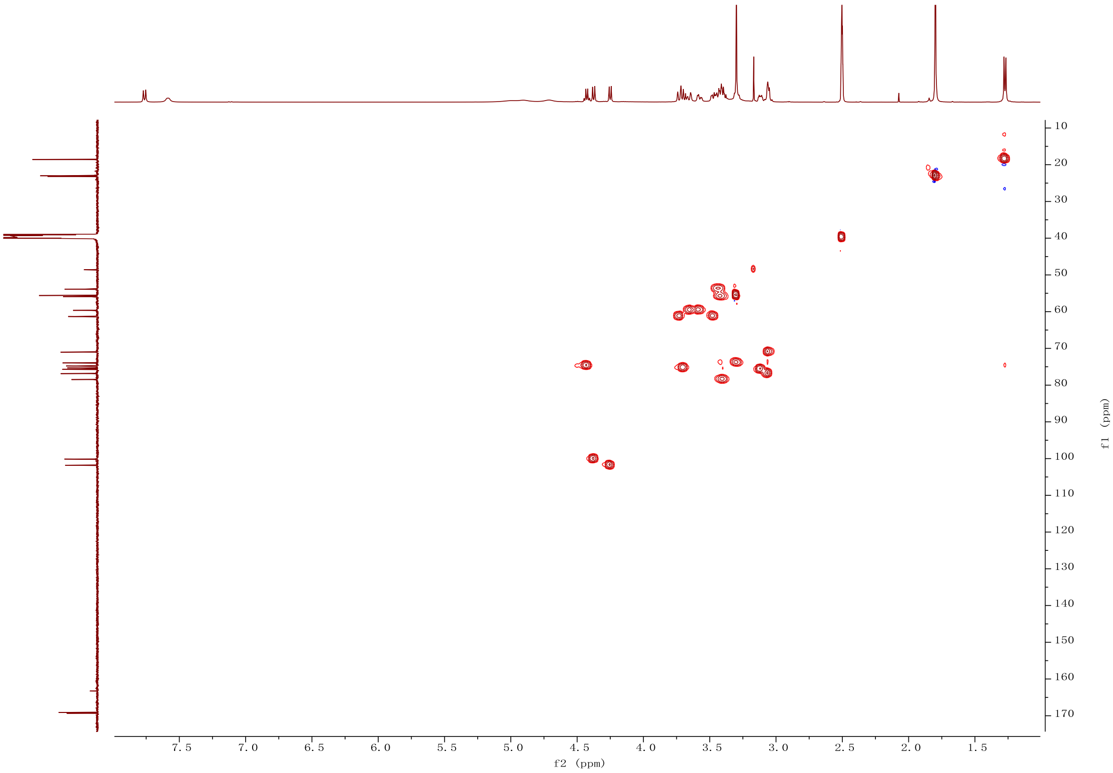

**Figure S6.5.** HSQC spectrum (500 MHz, DMSO-$d_6$) of product **1**.

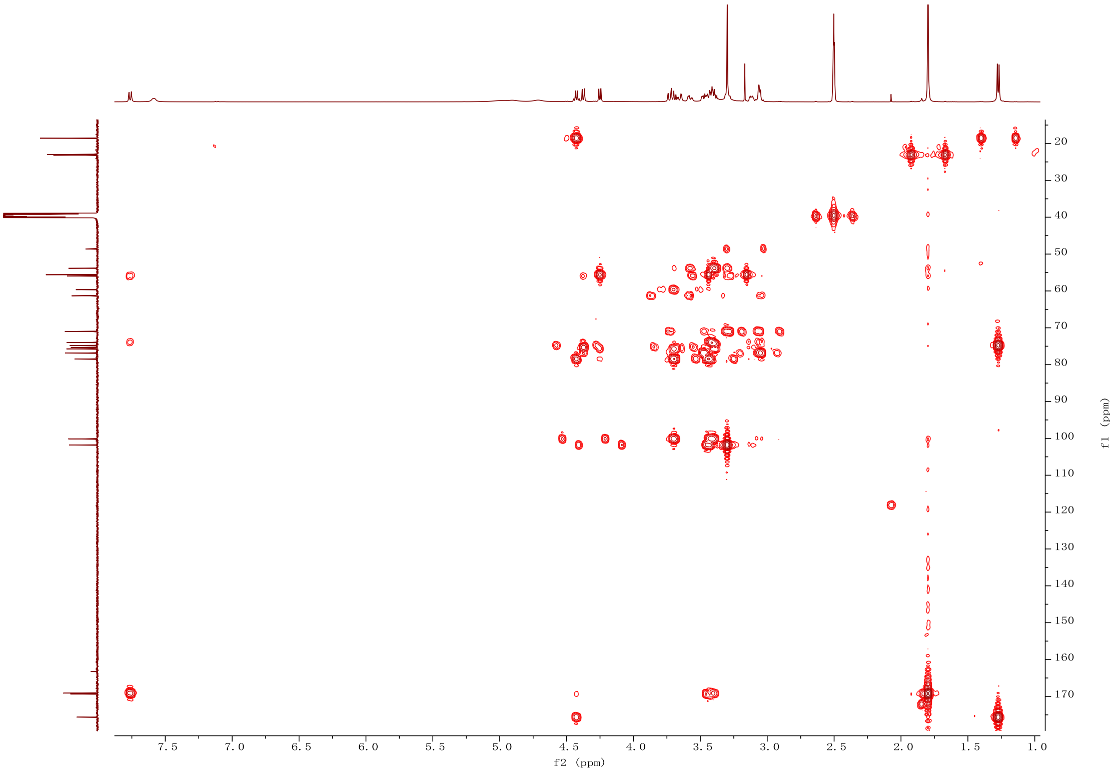

**Figure S6.6.** HMBC spectrum (500 MHz, DMSO-$d_6$) of product **1**.

#### 6.2. NMR spectra of products 2b,2d-2f

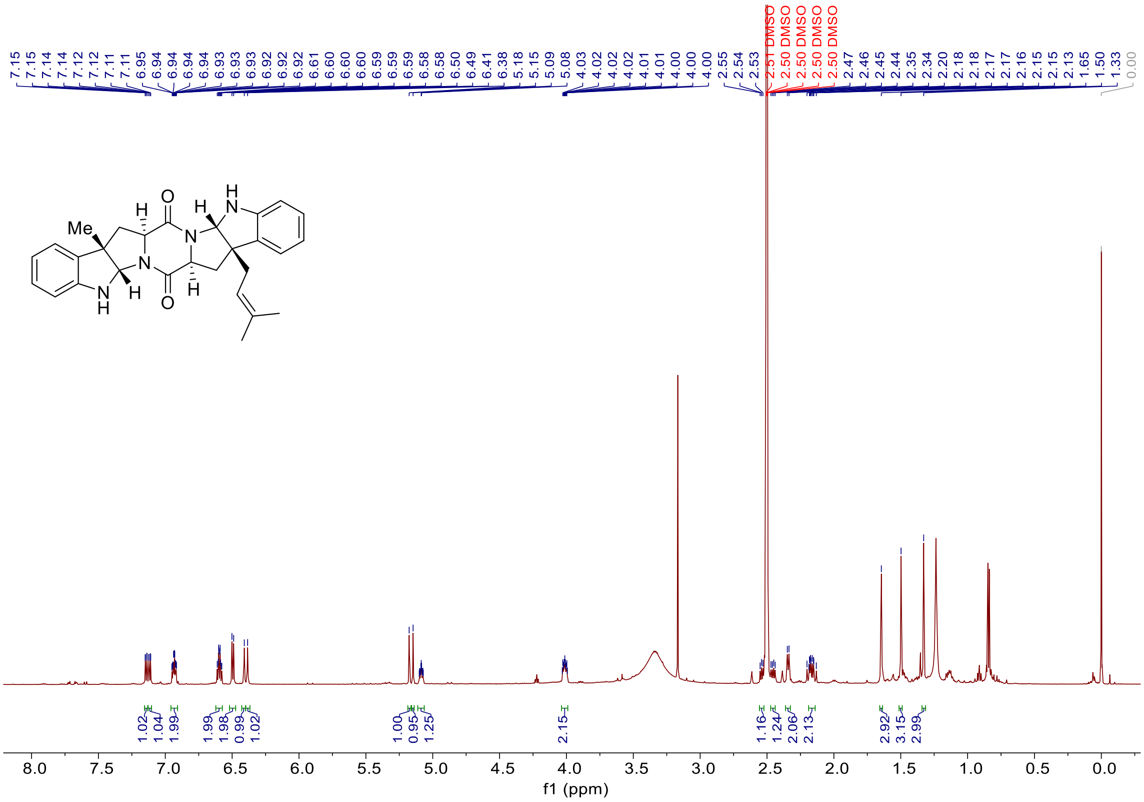

**Figure S6.7.** $^{1}H$ NMR spectrum (600 MHz, DMSO-$d_6$) of product **2b**.

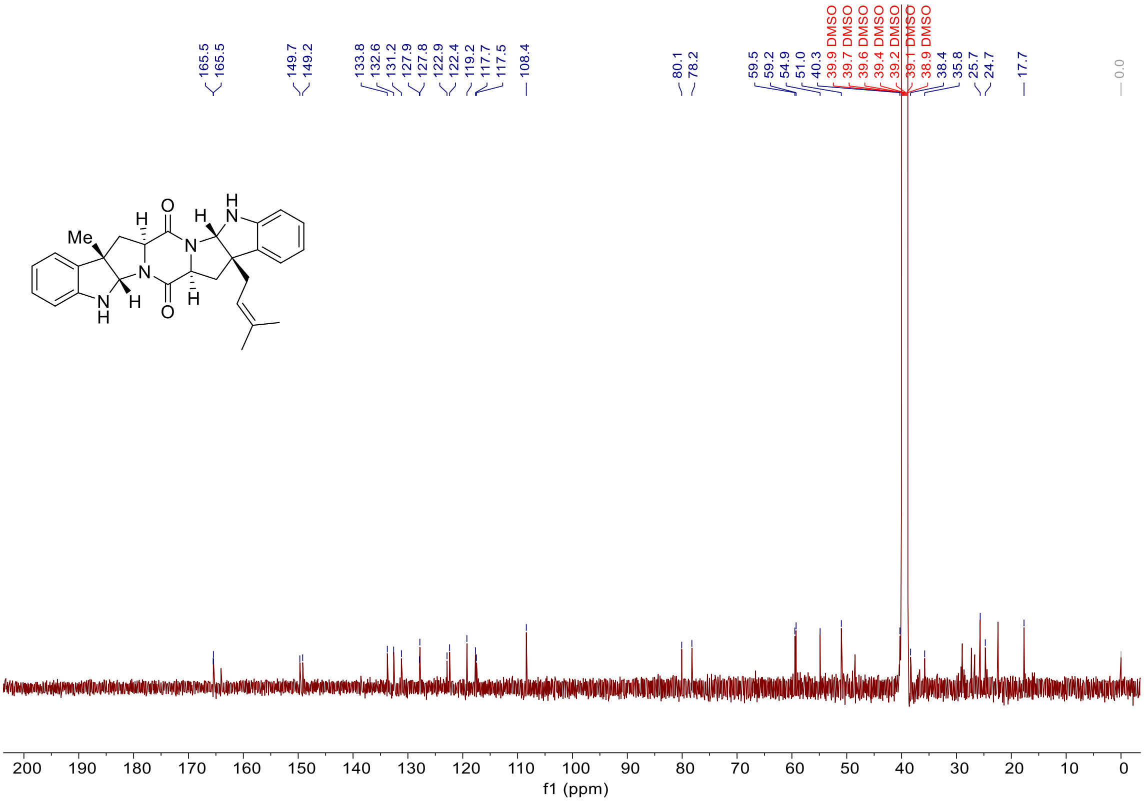

**Figure S6.8.** $^{13}C$ NMR spectrum (125 MHz, DMSO-$d_6$) of product **2b**.

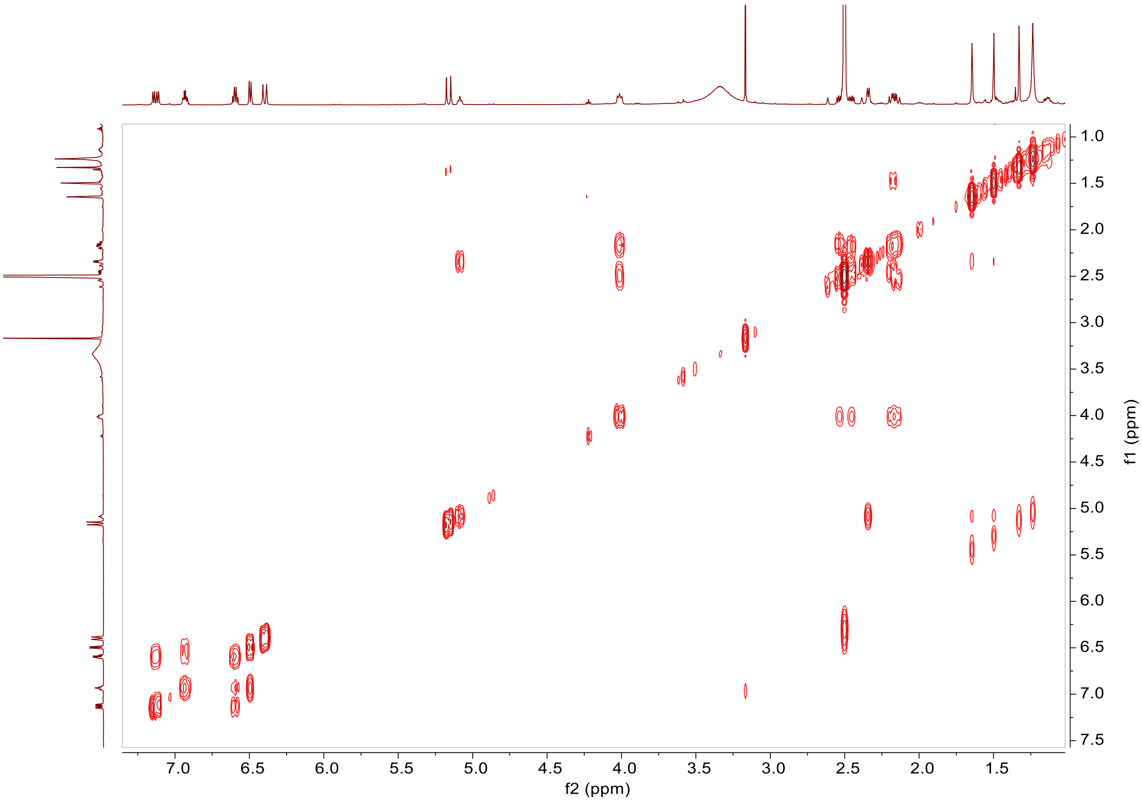

**Figure S6.9.** $^1H,^1H$-COSY spectrum (600 MHz, DMSO-$d_6$) of product **2b**.

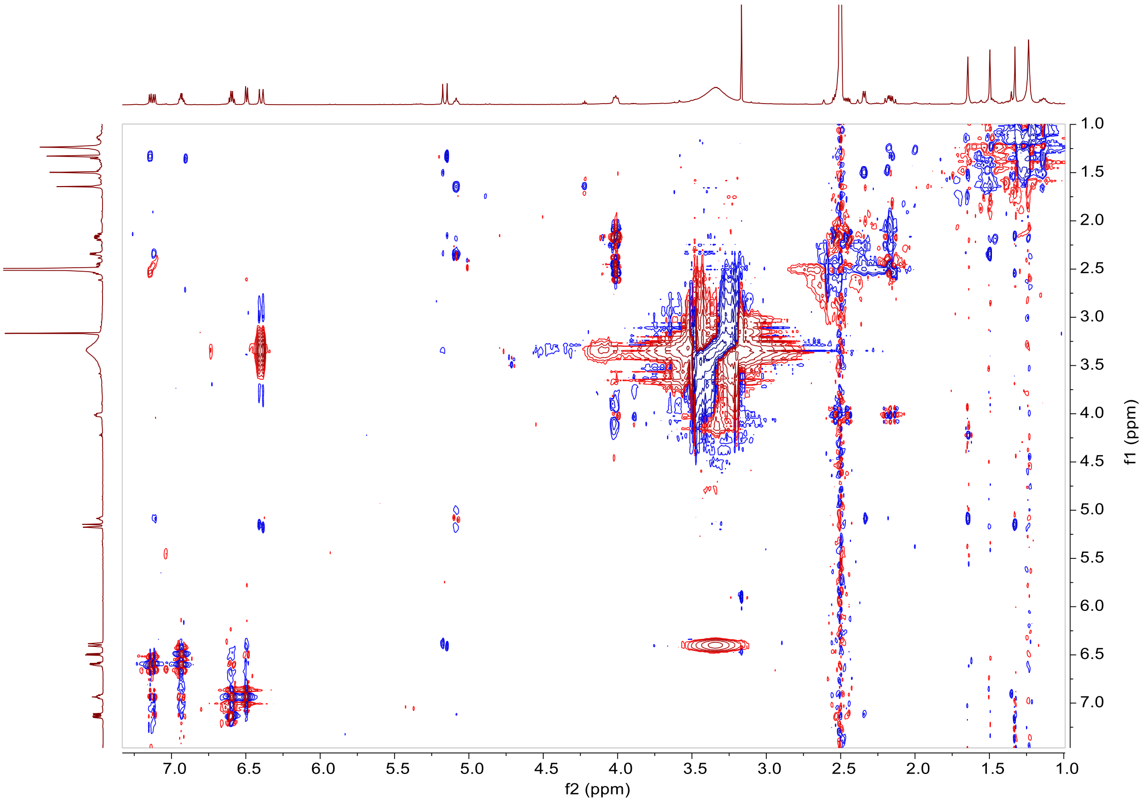

**Figure S6.10.** $^1H,^1H$-NOESY spectrum (600 MHz, DMSO-$d_6$) of product **2b**.

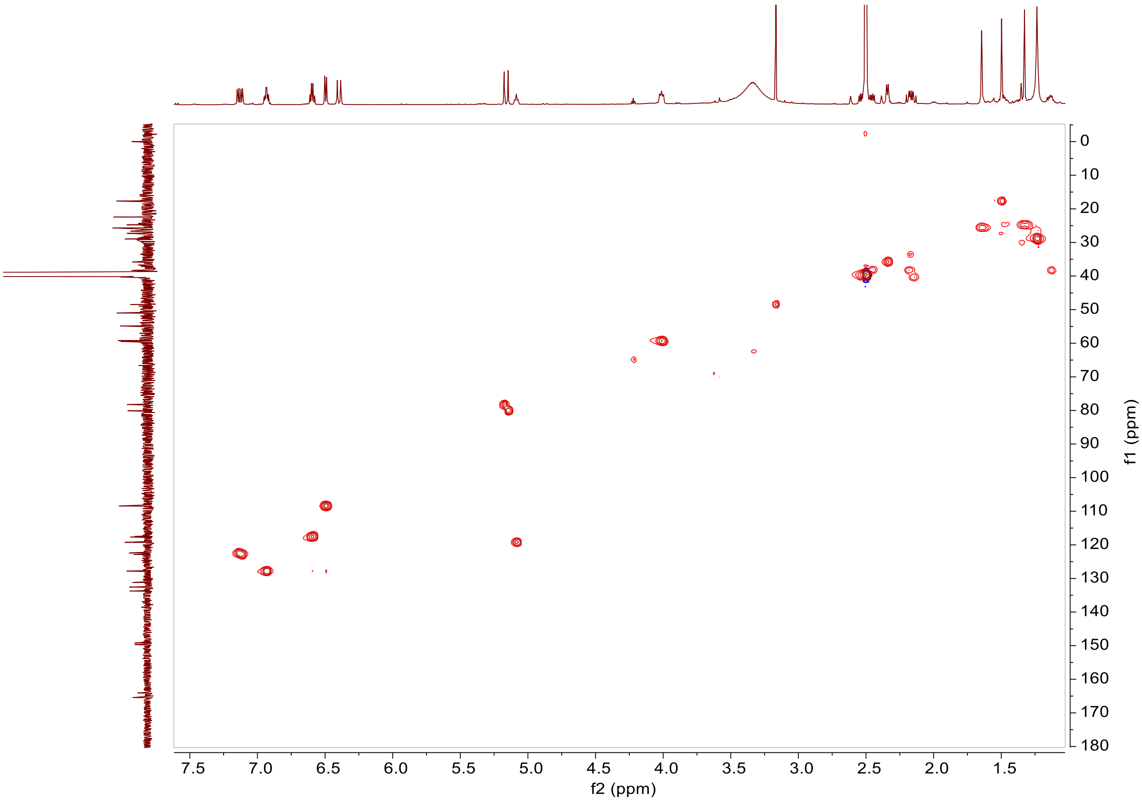

**Figure S6.11.** HSQC spectrum (600 MHz, DMSO-$d_6$) of product **2b**.

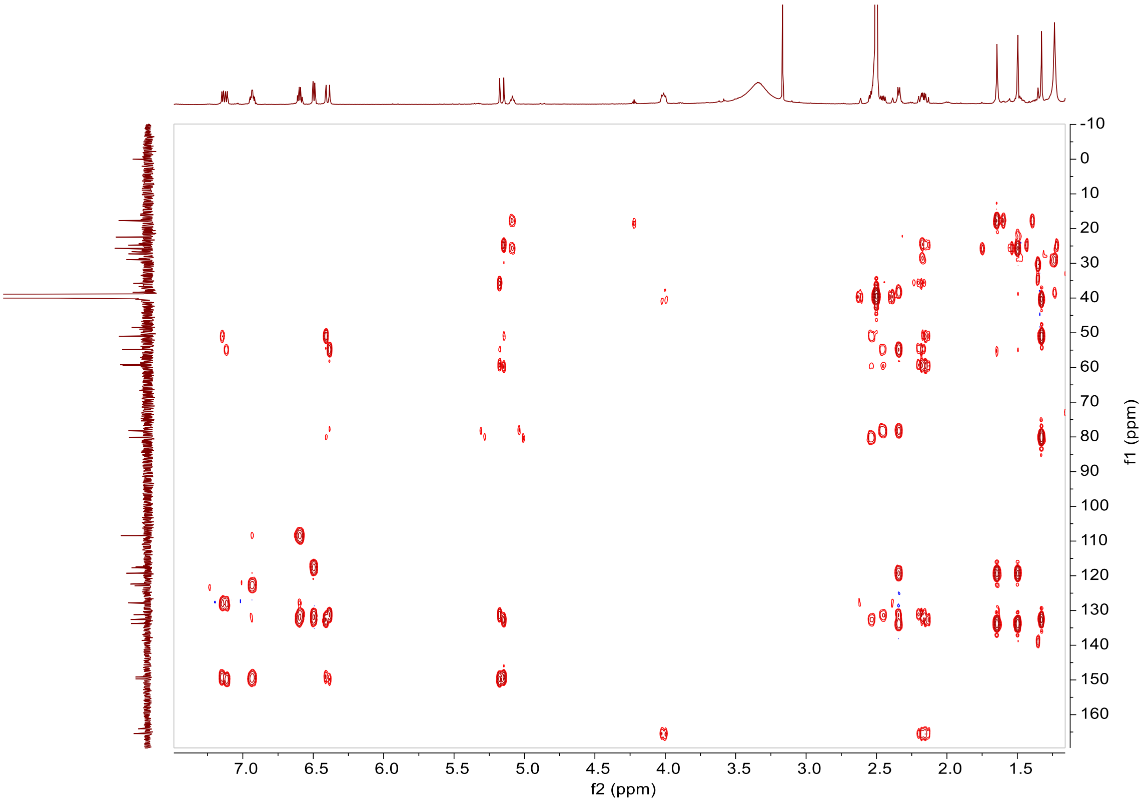

**Figure S6.12.** HMBC spectrum (600 MHz, DMSO-$d_6$) of product **2b**.

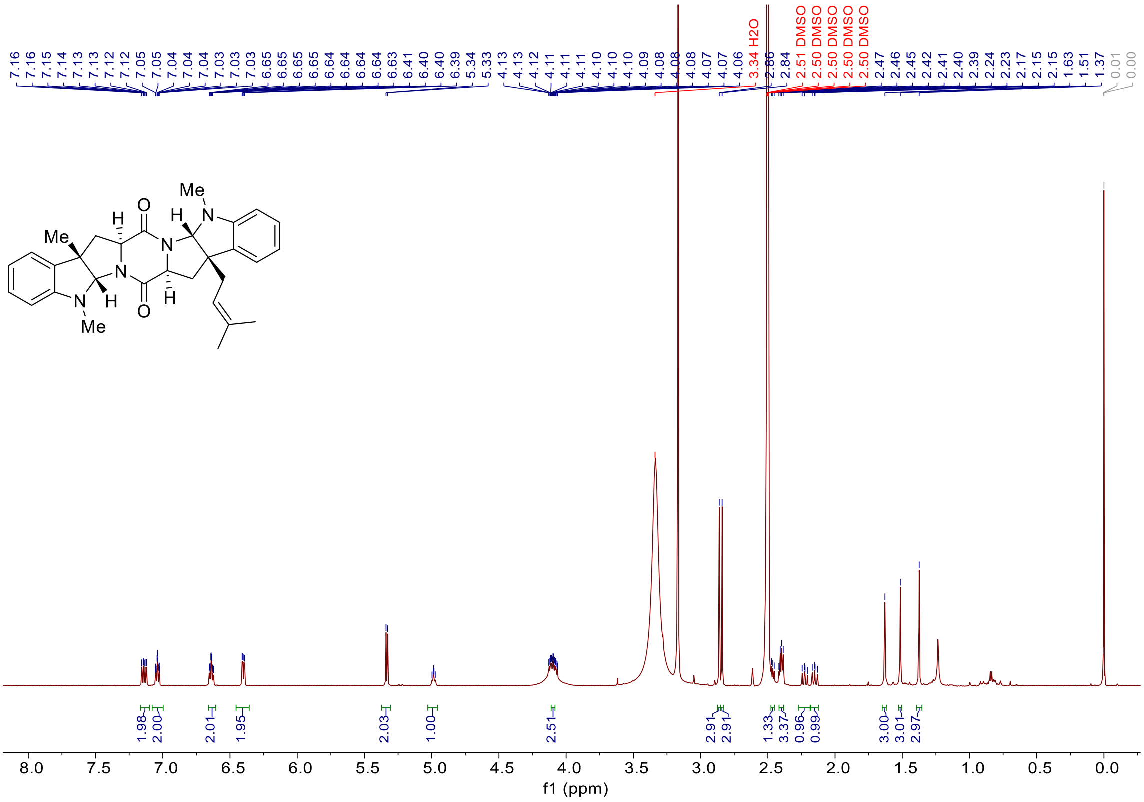

**Figure S6.13.** $^{1}H$ NMR spectrum (600 MHz, DMSO-$d_6$) of product **2d**.

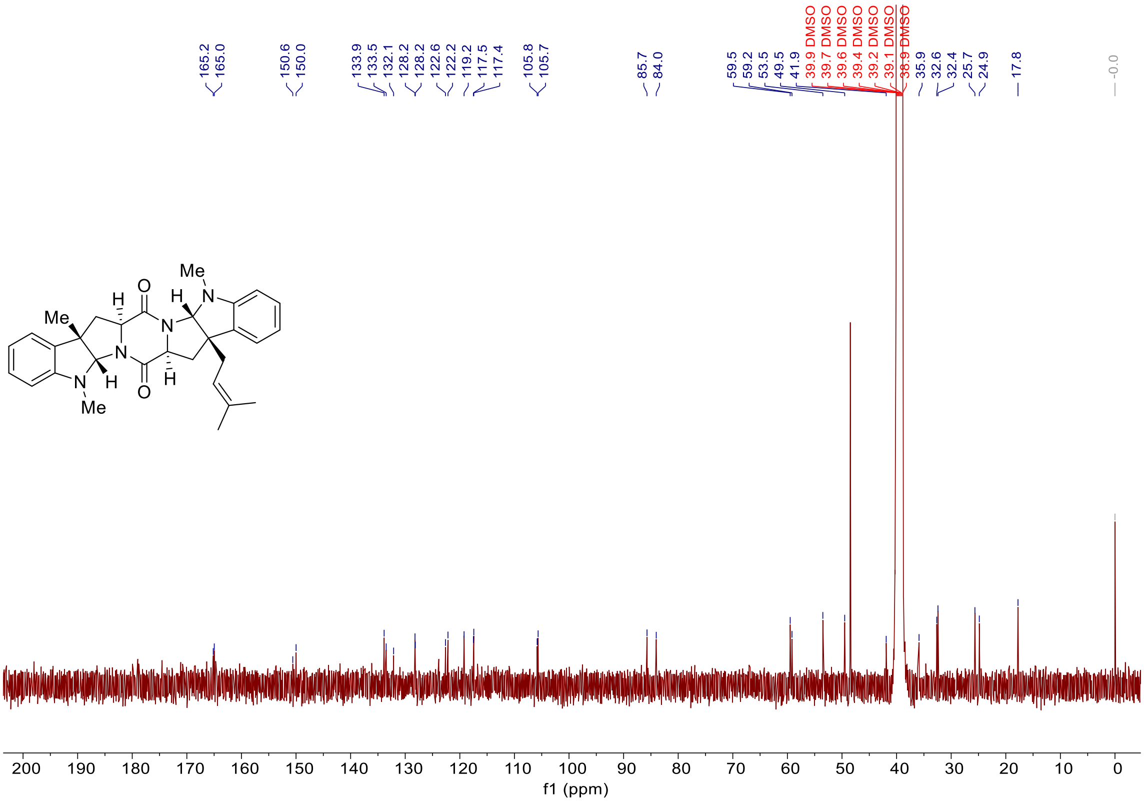

**Figure S6.14.** $^{13}C$ NMR spectrum (125 MHz, DMSO-$d_6$) of product **2d**.

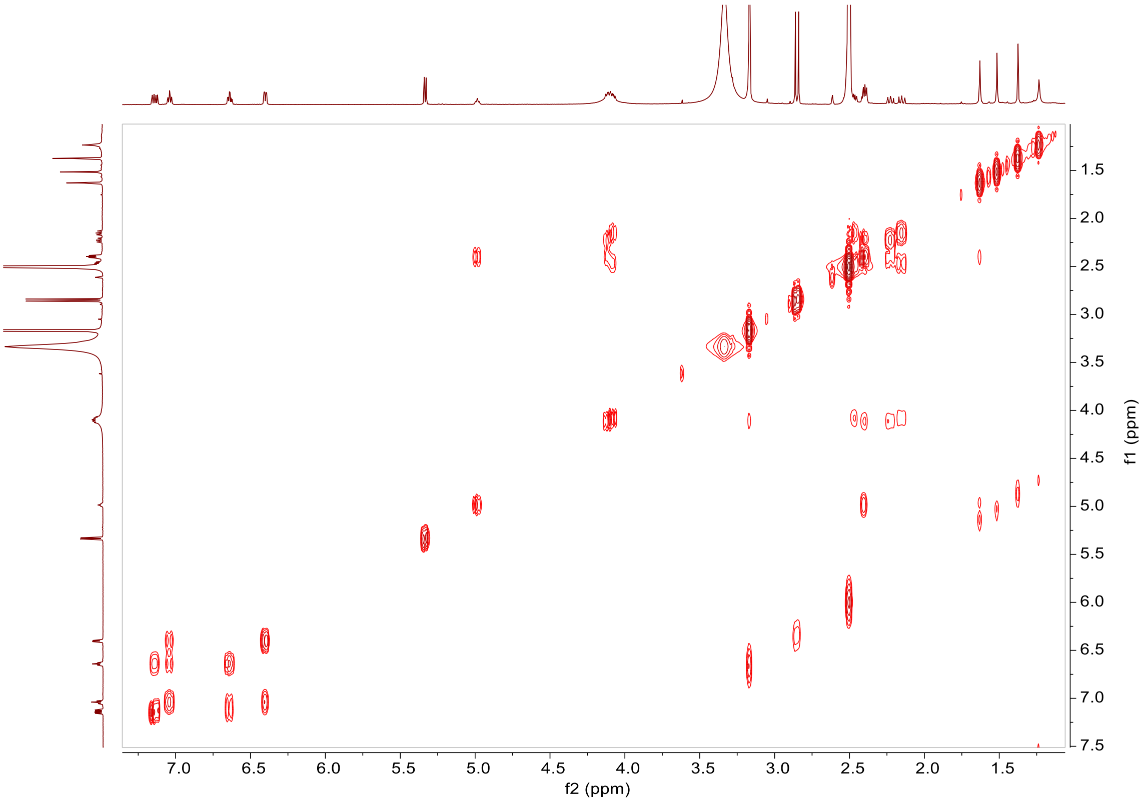

**Figure S6.15.** $^1H$,$^1H$-COSY spectrum (600 MHz, DMSO-$d_6$) of product **2d**.

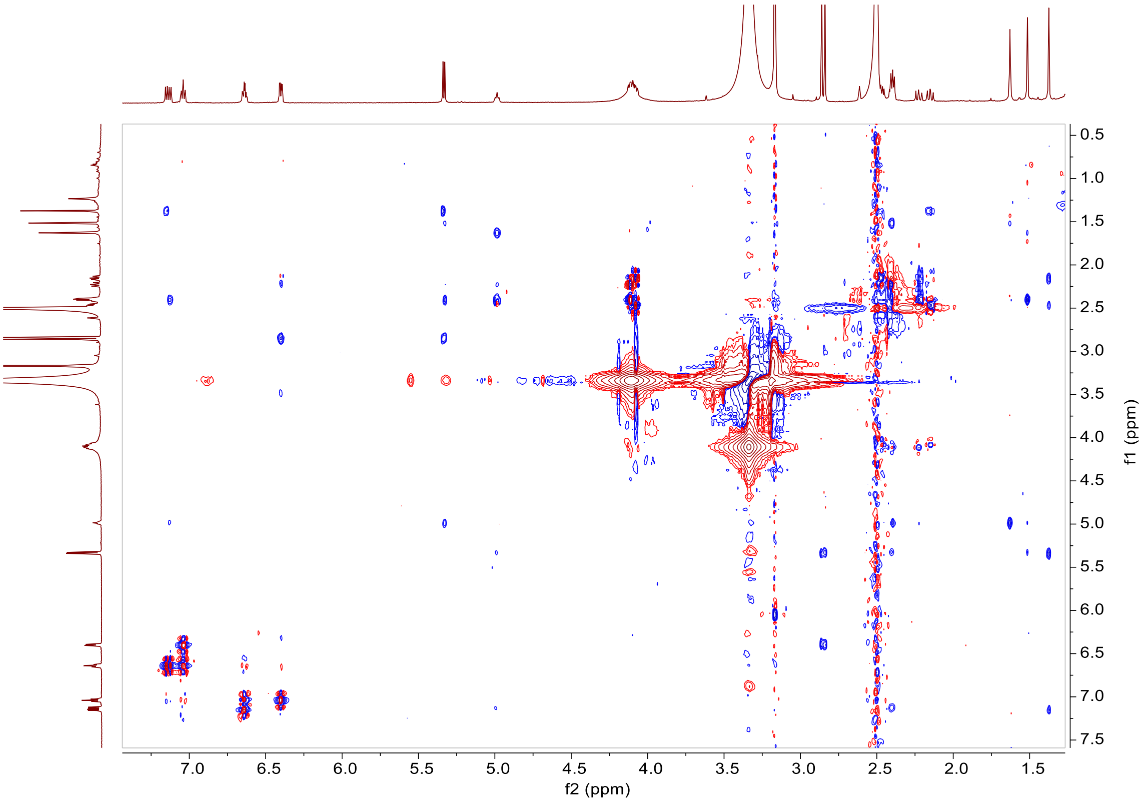

**Figure S6.16.** $^1H$,$^1H$-NOESY spectrum (600 MHz, DMSO-$d_6$) of product **2d**.

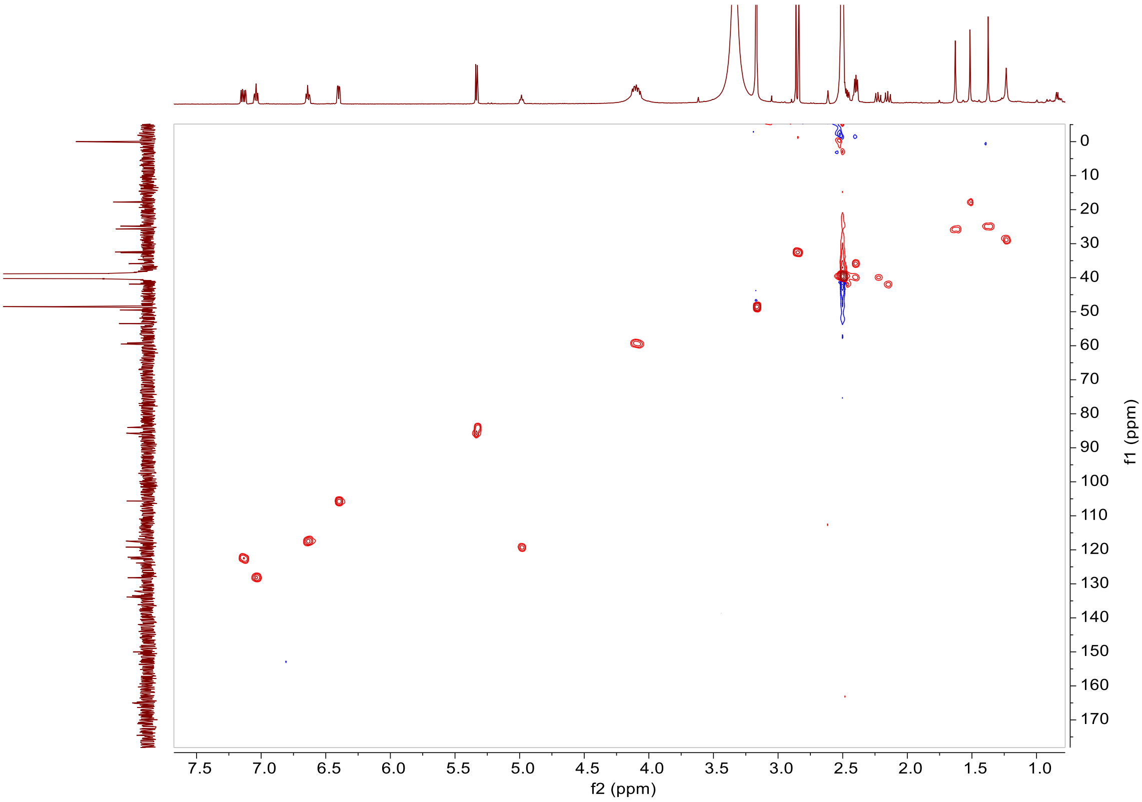

**Figure S6.17.** HSQC spectrum (600 MHz, DMSO-$d_6$) of product **2d**.

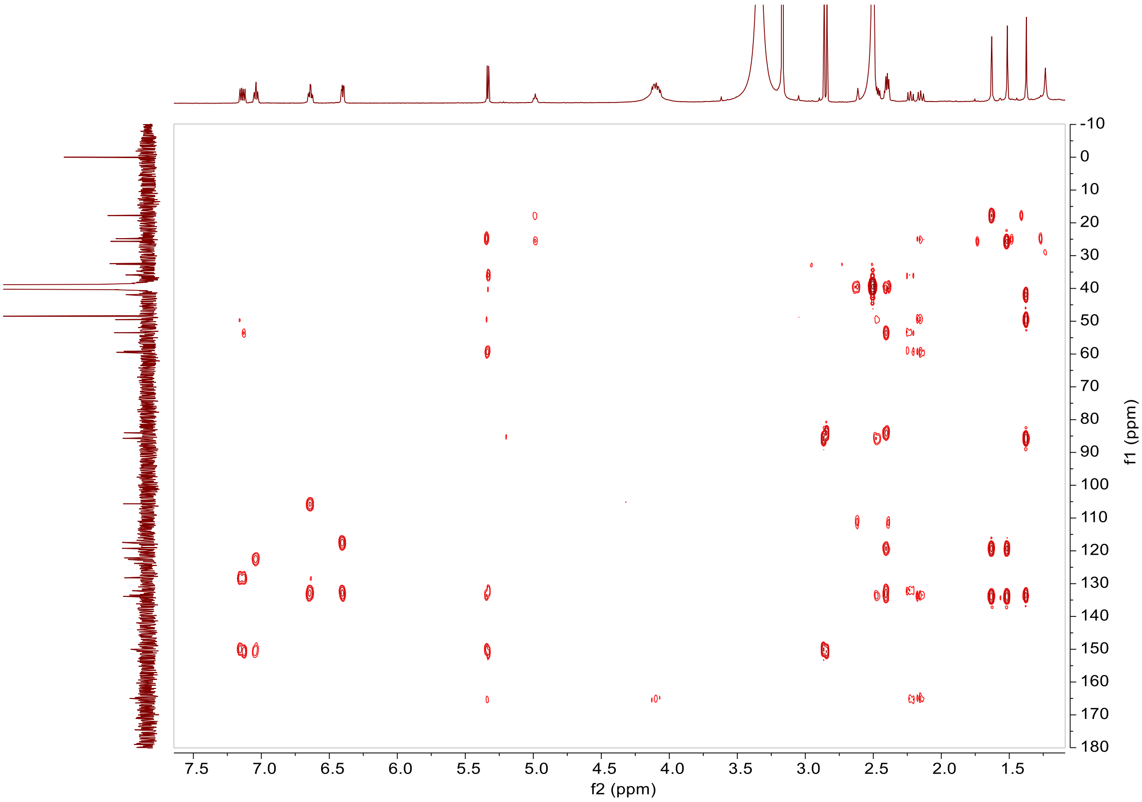

**Figure S6.18.** HMBC spectrum (600 MHz, DMSO-$d_6$) of product **2d**.

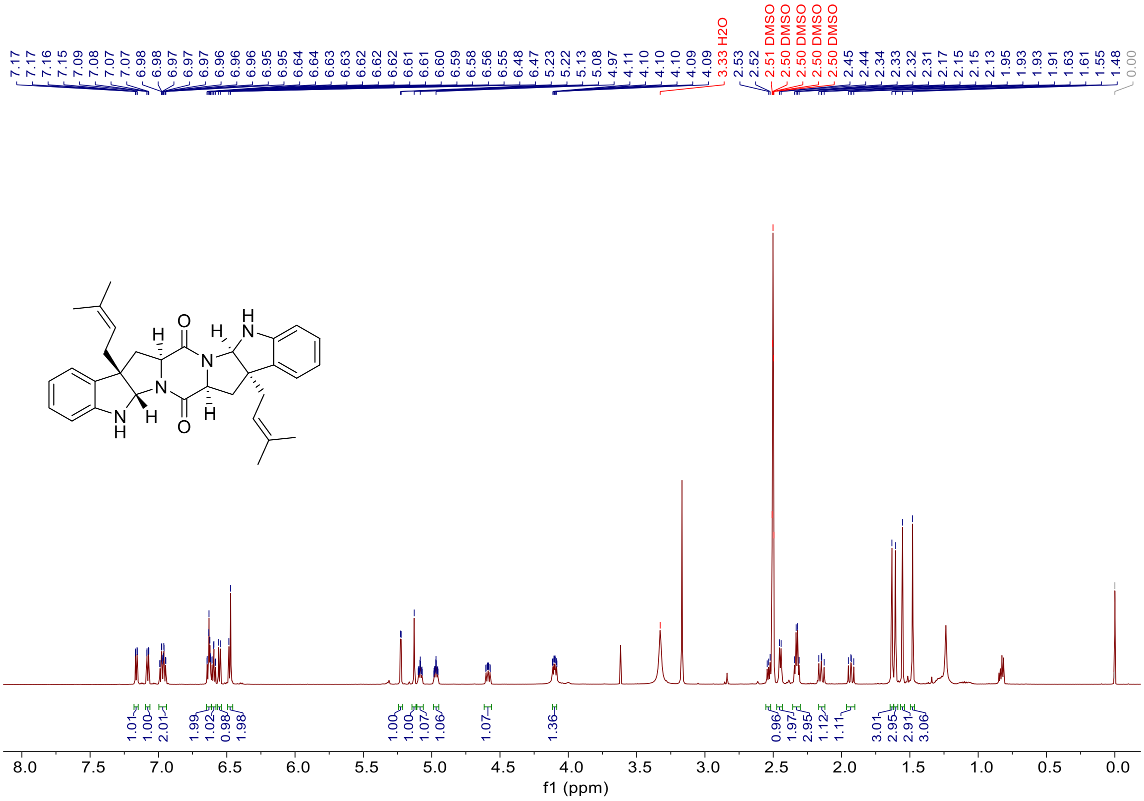

**Figure S6.19.** $^{1}H$ NMR spectrum (600 MHz, DMSO-$d_6$) of product **2e**.

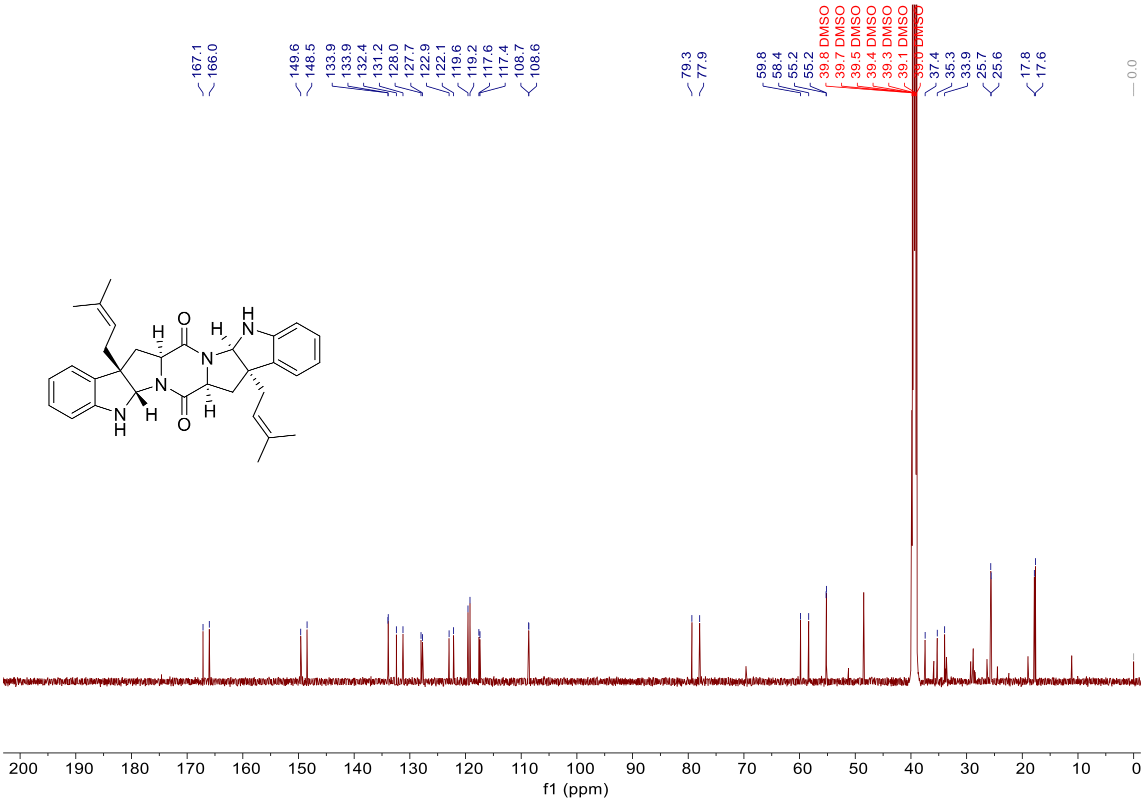

**Figure S6.20.** $^{13}C$ NMR spectrum (150 MHz, DMSO-$d_6$) of product **2e**.

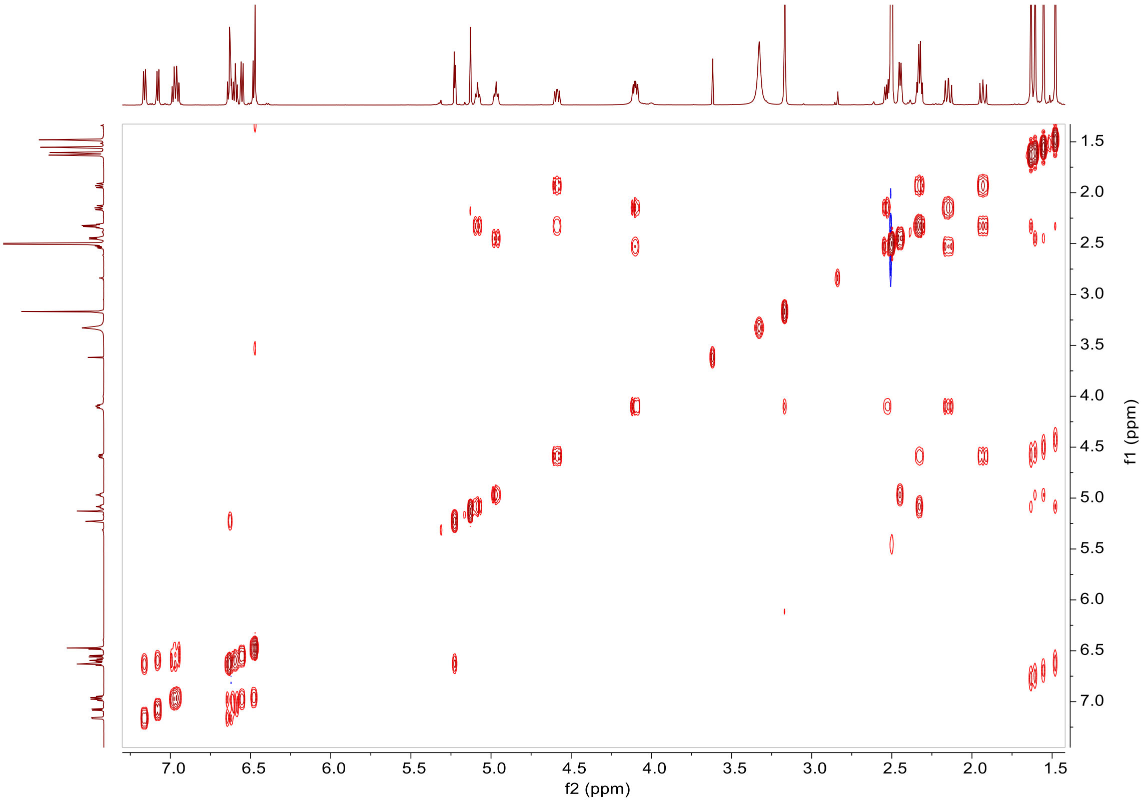

**Figure S6.21.** $^1H,^1H$-COSY spectrum (600 MHz, DMSO-$d_6$) of product **2e**.

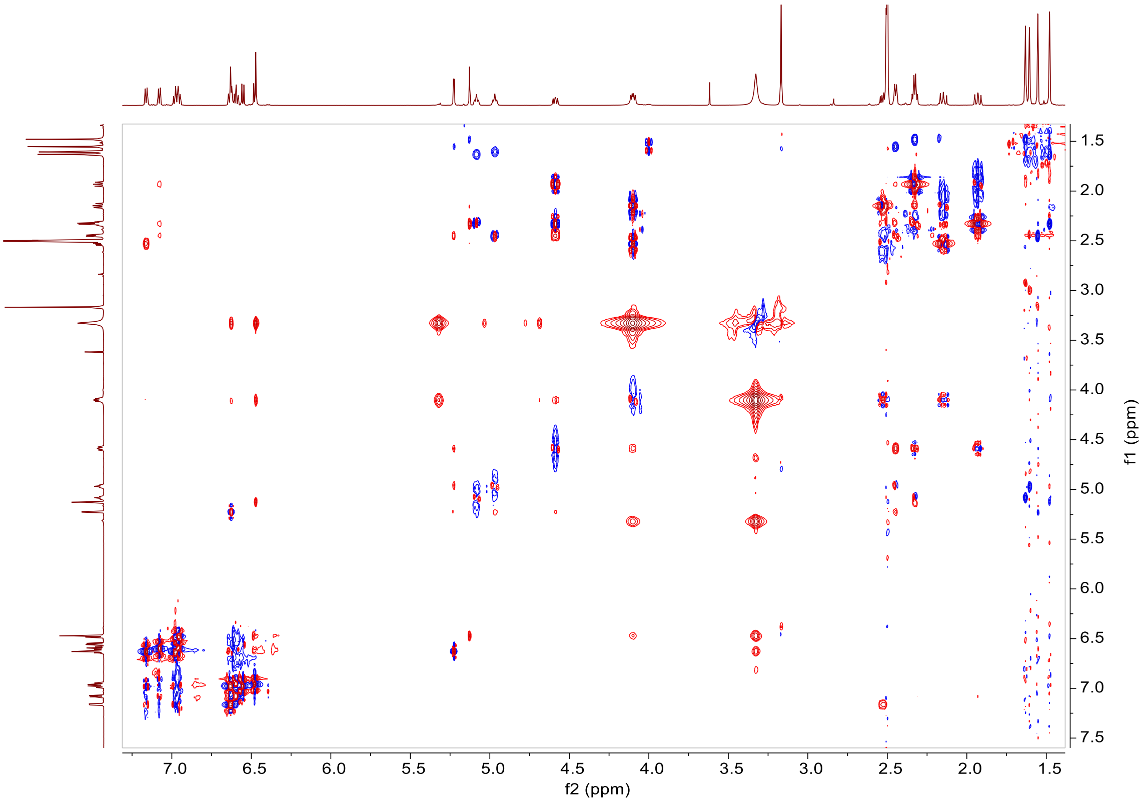

**Figure S6.22.** $^1H,^1H$-NOESY spectrum (600 MHz, DMSO-$d_6$) of product **2e**.

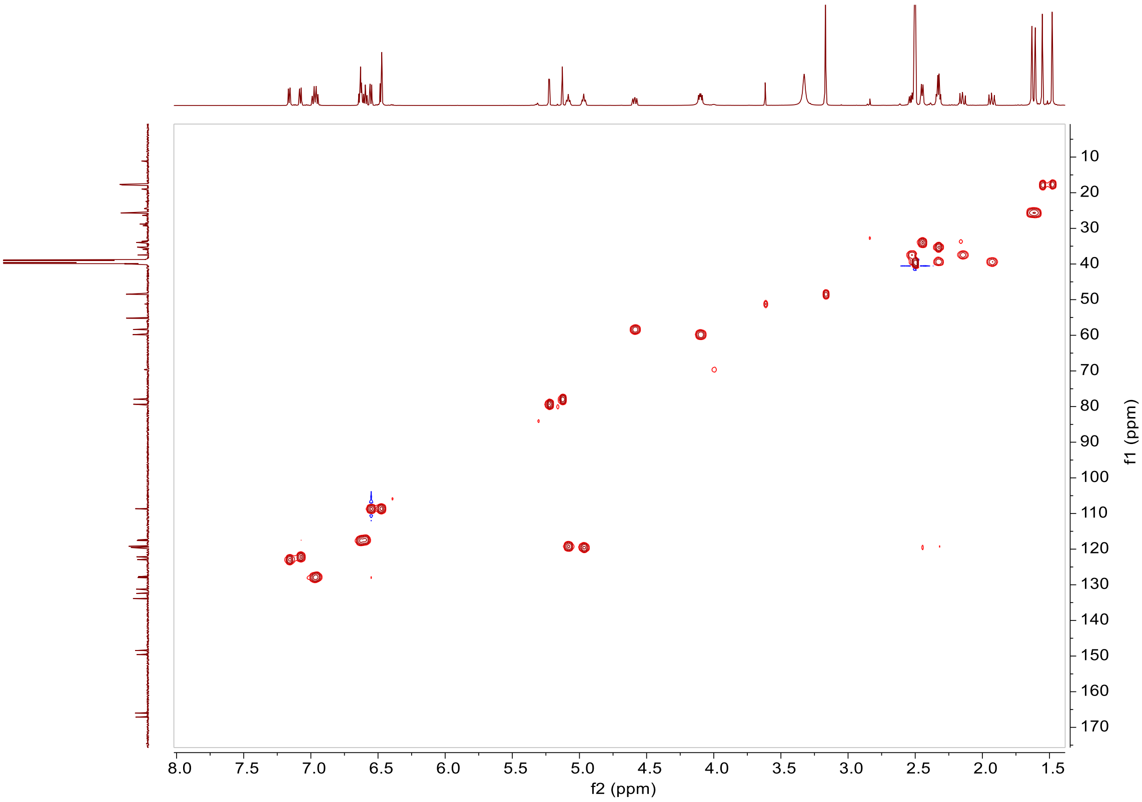

**Figure S6.23.** HSQC spectrum (600 MHz, DMSO-$d_6$) of product **2e**.

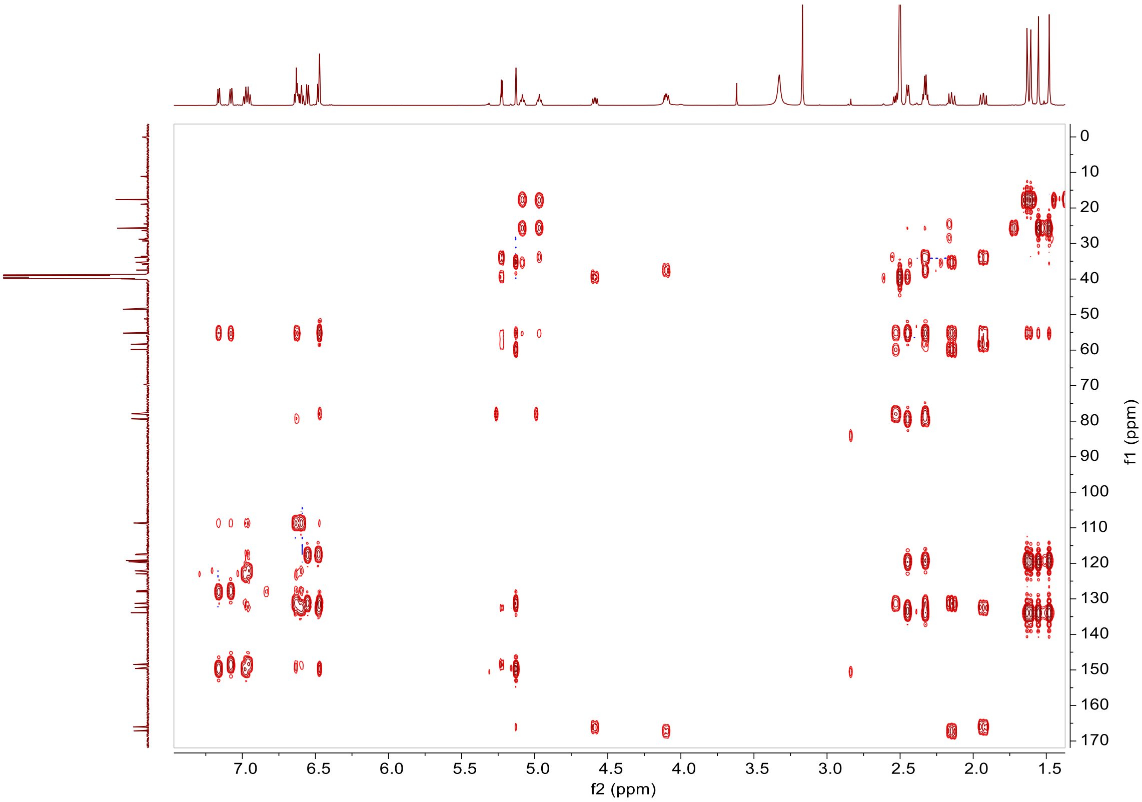

**Figure S6.24.** HMBC spectrum (600 MHz, DMSO-$d_6$) of product **2e**.

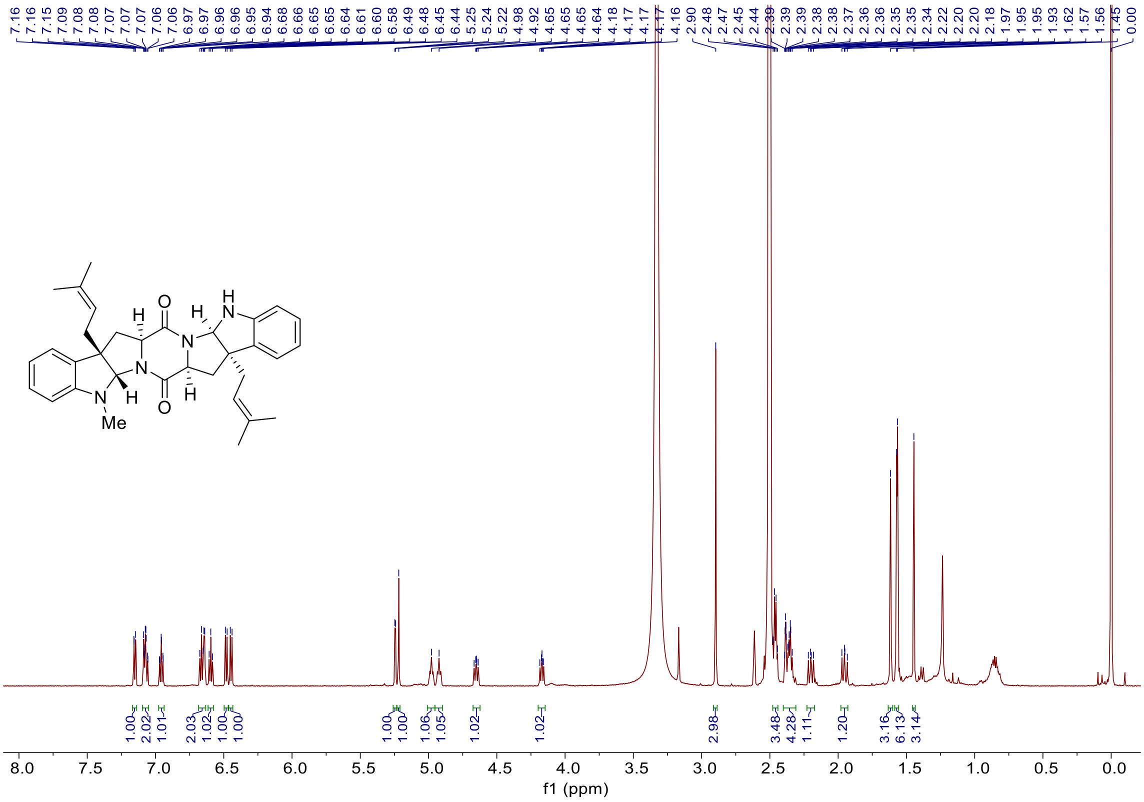

**Figure S6.25.** $^{1}H$ NMR spectrum (600 MHz, DMSO-$d_6$) of product **2f**.

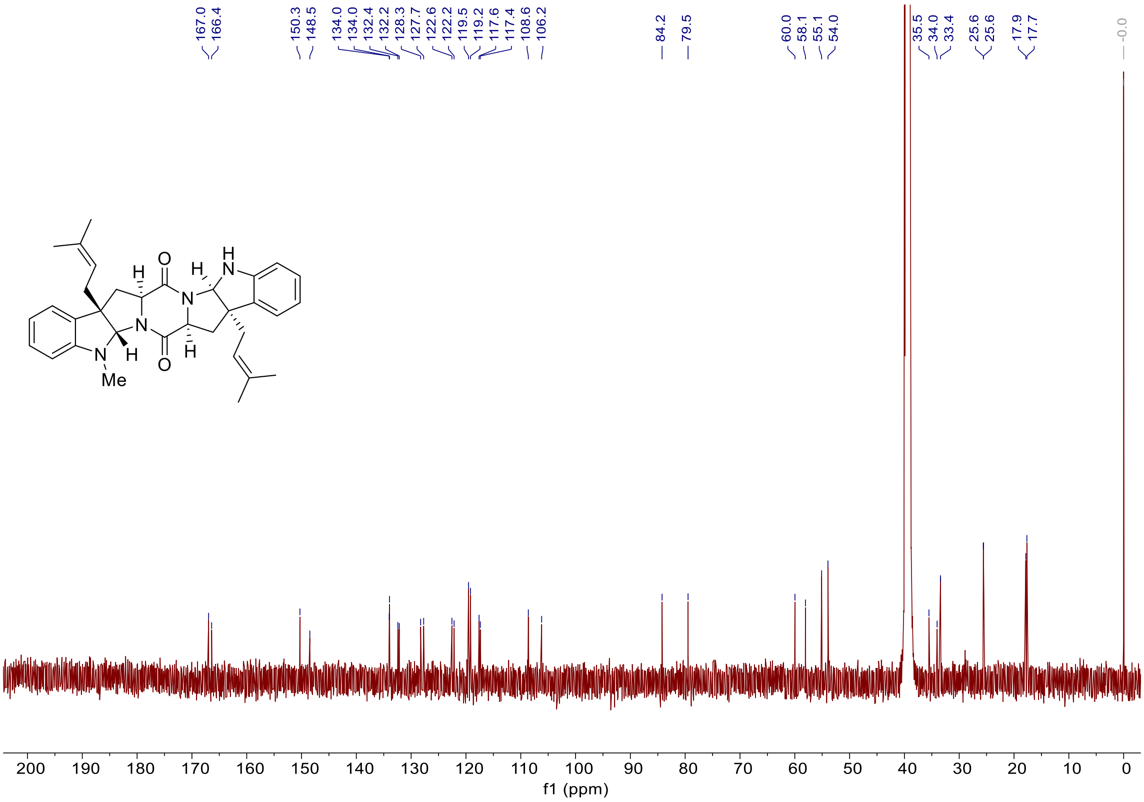

**Figure S6.26.** $^{13}C$ NMR spectrum (150 MHz, DMSO-$d_6$) of product **2f**.

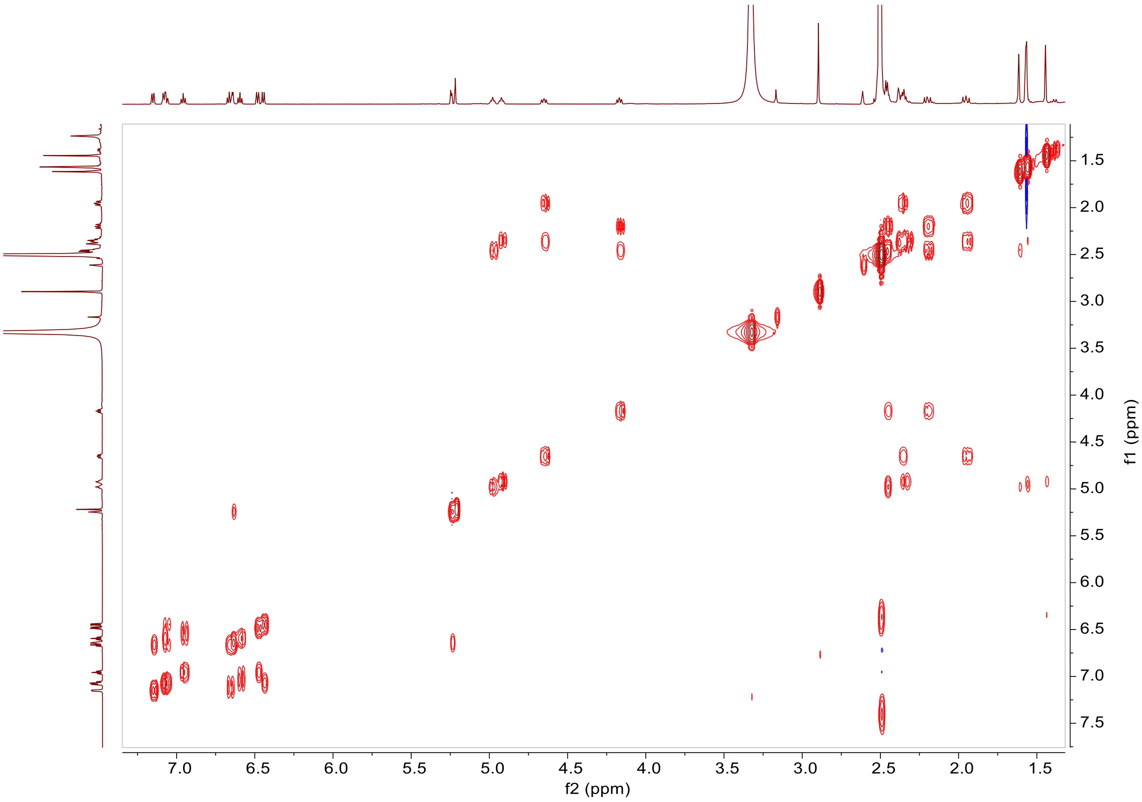

**Figure S6.27.** $^1H$,$^1H$-COSY spectrum (600 MHz, DMSO-$d_6$) of product **2f**.

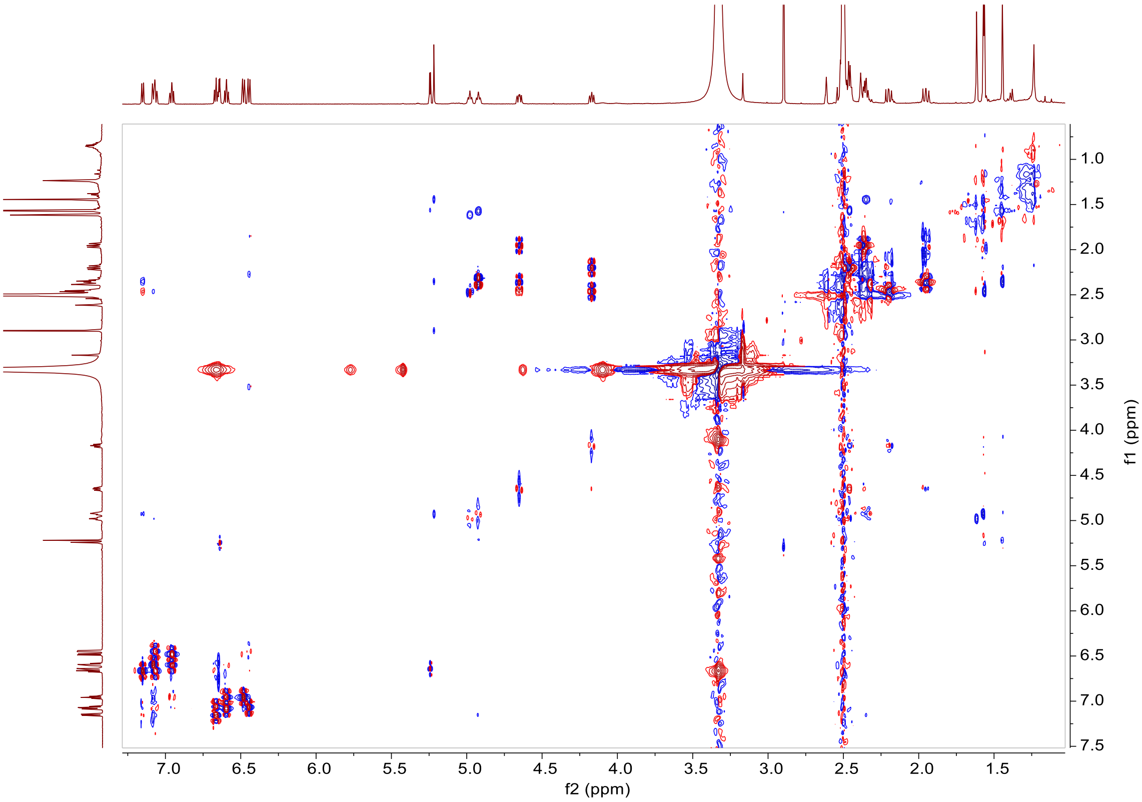

**Figure S6.28.** $^1H$,$^1H$-NOESY spectrum (600 MHz, DMSO-$d_6$) of product **2f**.

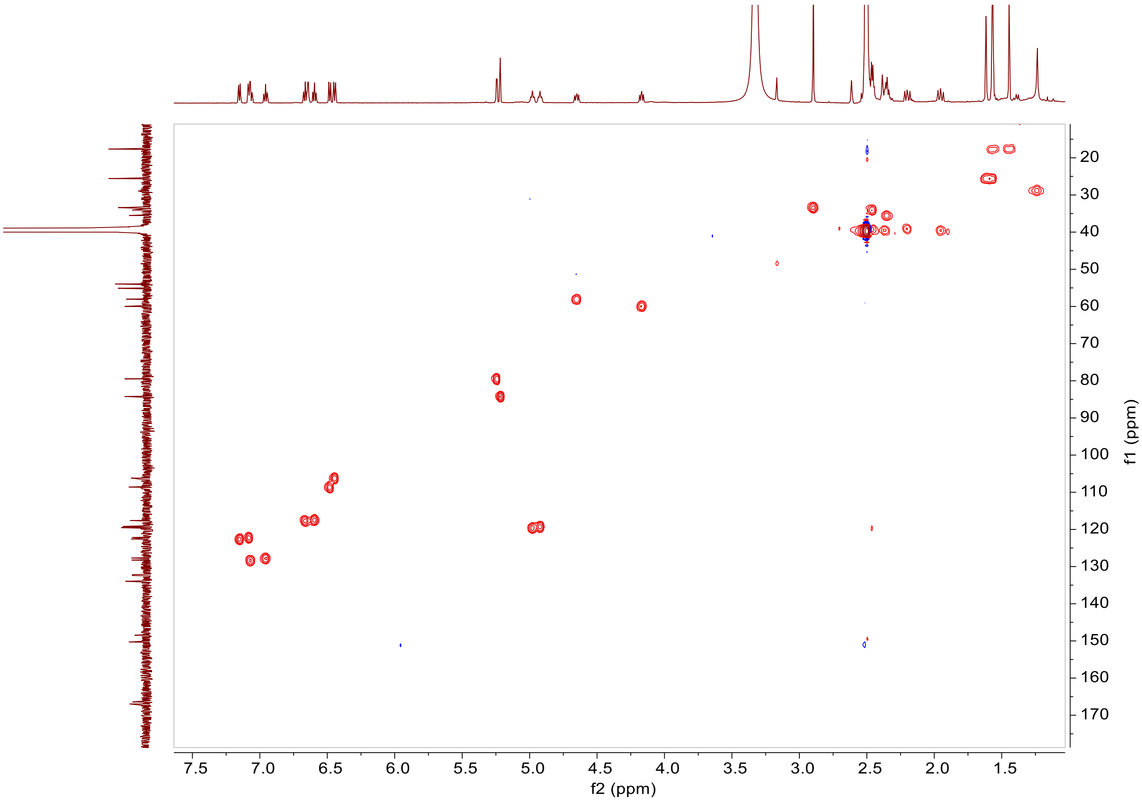

**Figure S6.29.** HSQC spectrum (600 MHz, DMSO-$d_6$) of product **2f**.

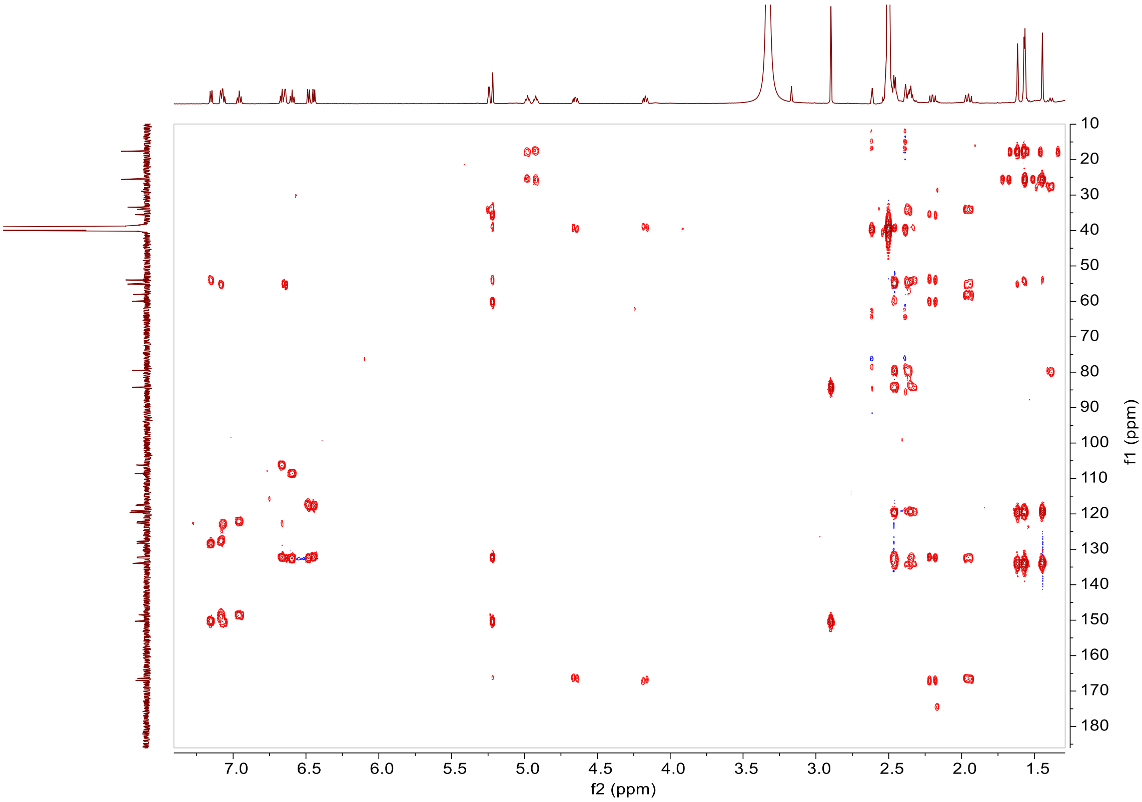

**Figure S6.30.** HMBC spectrum (600 MHz, DMSO-$d_6$) of product **2f**.

#### 6.3. NMR spectra of products 4a and 4b

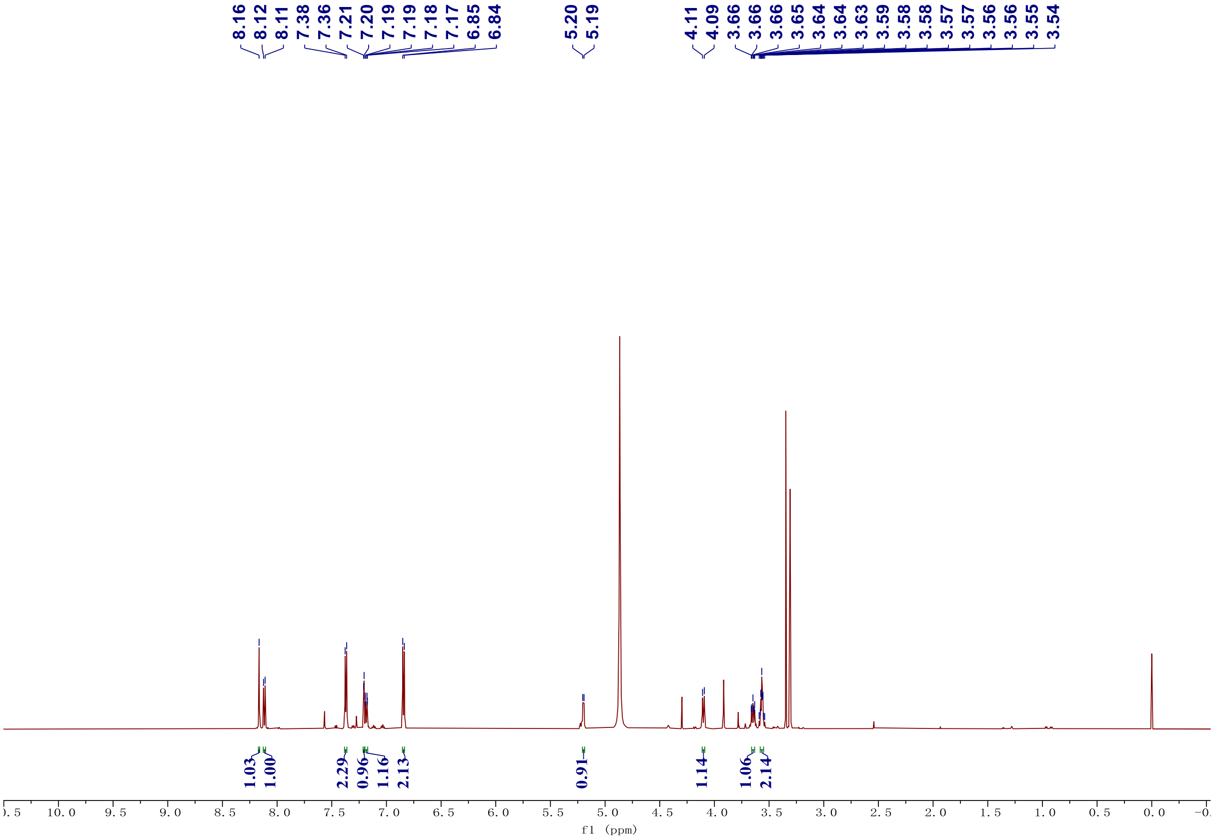

**Figure S6.31.** $^{1}H$ NMR spectrum (600 MHz, MeOH-$d_4$) of **4a**.

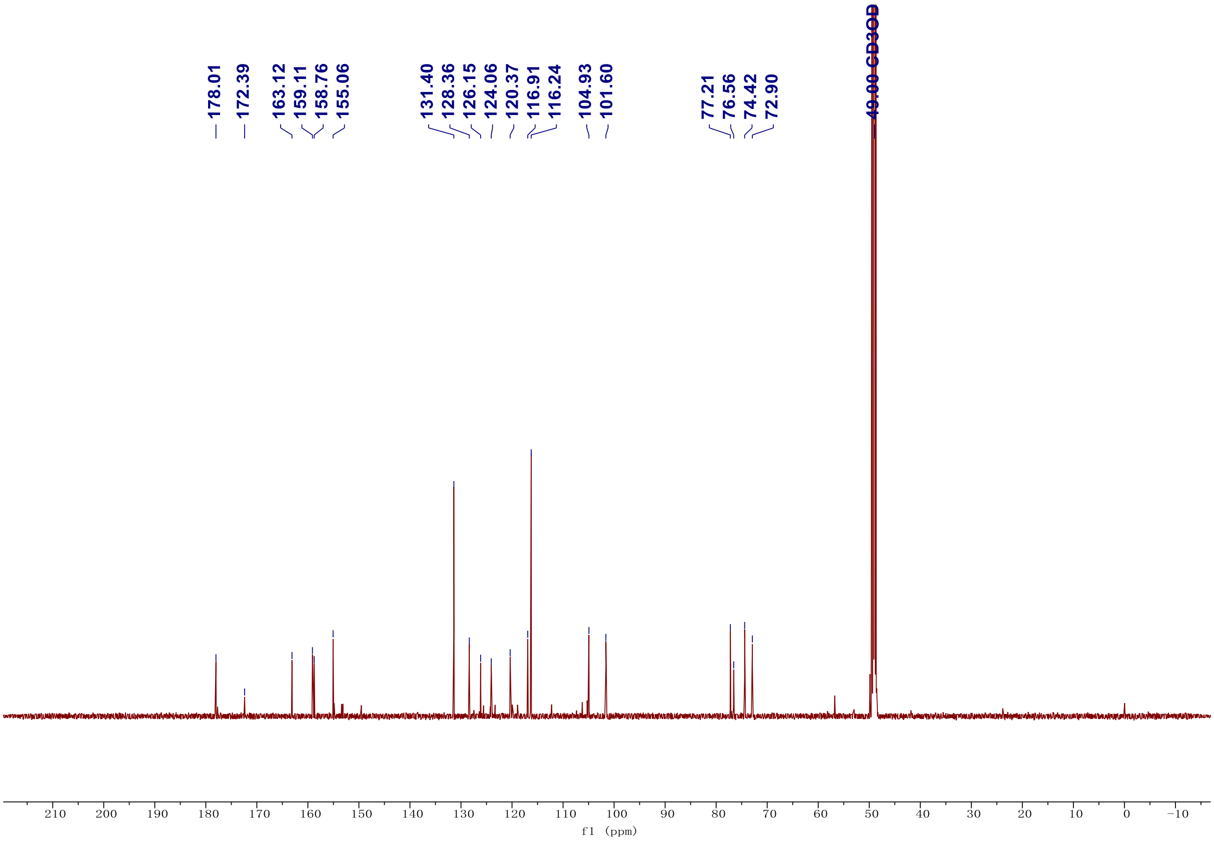

**Figure S6.32.** $^{13}C$ NMR spectrum (150 MHz, MeOH-$d_4$) of **4a**.

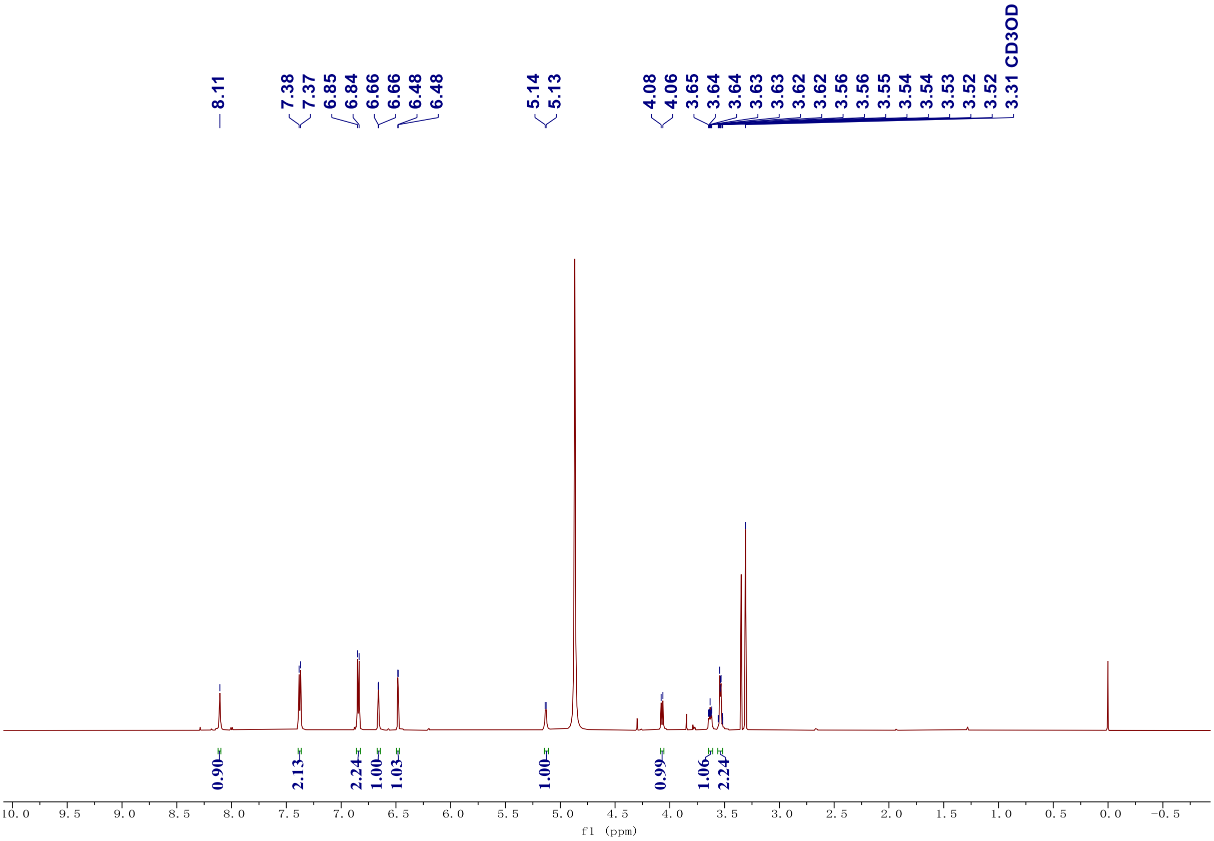

**Figure S6.33.** $^{1}H$ NMR spectrum (600 MHz, MeOH-$d_4$) of **4b**.

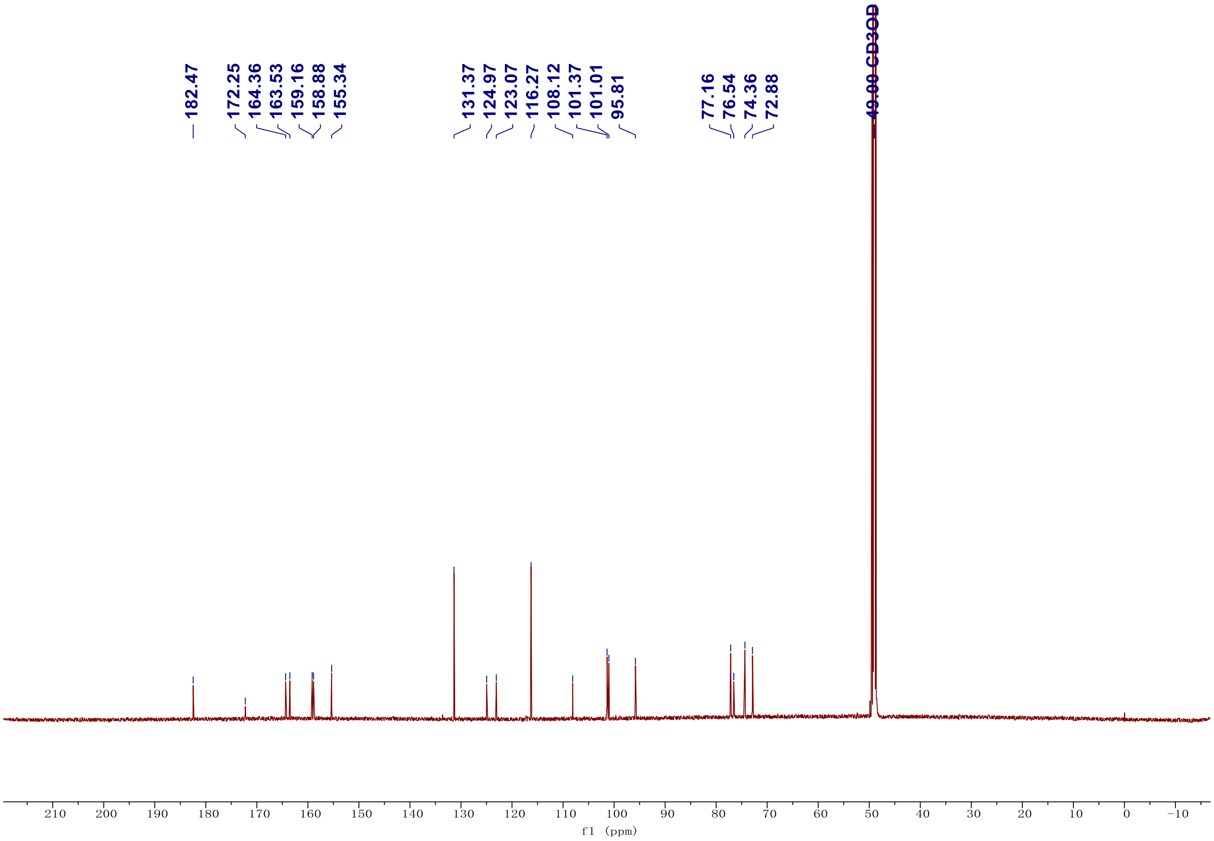

**Figure S6.34.** $^{13}C$ NMR spectrum (150 MHz, MeOH-$d_4$) of **4b**.

#### 6.4. NMR spectra of products 5a

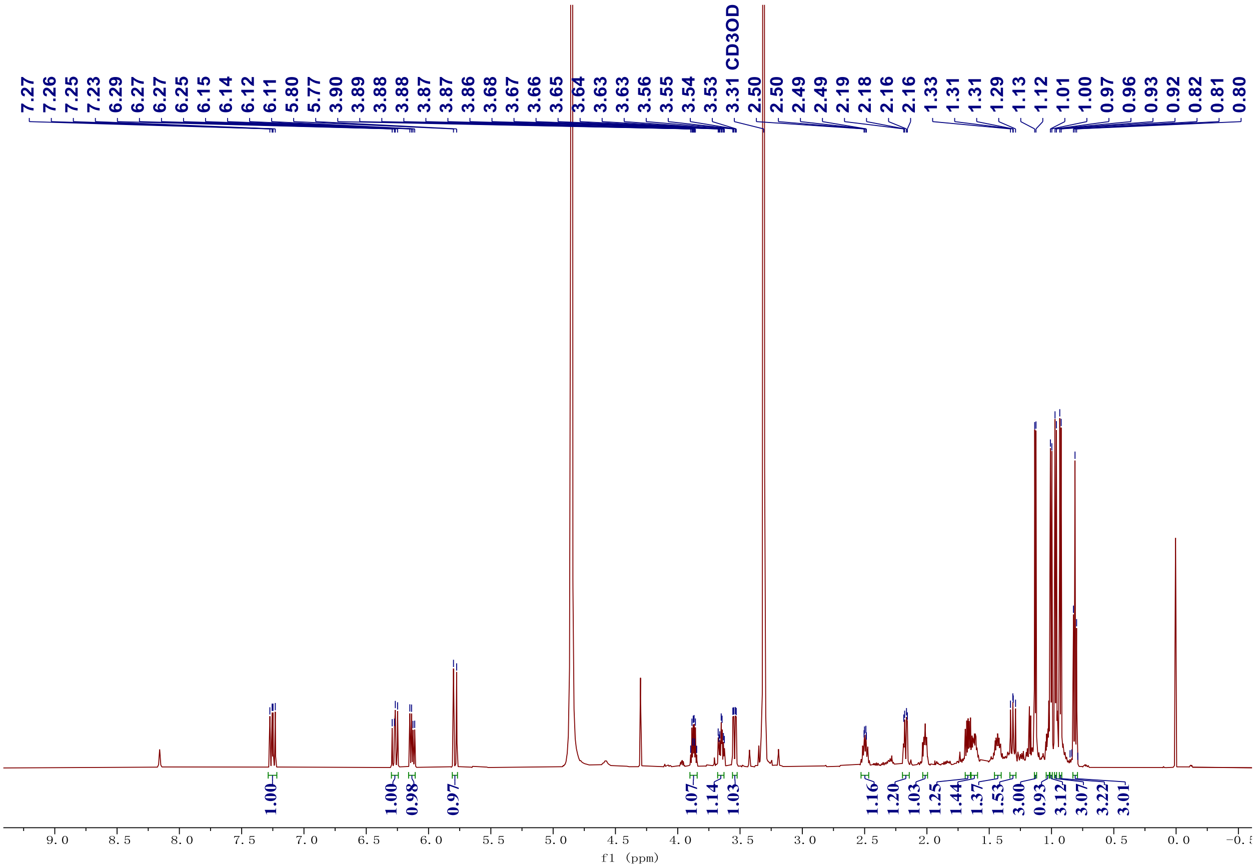

**Figure S6.35.** $^{1}H$ NMR spectrum (600 MHz, MeOH-$d_4$) of pteridic acid F (11*S*-**5a**).

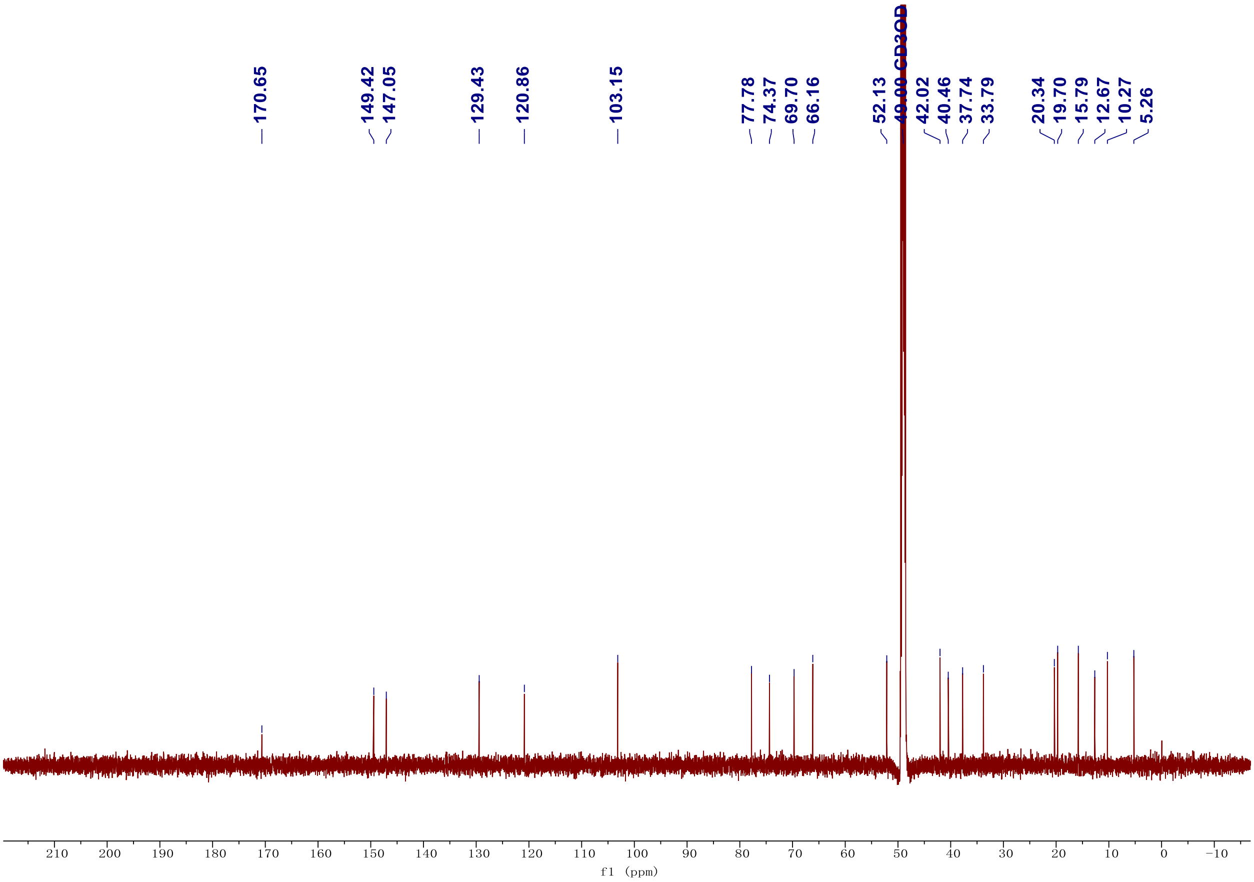

**Figure S6.36.** $^{13}C$ NMR spectrum (150 MHz, MeOH-$d_4$) of pteridic acid F (11*S*-**5a**).

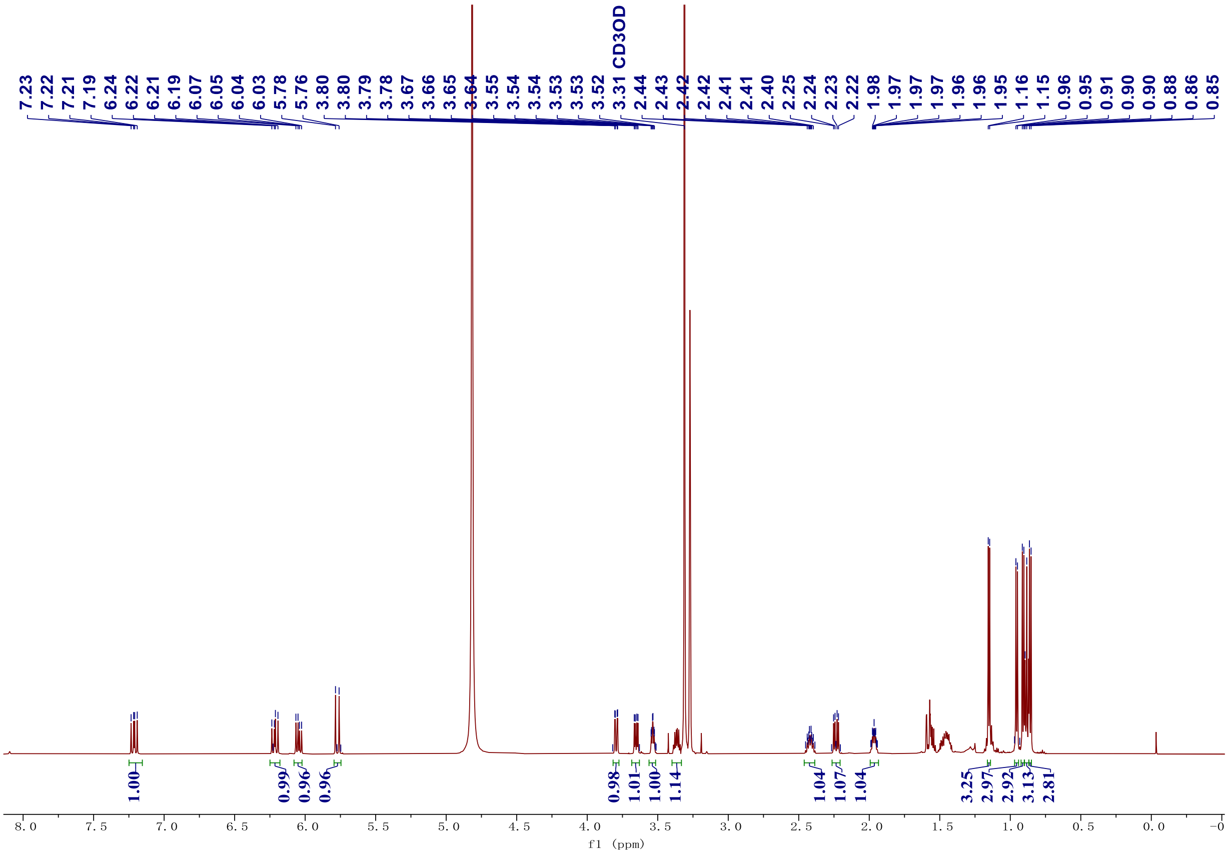

**Figure S6.37.** $^{1}H$ NMR spectrum (600 MHz, MeOH-$d_4$) of pteridic acid H (11*R*-**5a**).

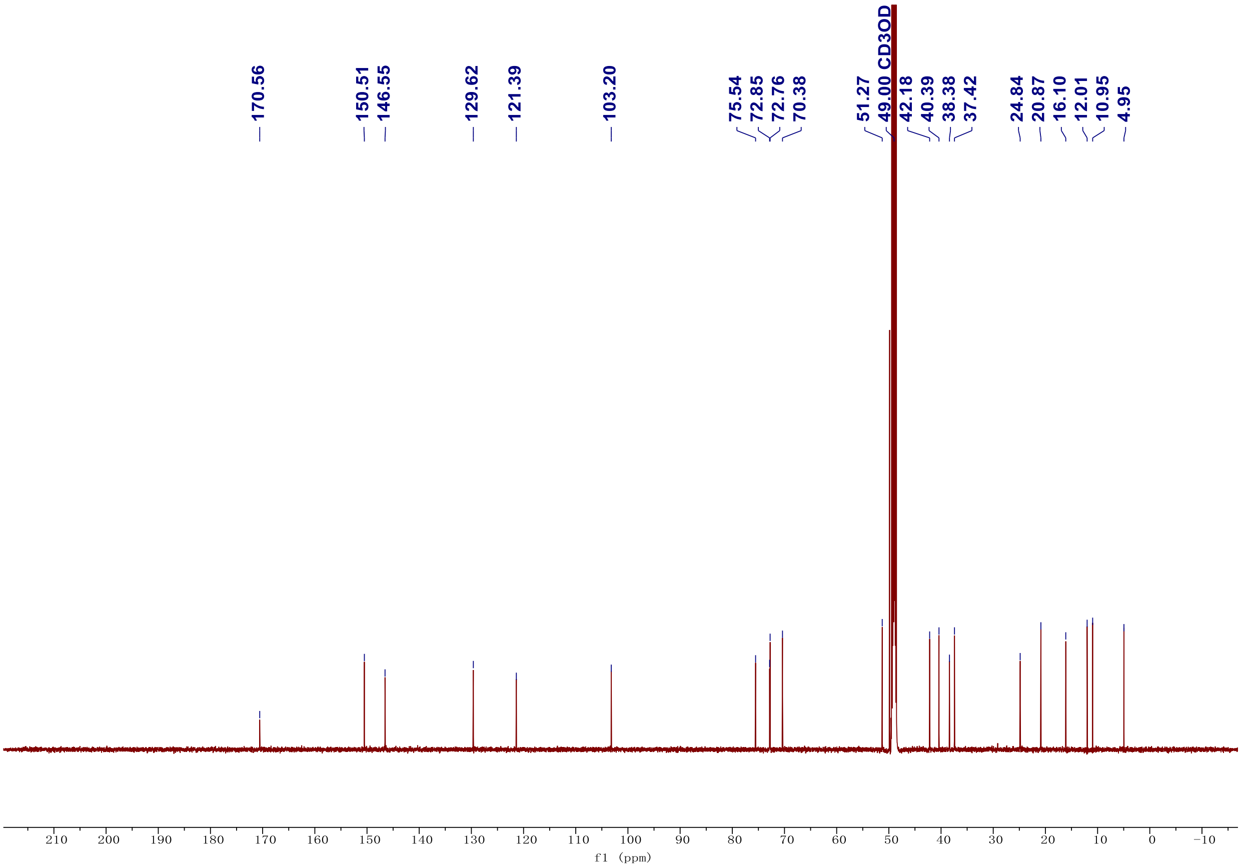

**Figure S6.38.** $^{13}C$ NMR spectrum (150 MHz, MeOH-$d_4$) of pteridic acid H (11*R*-**5a**).

#### 6.5. NMR spectra of products 7a and 7b

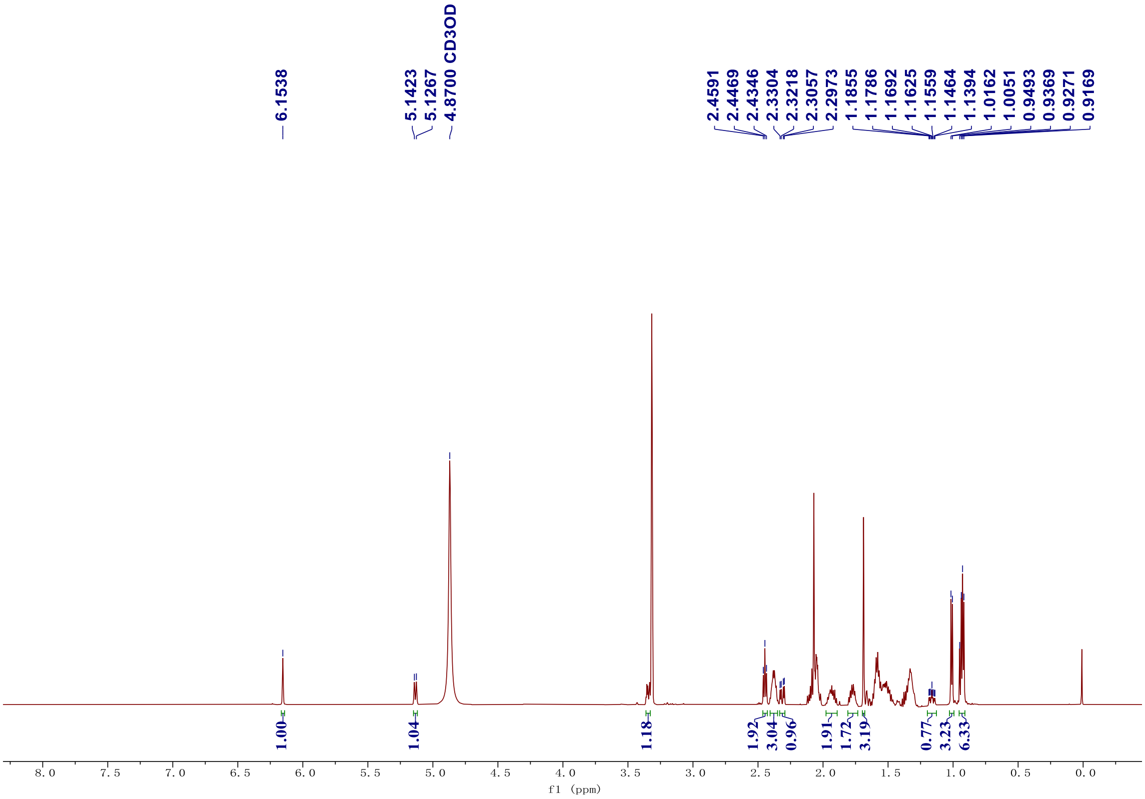

**Figure S6.39.** $^{1}H$ NMR spectrum (600 MHz, MeOH-$d_4$) of rapalipic acid A (**7a**).

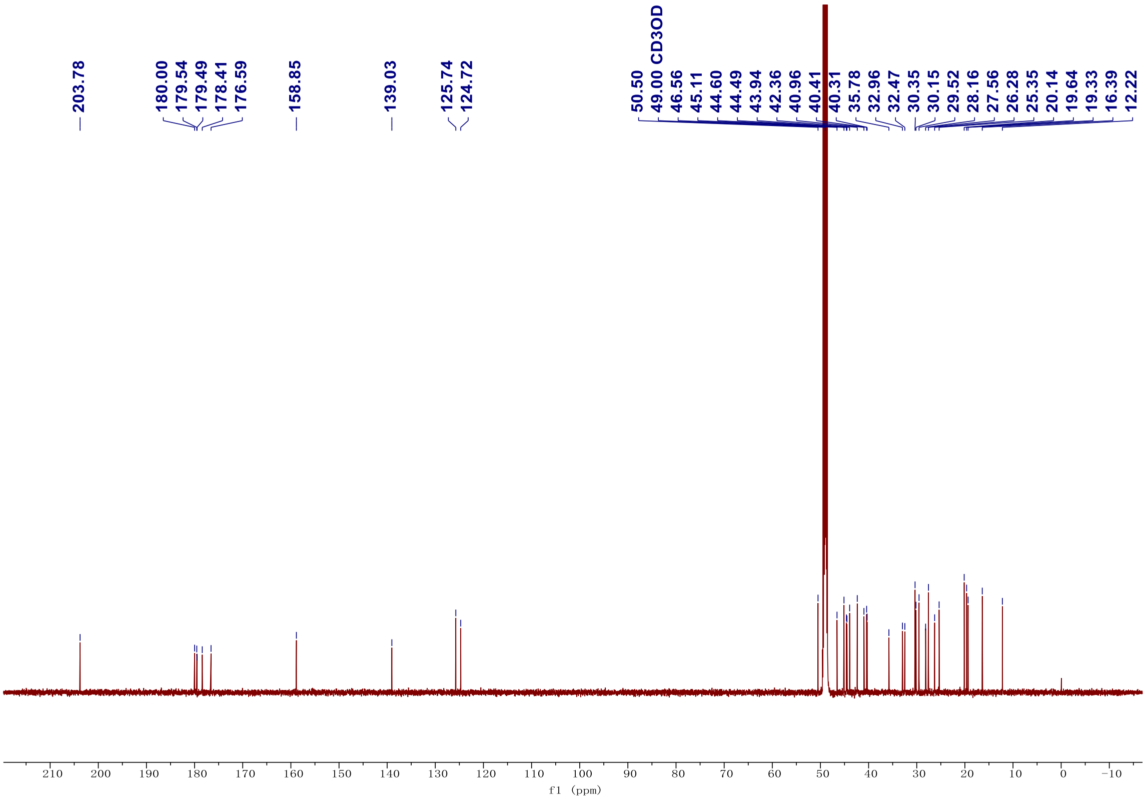

**Figure S6.40.** $^{13}C$ NMR spectrum (150 MHz, MeOH-$d_4$) of rapalipic acid A (**7a**).

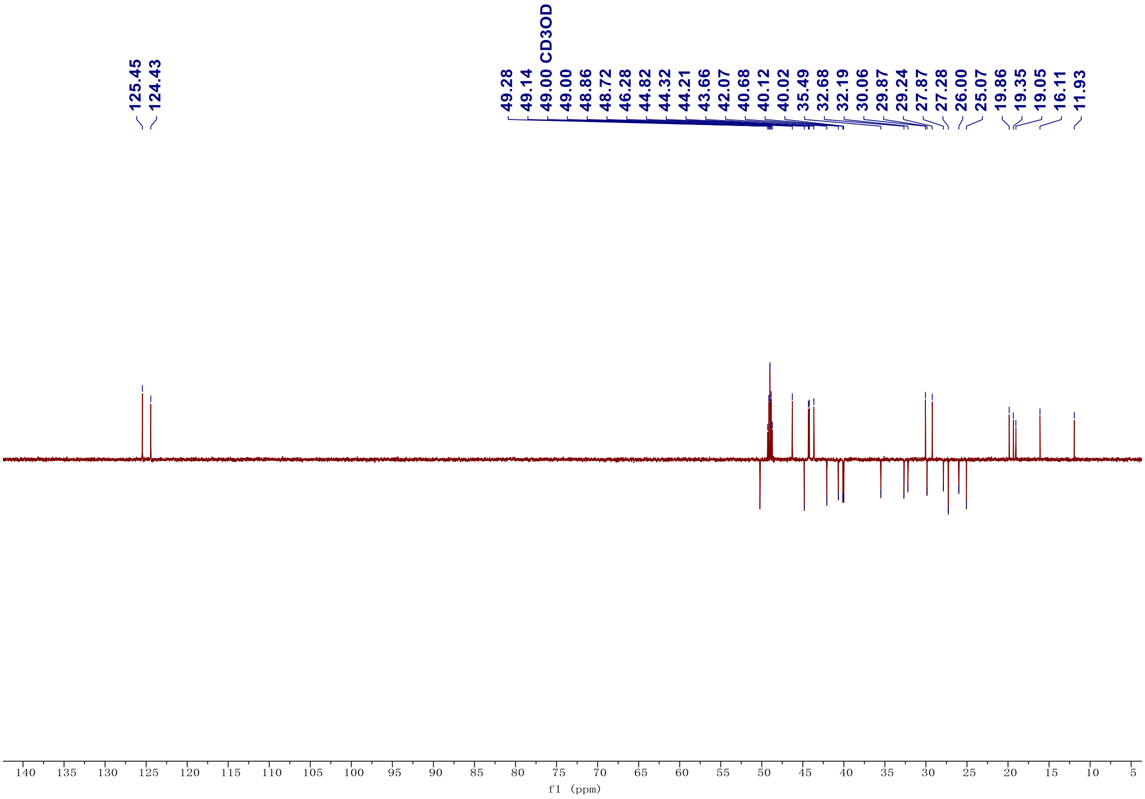

**Figure S6.41**. DEPT135 spectrum (150 MHz, MeOH-$d_4$) of rapalipic acid A (**7a**).

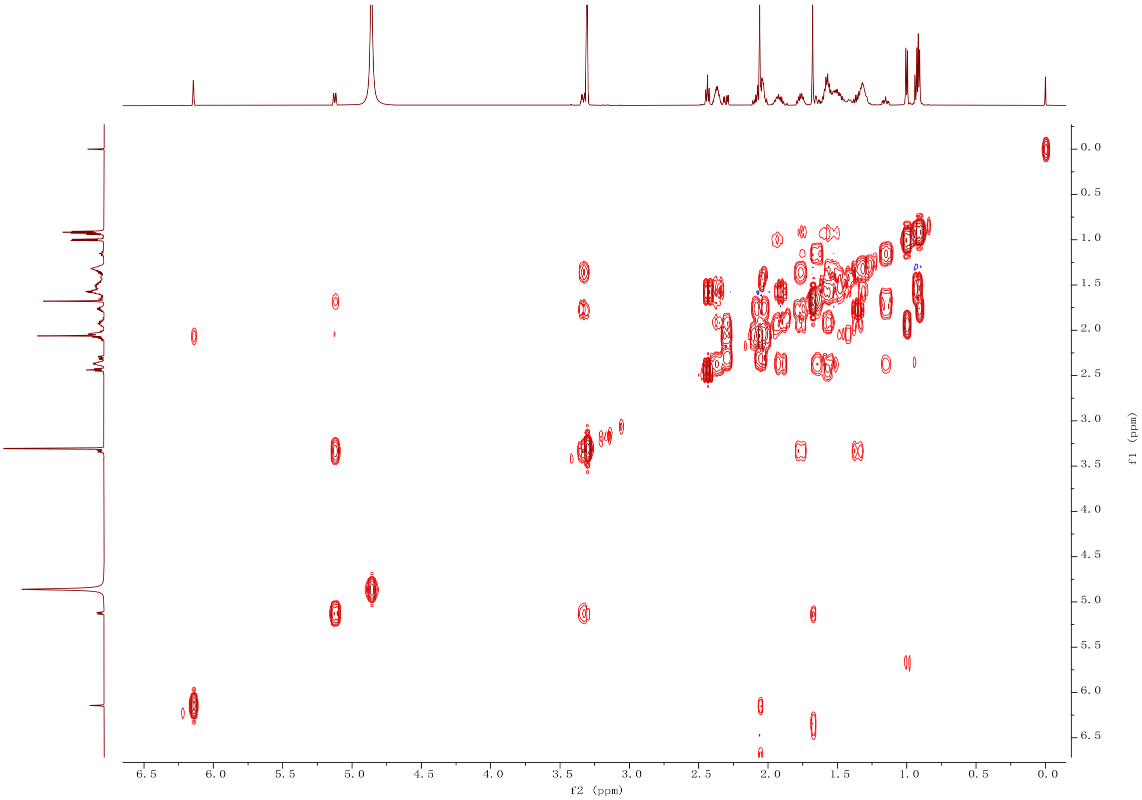

**Figure S6.42.** $^1H$,$^1H$-COSY spectrum (600 MHz, MeOH-$d_4$) of rapalipic acid A (**7a**).

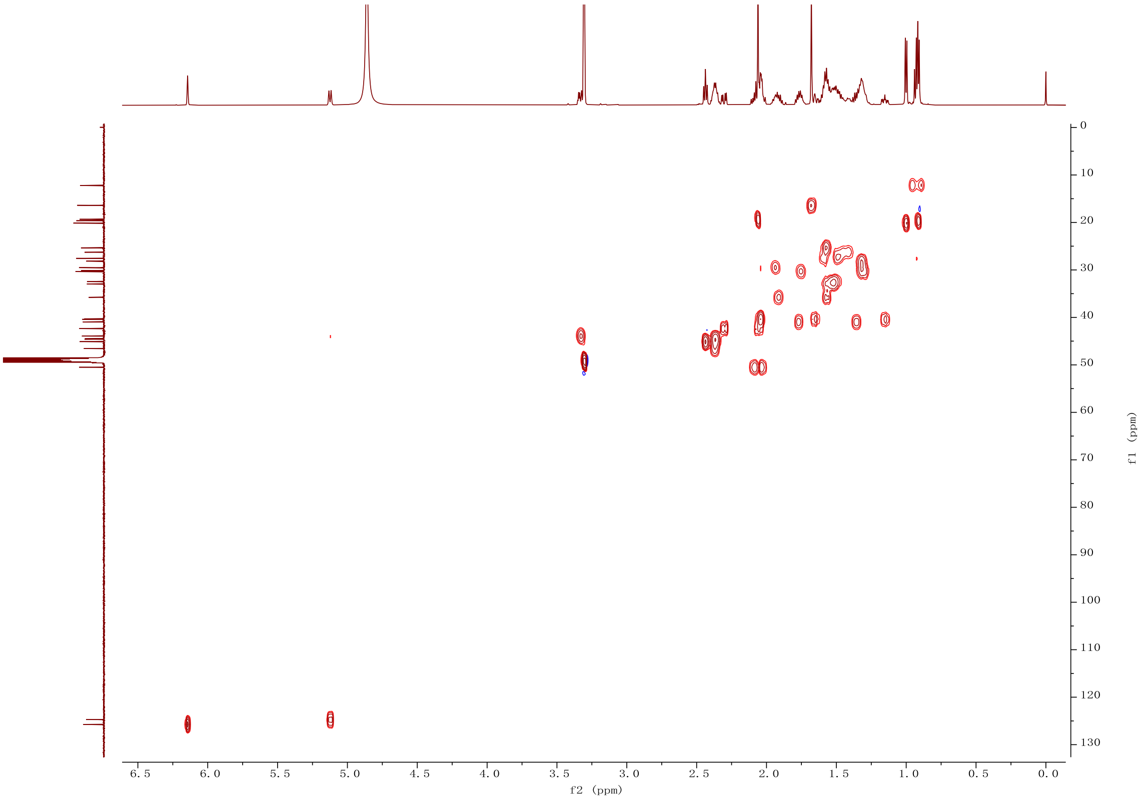

**Figure S6.43.** HSQC spectrum (600 MHz, MeOH-$d_4$) of rapalipic acid A (**7a**).

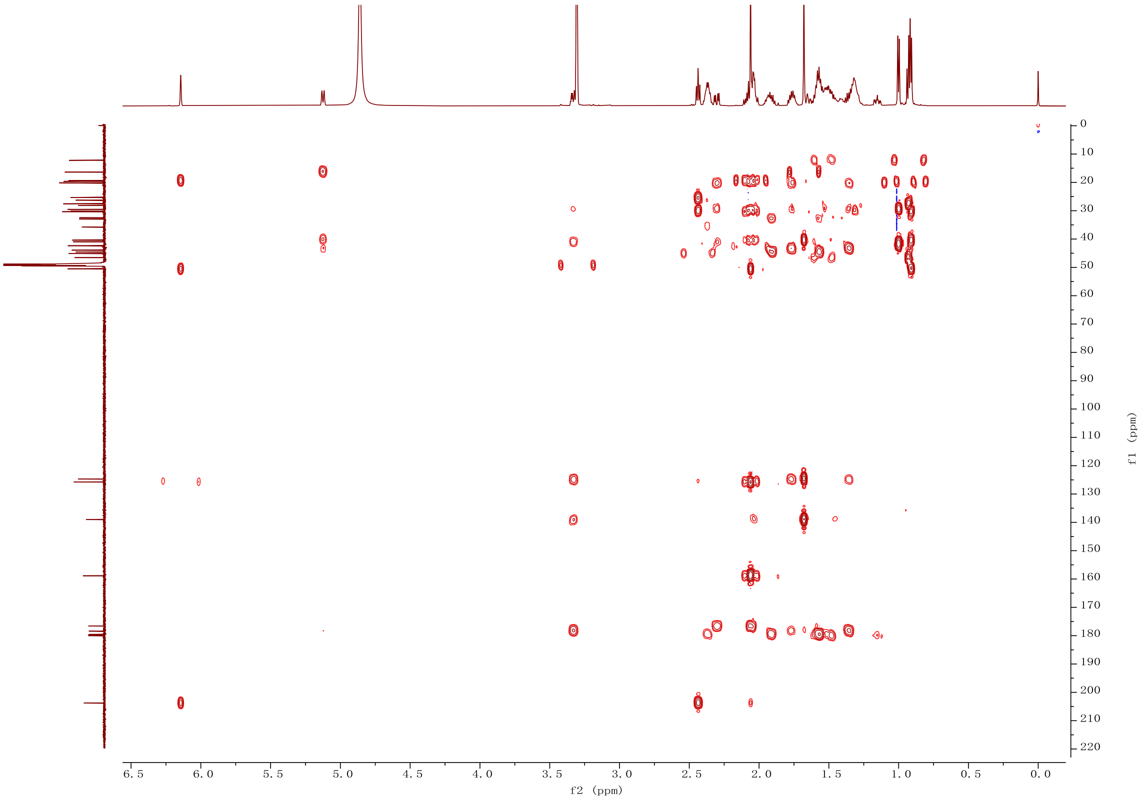

**Figure S6.44.** HMBC spectrum (600 MHz, MeOH-$d_4$) of rapalipic acid A (**7a**).

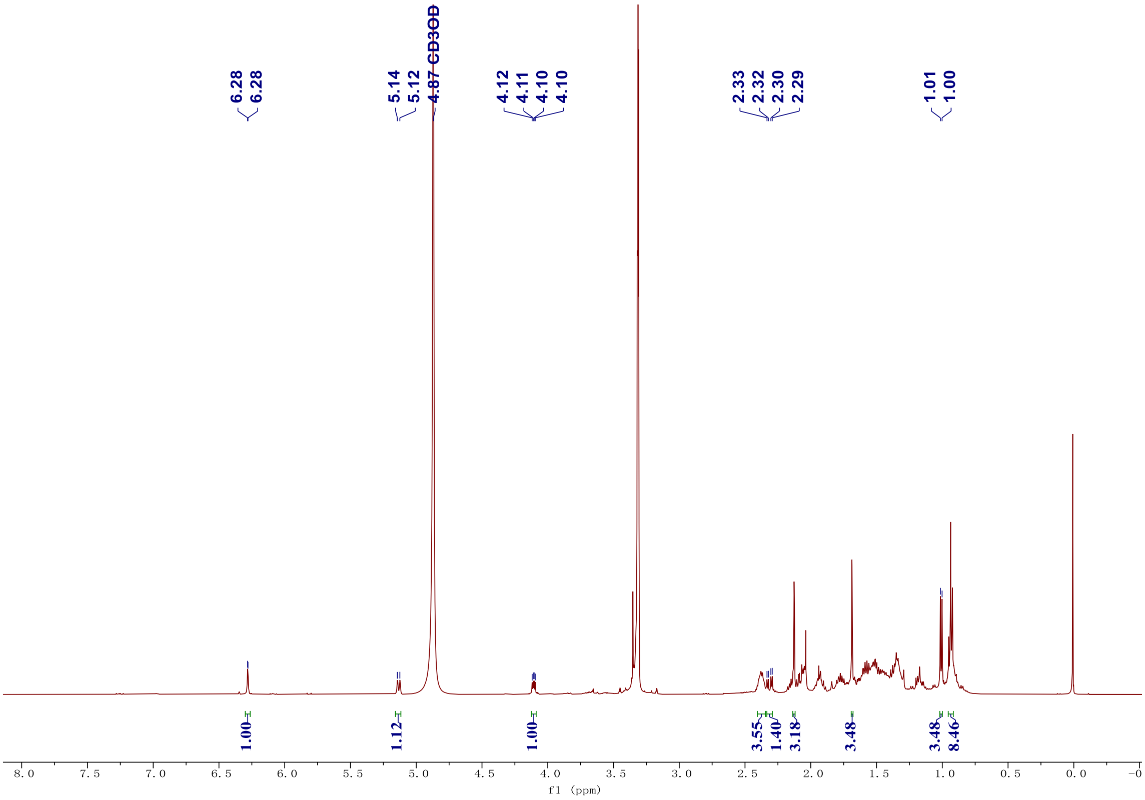

**Figure S6.45.** $^{1}H$ NMR spectrum (500 MHz, MeOH-$d_4$) of rapalipic acid B (**7b**).

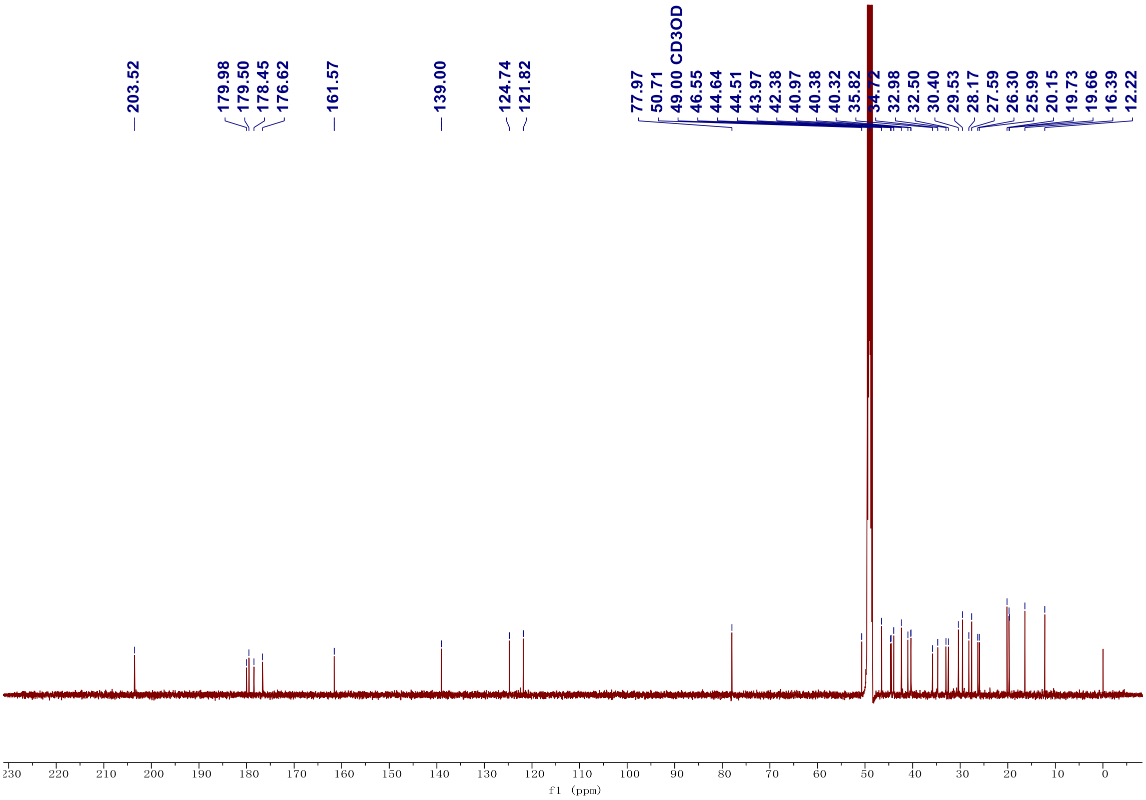

**Figure S6.46.** $^{13}C$ NMR spectrum (125 MHz, MeOH-$d_4$) of rapalipic acid B (**7b**).

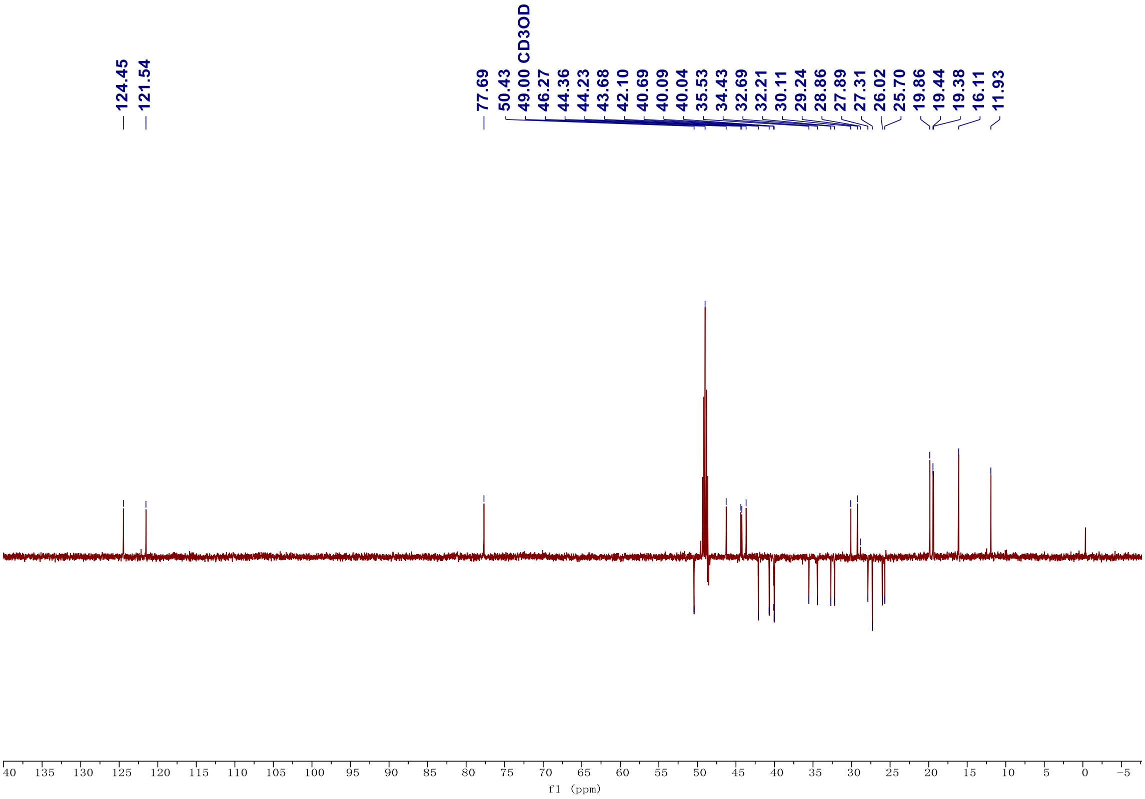

**Figure S6.47.** DEPT135 spectrum (125 MHz, MeOH-$d_4$) of rapalipic acid B (**7b**).

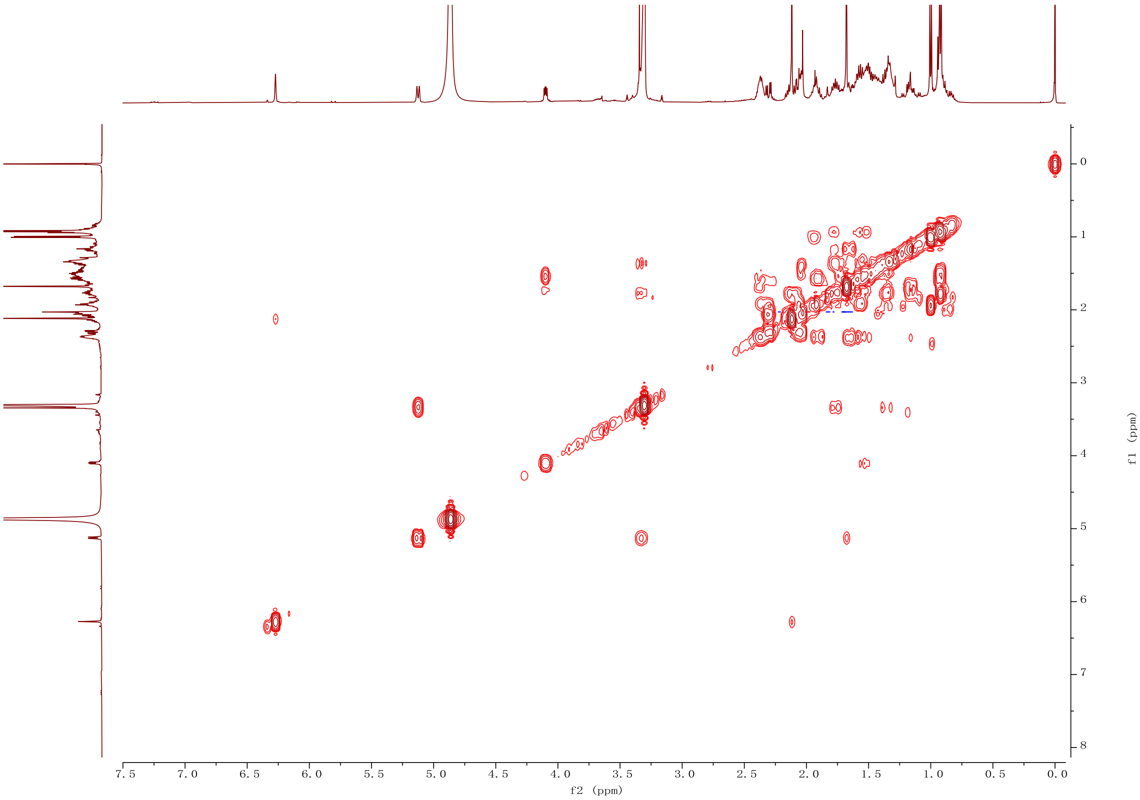

**Figure S6.48.** $^1H$,$^1H$-COSY spectrum (500 MHz, MeOH-$d_4$) of rapalipic acid B (**7b**).

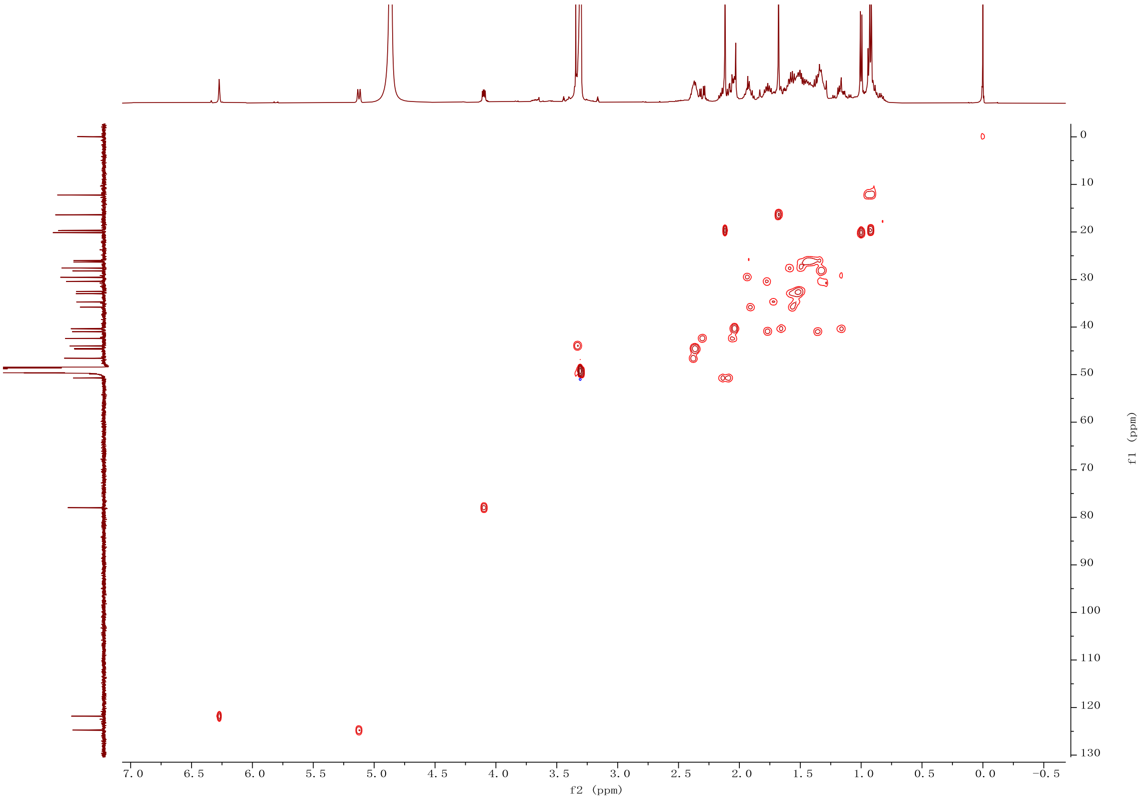

**Figure S6.49.** HSQC spectrum (500 MHz, MeOH-$d_4$) of rapalipic acid B (**7b**).

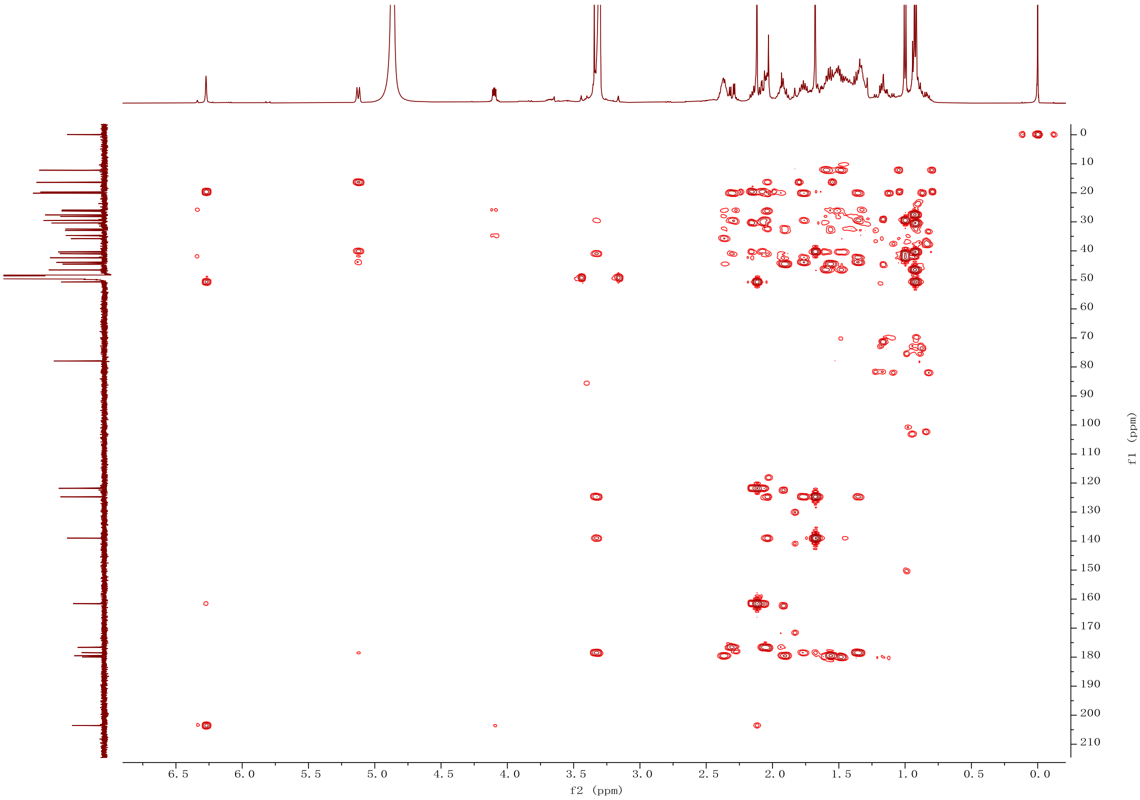

**Figure S6.50.** HMBC spectrum (500 MHz, MeOH-$d_4$) of rapalipic acid B (**7b**).
